# White-matter diffusivity changes across the Alzheimer’s disease spectrum depend little on connection length

**DOI:** 10.64898/2026.12.03.771126

**Authors:** Sabeesh Ethiraj, Swatantra Dhara, Priyanka Chakraborty, Arpan Banerjee, Dipanjan Roy

**Affiliations:** Department of Bioscience & Bioengineering, Indian Institute of Technology Jodhpur, Jodhpur, Rajasthan 342030, India; Department of Mathematics, Rampurhat College, Dackbanglow More, Rampurhat, 731224, West Bengal, India; Cognitive Brain Dynamics Lab, National Brain Research Centre, NH-8, Manesar, Gurugram, 122052, India

**Keywords:** Alzheimer’s disease, connection length, diffusion MRI, exponential distance rule, structural connectome, white matter

## Abstract

Healthy ageing and multiple sclerosis affect long-range white-matter connections more than short-range ones, and the myelin-breakdown model of Alzheimer’s disease (AD) predicts the same, but whether white-matter change across the AD spectrum depends on connection length has not been tested. We reconstructed structural connectomes from the raw diffusion MRI of 700 Alzheimer’s Disease Neuroimaging Initiative (ADNI) participants with one prespecified anatomically constrained tractography pipeline; 589 ADNI-3 participants with a diagnosis at the scan (cognitively normal [CN] 316, mild cognitive impairment [MCI] 176, AD 97) formed the primary sample. Tensor diffusivity sampled along the streamlines of each connection was higher in MCI and AD than in CN in all nine functional networks, and fractional anisotropy was lower in AD in six. Over all connections, effects on short- and long-range connections did not differ in any contrast and were equivalent within a post hoc margin of ±0.05 in Cliff’s δ; analysed continuously, length trends were small and mixed: diffusivity effects leaned towards shorter connections, significantly after correction in the limbic network, whereas whole-brain FA effects leaned towards longer connections without surviving correction, and the direction of the whole-brain trends depended on how length was measured. The absence of a short–long difference held under scanner harmonisation, matching, a second parcellation and streamline-based length; after atrophy and lesion adjustment the CN–AD and MCI–AD differences were still small (short minus long mean |δ| −0.031 and −0.036) but leaned towards larger long-range effects, and their intervals only just included zero. Connections much stronger than expected for their length (exceptions to the exponential distance rule) formed a stable core of 193 edges shared across participants; and the coverage tended to be lower in AD, a difference accounted for by overall connectivity and no larger than for a core of the strongest edges. Connectome measures explained cognitive severity beyond demographics but added little to the same-visit diagnosis. Single-shell tensor measures are sensitive to extracellular water, so part of the diffusivity signal may not reflect tissue. Unlike ageing, white-matter change across the AD spectrum appears broadly independent of connection length.

## 1 Introduction

Alzheimer’s disease (AD) involves amyloid and tau pathology that precedes clinical dementia, and the biological disease process can be distinguished from its clinical expression (Braak & Braak, 1991; Jack et al., 2018; Thal et al., 2002). In cohorts such as the Alzheimer’s Disease Neuroimaging Initiative (ADNI) (Mueller et al., 2005; Petersen et al., 2010), diagnostic categories are partly defined with the Mini-Mental State Examination (MMSE) and the Clinical Dementia Rating (CDR) (Folstein et al., 1975; Hughes et al., 1982; Morris, 1993), which offer limited resolution at the less impaired end of the spectrum (Hughes et al., 1982; Tombaugh & McIntyre, 1992). Measures of white-matter connectivity that describe differences between individuals, alongside their diagnostic category, are therefore of interest.

Diffusion tensor imaging provides fractional anisotropy (FA), mean diffusivity (MD), axial diffusivity (AxD) and radial diffusivity (RD) (Basser et al., 1994; Basser & Pierpaoli, 1996; Pierpaoli & Basser, 1996; Song et al., 2002) measures which potentially offers ways to characterize disease progression and vulnerability during pathological conditions. In ADNI, widespread diffusion abnormalities distinguish cognitively normal (CN), mild cognitive impairment (MCI) and AD groups; the hippocampal cingulum and fornix are the most consistently affected pathways, and diffusivity is more sensitive than FA to subtle MCI differences (Nir et al., 2013; Zavaliangos-Petropulu et al., 2019). Fixel-based analysis, which separates fibre populations within a voxel, localises fibre loss in AD to pathways linking default-mode regions, with more selective posterior cingulum involvement in MCI (Mito et al., 2018). Part of the tensor signal, however, reflects extracellular water rather than tissue: the free-water fraction of white matter is higher in MCI and AD than in controls (Dumont et al., 2019), and free water and free-water-corrected tissue measures relate differently to cognition in AD (Ji et al., 2017). Tensor measures are therefore not direct markers of axonal or myelin damage, particularly where fibres cross (Beaulieu, 2002; Wheeler-Kingshott & Cercignani, 2009). These studies show where white matter differs between groups, not whether the differences depend on the length of the connections or the networks they serve.

A structural connectome represents regions as nodes and reconstructed pathways as edges, so that microstructure can be studied alongside connection strength and network organisation. Fibre-orientation estimation, anatomically constrained tractography and streamline weighting by SIFT2 have improved these reconstructions (Dhollander & Connelly, 2016; Jeurissen et al., 2014; Smith et al., 2012, 2015; Tournier et al., 2007). In ADNI connectomes the rich-club core is relatively preserved, whereas disruption is more prominent in peripheral, lower-degree regions (Daianu et al., 2015; van den Heuvel & Sporns, 2011). Rich-club membership, however, depends on the connectedness of an edge’s endpoints and not on its physical length.

Connection strength declines approximately exponentially with distance, the exponential distance rule (EDR) (Ercsey-Ravasz et al., 2013), and geometry shapes much, though not all, of the human diffusion connectome (Chakraborty et al., 2025; Roberts et al., 2016). The few long-distance connections are costly but not redundant: rather than mainly shortening paths, they diversify the inputs and outputs of brain areas and support complex dynamics (Betzel & Bassett, 2018), and adding rare strong long-range connections, connections much stronger than the EDR predicts for their length (EDR exceptions), improves information processing in whole-brain models (Deco et al., 2021). Length also bears on vulnerability. In multiple sclerosis, long-range connections show greater reductions in FA and fibre count and closer links to cognition (Meijer et al., 2020). In healthy ageing, streamline loss is greatest in frontal regions and long inter-hemispheric connections (Petkoski et al., 2023), and long-range connection strength declines proportionally more than short-range strength, while resting-state dynamics are preserved through compensatory increases in global coupling to which short-range connections contribute (Chakraborty et al., 2025) or through local homeostasis (Saha et al., 2025). The myelin-breakdown, or retrogenesis, model makes a related prediction for AD: late-myelinating, long association fibres should be affected first and most (Bartzokis, 2004). If long-range connections are the most vulnerable in ageing and multiple sclerosis, are they also the most vulnerable in AD, and does AD alter the strong, rare connections that the EDR does not predict?

Here, we address these questions by reconstructing structural connectomes from the raw diffusion images of 700 ADNI participants with one prespecified pipeline, and by analysing a primary sample of 589 participants scanned under a single acquisition protocol, with diagnosis taken at the scan; because the design is cross-sectional, each comparison describes differences between clinical groups rather than change within individuals. First, we show that tensor diffusivity along connections is higher in MCI and AD than in cognitively normal participants in every functional network, and that this difference survives control for scanner, demographic differences, atrophy and white-matter lesions, whereas lower FA is confined mainly to established AD. Next, testing length with length classes, as a continuous variable and with an equivalence test, we show that these effects are not larger on long-range connections; where length matters at all, shorter connections are slightly more affected. We then show that connections much stronger than the EDR predicts form a stable core shared across individuals, and that its lower coverage in AD follows overall connectivity rather than a selective loss. Finally, we show that connectome measures explain continuous measures of cognitive severity beyond demographics but add little to the diagnosis made at the same visit. Collectively, our findings suggest that, unlike healthy ageing and multiple sclerosis, white-matter change across the AD spectrum is broadly independent of connection length, a pattern more consistent with processes that act on white matter wherever it lies than with a developmental gradient of vulnerability.

## 2 Methods

### 2.1 Participants, ethics and data

ADNI was approved by the institutional review board of each participating site, and written informed consent was obtained from all participants or their authorised representatives. The present study is a secondary analysis of de-identified data obtained under the ADNI Data Use Agreement.

Data were obtained from the ADNI database (adni.loni.usc.edu; Jack et al., 2008; Mueller et al., 2005; Petersen et al., 2010). ADNI was launched in 2003 as a public–private partnership, led by Principal Investigator Michael W. Weiner, MD, to test whether serial magnetic resonance imaging, positron emission tomography (PET), other biological markers and clinical and neuropsychological assessment can be combined to measure the progression of MCI and early AD. For more details, see adni.loni.usc.edu. Images were downloaded from the ADNI database, and clinical data were taken from the ADNIMERGE2 package, version 0.1.4. Diffusion MRI of 700 participants (one session each) was reconstructed (**Fig. 1**). Diagnostic group was ADNI’s diagnosis at the visit nearest the diffusion scan (ADNIMERGE2 diagnostic summary: the nearest visit within 180 days, otherwise the diagnosis shared by the last visit before and the first visit after the scan), not the enrolment group, which is fixed at entry; dementia attributed to a cause other than AD was not grouped. The 29 participants enrolled with subjective memory concern were not included in any group. Of the other 671, quality control (Section 2.3) excluded one session (no diagnosis at its scan) and 14 had no usable diagnosis at the scan (11 unresolved, 3 with dementia due to another cause), leaving 656 participants with a diagnosis of CN, MCI or AD at the scan (CN 324, MCI 186, AD 146; **Table 1**), the pooled sample. Participants without a diagnosis at the scan were left out of every group comparison and kept only in definitions that do not use diagnosis, such as the exception core.

**Figure 1.**
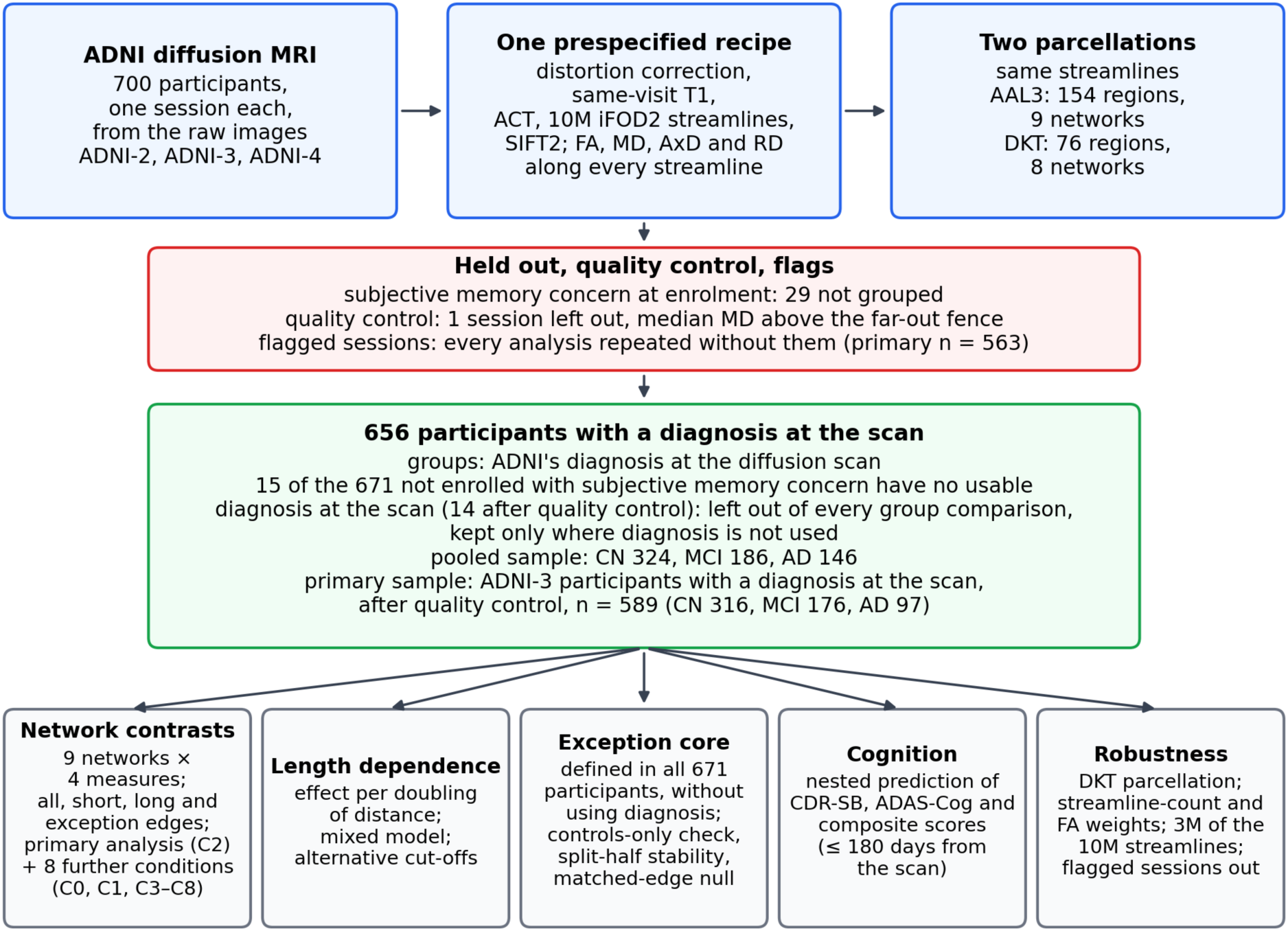
Study design. Diffusion MRI of 700 ADNI participants (one session each) was reconstructed from the raw images with one prespecified recipe (distortion correction, the same-visit T1 and anatomically constrained tractography with 10 million streamlines) and parcellated with two atlases from the same streamlines. Twenty-nine participants enrolled with subjective memory concern were not grouped. Groups are ADNI’s diagnosis at the visit nearest the diffusion scan (within 180 days; otherwise the diagnosis shared by the visits before and after the scan); dementia due to another cause is left out. One session failed quality control (median MD above the far-out fence) and 14 further participants had no usable diagnosis at the scan, leaving 656 participants with a diagnosis at the scan (the pooled sample: CN 324, MCI 186, AD 146); participants without a usable diagnosis are left out of every group comparison and kept only where diagnosis is not used (such as the exception core). The ADNI-3 participants with a diagnosis at the scan formed the primary sample (n = 589: CN 316, MCI 176, AD 97). Every analysis was repeated without the sessions flagged at quality control (primary sample CN 305, MCI 171, AD 87), and the primary group comparisons, the length analysis and the exception core were also recomputed from the first three million of the ten million streamlines of each tractogram. Besides the primary analysis (C2), the network contrasts were repeated under eight further conditions (C0, C1, C3–C8: the pooled sample and the confound controls), of which the consistent-edge condition (C6) recomputes the whole-brain and short- and long-range values only.

**Table 1.** Cohort composition.

|  | **CN** | **MCI** | **AD** | **Total** |
|---|---|---|---|---|
| Participants with a diagnosis at the scan, after quality control, n | 324 | 186 | 146 | 656 |
| ADNI-2 protocol, n | 4 | 1 | 48 | 53 |
| ADNI-3 protocol (primary sample), n | 316 | 176 | 97 | 589 |
| ADNI-4 protocol, n | 4 | 9 | 1 | 14 |
| Primary sample with CDR sum of boxes within 180 days, n | 304 | 171 | 97 | 572 |
| Age, years (pooled sample) | 73.5 (8.0) | 76.1 (8.7) | 77.3 (8.3) | 75.1 (8.4) |
| Female, n (%) (pooled sample) | 190 (58.6) | 82 (44.1) | 57 (39.0) | 329 (50.2) |
| Education, years (pooled sample) | 16.7 (2.3) | 16.1 (2.6) | 15.6 (2.7) | 16.3 (2.5) |
| Age, years (primary sample) | 73.5 (8.0) | 75.9 (8.7) | 77.7 (8.5) | 74.9 (8.4) |
| Female, n (%) (primary sample) | 187 (59.2) | 77 (43.8) | 39 (40.2) | 303 (51.4) |
| Education, years (primary sample) | 16.7 (2.3) | 16.1 (2.7) | 15.7 (2.5) | 16.3 (2.5) |

Values are mean (SD) or n (%). Participants with an ADNI diagnosis at the diffusion scan who passed quality control (700 sessions reconstructed; 29 enrolled with subjective memory concern not grouped; one session (no diagnosis at its scan) excluded by quality control; 14 without a usable diagnosis at the scan). Age differed between groups (Kruskal–Wallis p < 0.001), the proportion of women differed (χ<sup>2</sup> p < 0.001) and years of education differed (Kruskal–Wallis p < 0.001); in the primary sample, age (p < 0.001), sex (χ<sup>2</sup> p < 0.001) and education (p = 0.002) also differed between groups. CN, cognitively normal; MCI, mild cognitive impairment; AD, Alzheimer's disease.

Of the 656 participants, 53 were scanned under the ADNI-2 protocol (4 CN, 1 MCI, 48 AD) (Beckett et al., 2015), 589 under ADNI-3 (Weiner et al., 2017) and 14 under ADNI-4 (4 CN, 9 MCI, 1 AD) (Weiner et al., 2023). Because ADNI-2 scans are concentrated in the AD group, the 589 ADNI-3 participants (CN 316, MCI 176, AD 97) formed the primary sample, so that one acquisition protocol was analysed, and the pooled sample was a sensitivity analysis.

Cognitive scores — CDR sum of boxes (Morris, 1993), the Alzheimer’s Disease Assessment Scale–Cognitive subscale, 13 items (ADAS-Cog 13; Mohs et al., 1997), MMSE (Folstein et al., 1975), the Functional Activities Questionnaire (FAQ; Pfeffer et al., 1982) and the Alzheimer’s Disease Sequencing Project Phenotype Harmonization Consortium memory and executive-function composites were taken from ADNIMERGE2 at the visit nearest the diffusion scan within 180 days; CDR sum of boxes was available for 572 of the 589 primary participants (median interval 7.5 days). Years of education were taken from ADNIMERGE2. Fluid-attenuated inversion recovery (FLAIR) white-matter hyperintensity volume (UC Davis) and amyloid PET status (UC Berkeley; positive above the specific cut-off of the standardised uptake value ratio; in these data, negative scans had at most 19 and positive scans at least 19 centiloids were taken from the visit nearest the scan within 180 days (amyloid status was available for 350 of the 589 primary participants), and medial temporal volume was measured on the same-visit T1-weighted image (Section 2.8).

### 2.2 Diffusion processing and connectome construction

Diffusion data were acquired at 3 Ton Siemens, Philips and GE scanners and were predominantly single-shell (b = 1000 s/mm²); ADNI-3 and ADNI-4 scans mostly had 2-mm isotropic voxels and 30–48 diffusion-weighted directions, and ADNI-2 scans mostly had 41 directions, acquired at 2.7 × 1.8 × 2.7 mm and reconstructed by the scanner on a finer in-plane grid (Supplementary Table S20). For multi-shell scans only the b = 1000 s/mm² shell was used.

Every session was processed from the raw images with one recipe that was fixed, and its code signed, before the analysis; no diagnostic information was read during processing. The recipe used MRtrix3 (Tournier et al., 2019), FSL and ANTs. Images were converted with dcm2niix (Li et al., 2016) so that the acquisition parameters described the reconstructed voxels; GE scans that the scanner had interpolated in-plane were returned to their acquired matrix. Preprocessing comprised denoising (Veraart et al., 2016), Gibbs-ringing removal (Kellner et al., 2016), susceptibility-distortion correction with a synthetic undistorted b = 0 image generated from the same-visit T1-weighted image (Synb0-DisCo; Schilling et al., 2019) and topup (Andersson et al., 2003), correction for eddy currents and head motion with outlier replacement (FSL eddy; Andersson et al., 2016; Andersson & Sotiropoulos, 2016) and N4 bias-field correction (Tustison et al., 2010). A white-matter response function was estimated with the dhollander algorithm (Dhollander et al., 2016), and fibre orientation distributions (maximum harmonic order 8) were estimated by single-tissue constrained spherical deconvolution of the b = 1000 s/mm² data (Tournier et al., 2007); diffusion tensors were fitted to the same data.

A T1-weighted image from the same visit was segmented with FastSurfer (Henschel et al., 2020) and aligned to the diffusion data by rigid or boundary-based registration (Greve & Fischl, 2009), whichever matched white matter better. It provided the five-tissue-type image for anatomically constrained tractography and carried the AAL3 atlas (Rolls et al., 2020; Tzourio-Mazoyer et al., 2002) Montreal Neurological Institute (MNI) space to diffusion space through nonlinear registration (ANTs SyN; Avants et al., 2008). Ten million streamlines were generated per session with anatomically constrained probabilistic tractography (iFOD2, Tournier et al., 2010; anatomically constrained tractography with backtracking and cropping at the grey–white matter interface, Smith et al., 2012), using dynamic seeding, fibre-orientation-distribution amplitude threshold of 0.06, a 45° maximum angle, a step of 1 mm and lengths of 10–250 mm, and were weighted with SIFT2 (Smith et al., 2015).

The 12 brainstem nuclei of AAL3 could not be delineated reliably at this resolution and were excluded, leaving 154 regions as nodes; streamline end points were assigned to regions within 2 mm. Edge weight was the SIFT2-weighted streamline count, and edge FA, MD, RD and AxD were the means of the tensor maps sampled along the assigned streamlines, so that weight and microstructure came from the same streamlines (all connected edges carried diffusion values in 669 of the 670 sessions of the analysed cohort that passed quality control, and 98.9% in the remaining one). Regions were assigned to nine networks by mapping AAL3 regions to the seven cortical networks of Yeo et al. (2011), with subcortical and cerebellar systems added: Visual, Somatomotor, Dorsal Attention, Salience/Ventral Attention, Limbic, Frontoparietal, Default Mode (DMN), Subcortical and Cerebellar. Each diffusion measure was summarised for each network as mean over the edges of the network’s regions (each region’s mean over its connected edges, averaged over the network’s regions with weights equal to their numbers of edges), so that an edge between two regions of the same network counted twice and an edge between two networks contributed to both.

### 2.3 Quality control

No density threshold was applied (median edge density 0.85; **Supplementary Table S42**). One session (no diagnosis at its scan) was excluded because its median whole-brain MD exceeded the upper far-out fence of the cohort (third quartile plus three times the interquartile range, computed without diagnostic labels); it was kept only in the definitions of the exception core and the consistently reconstructed edges (**Supplementary Table S21**). Sessions whose white matter on the T1-weighted image overlapped poorly with FA > 0.25 (Dice below 0.65, a possible sign of failed distortion correction) or that had fewer than 30 diffusion directions were flagged (32 sessions, 31 of them in a diagnostic group; in the primary sample 11 CN, 5 MCI and 10 AD, among them scans with 6 and 15 directions; **Supplementary Tables S20 and S38**), and every analysis was repeated without them.

### 2.4 Connection-length classes

The length of an edge was the distance between the centres of its two regions in MNI space, which is the same for every participant, so that an edge’s class could not depend on how that participant’s connections were tracked. This straight-line distance underestimates the length of the pathways that axons traverse (the median streamline length of each participant’s connected edges was 111 mm in controls, against a long-range boundary of 85.1 mm), so the length classes and the distance bins of the exception rule are defined on a geometric proxy and not on the length of the fibres along which the diffusion measures were sampled; the analyses were therefore repeated with streamline length (Section 2.8). Every edge present in a participant with a CN diagnosis at the scan was pooled, and the first and third quartiles of the resulting distance distribution defined the class boundaries: short-range (SR) edges were 46.7 mm or shorter, long-range (LR) edges longer than 85.1 mm, and the remainder were mid-range (median 65.1 mm). This follows the quartile approach of Meijer et al. (2020) and Chakraborty et al. (2025), who applied it to tract length; here the control group was the reference, so every participant was referenced to the same healthy distribution. The boundaries depend on which edges are reconstructed in controls (46.7 and 85.1 mm with ten million streamlines, 44.7 and 83.1 mm with the first three million), and straight-line distances are shorter than tract lengths, so they are not comparable with the 70- and 140-mm tract-length boundaries (used in the Cambridge Centre for Ageing and Neuroscience cohort) (Chakraborty et al., 2025). Because class boundaries are arbitrary, length dependence was also tested with length as a continuous variable and with terciles and quintiles (Section 2.7).

### 2.5 EDR exceptions and the shared exception core

An EDR exception (Deco et al., 2021) is an edge much stronger than the EDR (Ercsey-Ravasz et al., 2013; Roberts et al., 2016) predicts for its length. Following the identification rule used in whole-brain studies (Chakraborty et al., 2025; Deco et al., 2021), we computed within each participant the distribution of edge weights at a given distance (edges binned by distance into at most 30 equal-count bins of at least 120 edges each) and flagged any edge whose raw SIFT2 weight exceeded the mean of its bin by more than three standard deviations. The rule is applied within participants, so no group information enters the definition; Deco et al. (2021) applied it to a group-average connectome. Participants of the primary sample had a median of 230 exceptions (**Supplementary Table S29**). For each of the nine networks, SR and LR exception subsets were analysed (denoted SRexc and LRexc).

Across the cohort we counted, for every edge, the number of participants in whom it was an exception. Edges that were exceptions in more than half of the 671 participants not enrolled with subjective memory concern defined the consensus core; the definition does not use diagnosis. For each participant, core coverage was the proportion of core edges expressed as exceptions in that participant. Because the core definition includes the participants whose groups are then compared, coverage was also tested with a core defined in a random half of the control participants and compared between the remaining controls and the MCI and AD participants (500 random splits); a difference was considered supported when p < 0.05 in more than half of the splits. Stability was assessed by the Dice overlap of cores defined in random halves of the pooled and of the primary sample. In the primary sample we assessed threshold dependence (exceptions at 2.5 and 3.5 standard deviations), specificity (group differences in core-edge strength against 1,000 sets of non-core edges matched on median strength and length) and dependence on overall connectivity (coverage adjusted for edge density and total connection strength), with the core recomputed from the primary participants. Post hoc, the core was compared with a core of each participant’s strongest edges, as many as its exceptions but defined without the exception rule (**Supplementary Table S41**), and coverage was modelled by beta regression (Ferrari & Cribari-Neto, 2004), with its group differences decomposed cross-sectionally into parts through edge density and total SIFT2 and a direct part (**Supplementary Table S42**).

### 2.6 Group comparisons and multiple testing

Analyses described as post hoc were added after the main results were known; each was specified in full before it was run (**Supplementary Tables S41–S47**). Group differences were assessed pairwise (CN versus MCI, CN versus AD, MCI versus AD) with Cliff’s δ as the effect size (Cliff, 1993), defined so that a negative δ indicates a higher value in the later-stage group, and Brunner–Munzel tests (Brunner & Munzel, 2000) for every network-by-measure contrast. Group comparisons in the primary sample were adjusted for age, sex and years of education by fitting each measure on diagnosis and the covariates and removing the covariate component before computing δ and the tests. P values were corrected with the Benjamini–Hochberg procedure (Benjamini & Hochberg, 1995) within each family of tests (for whole-brain measures, the three pairwise contrasts of each network and measure; for length-class and exception measures, the nine networks of each measure within a contrast; for core coverage, its three contrasts), and q denotes the corrected value. Because network measures share edges and are correlated, family-wise error across the nine networks, and across the 12 slope tests of a region, was also controlled post hoc by Westfall–Young step-down tests (Westfall & Young, 1993) with Freedman–Lane permutation (Winkler et al., 2014; **Supplementary Table S46**).

### 2.7 Length dependence

Length dependence was tested in three complementary ways. First, mean |δ| across the 36 network-by-measure cells was computed for SR and for LR edges, and their difference was given a 95% interval from 2,000 bootstrap resamples of participants within groups, which respects the dependence between cells; intervals that include zero were read as no detectable difference. Post hoc, equivalence was tested by two one-sided tests (Schuirmann, 1987) at ±0.05 in mean |δ|, a margin chosen after the intervals were known (about a third of 0.147, a conventional upper limit of a negligible |δ|; Romano et al., 2006; Supplementary Table S44). The test passed when the 90% interval lay within ±0.05. Second, length was treated as continuous: edges were grouped into ten bins at the deciles of control edge length, δ was estimated in each bin, and its slope on log2 edge length (the change in effect per doubling of length, with δ signed so that positive values indicate abnormality; a negative slope means a smaller effect on longer connections) was tested by permutation of diagnosis labels (2,000 permutations), the primary test, with 95% bootstrap intervals. A linear mixed model of standardised bin values with a diagnosis × log2 length interaction and participant-level random intercepts and slopes was fitted as a reference analysis, together with a two-stage version. Slopes were estimated for the whole brain and for the limbic network. Slope and interaction p values are uncorrected unless a Benjamini–Hochberg q across the 12 tests of a region (four measures in three contrasts) is given. Third, tercile and quintile boundaries replaced quartiles.

### 2.8 Sensitivity and robustness analyses

Besides the primary analysis (C2), the principal contrasts were repeated under eight conditions (**Supplementary Table S22**): in the pooled sample without adjustment (C0); within ADNI-3 without adjustment (C1); after harmonising scanner vendor with ComBat (C3; Fortin et al., 2017; Johnson et al., 2007), with diagnosis, age, sex and education protected; in propensity-matched samples (C4; age, sex, education and vendor, separately for each contrast); after additional adjustment for medial temporal volume (hippocampus, amygdala, entorhinal and parahippocampal cortex, as a proportion of the FastSurfer brain-mask volume) and white-matter hyperintensity volume (**C5**); on network measures recomputed from edges reconstructed in at least 90% of participants (**C6;** whole-brain and length-class measures only); in amyloid-defined groups (C7; amyloid-negative CN, amyloid-positive MCI and AD); and on Siemens scanners alone (C8). Exception and coverage results were therefore tested under five confound controls (C1, C3, C4, C5 and C8), with the amyloid-defined groups, which have the least power, reported separately. In addition, post hoc, the length analysis and the core were compared within site, with site as a fixed effect (**Supplementary Tables S41, S42 and S44**).

Group comparisons, the length analyses and the exception null models were repeated with a second parcellation, the Desikan–Killiany–Tourville (DKT) atlas from FastSurfer (62 cortical and 14 subcortical regions; Klein & Tourville, 2012), applied to the same streamlines, with each cortical region assigned to the network with the largest share of its voxels in the AAL3 network map and 12 of the 14 subcortical structures to the network of the same AAL3 structure (**Supplementary Table S35**). Because the DKT regions came from each participant’s own segmentation, DKT edge length was each participant’s mean streamline length, so this repeat changed the length measure as well as the parcellation. The exception rule was repeated with raw streamline counts and with mean edge FA in place of SIFT2 weights. The primary group comparisons, the length analysis and the exception core were recomputed from the first three million streamlines of each tractogram, refitted with SIFT2.

Post hoc, the AAL3 length analyses and the core were repeated with edge length measured along the streamlines, either per participant (the per-participant ruler) or as the controls’ median for each edge (the control ruler), each with its own control quartiles (**Supplementary Table S43**). Post hoc, the primary sample was re-tracked with one million streamlines and each streamline was also summarised over only its points in voxels with a white-matter fraction above 0.90, a paired control for partial volume with cerebrospinal fluid and grey matter; for each measure and contrast, the share of the network effect retained was read as holding when the lower end of its 95% interval was at least 0.80, as smaller when the upper end was below 0.80, and otherwise as not settled (**Supplementary Table S47**). The share of edges with a mean streamline length within 5 mm of the 250-mm tracking limit was computed. Every analysis was repeated without the flagged sessions.

### 2.9 Cognitive severity

Four prespecified connectome feature families were used (**Supplementary Table S1**): whole-brain network FA and a composite diffusivity score (the mean of robust-z-scored MD, RD and AxD) for the nine networks with global RD (F1); the same network measures within SR and LR edges (F2); within SR and LR exception edges (F3); and exception architecture with core coverage (F4). Nested ridge regression models added the families in turn to age, sex and education, and to these covariates plus diagnosis at the scan; the key comparison was covariates plus diagnosis plus connectome against covariates plus diagnosis. Within each diagnostic group the connectome was added to the covariates alone, and the models were repeated in the pooled sample. Primary outcomes were CDR sum of boxes, ADAS-Cog 13 and the memory and executive composites; MMSE and FAQ were secondary. ADNI’s diagnostic criteria rest on the CDR and memory testing (Petersen et al., 2010) and diagnosis and scores come from the same visits, the comparison with diagnosis is partly circular, and diagnosis is a stringent benchmark that may absorb outcome variance shared with the connectome; the gain over demographics alone is therefore also reported. Ridge regression was chosen as a conservative, low-variance baseline for paired comparisons across feature families; post hoc, untuned Extra Trees (Geurts et al., 2006) were fitted on the same folds as a non-linear comparator.

Models were evaluated out of sample (Stone, 1974) by five-fold cross-validation stratified by diagnosis, repeated 20 times with identical folds for all models, so that comparisons were paired; the ridge penalty was chosen within each training set, and imputation and scaling were fitted on training folds only (Pedregosa et al., 2011). Post hoc, the models were repeated with vendor harmonised by ComBat within each training fold and with vendor indicators added to the baseline (**Supplementary Table S45**). The gain in out-of-sample R² was given a 95% interval from 2,000 bootstrap resamples of participants, the prespecified criterion for better prediction; whether the connectome carried any information beyond the smaller model was also tested by permuting the residualised connectome features (within vendor and, when diagnosis was in the model, diagnostic group; whole pipeline refitted; 500 permutations; Winkler et al., 2014). These intervals were not adjusted for the four primary outcomes. Because they resample out-of-fold predictions without refitting, they omit training-set variability and are likely too narrow (**Supplementary Table S45**). Within each diagnostic group, partial Spearman correlations between each score and seven prespecified connectome measures (**Supplementary Fig. S6**) were adjusted for age, sex and education and corrected by the Benjamini–Hochberg procedure.

## 3 Results

### 3.1 Cohort, length classes and exception edges

**Table 1** describes the cohort. The groups differed in age, sex and education in both the pooled and the primary sample, which is why the primary analysis was adjusted for these covariates and repeated in propensity-matched samples. The first and third quartiles of the distance between connected regions in controls were 46.7 and 85.1 mm (median 65.1 mm; **Supplementary Fig. S1**). The median streamline length of each participant’s connected edges was 111 mm in CN, 113 mm in MCI and 112 mm in AD, so tracts were not shorter in the patient groups. As their definition implies, long-range exception edges were much stronger than ordinary long-range edges, by a factor of 77 to 80 in every group (median SIFT2 weight 555.9, 503.9 and 504.5 in CN, MCI and AD, against 6.95, 6.56 and 6.47 for ordinary long-range edges; **Supplementary Fig. S2**).

### 3.2 Diffusivity is higher in every network from the MCI stage; FA is lower mainly in AD

In the primary analysis, AxD, MD and RD separated CN from MCI and CN from AD in all nine networks, whereas FA separated CN from MCI in one network and CN from AD in six (**Table 2**, **Fig. 2**). Under family-wise control across networks (post hoc), 10 of the 12 counts of **Table 2** were unchanged, including every diffusivity count; FA separated CN from MCI in no network and MCI from AD in three (**Supplementary Table S46**).

**Figure 2.**
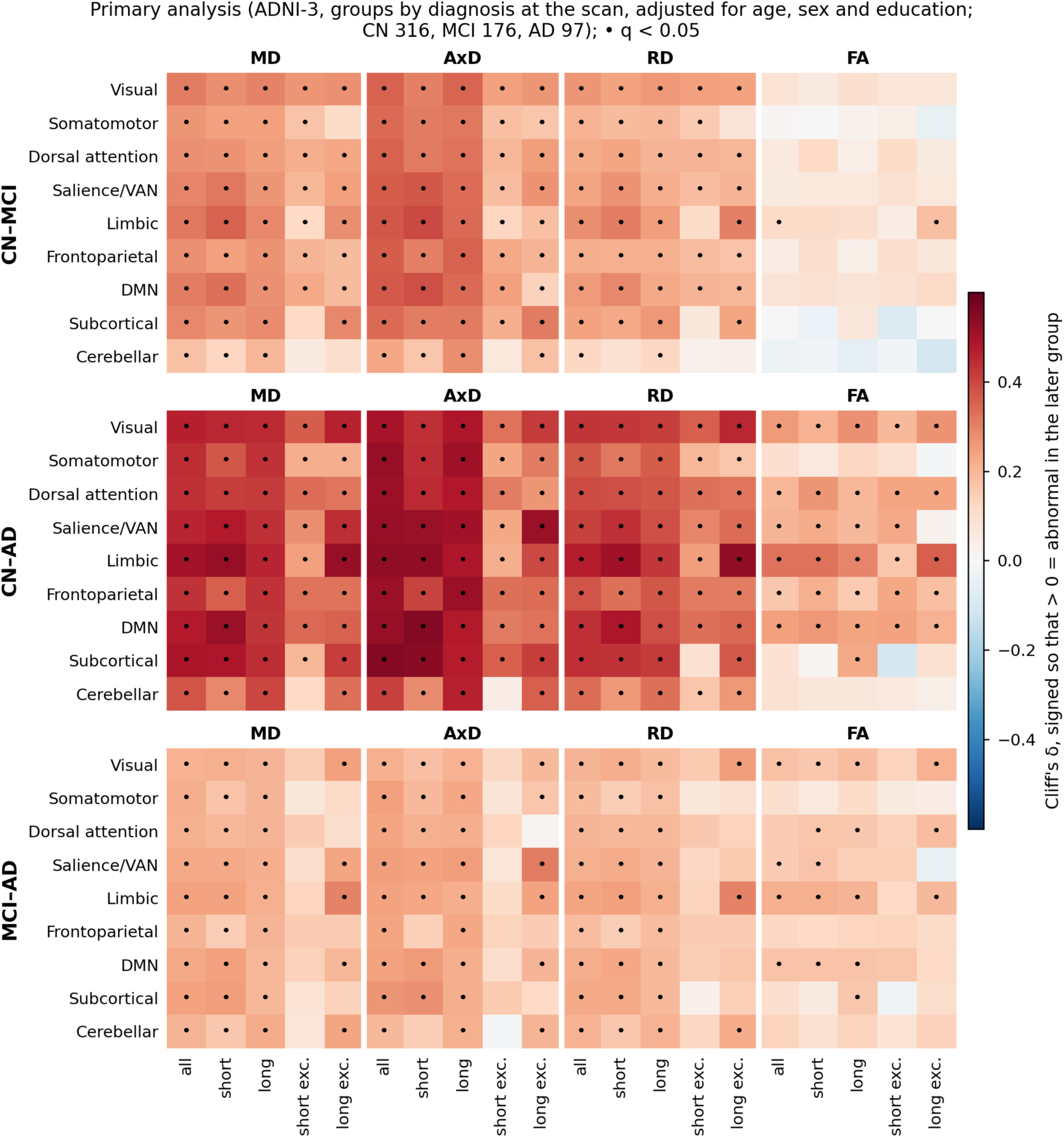
Group differences by network, measure and edge class. Cliff’s δ between CN and MCI, CN and AD, and MCI and AD in the primary analysis (ADNI-3, groups by diagnosis at the scan, adjusted for age, sex and education; CN 316, MCI 176, AD 97), signed so that positive values indicate abnormality in the latter group (higher diffusivity, lower FA), for nine networks. Columns give each measure on all edges, short-range (≤ 46.7 mm) and long-range (> 85.1 mm) edges (distance between region centres), and short- and long-range EDR exception edges; exception cells include only participants with such edges (down to CN 271, MCI 138, AD 79). Dots, q < 0.05 (Benjamini–Hochberg; all-edge columns corrected over the three contrasts of each network and measure, other columns over the nine networks of each measure and contrast). Without the flagged sessions (CN 305, MCI 171, AD 87), MCI–AD differences on all edges reach q < 0.05 in nine (AxD), seven (MD) and six (RD) of the nine networks (nine, nine and nine with them), and FA separates CN from AD in three networks (six with them).

**Table 2.** Number of functional networks (of nine) in which each measure separated diagnostic groups (q < 0.05).

| **Measure** | **CN vs MCI** | **CN vs AD** | **MCI vs AD** |
|---|---|---|---|
| AxD | 9 | 9 | 9 |
| MD | 9 | 9 | 9 |
| RD | 9 | 9 | 9 |
| FA | 1 | 6 | 4 |

AxD, axial diffusivity; MD, mean diffusivity; RD, radial diffusivity; FA, fractional anisotropy. Benjamini–Hochberg correction; primary sample (ADNI-3; CN 316, MCI 176, AD 97), adjusted for age, sex and education. Under family-wise control across networks (Westfall–Young), every diffusivity count is unchanged; FA counts become 0 (CN vs MCI), 6 (CN vs AD) and 3 (MCI vs AD) (Supplementary Table S46).

In CN versus MCI the largest point estimates were in the limbic network for AxD, MD and RD, by a small margin over other networks (AxD: limbic δ = −0.373, default mode δ = −0.369; MD: limbic δ = −0.317, visual δ = −0.307; RD: limbic δ = −0.278, visual δ = −0.264); network differences were not tested formally, and effects ranged from δ = −0.373 to −0.233 for AxD, δ = −0.317 to −0.174 for MD and δ = −0.278 to −0.127 for RD. In CN versus AD the largest AxD effects were in the subcortical (δ = −0.552), limbic (δ = −0.530) and salience/ventral attention (δ = −0.525) networks, with limbic MD (δ = −0.498) and RD (δ = −0.472) somewhat smaller, and FA was lower in AD (limbic δ = 0.325, q = 1.4 × 10⁻⁶; DMN δ = 0.248, q = 3.6 × 10⁻⁴). Effects between MCI and AD were smaller (limbic AxD δ = −0.242, q = 0.001; **Supplementary Table S36**).

The diffusivity differences between CN and each patient group were the most robust result. CN–AD diffusivity differences were present in at least 8 of the 9 networks under every condition and without the flagged sessions, and CN–MCI AxD and MD differences in at least 8 of 9, including after adjustment for medial temporal volume and white-matter hyperintensities and in amyloid-defined groups (**Supplementary Tables S24 and S37; Supplementary Fig. S3**). Between amyloid-negative CN and amyloid-positive MCI (CN 146, MCI 39), limbic AxD differed as in the full groups (δ = −0.381, q = 1.2 × 10⁻⁴; all CN against all MCI δ = −0.373), and AD-stage limbic AxD remained significant after adjustment for medial temporal volume and white-matter hyperintensities (CN versus AD δ = −0.324, q = 1.3 × 10⁻⁵). With the DKT parcellation built from the same streamlines, limbic AxD differed as with AAL3 (CN versus MCI δ = −0.390; CN versus AD δ = −0.569) and FA separated CN from AD in all eight DKT networks (**Supplementary Table S34**). With the first three million streamlines of each tractogram, 13 leading effects of **Supplementary Table S23** kept their sign and δ changed by at most 0.091 (**Supplementary Table S36**).

AD-stage results were less stable. The number of networks in which FA separated CN from AD ranged from three (after propensity matching, and without the flagged sessions) through four (amyloid-defined groups), five (vendor harmonisation; consistently reconstructed edges) and six (primary analysis; unadjusted ADNI-3; Siemens only) to nine (after atrophy and lesion adjustment, and in the pooled sample). Under this adjustment diffusivity differences shrank but FA differences grew (for example DMN FA between MCI and AD, δ = 0.171 to 0.283; **Supplementary Table S23**), which may reflect suppression rather than a stronger FA effect. MCI–AD diffusivity differences, present in all nine networks in the primary analysis, fell to two to four networks in amyloid-defined groups, after propensity matching and on Siemens scanners alone, and persisted in seven to nine after atrophy and lesion adjustment (**Supplementary Tables S24 and S37**). DMN FA also differed between MCI and AD in the primary analysis (δ = 0.171, q = 0.027) but not without the flagged sessions, after propensity matching, on Siemens scanners alone or in amyloid-defined groups.

Partial volume with cerebrospinal fluid was examined directly (post hoc). Re-tracking with one million streamlines reproduced the network effects. With sampling restricted to white-matter voxels, diffusivity still differed in 8 or 9 of the 9 networks in every contrast and retained 0.62 to 1.00 of the effect; by the prespecified rule, 11 of 12 measure-by-contrast families were not settled and FA between MCI and AD held. The restriction lowered diffusivity more in the later-stage groups, so a partial contribution of extracellular water or partial volume to the diffusivity differences is not excluded (**Supplementary Table S47**).

### 3.3 Effects depend little on connection length

Averaged over the 36 network-by-measure cells, effects on SR and LR edges did not differ in any contrast (short minus long: CN versus MCI +0.002, 95% CI −0.022 to +0.028; CN versus AD short minus long −0.007, 95% CI −0.034 to +0.023; MCI versus AD short minus long −0.009, 95% CI −0.042 to +0.026; **Table 3**), and all three differences were equivalent within ±0.05 by two one-sided tests (post hoc margin; largest bound 0.038; Supplementary Table S44). Every all-edge interval also included zero in the pooled sample, under every confound control and with the DKT parcellation (**Fig. 3; Supplementary Table S25**), although after adjustment for medial temporal volume and white-matter hyperintensities the CN–AD and MCI–AD intervals only just did (short minus long −0.031, 95% CI −0.060 to +0.001; short minus long −0.036, 95% CI −0.070 to +0.0003), with larger long-range effects in 27 and 34 of the 36 cells, so these two contrasts are not decided, equivalence was not shown under that adjustment, in amyloid-defined groups, on Siemens scanners alone or within site (**Supplementary Table S44**), and was not tested with the DKT parcellation. Tercile and quintile boundaries gave the same conclusions (**Supplementary Table S27**). With length measured along the streamlines (post hoc), every all-edge interval again included zero, with equivalence within ±0.05 in all three contrasts for the control ruler only (**Supplementary Table S43**). Fixed 70- and 140-mm boundaries, which on straight-line distance leave few long-range edges (24 of 36 cells estimable), gave larger short-range effects (CN versus MCI short minus long +0.118, 95% CI +0.072 to +0.161; CN versus AD short minus long +0.161, 95% CI +0.107 to +0.215), but those boundaries were set for tract length and are not comparable with distance classes.

**Figure 3.**
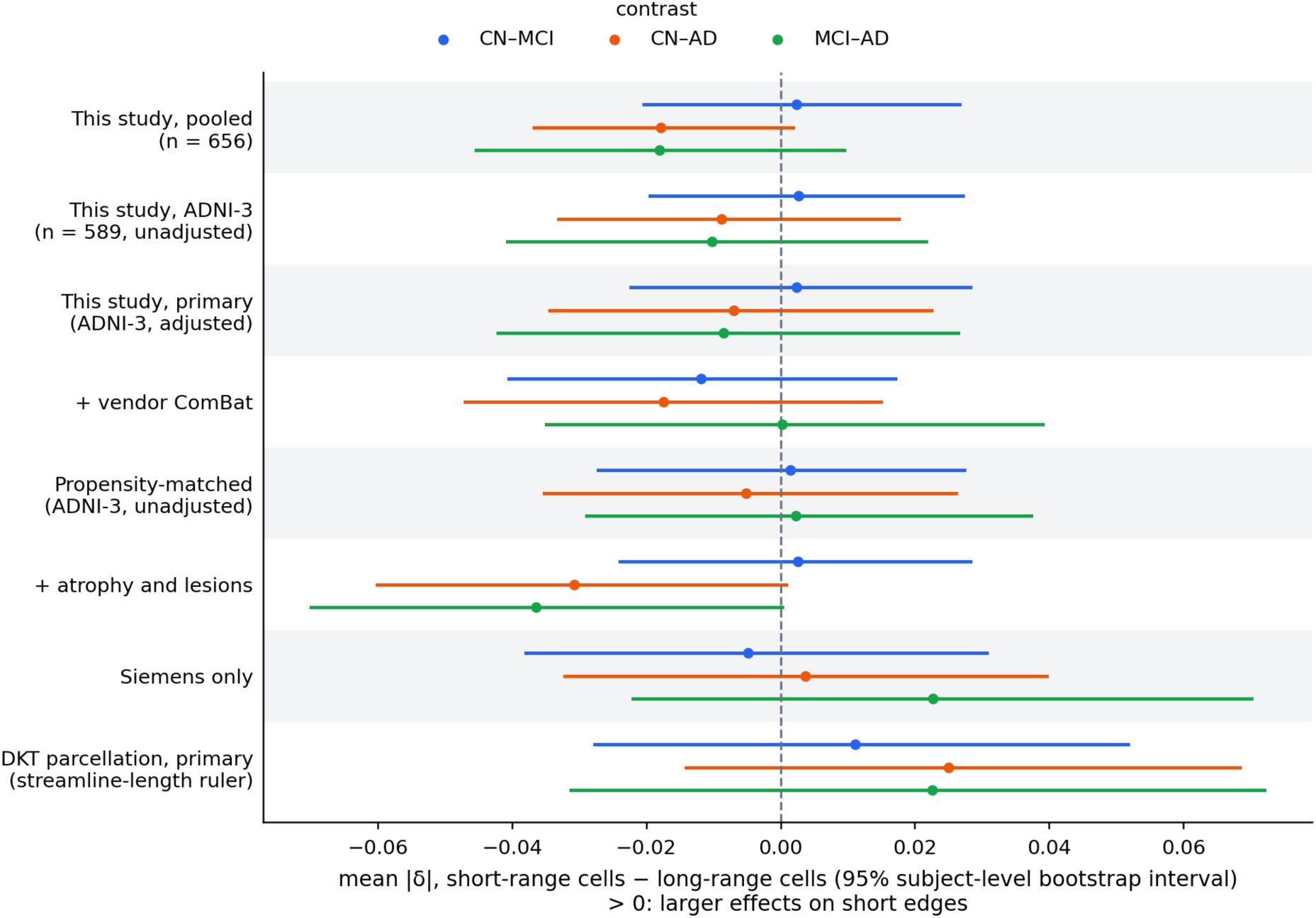
Short- versus long-range effects across analyses. Difference in mean |δ| between short- and long-range network-by-measure cells, with 95% participant-level bootstrap intervals (2,000 resamples), for the pooled sample; ADNI-3 unadjusted; the primary analysis; the primary analysis with vendor harmonisation (ComBat); ADNI-3 samples propensity-matched on age, sex, education and vendor for each contrast, without adjustment; the primary analysis with atrophy and lesion adjustment or on Siemens scanners only; and the DKT parcellation (primary analysis). Positive values, larger effects on short edges. AAL3 rows: 36 cells, short and long by the distance between region centres (≤ 46.7 mm, > 85.1 mm); DKT: 32 cells, by each participant’s mean streamline length (≤ 79.8 mm, > 152.2 mm). n: pooled CN 324, MCI 186, AD 146; ADNI-3 unadjusted, primary and ComBat CN 316, MCI 176, AD 97; propensity-matched 168/168 (CN–MCI), 154/77 (CN–AD), 142/71 (MCI–AD); atrophy and lesions CN 305, MCI 173, AD 94; Siemens only CN 205, MCI 117, AD 56; DKT CN 316, MCI 176, AD 97. Intervals with a bound within 0.005 of zero: pooled CN–AD (difference −0.018 [95% CI −0.037, +0.002]); atrophy and lesions CN–AD (difference −0.031 [95% CI −0.060, +0.001]) and MCI–AD (difference −0.036 [95% CI −0.070, +0.0003]).

**Table 3.** Short- versus long-range effect sizes across diagnostic contrasts.

| **Contrast** | **Short-range mean \|δ\|** | **Long-range mean \|δ\|** | **Larger in** | **Short − long [95% CI]** |
|---|---|---|---|---|
| CN vs MCI | 0.221 | 0.218 | Neither | +0.002 [−0.022, +0.028] |
| CN vs AD | 0.368 | 0.375 | Neither | −0.007 [−0.034, +0.023] |
| MCI vs AD | 0.187 | 0.196 | Neither | −0.009 [−0.042, +0.026] |

Mean absolute Cliff's δ across the 36 network-by-measure cells (FA, MD, RD and AxD in nine networks) per range class. The difference is given with its 95% interval from 2,000 participant-level bootstrap resamples, which respects the dependence between cells (Supplementary Tables S25 and S27); all three differences are equivalent within ±0.05 by two one-sided tests (post hoc margin; Supplementary Table S44). Primary sample (CN 316, MCI 176, AD 97), adjusted for age, sex and education. Differences are of unrounded values.

Treating length as continuous (Fig. 4; Supplementary Table S26; Supplementary Fig. S4), the whole-brain slope differed from zero by permutation only for FA in CN versus AD, an effect larger on longer connections (slope +0.038 per doubling, 95% CI +0.003 to +0.075, p = 0.030), which did not survive correction across the 12 whole-brain slope tests (q = 0.366; family-wise p = 0.229) and lost its uncorrected significance with streamline length; every other whole-brain slope had p ≥ 0.122; with each participant’s own streamline length, however, all twelve whole-brain slopes were positive (larger effects on longer connections), and that for AxD in CN versus AD had p = 0.027 (slope +0.036 per doubling, 95% CI +0.008 to +0.064; q = 0.324; Supplementary Table S43). Within limbic connections, MD and RD effects were larger on shorter connections in CN versus MCI (MD slope −0.037 per doubling, p = 0.004; RD slope −0.036, p = 0.008) and in CN versus AD (MD slope −0.041, p = 0.005; RD slope −0.045, p = 0.002), all four surviving correction across the 12 limbic slope tests (family-wise p < 0.05 for three of the four, although this permutation scheme does not control single tests; Supplementary Table S46); with streamline length, three survived with the control ruler and none with the per-participant ruler (Supplementary Table S43). With the DKT parcellation, whole-brain MD and RD slopes were negative in every contrast (larger effects on shorter connections; Supplementary Fig. S8), and the mixed model gave uncorrected diagnosis × length interactions in eight of 12 whole-brain tests, all with larger effects on shorter connections (against one with AAL3, for FA in CN versus AD, larger on longer connections). The direction of these small trends therefore depended on the measure (FA against diffusivity), the length measure and the parcellation; every slope that survived correction was an MD or RD slope favouring shorter connections: limbic with AAL3, and whole-brain and limbic in CN versus AD with DKT (Table 4; Supplementary Table S34). Edges within 5 mm of the 250-mm tracking limit made up 0.07% of connected edges.

**Figure 4.**
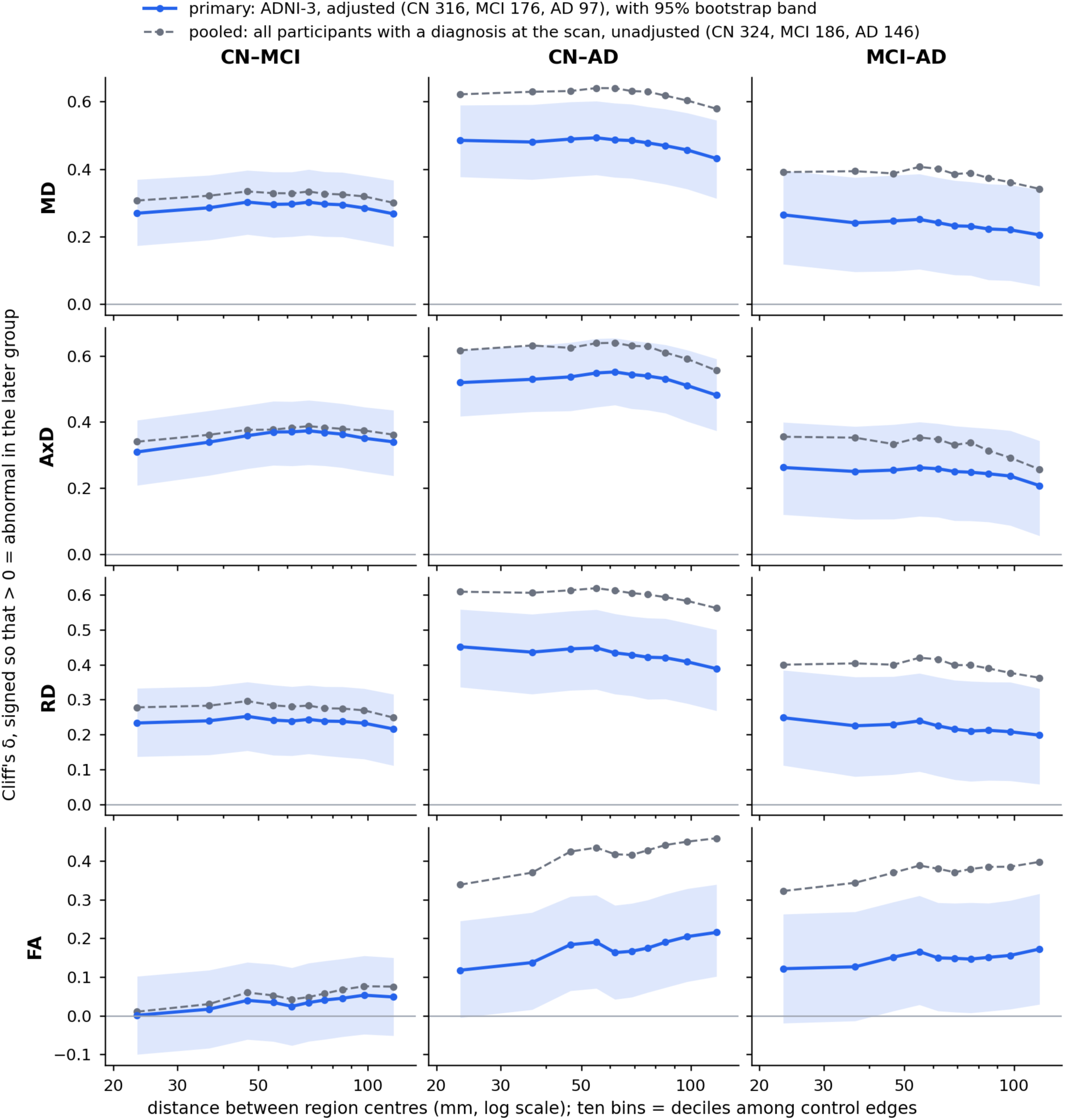
Group effect against connection length. Cliff’s δ (positive = abnormal in the later group: higher diffusivity, lower FA) in ten distance bins (deciles of the distance between region centres among control edges), whole brain, for each measure and contrast. Blue, primary analysis (CN 316, MCI 176, AD 97) with 95% bootstrap band; grey dashed, pooled sample of all participants with a diagnosis at the scan, unadjusted (CN 324, MCI 186, AD 146). Without the flagged sessions (CN 305, MCI 171, AD 87; not drawn), the primary-analysis band lies above zero in none of the ten bins for FA at MCI–AD (eight with them) and in four bins for FA at CN–AD (nine with them); for the other measures and contrasts the number of such bins changes by at most five (RD at MCI–AD: five without them, all ten with them).

**Table 4.** Direction of the length trends across analyses (primary sample).

| **Atlas and length measure** | **Edges** | **Measures** | **Slopes per doubling (range over the three contrasts)** | **Direction** | **Uncorrected p < 0.05** | **After correction (q < 0.05)** |
|---|---|---|---|---|---|---|
| AAL3, distance between region centres | Whole brain | MD, RD, AxD | −0.024 to +0.015 | Shorter in 7 of 9 | None (smallest p = 0.122) | None |
| AAL3, distance between region centres | Whole brain | FA | +0.018 to +0.038 | Longer in 3 of 3 | CN–AD (slope +0.038, p = 0.030) | None (q = 0.366) |
| AAL3, distance between region centres | Limbic | MD, RD | −0.045 to −0.017 | Shorter in 6 of 6 | CN–MCI and CN–AD (4 slopes, p = 0.002–0.008) | All 4 (q = 0.020–0.024) |
| AAL3, distance between region centres | Limbic | AxD, FA | −0.031 to −0.007 | Shorter in 6 of 6 | AxD, CN–MCI (p = 0.048) | None |
| AAL3, each participant's mean streamline length | Whole brain | FA, MD, RD, AxD | +0.003 to +0.036 | Longer in 12 of 12 | AxD, CN–AD (slope +0.036, p = 0.027) | None (q = 0.324) |
| DKT, each participant's mean streamline length | Whole brain | MD, RD | −0.052 to −0.024 | Shorter in 6 of 6 | 5 of 6 (p < 0.001 to 0.045) | MD and RD, CN–AD (q = 0.039 and 0.006) |
| DKT, each participant's mean streamline length | Whole brain | FA, AxD | −0.029 to +0.006 | Shorter in 4 of 6 | None | None |
| DKT, each participant's mean streamline length | Limbic | MD, RD | −0.058 to −0.030 | Shorter in 6 of 6 | CN–MCI and CN–AD (4 slopes, p < 0.001 to 0.023) | MD and RD, CN–AD (q = 0.012 and 0.006) |
| DKT, each participant's mean streamline length | Limbic | AxD, FA | −0.046 to −0.013 | Shorter in 6 of 6 | FA, CN–AD (slope −0.046, p = 0.014) | None (q = 0.056) |

Slope: rank-based change in Cliff's δ per doubling of edge length, with δ signed so that positive values indicate abnormality in the later group; a negative slope means larger effects on shorter connections and a positive slope larger effects on longer connections. Ranges and counts are over the measures listed and the three contrasts (CN–MCI, CN–AD, MCI–AD); Direction counts the slopes of that sign. p, permutation test; q, Benjamini–Hochberg over the 12 slope tests of each region and analysis (four measures in three contrasts). Primary sample (CN 316, MCI 176, AD 97), adjusted for age, sex and education. Distance between region centres: Supplementary Table S26 and Supplementary Fig. S4; each

### 3.4 Exception edges

Exception-edge effects were smaller than effects over all edges on average (Supplementary Table S25). The largest were subcortical LR-exception AxD in CN versus MCI (δ = −0.313, q = 2.1 × 10⁻⁸), limbic LR-exception RD in CN versus AD (δ = −0.534, q = 1.9 × 10⁻¹⁶) and salience/ventral attention LR-exception AxD in MCI versus AD (δ = −0.306, q = 2.8 × 10⁻⁴; Table 5).

**Table 5.** Leading effect by connectome granularity and diagnostic contrast (primary sample).

| **Granularity** | **Contrast** | **Leading network** | **Measure** | **Direction** | **Cliff's δ** | **q (BH-FDR)** |
|---|---|---|---|---|---|---|
| Whole brain | CN–AD | Subcortical | AxD | Higher in AD | −0.552 | 2.4×10<sup>−20</sup> |
| Whole brain | CN–MCI | Limbic = DMN | AxD | Higher in MCI | −0.373 | 2.3×10<sup>−13</sup> |
| Whole brain | MCI–AD | Subcortical | AxD | Higher in AD | −0.266 | 2.5×10<sup>−4</sup> |
| SR/LR edges | CN–AD | DMN | SR-AxD | Higher in AD | −0.553 | 3.6×10<sup>−17</sup> |
| SR/LR edges | CN–MCI | Limbic | SR-AxD | Higher in MCI | −0.396 | 3.6×10<sup>−14</sup> |
| SR/LR edges | MCI–AD | Subcortical | SR-AxD | Higher in AD | −0.276 | 0.001 |
| Exceptions | CN–AD | Limbic | LRexc-RD | Higher in AD | −0.534 | 1.9×10<sup>−16</sup> |
| Exceptions | CN–MCI | Subcortical | LRexc-AxD | Higher in MCI | −0.313 | 2.1×10<sup>−8</sup> |
| Exceptions | MCI–AD | Salience/VAN | LRexc-AxD | Higher in AD | −0.306 | 2.8×10<sup>−4</sup> |

Negative δ indicates a higher value in the later-stage group. SR, short-range; LR, long-range; exc, EDR-exception edges; DMN, default mode network; Salience/VAN, salience/ventral attention network; BH-FDR, Benjamini–Hochberg false discovery rate. Leading effect: the largest |δ| among effects of the four diffusion measures with q < 0.05; A = B: within 0.005 of the largest |δ|, δ and q of the first. Primary sample (CN 316, MCI 176, AD 97); exception cells include only participants with exceptions of that class (for example limbic long-range exceptions: CN 293, MCI 165, AD 94). q, Benjamini–Hochberg within the families of Section 2.6 (whole brain: the three contrasts; length classes and exceptions: the nine networks). Full ranked results in Supplementary Tables S2 to S19.

Among exception edges, LR exceptions were more affected than SR exceptions in CN versus AD (short minus long −0.071, 95% CI −0.118 to −0.029). The interval excluded zero in the pooled sample, within ADNI-3 without adjustment, after vendor harmonisation, after propensity matching, in amyloid-defined groups, without the flagged sessions, with three million streamlines, with the DKT parcellation and with streamline-count weights, but not after adjustment for medial temporal volume and white-matter hyperintensities (short minus long −0.016, 95% CI −0.059 to +0.030, on Siemens scanners alone (short minus long −0.047, 95% CI −0.100 to +0.008) or with FA as the edge weight, which leaves exceptions in 20 of the 36 cells (short minus long +0.052, 95% CI −0.093 to +0.133) (Supplementary Tables S25, S34 and S36); with streamline length its upper limits lay near zero (−0.001 and −0.006; Supplementary Table S43). For MCI versus AD the interval only just excluded zero (short minus long −0.057, 95% CI −0.104 to −0.003) and fell on either side of zero with other bootstrap seeds, so this contrast is not decided.

### 3.5 A stable core of exceptional connections whose coverage tracks overall connectivity

In total, 1,199 distinct edges were an exception in at least one participant, and 57% of them occurred in fewer than 5% of participants. In all, 193 edges were exceptions in more than half of the 671 participants (**Fig. 5; Supplementary Table S40**): 65 short-, 87 mid- and 41 long-range; 65 joined two regions of the same network and 5 joined left–right homologues. Eleven edges were exceptions in every participant, mostly adjacent sensorimotor and frontal pairs (**Table 6**). The core was stable: the median Dice overlap of cores defined in random halves was 0.98 in the pooled sample and 0.97 in the primary sample (**Dice 0.96** within CN in both; **Supplementary Table S29**). It was largely shared with a core defined from streamline counts (177 of 200 edges; Dice 0.90), whereas with FA as the edge weight only one edge was shared by more than half of participants (**Supplementary Table S34**), so the core reflects connection strength.

**Figure 5.**
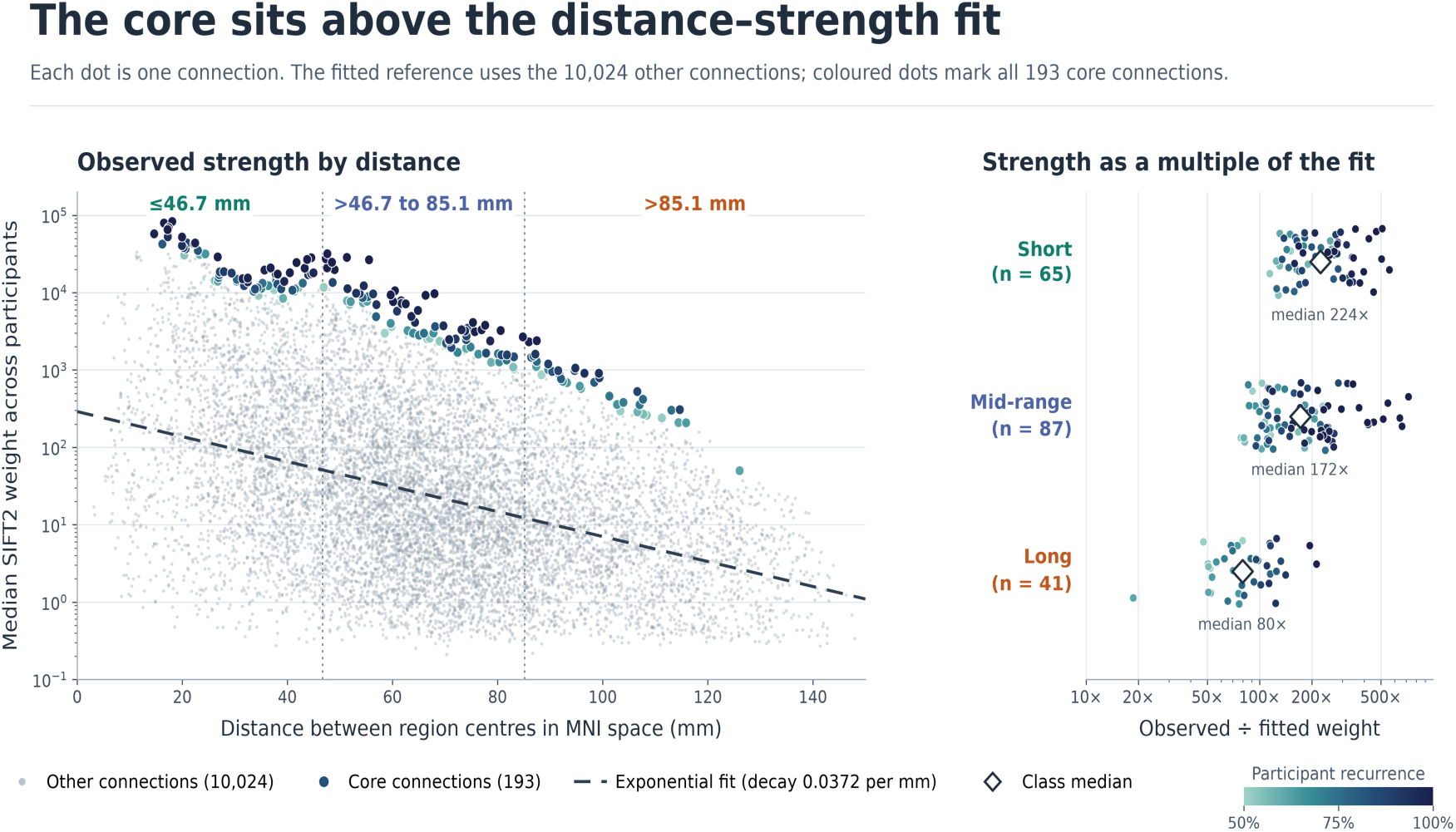
The exception core and the distance–strength relation. Left: the median SIFT2 weight of each connection across the 671 participants not enrolled with subjective memory concern (an absent connection counts as 0), against the distance between its region centres in MNI space. The 10,217 connections with a median weight above 0 are shown: 10,024 other connections (grey) and the 193 core connections. Core connections are coloured by recurrence, the share of participants in whom the connection was an EDR exception (50% to 100%). Dashed curve: least-squares fit of ln(weight) on distance to the 10,024 other connections (decay 0.0372 per mm; fitted in each participant separately, median decay 0.0374 per mm, interquartile range 0.0360–0.0387). Dotted lines: the length-class boundaries (46.7 and 85.1 mm, the first and third quartiles of distance in controls). Right: each core connection’s median weight divided by the fitted weight at its distance, by length class (short, n = 65; mid-range, n = 87; long, n = 41); vertical position within a class is jitter only. Diamonds: class medians (short 224×, mid-range 172×, long 80×). The other connections lay at a median of 0.93× the fitted weight (99th percentile 96×). Exceptions were defined within each participant as connections whose weight exceeded the mean of connections at a similar distance by more than three standard deviations; the exponential fit is a visual reference and is not part of that rule

**Figure 5.**
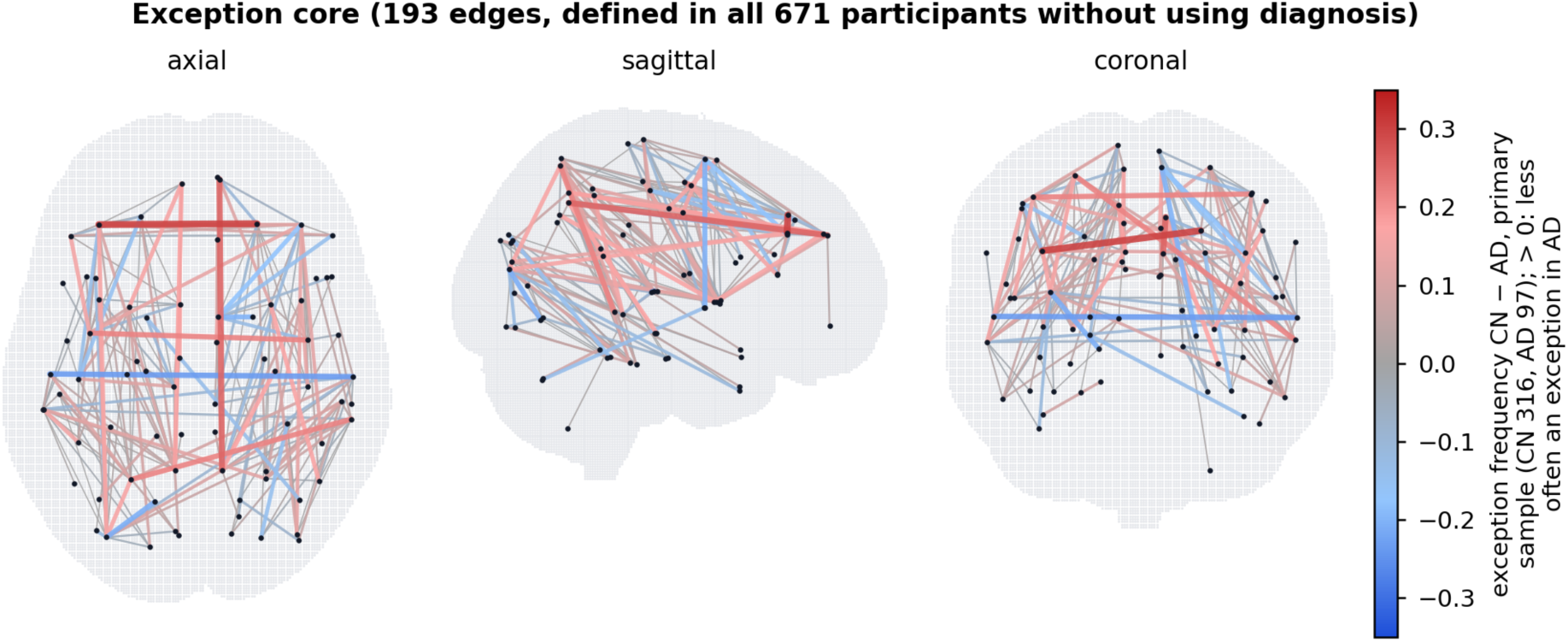
The shared exception core. The 193-edge consensus core (edges that are EDR exceptions in more than half of the 671 participants not enrolled with subjective memory concern; the definition uses no diagnosis, and the 656 participants with a diagnosis at the scan give the same edges) in axial, sagittal and coronal projection, coloured and weighted by the difference in exception frequency between CN and AD (CN − AD) in the primary sample (CN 316, AD 97): red, less often an exception in AD (116 edges, by up to 0.30 in exception frequency); blue, more often (64 edges, by up to 0.23 in exception frequency); 13 edges have the same frequency in both groups; median difference +0.010.

**Table 6.**
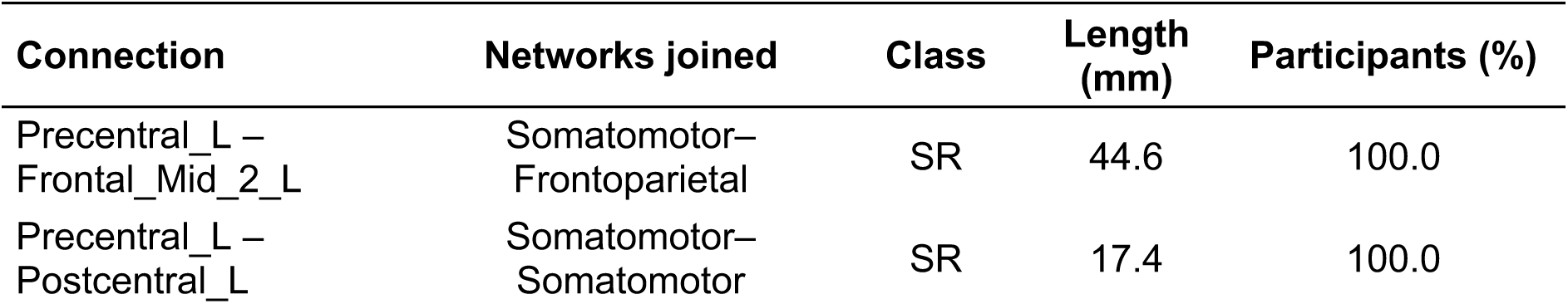
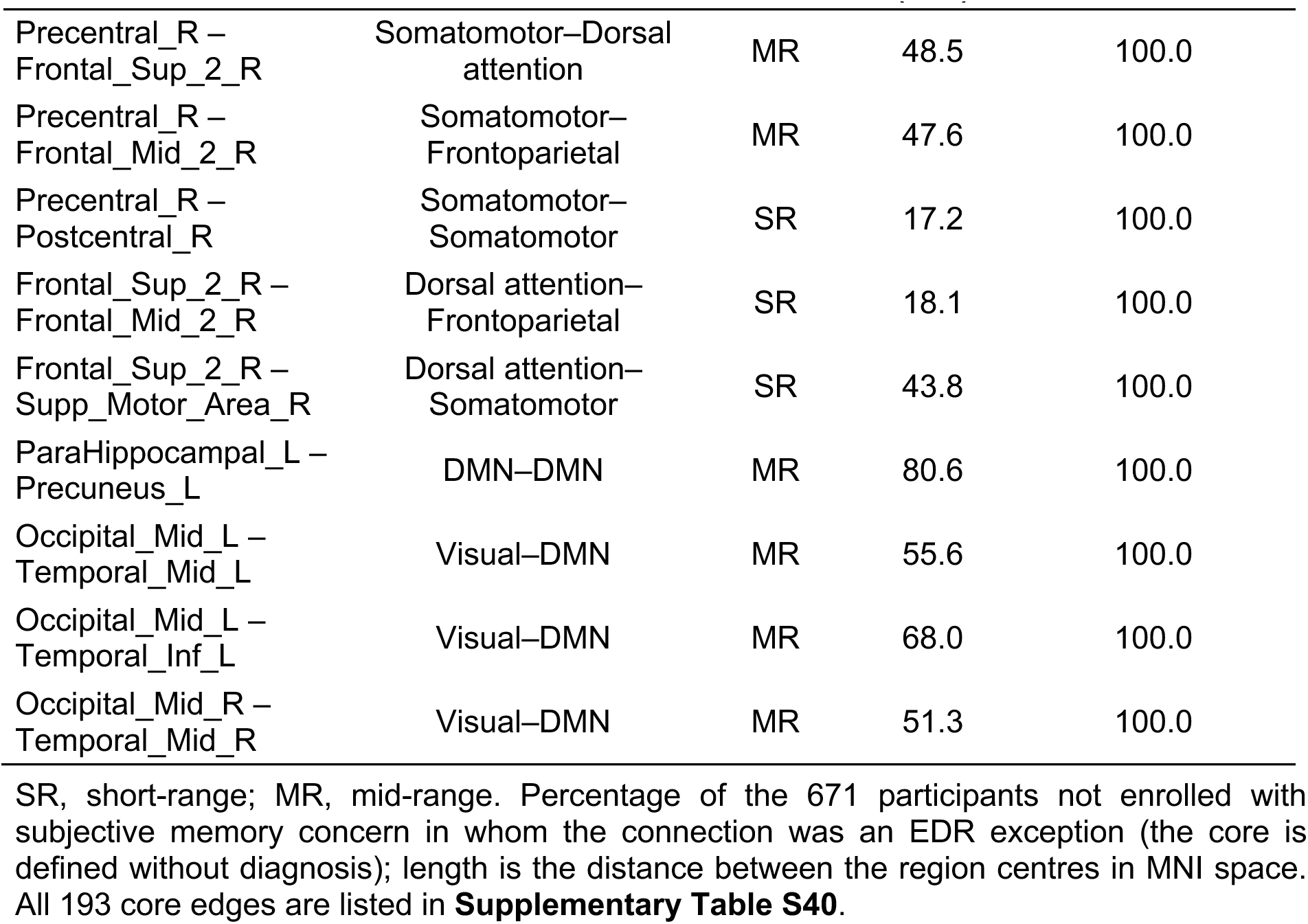
The 11 core exception connections expressed in every participant.

| **Connection** | **Networks joined** | **Class** | **Length (mm)** | **Participants (%)** |
|---|---|---|---|---|
| Precentral_L – Frontal_Mid_2_L | Somatomotor–Frontoparietal | SR | 44.6 | 100.0 |
| Precentral_L – Postcentral_L | Somatomotor–Somatomotor | SR | 17.4 | 100.0 |
| Precentral_R – Frontal_Sup_2_R | Somatomotor–Dorsal attention | MR | 48.5 | 100.0 |
| Precentral_R – Frontal_Mid_2_R | Somatomotor–Frontoparietal | MR | 47.6 | 100.0 |
| Precentral_R – Postcentral_R | Somatomotor–Somatomotor | SR | 17.2 | 100.0 |
| Frontal_Sup_2_R – Frontal_Mid_2_R | Dorsal attention–Frontoparietal | SR | 18.1 | 100.0 |
| Frontal_Sup_2_R – Supp_Motor_Area_R | Dorsal attention–Somatomotor | SR | 43.8 | 100.0 |
| ParaHippocampal_L – Precuneus_L | DMN–DMN | MR | 80.6 | 100.0 |
| Occipital_Mid_L – Temporal_Mid_L | Visual–DMN | MR | 55.6 | 100.0 |
| Occipital_Mid_L – Temporal_Inf_L | Visual–DMN | MR | 68.0 | 100.0 |
| Occipital_Mid_R – Temporal_Mid_R | Visual–DMN | MR | 51.3 | 100.0 |

SR, short-range; MR, mid-range. Percentage of the 671 participants not enrolled with subjective memory concern in whom the connection was an EDR exception (the core is defined without diagnosis); length is the distance between the region centres in MNI space. All 193 core edges are listed in **Supplementary Table S40**.

Mean coverage of the core in the primary sample was 0.818 in CN, 0.810 in MCI and 0.799 in AD (Table 7); no contrast reached q < 0.05 (CN versus MCI δ = 0.059, q = 0.283; CN versus AD δ = 0.161, q = 0.056; MCI versus AD δ = 0.102, q = 0.251). The CN–AD difference reached q < 0.05 in the pooled sample, within ADNI-3 without adjustment, after vendor harmonisation and after propensity matching, but not after atrophy and lesion adjustment, in amyloid-defined groups or on Siemens scanners alone. With a core defined in a random half of the controls and tested in the others, coverage was lower in AD than in CN (median δ 0.250, significant in 99.8% of splits) and then in MCI (median δ 0.158, significant in 82% of splits), but lower coverage in MCI than in CN was significant in only 22% of splits (Supplementary Table S28; Supplementary Fig. S5); the CN–MCI difference depended on the exception threshold, the edge weight, propensity matching and the number of streamlines (Supplementary Tables S23, S28, S34 and S36).

**Table 7.** Coverage of the 193-edge exception core by diagnostic group (primary sample).

| **Measure** | **CN** | **MCI** | **AD** | **δ (CN–MCI), q** | **δ (CN–AD), q** | **δ (MCI–AD), q** | **Controls-only core, median δ (CN–MCI / CN–AD / MCI–AD)** |
|---|---|---|---|---|---|---|---|
| Core coverage | 0.818 | 0.810 | 0.799 | 0.059, 0.283 | 0.161, 0.056 | 0.102, 0.251 | 0.099 / 0.250 / 0.158 |

Coverage is the proportion of the 193 core edges (core defined in all 671 participants not enrolled with subjective memory concern) expressed as exceptions in each participant (group means, primary sample: CN 316, MCI 176, AD 97); δ and q after adjustment for age, sex and education. The controls-only core is defined in a random half of the CN participants (158) and tested in the remaining 158 CN and all MCI and AD participants (median of 500 splits). Positive δ indicates a lower value in the later-stage group. q: Benjamini–Hochberg across the three contrasts. After adjustment for edge density and total connection strength, no contrast differs (Supplementary Table S28).

Three analyses indicate that the coverage difference follows overall connectivity rather than a selective loss of the core. First, adjustment for edge density and total connection strength removed every coverage difference (core recomputed in the primary sample: CN versus AD δ = 0.205, p = 0.003 before adjustment; after it, CN versus MCI δ = −0.036, p = 0.518; CN versus AD δ = −0.057, p = 0.397; MCI versus AD δ = −0.020, p = 0.787; pooled sample p ≥ 0.199; Supplementary Table S28). With cores defined on streamline length (Jaccard 0.27 with the main core), coverage was lower in AD than in CN (q ≤ 0.003) and than in MCI (q ≤ 0.023) and, as for the main core, not after adjustment in the primary sample; in the pooled sample it remained lower after adjustment in three of the four contrasts with AD, a difference that disappeared without the 53 ADNI-2 participants (**Supplementary Table S43**). In a beta regression (post hoc), coverage was lower in AD than in CN by 1.44 percentage points (95% CI −2.63 to −0.28), but not once edge density and total SIFT2 were included, and a cross-sectional decomposition attributed the difference to edge density, with a direct part of opposite sign; a similar reading held with total SIFT2 scaled by each session’s proportionality coefficient μ (Smith et al., 2022; **Supplementary Table S42**). Second, core edges showed smaller group differences in strength than non-core edges matched on strength and length (CN versus MCI mean |δ| 0.061 against 0.070, p = 0.004; CN versus AD mean |δ| 0.115 against 0.144, p < 0.001; MCI versus AD mean |δ| 0.084 against 0.096, p = 0.004; Supplementary Table S30). Third, a core built from as many of each participant’s strongest edges as that participant had exceptions, defined without the exception rule (post hoc; 220 edges in more than half of participants, none long-range), showed a larger CN–AD coverage difference than the exception core (δ 0.262 against 0.161; difference in δ −0.101, 95% CI −0.199 to −0.005) and could not be told apart from it in the other contrasts (**Supplementary Table S41**). Per-network exception burden and strength differed between groups in both directions (51 of 108 cells in the pooled, unadjusted sample; CN versus AD, 14 cells higher and 14 lower in AD), and short-range exception burden was more often lower than higher in the latter group (8 of 13 significant cells); **Supplementary Table S39**).

### 3.6 Connectome measures and cognitive severity

Scores within 180 days of the scan were available for 511 to 584 of the 589 primary participants for the four primary outcomes (Table 8; median interval 7–8 days). Covariates alone explained little (out-of-sample R² 0.04 for CDR sum of boxes and 0.10 for ADAS-Cog 13); adding the connectome raised R² by +0.098 to +0.222 for the four primary outcomes, every interval above zero, to R² 0.24 and 0.32 for these two scores, against R² 0.65 and 0.66 with diagnosis (Table 8, Fig. 6; Supplementary Table S31).

**Figure 6.**
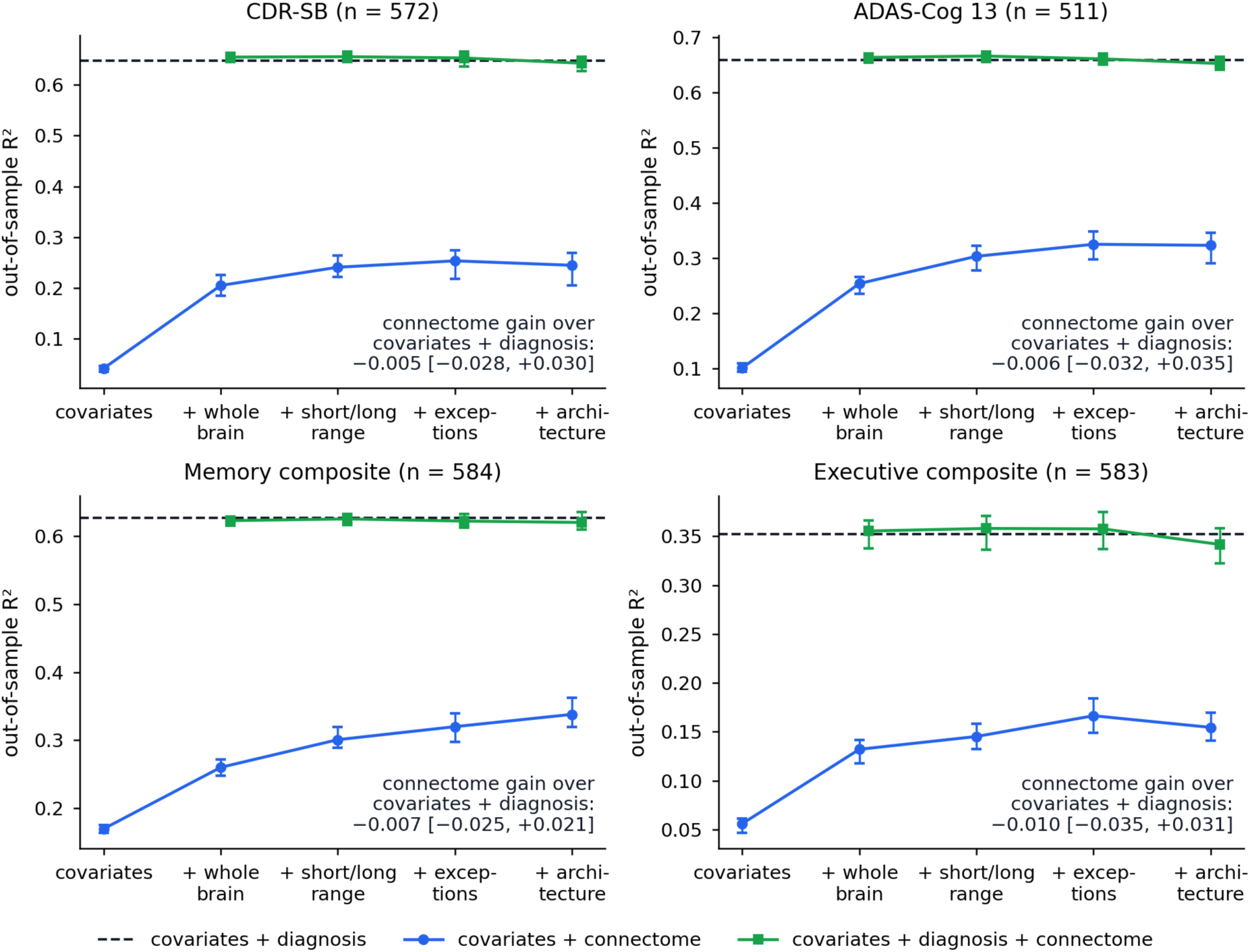
What the connectome adds to the prediction of cognition. Out-of-sample R² (20 repeats of five-fold cross-validation) for CDR sum of boxes, ADAS-Cog 13 and the memory and executive composites as connectome feature families are added to age, sex and education (blue) and to these covariates plus diagnosis at the scan (green); dashed line, covariates plus diagnosis. Bars, the 2.5th to 97.5th percentiles of R² over the 20 repeats: they show the spread over cross-validation repeats, not the uncertainty of a gain. Lower right of each panel: the gain from adding all four connectome families to covariates plus diagnosis, with its 95% bootstrap interval (2,000 resamples of participants); every interval includes zero. The diagnosis at the scan comes from the same visits as the scores, so this comparison is partly circular. The gain from adding all four families to the covariates alone lies above zero for CDR sum of boxes (R² gain +0.203 [95% CI +0.125, +0.301]), ADAS-Cog 13 (R² gain +0.222 [95% CI +0.139, +0.322]), the memory composite (R² gain +0.168 [95% CI +0.117, +0.240]) and the executive composite (R² gain +0.098 [95% CI +0.051, +0.159]). Primary sample with a score within 180 days of the scan: CDR sum of boxes n = 572, ADAS-Cog 13 n = 511, memory composite n = 584, executive composite n = 583.

**Table 8.** Out-of-sample prediction of cognitive scores by diagnosis, connectome and both (primary sample).

| **Score** | **n (CN / MCI / AD)** | **Cov + Dx, R<sup>2</sup>** | **Cov + Conn, R<sup>2</sup>** | **Cov + Dx + Conn, R<sup>2</sup>** | **Gain over Dx [95% CI]** | **Gain within MCI [95% CI]** |
|---|---|---|---|---|---|---|
| CDR sum of boxes | 572 (304 / 171 / 97) | 0.647 | 0.245 | 0.642 | −0.005 [−0.028, +0.030] | −0.008 [−0.040, +0.024] |
| ADAS-Cog 13 | 511 (282 / 146 / 83) | 0.659 | 0.323 | 0.652 | −0.006 [−0.032, +0.035] | −0.130 [−0.245, −0.013] |
| Memory composite | 584 (314 / 173 / 97) | 0.627 | 0.338 | 0.620 | −0.007 [−0.025, +0.021] | −0.023 [−0.114, +0.095] |
| Executive composite | 583 (314 / 173 / 96) | 0.352 | 0.155 | 0.342 | −0.010 [−0.035, +0.031] | −0.059 [−0.106, −0.002] |
| MMSE | 582 (313 / 173 / 96) | 0.540 | 0.248 | 0.528 | −0.012 [−0.036, +0.028] | −0.063 [−0.165, +0.038] |
| FAQ | 493 (272 / 136 / 85) | 0.682 | 0.229 | 0.664 | −0.017 [−0.036, +0.016] | −0.006 [−0.017, +0.010] |

Cov, covariates (age, sex and education); Dx, diagnosis at the scan; Conn, connectome. Mean out-of-sample R<sup>2</sup> over 20 repeats of five-fold cross-validation (ridge regression; covariates age, sex and education). Connectome: all four connectome families, the set used in the prespecified key comparison (covariates + diagnosis + connectome against covariates

Added to diagnosis, the connectome changed R² by −0.010 to −0.005 for the four primary outcomes, every interval including zero (**Supplementary Table S32**). The same held with vendor harmonised within each training fold, with vendor indicators in the baseline (harmonised gains over diagnosis −0.015 to −0.007; **Supplementary Table S45**), without the flagged sessions, in the pooled sample and with precision-flagged composite scores. With Extra Trees, the connectome improved on that learner’s own covariates-plus-diagnosis model (R² gain +0.042 to +0.082) but not on the best baseline (**Supplementary Table S45**). The permutation test nevertheless indicated that the connectome carried information beyond diagnosis (p = 0.002 to 0.008 for the four primary outcomes and MMSE; **Supplementary Table S45**). Once diagnosis and the whole-brain and length-class features were in the model, exception and architecture features added nothing for any score. Within MCI no gain was above zero, and for ADAS-Cog 13 and the executive composite the connectome model predicted worse than covariates alone (**Supplementary Table S33**); for the executive composite this did not hold with vendor harmonised inside the folds (**Supplementary Table S45**). Of 126 within-diagnosis partial correlations, 34 survived correction, all within AD; in every significant correlation with diffusivity, higher diffusivity went with worse scores (**Supplementary Fig. S6**).

## 4 Discussion

Across the AD spectrum, white-matter change was widespread but depended little on connection length. In a protocol-controlled ADNI sample analysed with one prespecified pipeline, tensor diffusivity along connections was higher in MCI and AD than in CN in every functional network, and FA was lower in AD in six of nine networks. Short- and long-range effects did not differ and were equivalent within a small post hoc margin in the primary analysis. The length slopes that survived correction were small, involved only MD and RD, and all showed larger effects on shorter connections: in limbic connections in CN versus MCI and CN versus AD (with two of the three length measures), and with the DKT parcellation also over the whole brain and in limbic connections in CN versus AD. No slope favouring longer connections survived correction. Connections much stronger than expected for their length formed a stable, anatomically coherent core whose lower coverage in AD tracked overall connectivity. Connectome measures explained cognitive severity beyond demographics but added little to the diagnosis made at the same visit. Below, we first set this length-independent pattern against ageing and multiple sclerosis (Section 4.1), then consider what the diffusivity and anisotropy differences may reflect, including extracellular water (Section 4.2), what the exception core does and does not show (Section 4.3) and why the connectome added little to diagnosis in explaining cognition (Section 4.4), before setting out the limitations of the study (Section 4.5).

### 4.1 White-matter change in AD is broadly independent of connection length

Our central hypothesis, that white-matter change in AD would be larger on long-range connections, as it is in ageing and multiple sclerosis, was not supported, and this negative result is informative. In multiple sclerosis, long-range connections lose more FA and fibre count (Meijer et al., 2020), and in healthy ageing long-range strength declines proportionally more than short-range strength (Chakraborty et al., 2025; Petkoski et al., 2023). The myelin-breakdown model predicts a similar long-range vulnerability in AD, because late-myelinating association fibres are thought to be the most susceptible (Bartzokis, 2004). However, across the AD spectrum we found no such pattern. Over all connections, the short-minus-long difference was close to zero in every contrast, its interval included zero under every confound control (after atrophy and lesion adjustment), with a second parcellation and with streamline length, and continuous analyses showed small trends whose direction depended on the tensor measure (FA or diffusivity), the length measure and the parcellation. The two slopes with p < 0.05 that favoured longer connections (FA in CN versus AD with distance between region centres; AxD in CN versus AD with each participant’s streamline length) did not survive correction, whereas MD and RD slopes favouring shorter connections did, in limbic connections and, with the DKT parcellation, across the whole brain in CN versus AD.

Several considerations bound this conclusion. Intervals that include zero show no detectable difference; equivalence at ±0.05 was shown in the primary analysis but with a margin chosen after the intervals were known, and not under every confound control or length measure. A natural next step is a hierarchical model of network-specific length dependence, which could test whether local effects, such as the limbic slopes that favoured shorter connections and partly depended on how length was measured, reflect network-specific vulnerability. The length classes are defined on straight-line distance, which underestimates the paths along which diffusion was sampled; this is why the all-edge analysis was repeated with two streamline-based length measures, which gave the same results. Finally, the comparison with ageing is indirect: median streamline length was similar in the three groups (111 to 113 mm), so the tract shortening described in ageing (Chakraborty et al., 2025; Petkoski et al., 2023) was not seen between groups, and we did not test age effects within this cohort.

A broadly length-independent increase in diffusivity is more consistent with processes that act on white matter wherever it lies and extracellular water (possibly reflecting inflammation; Dumont et al., 2019), vascular injury (Ji et al., 2017) or degeneration secondary to widespread cortical pathology than with a gradient of vulnerability along connection length. Long-distance connections are thought to diversify regional inputs and outputs rather than merely shorten paths (Betzel & Bassett, 2018); that they were not preferentially affected in AD may bear on how network dynamics are maintained, although we measured neither dynamics nor coupling.

Among exception edges, long-range exceptions were more affected than short-range ones in CN versus AD in the primary analysis. This difference rests on sparse exception subsets, whose effects were on average smaller than those over all edges, and did not hold after atrophy and lesion adjustment or on Siemens scanners alone; it should be confirmed in an independent cohort before it is interpreted.

### 4.2 Diffusivity, anisotropy and extracellular water

The most consistent finding of the present study was a widespread increase in diffusivity, present from the MCI stage and robust to harmonisation, matching, a single scanner vendor, consistent edges, a second parcellation, fewer streamlines and the removal of flagged sessions, as well as to family-wise error control across networks. This agrees with ADNI region-based studies in which diffusivity changes were more widespread than FA changes (Nir et al., 2013; Zavaliangos-Petropulu et al., 2019) and is compatible with fibre-specific reductions in AD, although those were more selective (Mito et al., 2018). FA was lower in AD in fewer networks, and the number depended on the sample and on atrophy and lesion adjustment: six within ADNI-3, nine in the pooled sample, which includes AD participants scanned under ADNI-2, and nine after atrophy and lesion adjustment. Findings that depend on FA should therefore be tested within one acquisition protocol and with and without such adjustment.

Two cautions apply. First, single-shell tensor measures at b = 1000 s/mm² are sensitive to extracellular free water and to partial volume with cerebrospinal fluid, which raise MD, RD and AxD and lower FA (Pasternak et al., 2009). Free water is higher in the white matter of MCI and AD (Dumont et al., 2019) and free water and free-water-corrected tissue measures relate differently to cognition (Ji et al., 2017). No free-water correction was applied here; adjustment for medial temporal volume and white-matter hyperintensities addresses atrophy only indirectly, and white-matter-restricted sampling lowered diffusivity more in the later-stage groups, so a partial contribution of extracellular water to the diffusivity differences, and to their size relative to the FA differences, is not excluded. AxD and RD should likewise not be read as specific markers of axonal or myelin pathology (Beaulieu, 2002; Wheeler-Kingshott & Cercignani, 2009). Second, the design is cross-sectional: the higher diffusivity in MCI and the lower FA in AD describe differences between groups and do not establish that diffusivity changes precede anisotropy changes within individuals; cohort composition, residual protocol effects and differing power across contrasts may also shape the apparent staging.

### 4.3 The exception core

Whole-brain models suggest that rare connections much stronger than their length predicts contribute disproportionately to information processing (Deco et al., 2021), so we asked whether such connections form an architecture shared across individuals and whether AD alters it. The exception rule did identify a reproducible wiring object. Most exceptional edges were individual, yet a core of 193 edges recurred across participants with near-perfect split-half stability and was anatomically coherent, including adjacent frontal and sensorimotor pairs. Its coverage was lower in AD with a core defined in controls alone, so the difference is not an artefact of circular definition. Three findings nevertheless indicate that the core is better read as a stable description of the strongest wiring in this cohort than as an independent architectural target of disease. The coverage differences disappeared after adjustment for edge density and total connection strength in the primary sample, in rank-based and beta-regression models and with μ-scaled connection strength; core edges carried smaller group differences in strength than matched non-core edges; and a size-matched core of the strongest edges, defined without the exception rule, differed at least as much between groups, so the rule was not shown to add sensitivity. Because the rule is applied to SIFT2 weights that vary with overall connectivity, lower coverage may arise partly as a mechanical consequence of the measurement rule. With FA as the edge weight almost no shared core emerged, which confirms that the core reflects connection strength, and with streamline length the core changed substantially (Jaccard 0.27), so its composition depends on how length is measured.

These adjustments have limits. Edge density and total connection strength may be mediators on the pathway from diagnosis to coverage rather than confounders, so adjusting for them may remove a genuine disease effect; the decomposition is cross-sectional and attributes the CN–AD difference to edge density, which largely indexes tractography output; smaller strength differences in core edges do not exclude a selective loss of coverage at stable strength; and coverage was not benchmarked against degree- or strength-preserving null models. Selective targeting of the core therefore cannot be inferred from these data.

### 4.4 Relation to cognition

Connectome measures explained a substantial share of cognitive severity beyond age, sex and education, but added little to the diagnosis made at the same visit, also with vendor harmonisation and, against the best baseline, a non-linear learner. ADNI’s diagnostic criteria rest on the CDR and memory testing, and diagnosis and scores come from the same visits, so the diagnosis absorbs most of the variance that the connectome shares with cognition, and an interval of the gain that includes zero does not mean the connectome carries no information, as the permutation test showed. Other learners, multi-task models and diagnosis-orthogonalized outcomes were not tested. Within diagnostic groups, associations were confined to AD, where higher diffusivity went with worse scores; within MCI the connectome did not improve on covariates.

### 4.5 Limitations

Diagnostic groups were taken from ADNI’s diagnosis at the visit nearest the scan. For 21 primary participants no visit fell within 180 days of the scan, so their diagnosis was the one shared by the visits before and after it. Only 97 participants had a diagnosis of AD at an ADNI-3 scan, which limits power in the AD contrasts. Amyloid PET within 180 days of the scan was available for 350 of the 589 primary participants, including 48 amyloid-positive participants with AD, so Alzheimer pathology cannot be fully separated from other causes of impairment. Cognitive scores were available for only 83 to 97 participants with AD, so estimates within AD are imprecise. Distortion correction relied on a synthetic undistorted image, because field maps were not acquired for every scanner; sessions in which it appeared to fail were flagged and the analyses repeated without them. Tractography has known limits for crossing fibres and for assigning lengths; for uniformity only the b = 1000 s/mm² shell was modelled, with single-tissue deconvolution and the diffusion tensor. Connections longer than 250 mm were not tracked. The network mapping is approximate, the brainstem could not be analysed, and the second parcellation differs in its limbic regions (6 regions against 18 in AAL3). Exception subsets are sparse in some networks. The 36 network-by-measure cells are not independent; every diffusivity count held under family-wise control across networks, but borderline results — FA, MCI–AD contrasts and slopes on length should be treated as provisional.

## 5 Conclusions

White-matter tensor diffusivity is higher in MCI and AD than in cognitively normal participants across functional networks, and FA is lower once AD is established, in fewer networks. On average, short and long connections are affected alike; the only length dependence that survived correction was small, with larger MD and RD effects on shorter connections in limbic connections and, with a second parcellation, across the whole brain. Unlike healthy ageing and multiple sclerosis, and contrary to the prediction of the myelin-breakdown model, white-matter change across the AD spectrum shows no preferential long-range vulnerability. A stable core of exceptionally strong connections recurs across individuals, but its coverage differences covary with overall connectivity and are no larger than those of the strongest edges. Connectome measures add little to the same-visit diagnosis in explaining cognition, a partly circular comparison. Because single-shell tensor measures are sensitive to extracellular water, free-water-corrected and fibre-specific measures, longitudinal data and direct comparison with ageing in the same cohort will be needed to establish whether these group differences reflect tissue change, how they progress within individuals, and how they relate to communication between regions (Sorrentino et al., 2021).

## Data and Code Availability

ADNI data are available to qualified investigators from the Laboratory of Neuro Imaging (adni.loni.usc.edu) under the ADNI Data Use Agreement. The code for the processing recipe and for every analysis reported here is available at

– https://github.com/p22ai003-tech/adni-structural-connectome
– release sc-analysis, archived at Zenodo: https://doi.org/10.5281/zenodo.24669445

Derived connectome matrices and participant-level measures cannot be distributed by the authors under the ADNI Data Use Agreement; they can be regenerated from ADNI data with the code and will be submitted to the ADNI study principal investigator, who decides on their distribution through the ADNI repository.

## Author Contributions

Sabeesh Ethiraj: Conceptualization, Methodology, Software, Formal analysis, Investigation, Data curation, Visualization, Writing – original draft. Swatantra Dhara: Methodology, Software, Writing – review & editing, Priyanka Chakraborty: Methodology, Software, Formal analysis, Writing – review & editing, Arpan Banerjee: Methodology, Supervision, Writing – review & editing Dipanjan Roy: Conceptualization, Methodology, Supervision, Writing – review & editing.

## Declaration of the Use of AI

Generative AI tools were used to write parts of the analysis code where shell commands were converted to python code to enable running on notebooks, and to run some analyses under the author’s direction. For all remaining analysis in house codes and open access tools were used. All the numbers, interpretations and references were checked manually by the authors, who take full responsibility for the content.

## Acknowledgements

Data used in preparation of this article were obtained from the Alzheimer’s Disease Neuroimaging Initiative (ADNI) database (adni.loni.usc.edu). As such, the investigators within the ADNI contributed to the design and implementation of ADNI and/or provided data but did not participate in the analysis or writing of this report. A complete listing of ADNI investigators can be found at: http://adni.loni.usc.edu/wp-content/uploads/how_to_apply/ADNI_Acknowledgement_List.pdf

Data collection and sharing for the Alzheimer’s Disease Neuroimaging Initiative (ADNI) is funded by the National Institute on Aging (National Institutes of Health Grant U19AG024904). The grantee organization is the Northern California Institute for Research and Education. In the past, ADNI has also received funding from the National Institute of Biomedical Imaging and Bioengineering, the Canadian Institutes of Health Research, and private sector contributions through the Foundation for the National Institutes of Health (FNIH) including generous contributions from the following: AbbVie, Alzheimer’s Association; Alzheimer’s Drug Discovery Foundation; Araclon Biotech; BioClinica, Inc.; Biogen; Bristol-Myers Squibb Company; CereSpir, Inc.; Cogstate; Eisai Inc.; Elan Pharmaceuticals, Inc.; Eli Lilly and Company; EuroImmun; F. Hoffmann-La Roche Ltd and its affiliated company Genentech, Inc.; Fujirebio; GE Healthcare; IXICO Ltd.; Janssen Alzheimer Immunotherapy Research & Development, LLC.; Johnson & Johnson Pharmaceutical Research & Development LLC.; Lumosity; Lundbeck; Merck & Co., Inc.; Meso Scale Diagnostics, LLC.; NeuroRx Research; Neurotrack Technologies; Novartis Pharmaceuticals Corporation; Pfizer Inc.; Piramal Imaging; Servier; Takeda Pharmaceutical Company; and Transition Therapeutics.

## Supplementary Material

### Supplementary Information

All results come from connectomes reconstructed with one prespecified recipe (distortion correction, same-visit T1, anatomically constrained tractography with ten million streamlines) for every session. Diagnostic groups are ADNI’s diagnosis at the diffusion scan (main text, Section 2.1; Supplementary Table S22). Supplementary Table S1 lists the predictor families of the prediction models; Supplementary Tables S2–S19 give the complete ranked connectome-metric matrices and significant signals for the primary sample; Supplementary Table S20 describes the diffusion acquisitions. Supplementary Tables S21–S40 report quality control, the analysis conditions and confound controls, the length analyses, the exception core, the prediction models, robustness to parcellation and edge weight, and the repeats without the 32 flagged sessions (Supplementary Table S38) and with the first three million streamlines of each tractogram (Supplementary Tables S36 and S37). Supplementary Tables S41–S47 report post hoc analyses, added after the main results were known and each specified in full before it was run: a strongest-edges comparator for the exception core (S41), beta regression and a decomposition of core coverage by edge density and total SIFT2 (S42), the length analyses with edge length measured along the streamlines (S43), equivalence tests of the short-minus-long difference (S44), prediction with within-fold vendor harmonisation, a corrected permutation test, a vendor-indicator baseline and Extra Trees (S45), family-wise error control across networks and length-slope tests (S46) and a tract-segment control for partial volume with cerebrospinal fluid and grey matter, for which every session of the primary sample (589) was tracked again with one million streamlines (S47).

### Supplementary figures

**Supplementary Fig. S1.**
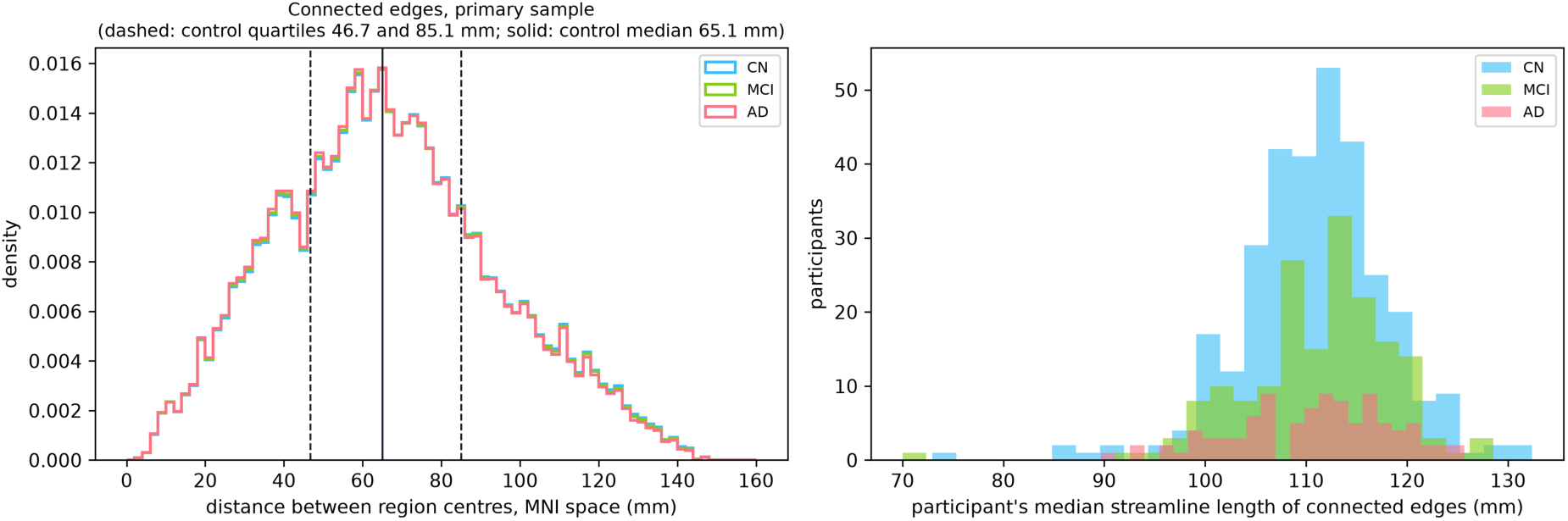
Edge-length distributions. Left: distance between the centres of the two regions in MNI space for every connected edge, pooled within each group, primary sample (ADNI-3; CN 316, MCI 176, AD 97; dashed lines, control quartiles at 46.7 and 85.1 mm; solid line, control median 65.1 mm); this distance defines short and long. Right: each participant’s median streamline length of connected edges (anatomically constrained tracking; CN 316, MCI 176, AD 97).

**Supplementary Fig. S2.**
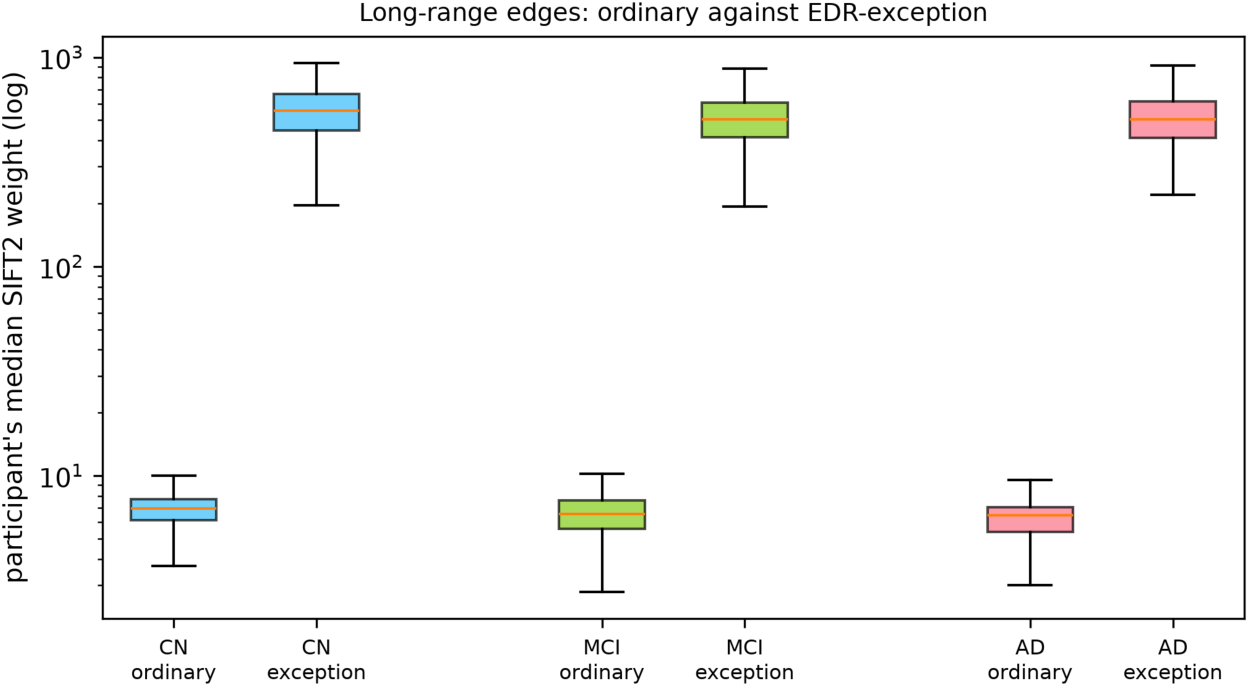
Long-range edge strength by exception status. Participant medians of SIFT2 weight for ordinary and EDR-exception long-range edges, by group (primary sample, log scale; CN 316, MCI 176, AD 97, every participant with at least one long-range exception edge); the median exception edge is 77–80 times stronger than the median ordinary edge, by group.

**Supplementary Fig. S3.**
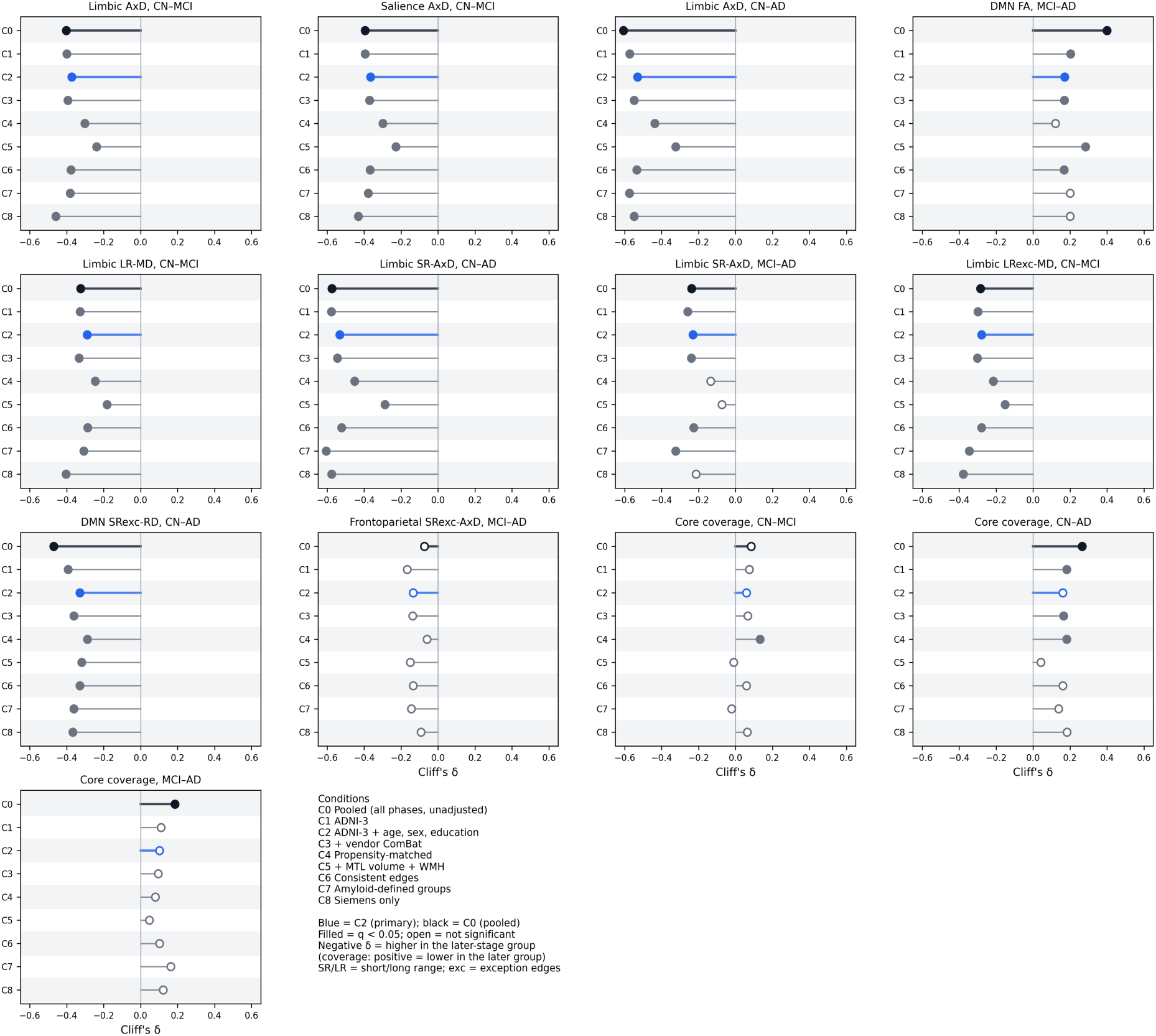
Leading effects under each confound control. One panel per effect; rows are the conditions of Supplementary Table S22 (C0 pooled to C8 Siemens only). Blue, the primary analysis (C2); black, the pooled sample (C0); grey, the other conditions. Filled circles, q < 0.05; open, not significant. Negative δ = higher in the later-stage group; for core coverage, positive δ = lower coverage in the later group. SR/LR, short-/long-range edges; exc, EDR-exception edges. C6 changes only whole-brain and short-/long-range values; its exception and coverage values equal C2, so C6 is not a separate test for those rows. n per condition as in Supplementary Table S22 (Limbic LRexc-MD, CN–MCI: fewer, Supplementary Table S23).

**Supplementary Fig. S4.**
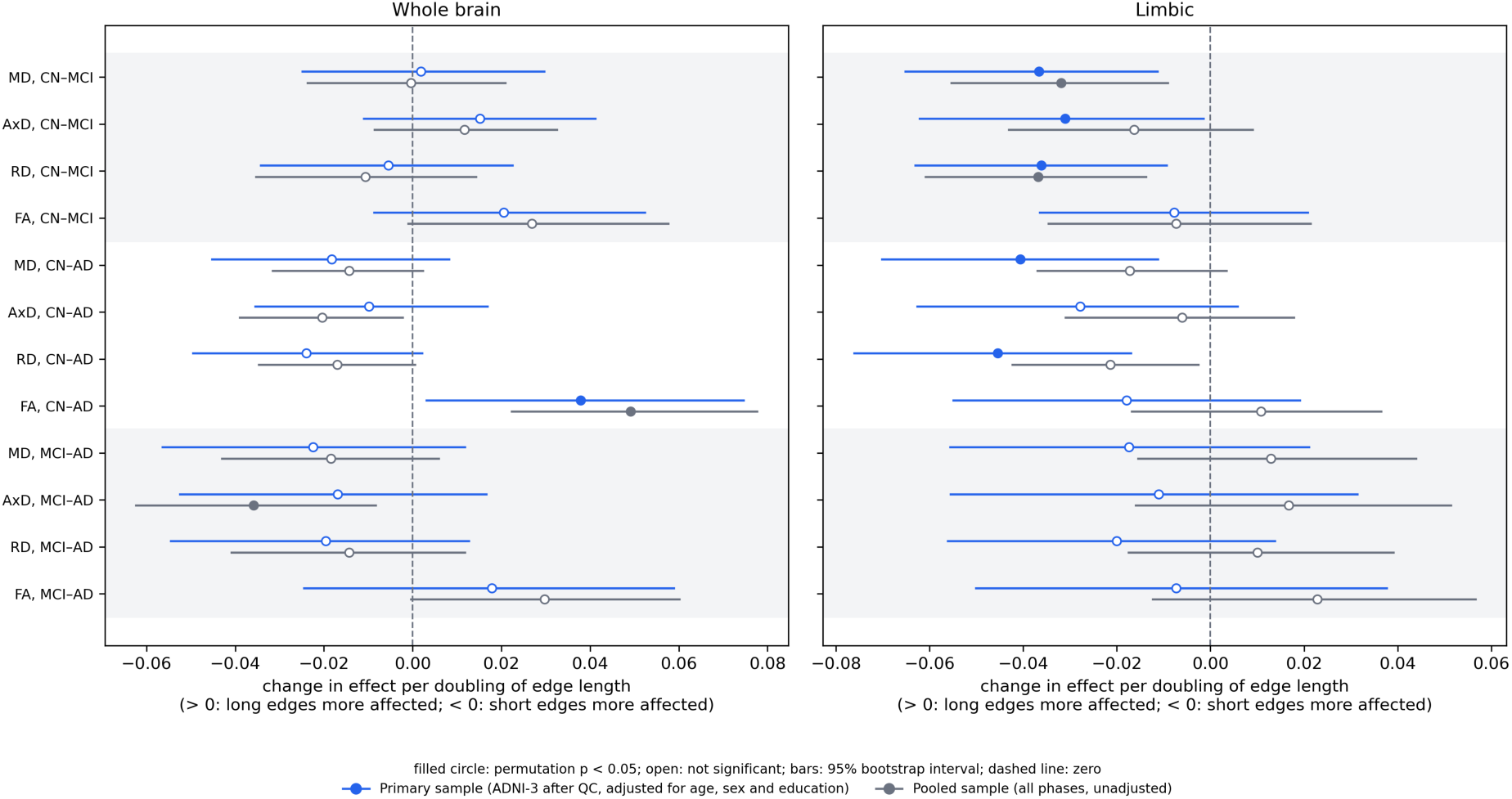
Length dependence of the group effect: slopes per doubling of edge length. Rank-based slopes (change in the group effect per doubling of edge length) with 95% bootstrap intervals for whole-brain (left) and limbic (right) edges; the group effect is signed so that positive = abnormal in the later group (higher MD, AxD or RD, lower FA), so a negative slope means shorter edges are more affected. Primary sample (blue; ADNI-3, CN 316, MCI 176, AD 97, adjusted for age, sex and education) and pooled sample (grey; CN 324, MCI 186, AD 146, unadjusted). Filled, permutation p < 0.05; open, not significant; dashed line, zero. Bins: ten control-decile bins of the MNI distance (the last from 106 mm to the 148.5-mm maximum); every participant contributes to every bin.

**Supplementary Fig. S5.**
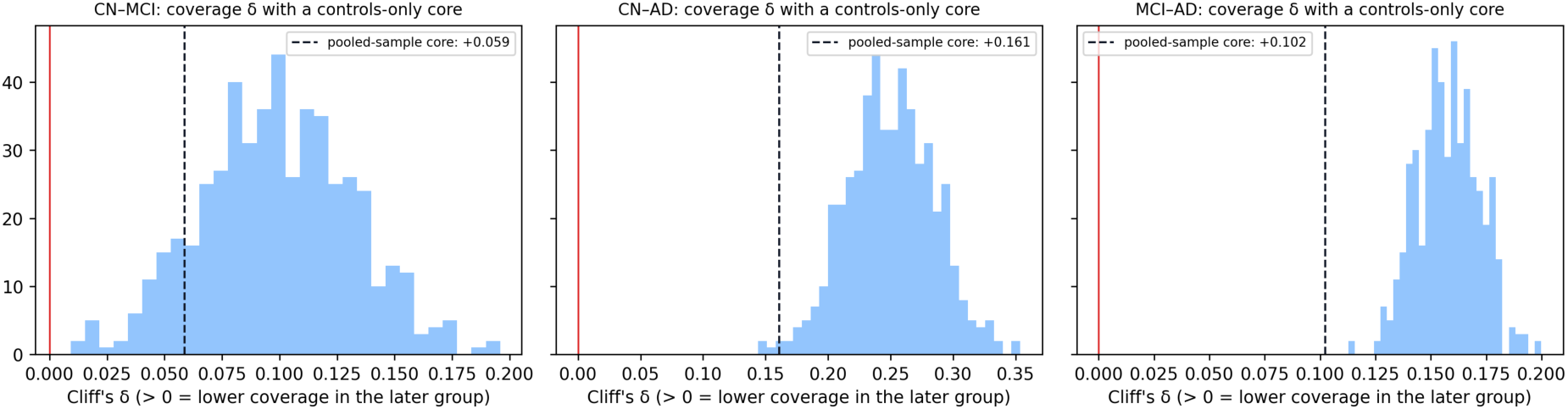
Coverage differences with a controls-only core. Distribution over 500 random splits of the coverage δ when the core is defined in a random half of the controls (158 of the 316 CN) and coverage is compared between the other 158 CN, MCI (176) and AD (97), primary sample. Positive δ = lower coverage in the later group. Red line, zero; dashed line, δ with the pooled-sample core (193 edges; exceptions in more than half of the 671 participants not enrolled with subjective memory concern; Supplementary Tables S28 and S40).

**Supplementary Fig. S6.**
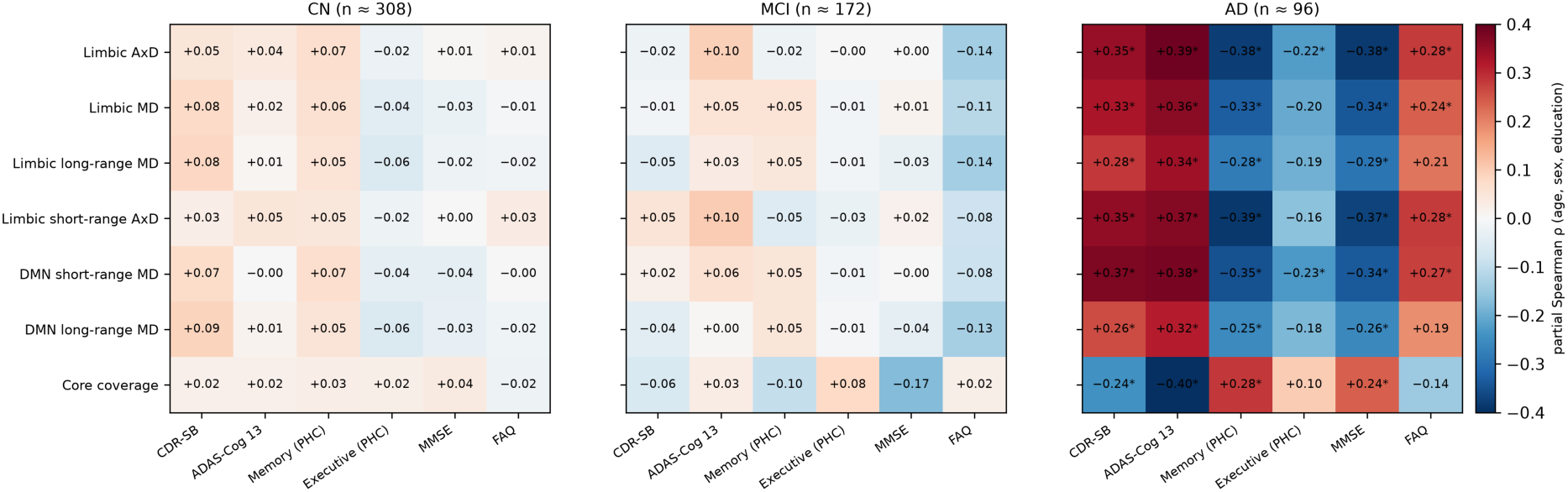
Within-diagnosis associations between connectome measures and cognitive scores. Partial Spearman correlations in the primary sample (ADNI-3; n per group depends on the score: CN 272–314, MCI 136–173, AD 83–97; panel titles give the median n), with age, sex and education removed; * q < 0.05 (Benjamini–Hochberg over the 42 tests within each group).

**Supplementary Fig. S7.**
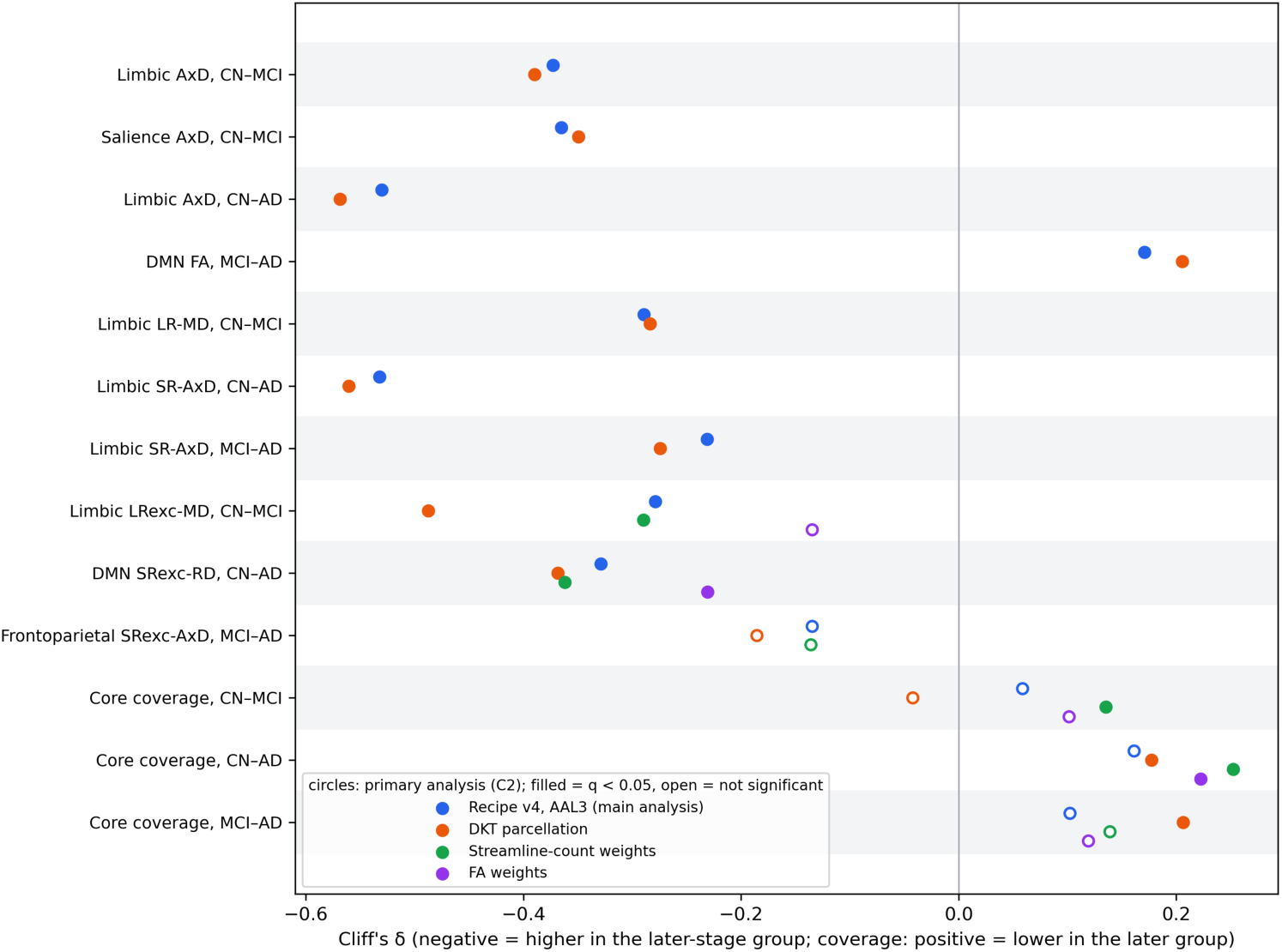
Robustness of the leading effects to parcellation and edge weight. Primary analysis (C2) with AAL3 (main analysis; blue), DKT (orange), and the exception rule with streamline-count (green) or FA (purple) weights; filled circles, q < 0.05; open, not significant. Streamline-count and FA weights change only the exception rule, so they are shown for exception and coverage effects only. DKT has no MNI atlas here, so with DKT the short and long edges (≤ 79.8 / > 152.2 mm) and the exception rule’s length bins use each participant’s mean streamline length. Fewer participants have the exception edges of Limbic LRexc-MD, CN–MCI (AAL3 CN 293, MCI 165; DKT CN 70, MCI 46; streamline count CN 311, MCI 174; FA weights CN 52, MCI 22), DMN SRexc-RD, CN–AD (DKT CN 301, AD 89; FA weights CN 292, AD 86) and Frontoparietal SRexc-AxD, MCI–AD (DKT MCI 172, AD 89), against CN 316, MCI 176, AD 97 for the other effects; Frontoparietal SRexc-AxD, MCI–AD is not estimable with FA weights. SR/LR, short-/long-range edges; exc, EDR-exception edges.

**Supplementary Fig. S8.**
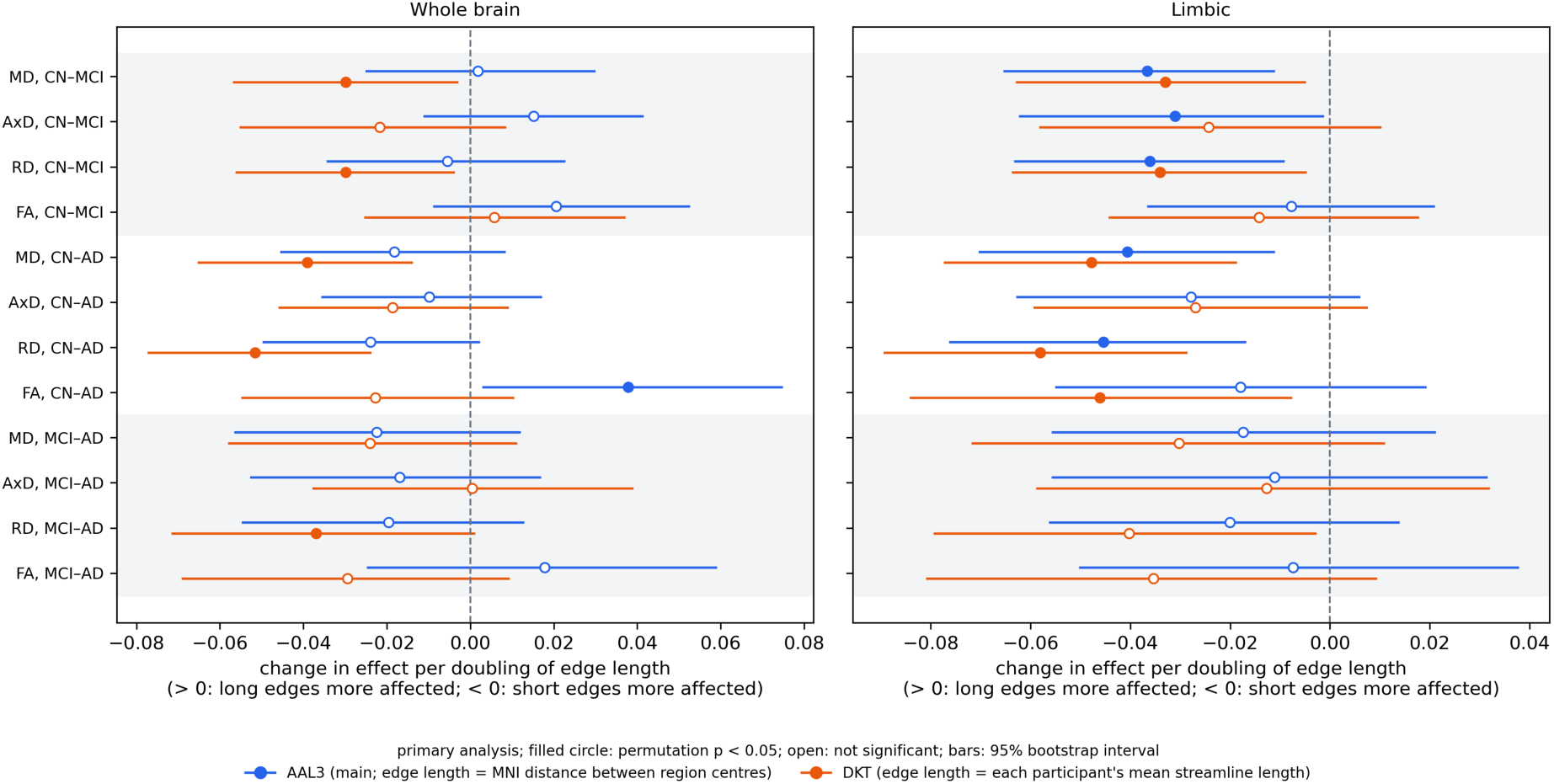
Length slopes with the DKT parcellation. Change in the group effect per doubling of edge length (rank-based slope with 95% bootstrap interval), AAL3 (blue; edge length = MNI distance between region centres) and DKT (orange; edge length = each participant’s mean streamline length, because no MNI atlas of DKT was available), primary analysis (CN 316, MCI 176, AD 97). The group effect is signed so that positive = abnormal in the later group, so a negative slope means shorter edges are more affected; filled, permutation p < 0.05; open, not significant.

### Supplementary tables

**Supplementary Table S1.** Predictor families of the prediction models.

| **Family** | **Features** | **Content** |
|---|---|---|
| Covariates | 3 | age, sex and education |
| F1 whole brain | 19 | FA and the diffusivity composite in each network and whole-brain RD |
| F2 short/long range | 36 | the same within short-range and within long-range edges |
| F3 exceptions | 36 | the same within short-range and within long-range EDR-exception edges |
| F4 architecture | 17 | number of exceptions; within-network fraction; homotopic fraction; core fraction; participation fraction; EDR decay λ; EDR fit r; mean short-range weight; short-range exception percentage; short-range exception strength; mid-range exception percentage; mean long-range weight; long-range exception percentage; long-range exception strength; short-range exception log ratio; long-range exception log ratio; core coverage |
| Connectome features, F1–F4 | 108 |  |

Predictors of the prediction models (Supplementary Tables S31, S32 and S33), on the 9 networks of the analysis (Visual, Somatomotor, Dorsal attention, Salience, Limbic, Frontoparietal, DMN, Subcortical and Cerebellar). Diffusivity composite: mean robust z-score (median and interquartile range over the analysed participants) of MD, RD and AxD. The models add the families cumulatively (F1, F1–F2, F1–F3, F1–F4) to the covariates, with or without diagnosis; further models add one family alone (F2, F3 or F4) to covariates + diagnosis (Supplementary Tables S31 and S32).

**Supplementary Table S2.** Ranked matrix — A · Whole connectome (all edges), CN–AD.

| **Network** | **Nodal-eff** | **Strength** | **FA** | **MD** | **RD** | **AxD** | **Coupling** | **Exc-burden** | **Exc-strength** | **Top-3 count** |
|---|---|---|---|---|---|---|---|---|---|---|
| **Visual** | #7 ↓ ns q=0.106 | #8 ↑ ns q=0.645 | **#2 ↓ \*\*\* q=2.4e−4** | #4 ↑ *** q=9.5e−14 | #4 ↑ *** q=8.2e−12 | #8 ↑ *** q=1.6e−14 | #4 ↓ ns q=0.091 | #7 ↑ ns q=0.463 | #4 ↓ ns q=0.053 | **1** |
| **Somatomotor** | #5 ↓ * q=0.012 | #7 ↑ ns q=0.239 | #7 ↓ ns q=0.265 | #6 ↑ *** q=2.8e−11 | #8 ↑ *** q=4.9e−8 | #4 ↑ *** q=1.8e−15 | #8 ↑ ns q=0.941 | #5 ↓ ns q=0.144 | **#3 ↓ \* q=0.011** | **1** |
| **Dorsal attention** | #8 ↓ ns q=0.170 | #4 ↑ * q=0.034 | #5 ↓ ** q=0.008 | #7 ↑ *** q=7.8e−11 | #6 ↑ *** q=1.0e−8 | #7 ↑ *** q=2.3e−14 | — | **#2 ↓ ns q=0.052** | **#2 ↓ \*\* q=0.004** | **2** |
| **Salience** | #4 ↓ *** q=1.2e−6 | #6 ↓ ns q=0.145 | #4 ↓ ** q=0.005 | #5 ↑ *** q=1.1e−11 | #5 ↑ *** q=1.8e−9 | **#3 ↑ \*\*\* q=5.5e−15** | #5 ↓ ns q=0.303 | #8 ↑ ns q=0.512 | #9 ↓ ns q=0.365 | **1** |
| **Limbic** | **#1 ↓ \*\*\* q=3.5e−12** | **#2 ↓ \*\*\* q=1.2e−10** | **#1 ↓ \*\*\* q=1.4e−6** | **#1 ↑ \*\*\* q=1.3e−14** | **#1 ↑ \*\*\* q=2.5e−13** | **#2 ↑ \*\*\* q=5.7e−16** | **#3 ↓ ns q=0.074** | **#1 ↑ \* q=0.014** | #5 ↑ ns q=0.053 | **8** |
| **Frontoparietal** | #6 ↓ * q=0.044 | #9 ↓ ns q=0.539 | #6 ↓ * q=0.037 | #8 ↑ *** q=2.0e−10 | #7 ↑ *** q=3.6e−8 | #6 ↑ *** q=2.0e−14 | #6 ↑ ns q=0.726 | #6 ↓ ns q=0.213 | #6 ↓ ns q=0.054 | **0** |
| **DMN** | **#2 ↓ \*\*\* q=3.8e−11** | **#1 ↓ \*\*\* q=2.1e−11** | **#3 ↓ \*\*\* q=3.6e−4** | **#3 ↑ \*\*\* q=1.3e−13** | **#2 ↑ \*\*\* q=1.1e−11** | #5 ↑ *** q=2.0e−15 | **#2 ↓ \*\* q=0.007** | **#3 ↓ ns q=0.052** | **#1 ↓ \*\*\* q=7.4e−4** | **8** |
| **Subcortical** | **#3 ↓ \*\*\* q=8.5e−9** | **#3 ↓ \*\*\* q=8.7e−8** | #9 ↓ ns q=0.251 | **#2 ↑ \*\*\* q=1.5e−15** | **#3 ↑ \*\*\* q=6.8e−12** | **#1 ↑ \*\*\* q=2.4e−20** | #7 ↑ ns q=0.627 | #4 ↑ ns q=0.055 | #7 ↓ ns q=0.070 | **5** |
| **Cerebellar** | #9 ↓ ns q=0.788 | #5 ↑ ns q=0.132 | #8 ↓ ns q=0.217 | #9 ↑ *** q=1.2e−8 | #9 ↑ *** q=4.9e−7 | #9 ↑ *** q=4.1e−10 | **#1 ↑ \*\*\* q=1.0e−4** | #9 ↑ ns q=0.512 | #8 ↑ ns q=0.328 | **1** |

Primary sample, adjusted for age, sex and education; CN 316, AD 97; Exc-strength, participants with long-range exceptions in the network: CN 291–316, AD 89–97. Cell = rank · direction (↓ lower in AD, ↑ higher in AD) · significance · BH-FDR q (Nodal-eff to Coupling: over the three contrasts of each network and measure; Exc-burden, Exc-strength: over the nine networks). Bold = top-three rank for that measure; — = not estimated (fewer than five regions). Group A, the whole connectome: every positive edge. Graph topology, microstructure, structure–microstructure coupling and long-range exception burden and strength per functional network. These tables give the complete ranked results of the whole-connectome, short-/long-range and EDR-exception analyses for the primary sample (ADNI-3, groups by ADNI's diagnosis at the scan: CN 316, MCI 176, AD 97) in nine functional networks; the twelve brainstem nuclei are not among the 154 analysed regions, so there is no brainstem row. Each cell compares two groups by Cliff's δ with a two-sided Brunner–Munzel test after adjustment for age, sex and education (each measure regressed on diagnosis, age, sex and years of education by least squares, with only the covariate terms subtracted), and ranks the networks within each measure by \|δ\| (equal values in the row order); q is the Benjamini–Hochberg false discovery rate over the three contrasts of each network and measure for the whole-connectome measures, and over the nine networks of each measure within a contrast for exception burden and strength and for the short-/long-range and exception tables. The FA, MD, RD and AxD cells are those of the primary analysis (C2, Supplementary Table S22).

**Supplementary Table S3.** Ranked matrix — A · Whole connectome (all edges), CN–MCI.

| **Network** | **Nodal-eff** | **Strength** | **FA** | **MD** | **RD** | **AxD** | **Coupling** | **Exc-burden** | **Exc-strength** | **Top-3 count** |
|---|---|---|---|---|---|---|---|---|---|---|
| **Visual** | #9 ↓ ns q=0.914 | #8 ↑ ns q=0.645 | **#2 ↓ ns q=0.131** | **#2 ↑ \*\*\* q=2.6e−9** | **#2 ↑ \*\*\* q=4.9e−7** | #5 ↑ *** q=2.5e−12 | #8 ↑ ns q=0.660 | #5 ↑ ns q=0.344 | #9 ↓ ns q=0.642 | **3** |
| **Somatomotor** | #4 ↓ ** q=0.008 | #7 ↓ ns q=0.239 | #8 ↓ ns q=0.876 | #8 ↑ *** q=8.5e−7 | #8 ↑ *** q=1.5e−4 | #7 ↑ *** q=7.4e−11 | #7 ↑ ns q=0.941 | #9 ↑ ns q=0.800 | #4 ↓ ns q=0.191 | **0** |
| **Dorsal attention** | #7 ↓ ns q=0.170 | #9 ↑ ns q=0.981 | #4 ↓ ns q=0.279 | #7 ↑ *** q=1.8e−7 | #6 ↑ *** q=3.2e−5 | #6 ↑ *** q=9.7e−12 | — | #8 ↓ ns q=0.800 | #6 ↓ ns q=0.243 | **0** |
| **Salience** | **#3 ↓ \*\*\* q=6.9e−4** | #4 ↓ ns q=0.053 | #5 ↓ ns q=0.340 | #4 ↑ *** q=1.9e−8 | #5 ↑ *** q=1.1e−5 | **#3 ↑ \*\*\* q=7.3e−13** | **#3 ↓ ns q=0.137** | **#2 ↓ ns q=0.344** | **#3 ↓ ns q=0.191** | **5** |
| **Limbic** | **#2 ↓ \*\*\* q=2.1e−5** | **#2 ↓ \*\*\* q=2.1e−5** | **#1 ↓ \* q=0.032** | **#1 ↑ \*\*\* q=7.9e−10** | **#1 ↑ \*\*\* q=1.0e−7** | **#1 ↑ \*\*\* q=2.3e−13** | **#2 ↓ \* q=0.035** | #6 ↑ ns q=0.344 | #5 ↑ ns q=0.203 | **7** |
| **Frontoparietal** | #6 ↓ ns q=0.078 | #6 ↓ ns q=0.323 | #6 ↓ ns q=0.411 | #6 ↑ *** q=1.8e−7 | #7 ↑ *** q=6.2e−5 | #4 ↑ *** q=1.5e−12 | #5 ↑ ns q=0.726 | **#3 ↓ ns q=0.344** | **#2 ↓ ns q=0.191** | **2** |
| **DMN** | **#1 ↓ \*\*\* q=1.3e−5** | **#1 ↓ \*\*\* q=9.9e−8** | **#3 ↓ ns q=0.149** | **#3 ↑ \*\*\* q=4.0e−9** | **#3 ↑ \*\*\* q=1.2e−6** | **#2 ↑ \*\*\* q=4.0e−13** | #6 ↓ ns q=0.586 | #4 ↓ ns q=0.344 | **#1 ↓ \*\* q=0.010** | **7** |
| **Subcortical** | #5 ↓ * q=0.012 | **#3 ↓ \*\* q=0.004** | #9 ↑ ns q=0.943 | #5 ↑ *** q=3.0e−8 | #4 ↑ *** q=5.6e−6 | #8 ↑ *** q=7.2e−11 | #4 ↑ ns q=0.437 | **#1 ↑ \* q=0.020** | #8 ↑ ns q=0.642 | **2** |
| **Cerebellar** | #8 ↑ ns q=0.788 | #5 ↑ ns q=0.065 | #7 ↑ ns q=0.577 | #9 ↑ ** q=0.002 | #9 ↑ * q=0.020 | #9 ↑ *** q=1.9e−5 | **#1 ↑ \* q=0.017** | #7 ↑ ns q=0.344 | #7 ↑ ns q=0.603 | **1** |

Primary sample, adjusted for age, sex and education; CN 316, MCI 176; Exc-strength, participants with long-range exceptions in the network: CN 291–316, MCI 161–176. Cell = rank · direction (↓ lower in MCI, ↑ higher in MCI) · significance · BH-FDR q (Nodal-eff to Coupling: over the three contrasts of each network and measure; Exc-burden, Exc-strength: over the nine networks). Bold = top three rank for that measure; — = not estimated (fewer than five regions). Method as in Supplementary Table S2.

**Supplementary Table S4.** Ranked matrix — A · Whole connectome (all edges), MCI–AD.

| **Network** | **Nodal-eff** | **Strength** | **FA** | **MD** | **RD** | **AxD** | **Coupling** | **Exc-burden** | **Exc-strength** | **Top-3 count** |
|---|---|---|---|---|---|---|---|---|---|---|
| **Visual** | #5 ↓ ns q=0.106 | #6 ↑ ns q=0.645 | **#2 ↓ \* q=0.023** | #7 ↑ ** q=0.005 | #7 ↑ ** q=0.006 | #8 ↑ ** q=0.005 | **#2 ↓ ns q=0.091** | #9 ↑ ns q=0.905 | **#3 ↓ ns q=0.186** | **3** |
| **Somatomotor** | #8 ↓ ns q=0.518 | #5 ↑ ns q=0.237 | #9 ↓ ns q=0.265 | #5 ↑ ** q=0.003 | #8 ↑ * q=0.011 | **#3 ↑ \*\*\* q=9.0e−4** | #6 ↑ ns q=0.941 | **#3 ↓ ns q=0.248** | #5 ↓ ns q=0.497 | **2** |
| **Dorsal attention** | #7 ↓ ns q=0.472 | #4 ↑ * q=0.034 | #5 ↓ ns q=0.058 | #6 ↑ ** q=0.004 | #6 ↑ ** q=0.007 | #6 ↑ ** q=0.002 | — | **#1 ↓ ns q=0.248** | **#2 ↓ ns q=0.183** | **2** |
| **Salience** | #4 ↓ * q=0.013 | #8 ↑ ns q=0.939 | #4 ↓ * q=0.049 | **#3 ↑ \*\* q=0.003** | #4 ↑ ** q=0.004 | **#2 ↑ \*\*\* q=1.0e−3** | #8 ↓ ns q=0.989 | #4 ↑ ns q=0.263 | #8 ↑ ns q=0.730 | **2** |
| **Limbic** | **#2 ↓ \*\*\* q=2.9e−4** | **#3 ↓ \*\* q=0.006** | **#1 ↓ \*\* q=0.004** | **#2 ↑ \*\* q=0.001** | **#1 ↑ \*\* q=0.001** | #4 ↑ ** q=0.001 | #7 ↓ ns q=0.982 | **#2 ↑ ns q=0.248** | #6 ↑ ns q=0.596 | **6** |
| **Frontoparietal** | #6 ↓ ns q=0.252 | #7 ↑ ns q=0.539 | #7 ↓ ns q=0.121 | #9 ↑ ** q=0.007 | #9 ↑ * q=0.014 | #7 ↑ ** q=0.002 | #5 ↓ ns q=0.726 | #6 ↓ ns q=0.905 | #7 ↓ ns q=0.730 | **0** |
| **DMN** | **#3 ↓ \*\*\* q=4.2e−4** | **#2 ↓ \*\* q=0.006** | **#3 ↓ \* q=0.027** | #4 ↑ ** q=0.002 | **#3 ↑ \*\* q=0.003** | #5 ↑ ** q=0.002 | **#1 ↓ \* q=0.022** | #5 ↓ ns q=0.344 | #4 ↓ ns q=0.394 | **5** |
| **Subcortical** | **#1 ↓ \*\*\* q=1.3e−4** | **#1 ↓ \*\* q=0.001** | #8 ↓ ns q=0.251 | **#1 ↑ \*\*\* q=8.5e−4** | **#2 ↑ \*\* q=0.002** | **#1 ↑ \*\*\* q=2.5e−4** | #4 ↓ ns q=0.627 | #7 ↓ ns q=0.905 | **#1 ↓ ns q=0.183** | **6** |
| **Cerebellar** | #9 ↓ ns q=0.788 | #9 ↑ ns q=0.952 | #6 ↓ ns q=0.176 | #8 ↑ ** q=0.004 | #5 ↑ ** q=0.005 | #9 ↑ ** q=0.008 | **#3 ↑ ns q=0.089** | #8 ↓ ns q=0.905 | #9 ↑ ns q=0.730 | **1** |

Primary sample, adjusted for age, sex and education; MCI 176, AD 97; Exc-strength, participants with long-range exceptions in the network: MCI 161–176, AD 89–97. Cell = rank · direction (↓ lower in AD, ↑ higher in AD) · significance · BH-FDR q (Nodal-eff to Coupling: over the three contrasts of each network and measure; Exc-burden, Exc-strength: over the nine networks). Bold = top three rank for that measure; — = not estimated (fewer than five regions). Method as in Supplementary Table S2.

**Supplementary Table S5.** Significant signals — A · Whole connectome (all edges), ranked by CN–AD effect size.

| **Rank** | **Network** | **Measure** | **Direction (CN–AD)** | **Cliff's δ (CN–AD)** | **q (BH-FDR)** |
|---|---|---|---|---|---|
| 1 | Subcortical | AxD | ↑ higher in AD | −0.5517 | 2.41e−20 |
| 2 | Limbic | AxD | ↑ higher in AD | −0.5303 | 5.74e−16 |
| 3 | Salience | AxD | ↑ higher in AD | −0.5246 | 5.47e−15 |
| 4 | Somatomotor | AxD | ↑ higher in AD | −0.523 | 1.79e−15 |
| 5 | DMN | AxD | ↑ higher in AD | −0.5227 | 1.95e−15 |
| 6 | Frontoparietal | AxD | ↑ higher in AD | −0.5149 | 1.95e−14 |
| 7 | Dorsal attention | AxD | ↑ higher in AD | −0.5121 | 2.29e−14 |
| 8 | Limbic | MD | ↑ higher in AD | −0.4982 | 1.35e−14 |
| 9 | Visual | AxD | ↑ higher in AD | −0.4933 | 1.59e−14 |
| 10 | Subcortical | MD | ↑ higher in AD | −0.4918 | 1.51e−15 |

Primary sample, adjusted for age, sex and education; CN 316, AD 97; the 10 largest |δ| of the 49 cells with q < 0.05; q as in the ranked matrix. Method as in Supplementary Table S2.

**Supplementary Table S6.**
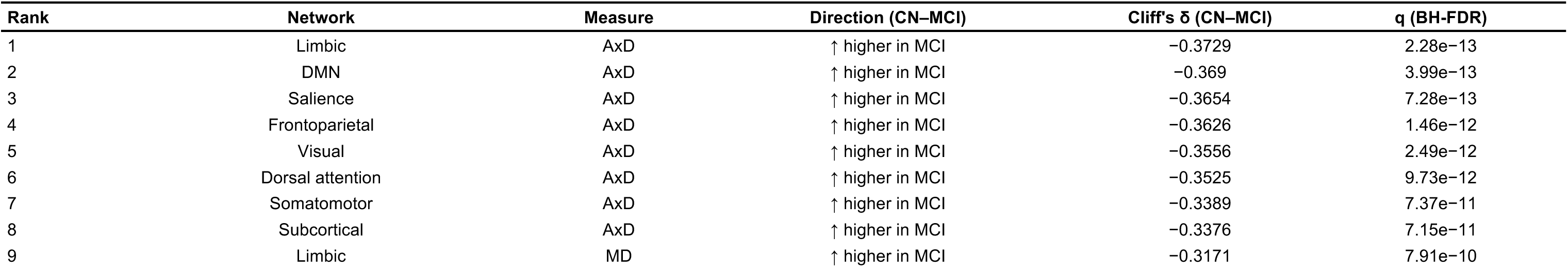
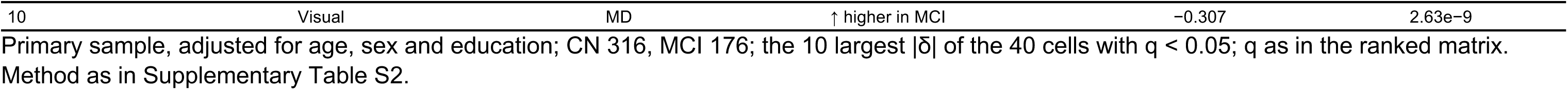
Significant signals — A · Whole connectome (all edges), ranked by CN–MCI effect size.

| **Rank** | **Network** | **Measure** | **Direction (CN–MCI)** | **Cliff's δ (CN–MCI)** | **q (BH-FDR)** |
|---|---|---|---|---|---|
| 1 | Limbic | AxD | ↑ higher in MCI | −0.3729 | 2.28e−13 |
| 2 | DMN | AxD | ↑ higher in MCI | −0.369 | 3.99e−13 |
| 3 | Salience | AxD | ↑ higher in MCI | −0.3654 | 7.28e−13 |
| 4 | Frontoparietal | AxD | ↑ higher in MCI | −0.3626 | 1.46e−12 |
| 5 | Visual | AxD | ↑ higher in MCI | −0.3556 | 2.49e−12 |
| 6 | Dorsal attention | AxD | ↑ higher in MCI | −0.3525 | 9.73e−12 |
| 7 | Somatomotor | AxD | ↑ higher in MCI | −0.3389 | 7.37e−11 |
| 8 | Subcortical | AxD | ↑ higher in MCI | −0.3376 | 7.15e−11 |
| 9 | Limbic | MD | ↑ higher in MCI | −0.3171 | 7.91e−10 |
| 10 | Visual | MD | ↑ higher in MCI | −0.307 | 2.63e−9 |

Primary sample, adjusted for age, sex and education; CN 316, MCI 176; the 10 largest |δ| of the 40 cells with q < 0.05; q as in the ranked matrix. Method as in Supplementary Table S2.

**Supplementary Table S7.** Significant signals — A · Whole connectome (all edges), ranked by MCI–AD effect size.

| **Rank** | **Network** | **Measure** | **Direction (MCI–AD)** | **Cliff's δ (MCI–AD)** | **q (BH-FDR)** |
|---|---|---|---|---|---|
| 1 | Subcortical | Nodal-eff | ↓ lower in AD | 0.288 | 1.27e−4 |
| 2 | Subcortical | AxD | ↑ higher in AD | −0.2662 | 2.47e−4 |
| 3 | Limbic | Nodal-eff | ↓ lower in AD | 0.2621 | 2.93e−4 |
| 4 | DMN | Nodal-eff | ↓ lower in AD | 0.2618 | 4.22e−4 |
| 5 | Salience | AxD | ↑ higher in AD | −0.2519 | 1.00e−3 |
| 6 | Subcortical | Strength | ↓ lower in AD | 0.2494 | 0.0012 |
| 7 | Somatomotor | AxD | ↑ higher in AD | −0.2464 | 9.01e−4 |
| 8 | Subcortical | MD | ↑ higher in AD | −0.2432 | 8.54e−4 |
| 9 | Limbic | AxD | ↑ higher in AD | −0.2416 | 0.0013 |
| 10 | DMN | AxD | ↑ higher in AD | −0.24 | 0.0015 |

Primary sample, adjusted for age, sex and education; MCI 176, AD 97; the 10 largest |δ| of the 40 cells with q < 0.05; q as in the ranked matrix. Method as in Supplementary Table S2.

**Supplementary Table S8.** Ranked matrix — B · SR / LR tracts only, CN–AD.

| **Network** | **SR-FA** | **SR-MD** | **SR-RD** | **SR-AxD** | **LR-FA** | **LR-MD** | **LR-RD** | **LR-AxD** | **Top-3 count** |
|---|---|---|---|---|---|---|---|---|---|
| **Visual** | #6 ↓ ** q=0.003 | #5 ↑ *** q=3.1e−13 | #5 ↑ *** q=9.4e−12 | #7 ↑ *** q=2.1e−11 | **#2 ↓ \*\*\* q=9.9e−5** | **#2 ↑ \*\*\* q=4.8e−12** | **#3 ↑ \*\*\* q=1.0e−10** | #5 ↑ *** q=1.4e−13 | **3** |
| **Somatomotor** | #8 ↓ ns q=0.440 | #7 ↑ *** q=3.8e−8 | #8 ↑ *** q=4.2e−6 | #6 ↑ *** q=3.8e−11 | #8 ↓ ns q=0.068 | #6 ↑ *** q=2.4e−11 | #8 ↑ *** q=2.2e−8 | **#2 ↑ \*\*\* q=1.1e−14** | **1** |
| **Dorsal attention** | **#2 ↓ \*\*\* q=1.9e−4** | #6 ↑ *** q=1.0e−9 | #6 ↑ *** q=8.4e−9 | #5 ↑ *** q=7.5e−11 | #5 ↓ ** q=0.004 | #8 ↑ *** q=2.2e−10 | #7 ↑ *** q=2.2e−8 | #6 ↑ *** q=2.3e−13 | **1** |
| **Salience** | #4 ↓ ** q=0.001 | #4 ↑ *** q=1.6e−12 | **#3 ↑ \*\*\* q=6.9e−11** | #4 ↑ *** q=2.7e−14 | #6 ↓ ** q=0.004 | #4 ↑ *** q=3.3e−11 | #5 ↑ *** q=7.6e−9 | **#3 ↑ \*\*\* q=8.2e−14** | **2** |
| **Limbic** | **#1 ↓ \*\*\* q=6.0e−6** | **#1 ↑ \*\*\* q=5.7e−16** | **#1 ↑ \*\*\* q=1.2e−14** | **#3 ↑ \*\*\* q=2.2e−15** | **#1 ↓ \*\*\* q=4.6e−5** | **#1 ↑ \*\*\* q=4.8e−12** | **#1 ↑ \*\*\* q=9.6e−11** | #4 ↑ *** q=1.1e−13 | **7** |
| **Frontoparietal** | #5 ↓ ** q=0.002 | #8 ↑ *** q=1.1e−7 | #7 ↑ *** q=1.1e−6 | #8 ↑ *** q=2.7e−9 | #7 ↓ * q=0.020 | #5 ↑ *** q=6.1e−11 | #6 ↑ *** q=2.2e−8 | **#1 ↑ \*\*\* q=2.0e−14** | **1** |
| **DMN** | **#3 ↓ \*\*\* q=1.9e−4** | **#2 ↑ \*\*\* q=4.8e−16** | **#2 ↑ \*\*\* q=3.2e−14** | **#1 ↑ \*\*\* q=3.6e−17** | **#3 ↓ \*\*\* q=6.9e−4** | #7 ↑ *** q=5.6e−11 | #4 ↑ *** q=3.9e−9 | #7 ↑ *** q=3.9e−13 | **5** |
| **Subcortical** | #9 ↓ ns q=0.852 | **#3 ↑ \*\*\* q=2.4e−15** | #4 ↑ *** q=7.3e−12 | **#2 ↑ \*\*\* q=2.9e−19** | #4 ↓ *** q=9.6e−4 | **#3 ↑ \*\*\* q=5.9e−12** | **#2 ↑ \*\*\* q=9.6e−11** | #8 ↑ *** q=2.3e−13 | **4** |
| **Cerebellar** | #7 ↓ ns q=0.353 | #9 ↑ *** q=7.8e−6 | #9 ↑ *** q=7.1e−5 | #9 ↑ *** q=1.5e−5 | #9 ↓ ns q=0.310 | #9 ↑ *** q=9.1e−10 | #9 ↑ *** q=6.4e−7 | #9 ↑ *** q=4.7e−13 | **0** |

Primary sample, adjusted for age, sex and education; CN 316, AD 97. Cell = rank · direction (↓ lower in AD, ↑ higher in AD) · significance · BH-FDR q (over the nine networks of each measure). Bold = top three rank for that measure. Group B, short- and long-range connections: the same node-level measures recomputed using only short-range edges (distance between region centres at most 46.7 mm) or long-range edges (more than 85.1 mm), the first and third quartiles of the edge distances of the 324 participants with a CN diagnosis at the scan, then aggregated to networks the same way, so the columns are directly comparable with group A. The tables show the four diffusion measures analysed in the main text (FA, MD, RD and AxD). Method as in Supplementary Table S2.

**Supplementary Table S9.** Ranked matrix — B · SR / LR tracts only, CN–MCI.

| **Network** | **SR-FA** | **SR-MD** | **SR-RD** | **SR-AxD** | **LR-FA** | **LR-MD** | **LR-RD** | **LR-AxD** | **Top-3 count** |
|---|---|---|---|---|---|---|---|---|---|
| **Visual** | #6 ↓ ns q=0.478 | #4 ↑ *** q=1.3e−7 | #4 ↑ *** q=1.0e−5 | #8 ↑ *** q=8.3e−9 | **#2 ↓ ns q=0.324** | **#1 ↑ \*\*\* q=4.9e−8** | **#1 ↑ \*\*\* q=3.0e−6** | **#2 ↑ \*\*\* q=2.1e−11** | **4** |
| **Somatomotor** | #9 ↓ ns q=0.975 | #8 ↑ *** q=4.6e−6 | #8 ↑ *** q=4.6e−4 | #4 ↑ *** q=3.2e−9 | #9 ↓ ns q=0.714 | #8 ↑ *** q=3.4e−6 | #8 ↑ *** q=3.0e−4 | #7 ↑ *** q=1.0e−9 | **0** |
| **Dorsal attention** | **#1 ↓ ns q=0.176** | #5 ↑ *** q=4.3e−7 | #5 ↑ *** q=1.1e−5 | #5 ↑ *** q=3.2e−9 | #7 ↓ ns q=0.562 | #7 ↑ *** q=2.3e−6 | #7 ↑ *** q=1.7e−4 | #6 ↑ *** q=4.8e−10 | **1** |
| **Salience** | #5 ↓ ns q=0.462 | **#3 ↑ \*\*\* q=2.2e−9** | **#3 ↑ \*\*\* q=1.1e−6** | **#3 ↑ \*\*\* q=5.8e−13** | #5 ↓ ns q=0.411 | #6 ↑ *** q=4.4e−7 | #5 ↑ *** q=6.9e−5 | #5 ↑ *** q=1.3e−10 | **3** |
| **Limbic** | **#2 ↓ ns q=0.176** | **#1 ↑ \*\*\* q=4.1e−11** | **#1 ↑ \*\*\* q=1.9e−8** | **#1 ↑ \*\*\* q=3.6e−14** | **#1 ↓ ns q=0.324** | **#2 ↑ \*\*\* q=8.2e−8** | **#3 ↑ \*\*\* q=4.4e−6** | #4 ↑ *** q=5.8e−11 | **7** |
| **Frontoparietal** | **#3 ↓ ns q=0.215** | #7 ↑ *** q=3.4e−6 | #7 ↑ *** q=9.7e−5 | #7 ↑ *** q=5.8e−9 | #8 ↓ ns q=0.570 | #5 ↑ *** q=4.4e−7 | #6 ↑ *** q=1.0e−4 | **#1 ↑ \*\*\* q=2.1e−11** | **2** |
| **DMN** | #4 ↓ ns q=0.215 | **#2 ↑ \*\*\* q=6.7e−10** | **#2 ↑ \*\*\* q=1.5e−7** | **#2 ↑ \*\*\* q=1.2e−13** | **#3 ↓ ns q=0.411** | #4 ↑ *** q=2.7e−7 | #4 ↑ *** q=2.9e−5 | **#3 ↑ \*\*\* q=5.8e−11** | **5** |
| **Subcortical** | #7 ↑ ns q=0.702 | #6 ↑ *** q=5.7e−7 | #6 ↑ *** q=2.9e−5 | #6 ↑ *** q=5.7e−9 | #4 ↓ ns q=0.411 | **#3 ↑ \*\*\* q=9.4e−8** | **#2 ↑ \*\*\* q=3.0e−6** | #8 ↑ *** q=1.4e−9 | **2** |
| **Cerebellar** | #8 ↑ ns q=0.826 | #9 ↑ * q=0.019 | #9 ↑ ns q=0.091 | #9 ↑ ** q=0.002 | #6 ↑ ns q=0.411 | #9 ↑ *** q=2.2e−4 | #9 ↑ * q=0.021 | #9 ↑ *** q=8.8e−8 | **0** |

Primary sample, adjusted for age, sex and education; CN 316, MCI 176. Cell = rank · direction (↓ lower in MCI, ↑ higher in MCI) · significance · BH-FDR q (over the nine networks of each measure). Bold = top-three rank for that measure. Method as in Supplementary Table S2.

**Supplementary Table S10.**
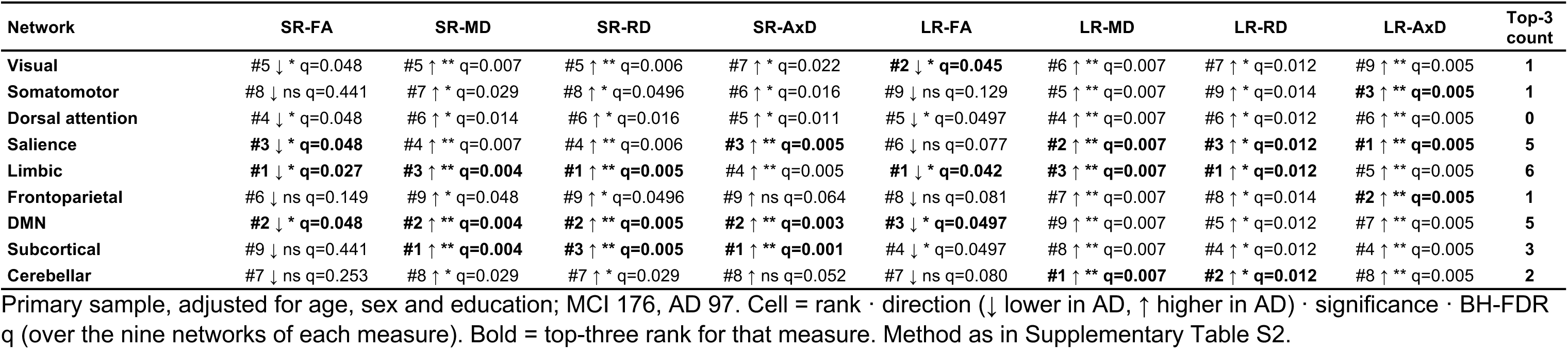
Ranked matrix — B · SR / LR tracts only, MCI–AD.

**Supplementary Table S11.** Significant signals — B · SR / LR tracts only, ranked by CN–AD effect size.

| **Rank** | **Network** | **Measure** | **Direction (CN–AD)** | **Cliff's δ (CN–AD)** | **q (BH-FDR)** |
|---|---|---|---|---|---|
| 1 | DMN | SR-AxD | ↑ higher in AD | −0.5526 | 3.58e−17 |
| 2 | Subcortical | SR-AxD | ↑ higher in AD | −0.541 | 2.95e−19 |
| 3 | Limbic | SR-AxD | ↑ higher in AD | −0.5324 | 2.20e−15 |
| 4 | Limbic | SR-MD | ↑ higher in AD | −0.5245 | 5.74e−16 |
| 5 | DMN | SR-MD | ↑ higher in AD | −0.5194 | 4.79e−16 |
| 6 | Salience | SR-AxD | ↑ higher in AD | −0.5176 | 2.66e−14 |
| 7 | Frontoparietal | LR-AxD | ↑ higher in AD | −0.5115 | 2.02e−14 |
| 8 | Somatomotor | LR-AxD | ↑ higher in AD | −0.5065 | 1.10e−14 |
| 9 | Limbic | SR-RD | ↑ higher in AD | −0.5023 | 1.25e−14 |
| 10 | Salience | LR-AxD | ↑ higher in AD | −0.5019 | 8.17e−14 |

Primary sample, adjusted for age, sex and education; CN 316, AD 97; the 10 largest |δ| of the 67 cells with q < 0.05; q as in the ranked matrix. Method as in Supplementary Table S2.

**Supplementary Table S12.** Significant signals — B · SR / LR tracts only, ranked by CN–MCI effect size.

| **Rank** | **Network** | **Measure** | **Direction (CN–MCI)** | **Cliff's δ (CN–MCI)** | **q (BH-FDR)** |
|---|---|---|---|---|---|
| 1 | Limbic | SR-AxD | ↑ higher in MCI | −0.3964 | 3.62e−14 |
| 2 | DMN | SR-AxD | ↑ higher in MCI | −0.3862 | 1.20e−13 |
| 3 | Salience | SR-AxD | ↑ higher in MCI | −0.3714 | 5.76e−13 |
| 4 | Frontoparietal | LR-AxD | ↑ higher in MCI | −0.3532 | 2.09e−11 |
| 5 | Limbic | SR-MD | ↑ higher in MCI | −0.3526 | 4.10e−11 |
| 6 | Visual | LR-AxD | ↑ higher in MCI | −0.3514 | 2.09e−11 |
| 7 | DMN | LR-AxD | ↑ higher in MCI | −0.3392 | 5.81e−11 |
| 8 | Limbic | LR-AxD | ↑ higher in MCI | −0.3386 | 5.81e−11 |
| 9 | Salience | LR-AxD | ↑ higher in MCI | −0.3336 | 1.29e−10 |
| 10 | DMN | SR-MD | ↑ higher in MCI | −0.3291 | 6.74e−10 |

Primary sample, adjusted for age, sex and education; CN 316, MCI 176; the 10 largest |δ| of the 53 cells with q < 0.05; q as in the ranked matrix. Method as in Supplementary Table S2.

**Supplementary Table S13.**
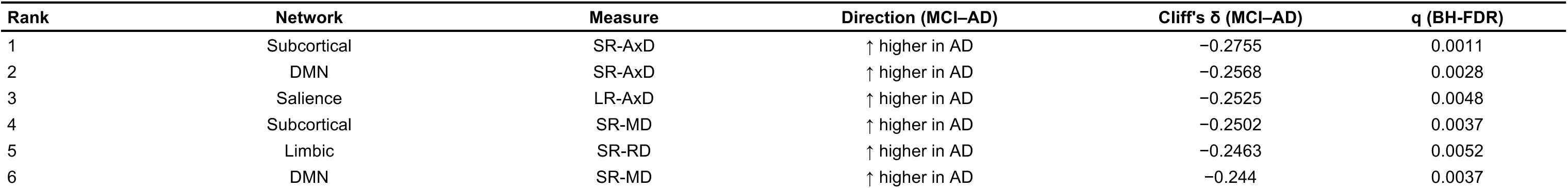
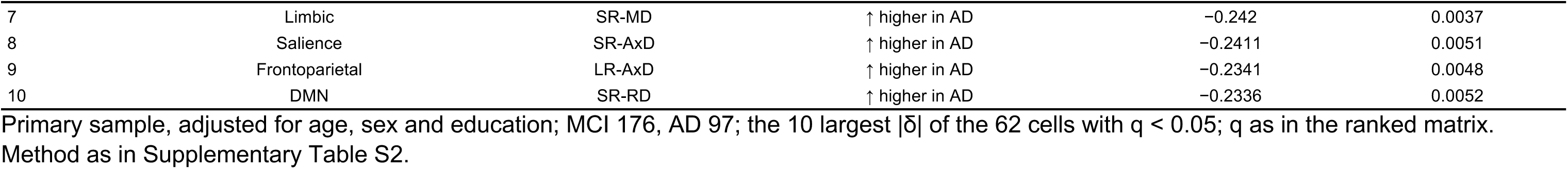
Significant signals — B · SR / LR tracts only, ranked by MCI–AD effect size.

**Supplementary Table S14.** Ranked matrix — C · SR / LR EDR exceptions only, CN–AD.

| **Network** | **SRexc-FA** | **SRexc-MD** | **SRexc-RD** | **SRexc-AxD** | **LRexc-FA** | **LRexc-MD** | **LRexc-RD** | **LRexc-AxD** | **Top-3 count** |
|---|---|---|---|---|---|---|---|---|---|
| **Visual** | #5 ↓ ** q=0.006 | **#1 ↑ \*\*\* q=5.4e−7** | **#1 ↑ \*\*\* q=3.9e−7** | **#3 ↑ \*\*\* q=4.6e−6** | **#2 ↓ \*\*\* q=2.0e−4** | **#2 ↑ \*\*\* q=1.7e−11** | **#2 ↑ \*\*\* q=3.3e−11** | **#2 ↑ \*\*\* q=2.9e−9** | **7** |
| **Somatomotor** | #8 ↓ ns q=0.231 | #7 ↑ ** q=0.002 | #7 ↑ ** q=0.007 | #6 ↑ *** q=4.8e−4 | #9 ↑ ns q=0.913 | #9 ↑ ** q=0.002 | #9 ↑ * q=0.017 | #8 ↑ *** q=1.1e−5 | **0** |
| **Dorsal attention** | **#2 ↓ \*\* q=0.001** | **#3 ↑ \*\*\* q=1.6e−6** | **#3 ↑ \*\*\* q=2.2e−6** | #5 ↑ *** q=9.1e−6 | **#3 ↓ \*\* q=0.001** | #8 ↑ *** q=2.3e−6 | #6 ↑ *** q=2.7e−6 | #9 ↑ *** q=1.1e−4 | **4** |
| **Salience** | #4 ↓ ** q=0.001 | #5 ↑ *** q=9.9e−5 | #5 ↑ *** q=3.2e−5 | #7 ↑ ** q=0.001 | #8 ↓ ns q=0.838 | **#3 ↑ \*\*\* q=7.7e−11** | #5 ↑ *** q=1.6e−6 | **#1 ↑ \*\*\* q=1.6e−14** | **2** |
| **Limbic** | #6 ↓ * q=0.022 | #6 ↑ *** q=7.6e−4 | #6 ↑ *** q=5.1e−4 | #8 ↑ ** q=0.002 | **#1 ↓ \*\*\* q=1.7e−7** | **#1 ↑ \*\*\* q=3.8e−14** | **#1 ↑ \*\*\* q=1.9e−16** | #4 ↑ *** q=4.9e−9 | **3** |
| **Frontoparietal** | **#3 ↓ \*\* q=0.001** | #4 ↑ *** q=3.7e−6 | #4 ↑ *** q=1.1e−5 | **#2 ↑ \*\*\* q=4.6e−6** | #5 ↓ * q=0.014 | #7 ↑ *** q=3.2e−6 | #7 ↑ *** q=1.1e−5 | #6 ↑ *** q=2.9e−6 | **2** |
| **DMN** | **#1 ↓ \*\* q=0.001** | **#2 ↑ \*\*\* q=1.1e−6** | **#2 ↑ \*\*\* q=2.2e−6** | #4 ↑ *** q=6.0e−6 | #4 ↓ ** q=0.006 | #5 ↑ *** q=1.8e−7 | #4 ↑ *** q=3.8e−7 | #7 ↑ *** q=4.1e−6 | **3** |
| **Subcortical** | #7 ↑ ns q=0.231 | #8 ↑ ** q=0.009 | #9 ↑ ns q=0.234 | **#1 ↑ \*\*\* q=6.0e−6** | #6 ↓ ns q=0.215 | #4 ↑ *** q=1.4e−10 | **#3 ↑ \*\*\* q=2.7e−8** | **#3 ↑ \*\*\* q=6.6e−10** | **3** |
| **Cerebellar** | #9 ↓ ns q=0.427 | #9 ↑ ns q=0.107 | #8 ↑ * q=0.024 | #9 ↑ ns q=0.583 | #7 ↓ ns q=0.792 | #6 ↑ *** q=2.3e−6 | #8 ↑ *** q=2.5e−4 | #5 ↑ *** q=2.4e−7 | **0** |

Primary sample, adjusted for age, sex and education; CN 316, AD 97; per cell, participants with exceptions in that network and range: CN 271–316, AD 79–97. Cell = rank · direction (↓ lower in AD, ↑ higher in AD) · significance · BH-FDR q (over the nine networks of each measure). Bold = top-three rank for that measure. Group C, EDR-exception connections: the same node-level measures as group B, but computed using only the EDR-exception edges (weight above the mean plus three standard deviations of the participant's own edges of similar length), split by the exception's short- or long-range class; directly comparable column for column with groups A and B. Exception edges are sparse, so a network and range with few exceptions has fewer participants (down to CN 271, MCI 138, AD 79 per cell). Method as in Supplementary Table S2.

**Supplementary Table S15.**
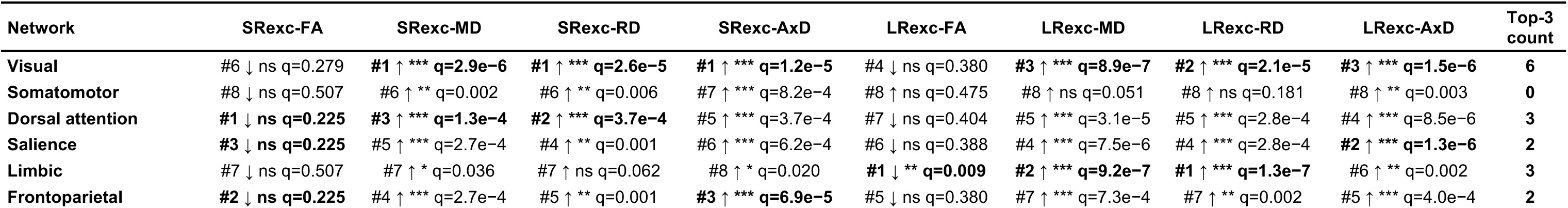
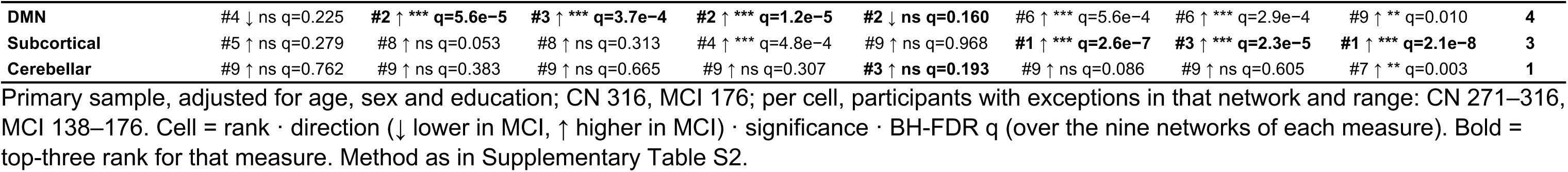
Ranked matrix — C · SR / LR EDR exceptions only, CN–MCI.

| **Network** | **SRexc-FA** | **SRexc-MD** | **SRexc-RD** | **SRexc-AxD** | **LRexc-FA** | **LRexc-MD** | **LRexc-RD** | **LRexc-AxD** | **Top-3 count** |
|---|---|---|---|---|---|---|---|---|---|
| **Visual** | #6 ↓ ns q=0.279 | **#1 ↑ \*\*\* q=2.9e−6** | **#1 ↑ \*\*\* q=2.6e−5** | **#1 ↑ \*\*\* q=1.2e−5** | #4 ↓ ns q=0.380 | **#3 ↑ \*\*\* q=8.9e−7** | **#2 ↑ \*\*\* q=2.1e−5** | **#3 ↑ \*\*\* q=1.5e−6** | **6** |
| **Somatomotor** | #8 ↓ ns q=0.507 | #6 ↑ ** q=0.002 | #6 ↑ ** q=0.006 | #7 ↑ *** q=8.2e−4 | #8 ↑ ns q=0.475 | #8 ↑ ns q=0.051 | #8 ↑ ns q=0.181 | #8 ↑ ** q=0.003 | **0** |
| **Dorsal attention** | **#1 ↓ ns q=0.225** | **#3 ↑ \*\*\* q=1.3e−4** | **#2 ↑ \*\*\* q=3.7e−4** | #5 ↑ *** q=3.7e−4 | #7 ↓ ns q=0.404 | #5 ↑ *** q=3.1e−5 | #5 ↑ *** q=2.8e−4 | #4 ↑ *** q=8.5e−6 | **3** |
| **Salience** | **#3 ↓ ns q=0.225** | #5 ↑ *** q=2.7e−4 | #4 ↑ ** q=0.001 | #6 ↑ *** q=6.2e−4 | #6 ↓ ns q=0.388 | #4 ↑ *** q=7.5e−6 | #4 ↑ *** q=2.8e−4 | **#2 ↑ \*\*\* q=1.3e−6** | **2** |
| **Limbic** | #7 ↓ ns q=0.507 | #7 ↑ * q=0.036 | #7 ↑ ns q=0.062 | #8 ↑ * q=0.020 | **#1 ↓ \*\* q=0.009** | **#2 ↑ \*\*\* q=9.2e−7** | **#1 ↑ \*\*\* q=1.3e−7** | #6 ↑ ** q=0.002 | **3** |
| **Frontoparietal** | **#2 ↓ ns q=0.225** | #4 ↑ *** q=2.7e−4 | #5 ↑ ** q=0.001 | **#3 ↑ \*\*\* q=6.9e−5** | #5 ↓ ns q=0.380 | #7 ↑ *** q=7.3e−4 | #7 ↑ ** q=0.002 | #5 ↑ *** q=4.0e−4 | **2** |
| **DMN** | #4 ↓ ns q=0.225 | **#2 ↑ \*\*\* q=5.6e−5** | **#3 ↑ \*\*\* q=3.7e−4** | **#2 ↑ \*\*\* q=1.2e−5** | **#2 ↓ ns q=0.160** | #6 ↑ *** q=5.6e−4 | #6 ↑ *** q=2.9e−4 | #9 ↑ ** q=0.010 | **4** |
| **Subcortical** | #5 ↑ ns q=0.279 | #8 ↑ ns q=0.053 | #8 ↑ ns q=0.313 | #4 ↑ *** q=4.8e−4 | #9 ↑ ns q=0.968 | **#1 ↑ \*\*\* q=2.6e−7** | **#3 ↑ \*\*\* q=2.3e−5** | **#1 ↑ \*\*\* q=2.1e−8** | **3** |
| **Cerebellar** | #9 ↑ ns q=0.762 | #9 ↑ ns q=0.383 | #9 ↑ ns q=0.665 | #9 ↑ ns q=0.307 | **#3 ↑ ns q=0.193** | #9 ↑ ns q=0.086 | #9 ↑ ns q=0.605 | #7 ↑ ** q=0.003 | **1** |

Primary sample, adjusted for age, sex and education; CN 316, MCI 176; per cell, participants with exceptions in that network and range: CN 271–316, MCI 138–176. Cell = rank · direction (↓ lower in MCI, ↑ higher in MCI) · significance · BH-FDR q (over the nine networks of each measure). Bold = top-three rank for that measure. Method as in Supplementary Table S2.

**Supplementary Table S16.** Ranked matrix — C · SR / LR EDR exceptions only, MCI–AD.

| **Network** | **SRexc-FA** | **SRexc-MD** | **SRexc-RD** | **SRexc-AxD** | **LRexc-FA** | **LRexc-MD** | **LRexc-RD** | **LRexc-AxD** | **Top-3 count** |
|---|---|---|---|---|---|---|---|---|---|
| **Visual** | #4 ↓ ns q=0.128 | **#3 ↑ ns q=0.145** | **#2 ↑ ns q=0.104** | #4 ↑ ns q=0.244 | **#1 ↓ \* q=0.036** | **#2 ↑ \*\* q=0.003** | **#2 ↑ \*\* q=0.004** | #5 ↑ * q=0.017 | **5** |
| **Somatomotor** | #8 ↓ ns q=0.550 | #9 ↑ ns q=0.367 | #8 ↑ ns q=0.427 | #7 ↑ ns q=0.389 | #9 ↓ ns q=0.566 | #8 ↑ ns q=0.148 | #9 ↑ ns q=0.210 | #6 ↑ * q=0.045 | **0** |
| **Dorsal attention** | **#3 ↓ ns q=0.128** | **#1 ↑ ns q=0.145** | **#1 ↑ ns q=0.104** | **#3 ↑ ns q=0.238** | **#3 ↓ \* q=0.036** | #9 ↑ ns q=0.154 | #8 ↑ ns q=0.080 | #9 ↑ ns q=0.839 | **5** |
| **Salience** | **#2 ↓ ns q=0.128** | #6 ↑ ns q=0.261 | #7 ↑ ns q=0.151 | #8 ↑ ns q=0.389 | #8 ↑ ns q=0.566 | #4 ↑ ** q=0.003 | #5 ↑ ns q=0.061 | **#1 ↑ \*\*\* q=2.8e−4** | **2** |
| **Limbic** | #6 ↓ ns q=0.164 | #5 ↑ ns q=0.168 | #5 ↑ ns q=0.148 | #5 ↑ ns q=0.260 | **#2 ↓ \* q=0.036** | **#1 ↑ \*\*\* q=6.2e−4** | **#1 ↑ \*\*\* q=5.4e−4** | **#2 ↑ \*\* q=0.005** | **4** |
| **Frontoparietal** | #5 ↓ ns q=0.128 | **#2 ↑ ns q=0.145** | **#3 ↑ ns q=0.104** | **#2 ↑ ns q=0.238** | #6 ↓ ns q=0.188 | #6 ↑ ns q=0.061 | #6 ↑ ns q=0.061 | #7 ↑ ns q=0.051 | **3** |
| **DMN** | **#1 ↓ ns q=0.128** | #4 ↑ ns q=0.145 | #4 ↑ ns q=0.104 | #6 ↑ ns q=0.260 | #5 ↓ ns q=0.188 | #5 ↑ * q=0.014 | #4 ↑ ns q=0.059 | **#3 ↑ \* q=0.015** | **2** |
| **Subcortical** | #9 ↑ ns q=0.807 | #7 ↑ ns q=0.367 | #9 ↑ ns q=0.728 | **#1 ↑ ns q=0.238** | #7 ↓ ns q=0.188 | #7 ↑ ns q=0.076 | #7 ↑ ns q=0.061 | #8 ↑ ns q=0.121 | **1** |
| **Cerebellar** | #7 ↓ ns q=0.389 | #8 ↑ ns q=0.367 | #6 ↑ ns q=0.151 | #9 ↓ ns q=0.884 | #4 ↓ ns q=0.150 | **#3 ↑ \*\* q=0.003** | **#3 ↑ \*\* q=0.009** | #4 ↑ * q=0.015 | **2** |

Primary sample, adjusted for age, sex and education; MCI 176, AD 97; per cell, participants with exceptions in that network and range: MCI 138–176, AD 79–97. Cell = rank · direction (↓ lower in AD, ↑ higher in AD) · significance · BH-FDR q (over the nine networks of each measure). Bold = top-three rank for that measure. Method as in Supplementary Table S2.

**Supplementary Table S17.** Significant signals — C · SR / LR EDR exceptions only, ranked by CN–AD effect size.

| **Rank** | **Network** | **Measure** | **Direction (CN–AD)** | **Cliff's δ (CN–AD)** | **q (BH-FDR)** |
|---|---|---|---|---|---|
| 1 | Limbic | LRexc-RD | ↑ higher in AD | −0.5342 | 1.95e−16 |
| 2 | Limbic | LRexc-MD | ↑ higher in AD | −0.5229 | 3.80e−14 |
| 3 | Salience | LRexc-AxD | ↑ higher in AD | −0.5185 | 1.60e−14 |
| 4 | Visual | LRexc-MD | ↑ higher in AD | −0.4625 | 1.68e−11 |
| 5 | Visual | LRexc-RD | ↑ higher in AD | −0.4507 | 3.28e−11 |
| 6 | Salience | LRexc-MD | ↑ higher in AD | −0.442 | 7.72e−11 |
| 7 | Visual | LRexc-AxD | ↑ higher in AD | −0.4186 | 2.88e−9 |
| 8 | Subcortical | LRexc-MD | ↑ higher in AD | −0.4157 | 1.44e−10 |
| 9 | Subcortical | LRexc-AxD | ↑ higher in AD | −0.4157 | 6.63e−10 |
| 10 | Limbic | LRexc-AxD | ↑ higher in AD | −0.397 | 4.93e−9 |

Primary sample, adjusted for age, sex and education; CN 316, AD 97; the 10 largest |δ| of the 62 cells with q < 0.05; q as in the ranked matrix. Method as in Supplementary Table S2.

**Supplementary Table S18.**
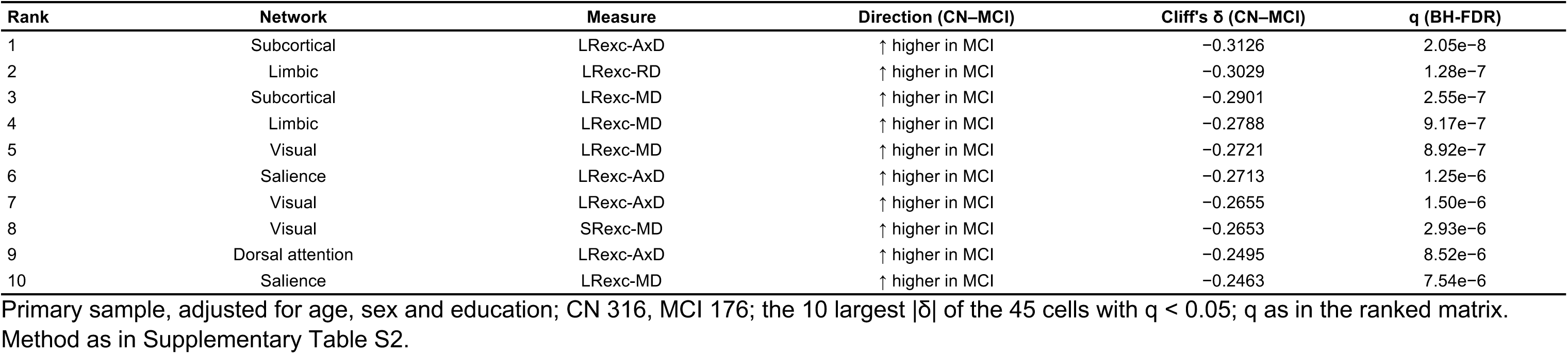
Significant signals — C · SR / LR EDR exceptions only, ranked by CN–MCI effect size.

| **Rank** | **Network** | **Measure** | **Direction (CN–MCI)** | **Cliff's δ (CN–MCI)** | **q (BH-FDR)** |
|---|---|---|---|---|---|
| 1 | Subcortical | LRexc-AxD | ↑ higher in MCI | −0.3126 | 2.05e−8 |
| 2 | Limbic | LRexc-RD | ↑ higher in MCI | −0.3029 | 1.28e−7 |
| 3 | Subcortical | LRexc-MD | ↑ higher in MCI | −0.2901 | 2.55e−7 |
| 4 | Limbic | LRexc-MD | ↑ higher in MCI | −0.2788 | 9.17e−7 |
| 5 | Visual | LRexc-MD | ↑ higher in MCI | −0.2721 | 8.92e−7 |
| 6 | Salience | LRexc-AxD | ↑ higher in MCI | −0.2713 | 1.25e−6 |
| 7 | Visual | LRexc-AxD | ↑ higher in MCI | −0.2655 | 1.50e−6 |
| 8 | Visual | SRexc-MD | ↑ higher in MCI | −0.2653 | 2.93e−6 |
| 9 | Dorsal attention | LRexc-AxD | ↑ higher in MCI | −0.2495 | 8.52e−6 |
| 10 | Salience | LRexc-MD | ↑ higher in MCI | −0.2463 | 7.54e−6 |

Primary sample, adjusted for age, sex and education; CN 316, MCI 176; the 10 largest |δ| of the 45 cells with q < 0.05; q as in the ranked matrix. Method as in Supplementary Table S2.

**Supplementary Table S19.**
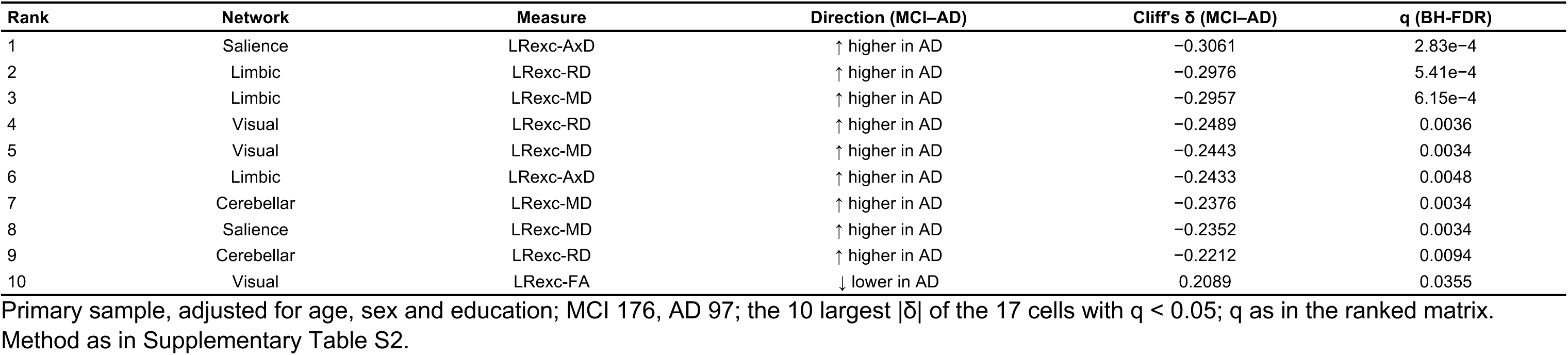
Significant signals — C · SR / LR EDR exceptions only, ranked by MCI–AD effect size.

| **Rank** | **Network** | **Measure** | **Direction (MCI–AD)** | **Cliff's δ (MCI–AD)** | **q (BH-FDR)** |
|---|---|---|---|---|---|
| 1 | Salience | LRexc-AxD | ↑ higher in AD | −0.3061 | 2.83e−4 |
| 2 | Limbic | LRexc-RD | ↑ higher in AD | −0.2976 | 5.41e−4 |
| 3 | Limbic | LRexc-MD | ↑ higher in AD | −0.2957 | 6.15e−4 |
| 4 | Visual | LRexc-RD | ↑ higher in AD | −0.2489 | 0.0036 |
| 5 | Visual | LRexc-MD | ↑ higher in AD | −0.2443 | 0.0034 |
| 6 | Limbic | LRexc-AxD | ↑ higher in AD | −0.2433 | 0.0048 |
| 7 | Cerebellar | LRexc-MD | ↑ higher in AD | −0.2376 | 0.0034 |
| 8 | Salience | LRexc-MD | ↑ higher in AD | −0.2352 | 0.0034 |
| 9 | Cerebellar | LRexc-RD | ↑ higher in AD | −0.2212 | 0.0094 |
| 10 | Visual | LRexc-FA | ↓ lower in AD | 0.2089 | 0.0355 |

Primary sample, adjusted for age, sex and education; MCI 176, AD 97; the 10 largest |δ| of the 17 cells with q < 0.05; q as in the ranked matrix. Method as in Supplementary Table S2.

**Supplementary Table S20.**
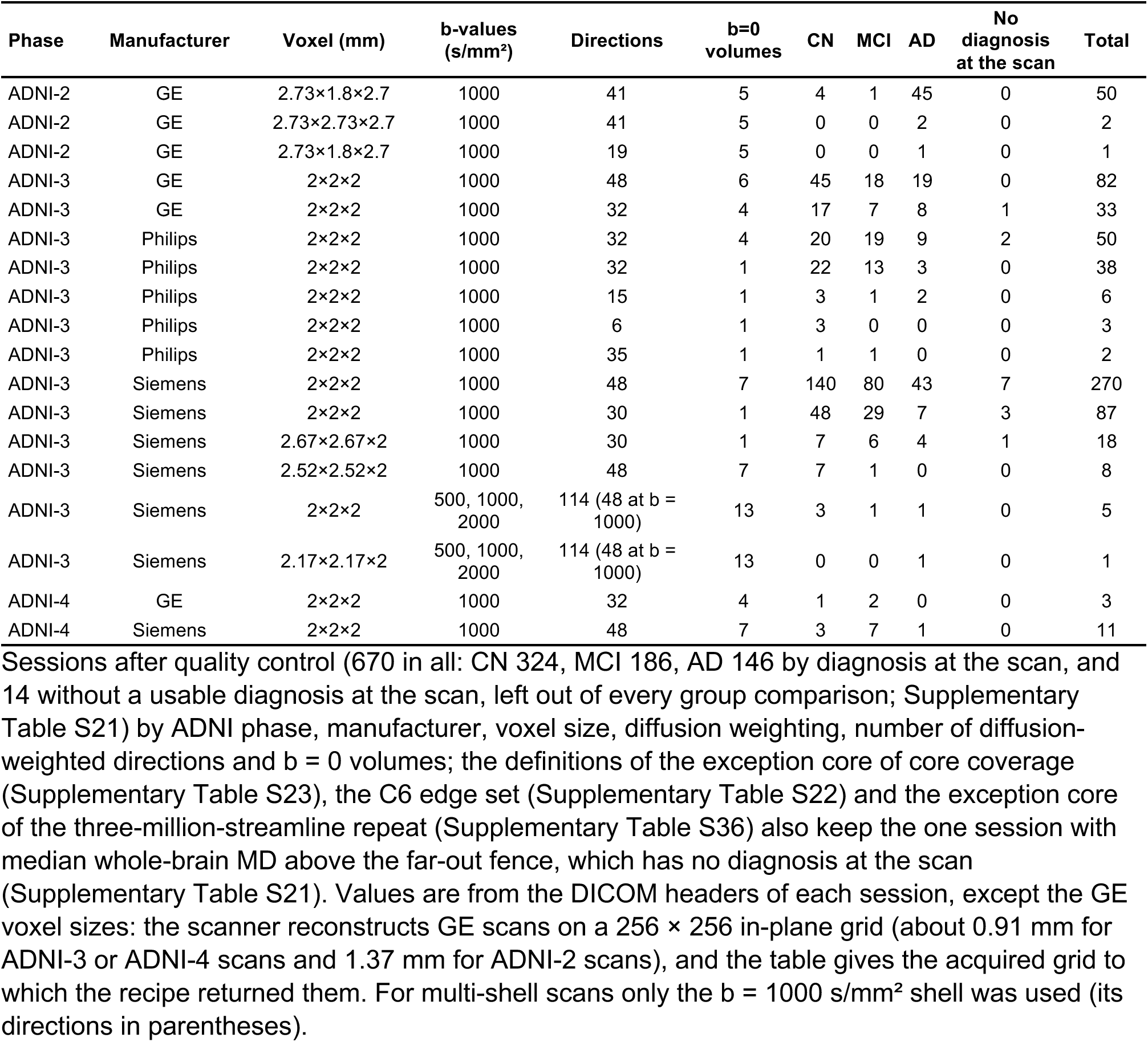
Diffusion acquisition of the sessions after quality control.

**Supplementary Table S21.** Quality-control exclusions and participants not grouped.

| **Reason** | **CN** | **MCI** | **AD** | **not grouped** | **of which ADNI-3** |
|---|---|---|---|---|---|
| subjective memory concern (not grouped) | 0 | 0 | 0 | 29 | 27 |
| median MD above far-out fence (enrolled as CN; no diagnosis at the scan) | 0 | 0 | 0 | 1 | 1 |
| no usable diagnosis at the scan (no visit within 180 days; the visits before and after disagree or one is missing) | 0 | 0 | 0 | 11 | 11 |
| non-AD dementia at the scan | 0 | 0 | 0 | 3 | 3 |

Participants left out of the analyses or of the group comparisons, by reason and group (diagnosis at the scan; no identifiers). Not grouped: participants enrolled with subjective memory concern, who are held out of every analysis; the 14 participants who pass quality control but have no CN, MCI or AD diagnosis at the scan (11 with no usable diagnosis and 3 with non-AD dementia), who are left out of every group comparison and kept in the definitions that do not use diagnosis (the quality-control rules, the exception core of core coverage in Supplementary Table S23, the C6 edge set and the reference values of the robust z-scores of Supplementary Table S1); and the one session with median whole-brain MD above the far-out fence (enrolled as CN; no diagnosis at the scan), kept only in the definitions of the exception core of core coverage (Supplementary Table S23; defined in all 671 participants of the analysis cohort, whatever their diagnosis), the C6 edge set (Supplementary Table S22) and the exception core of the three-million-streamline repeat (Supplementary Table S36; it passes quality control there). Not counted in this table: 2 of the 702 processed sessions (ADNI-2, GE) had no diffusion-weighted volumes beyond b = 0 and could not be reconstructed, which leaves the 700 sessions this table starts from; 7 of the 709 sessions with a stored eddy output were not processed (6 without an obtainable same-visit T1, 1 without readout time in its headers).

**Supplementary Table S22.**
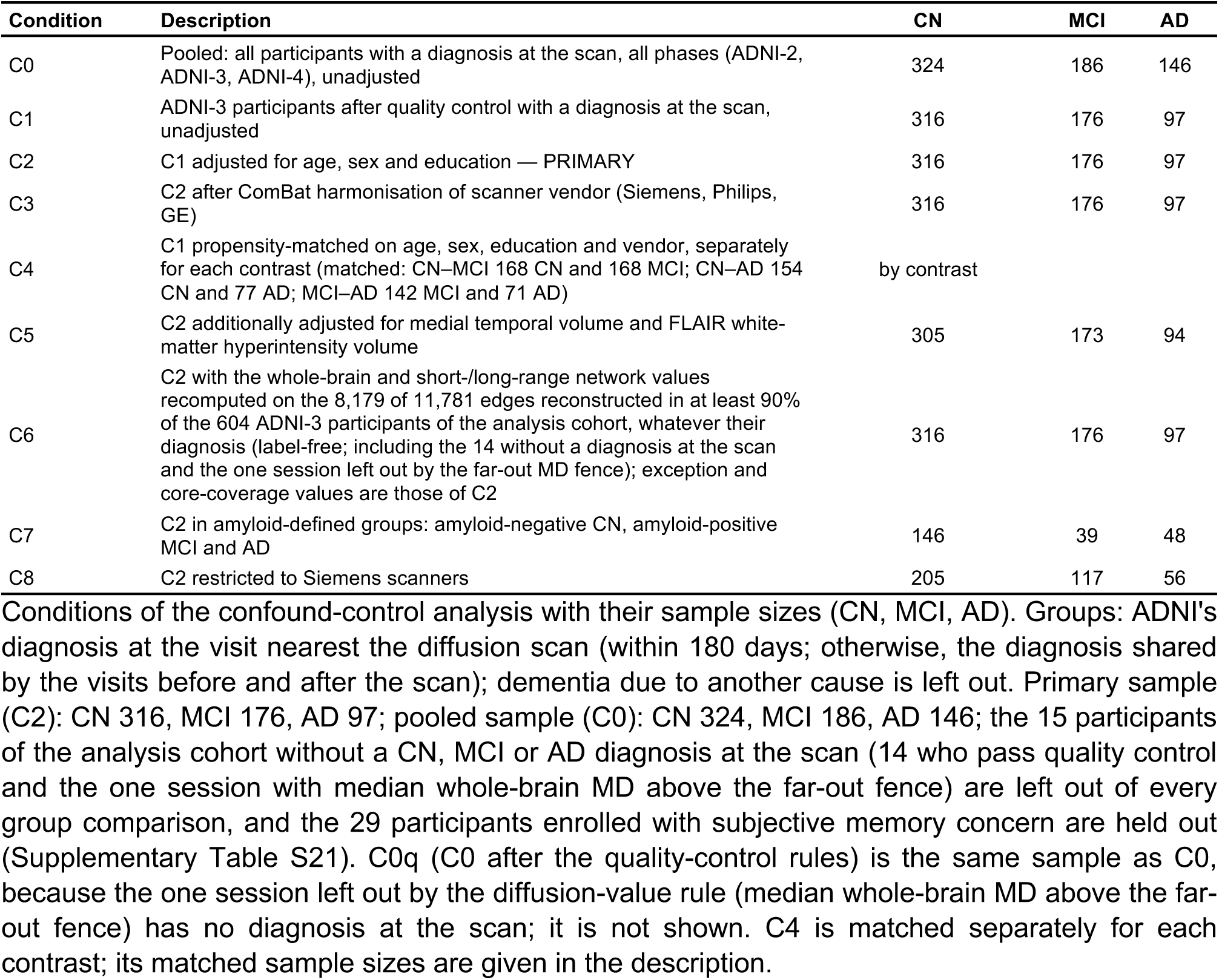
Analysis conditions and sample sizes.

**Supplementary Table S23.**
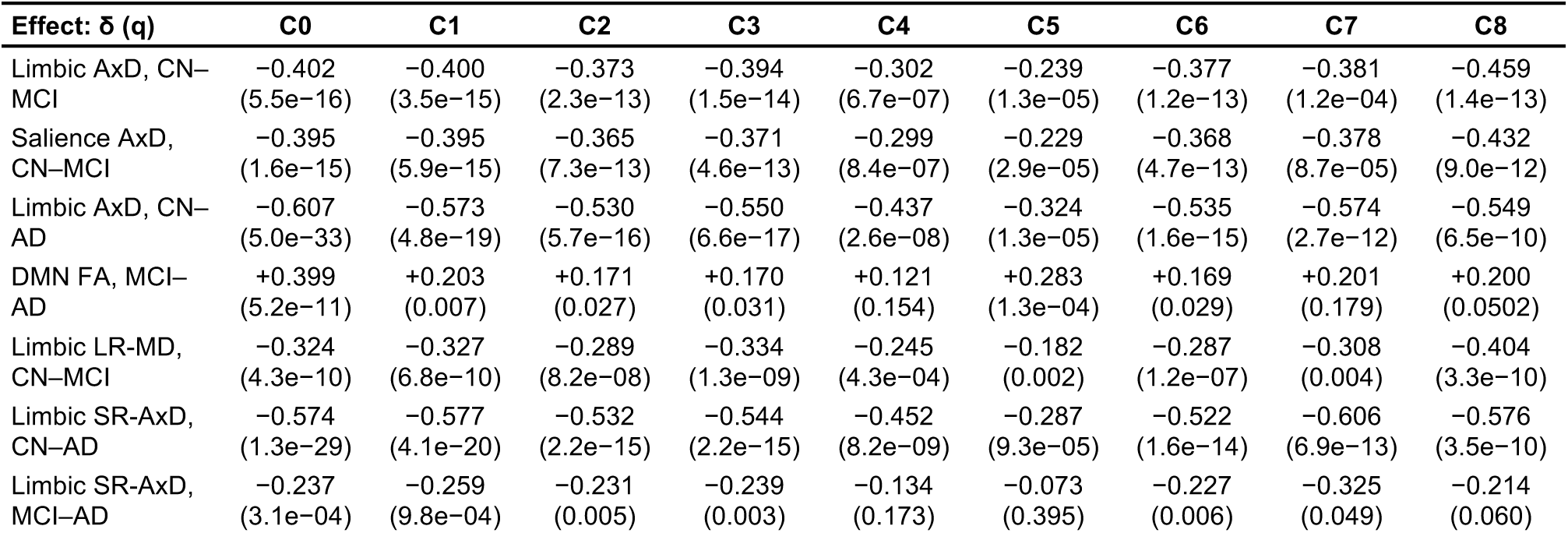
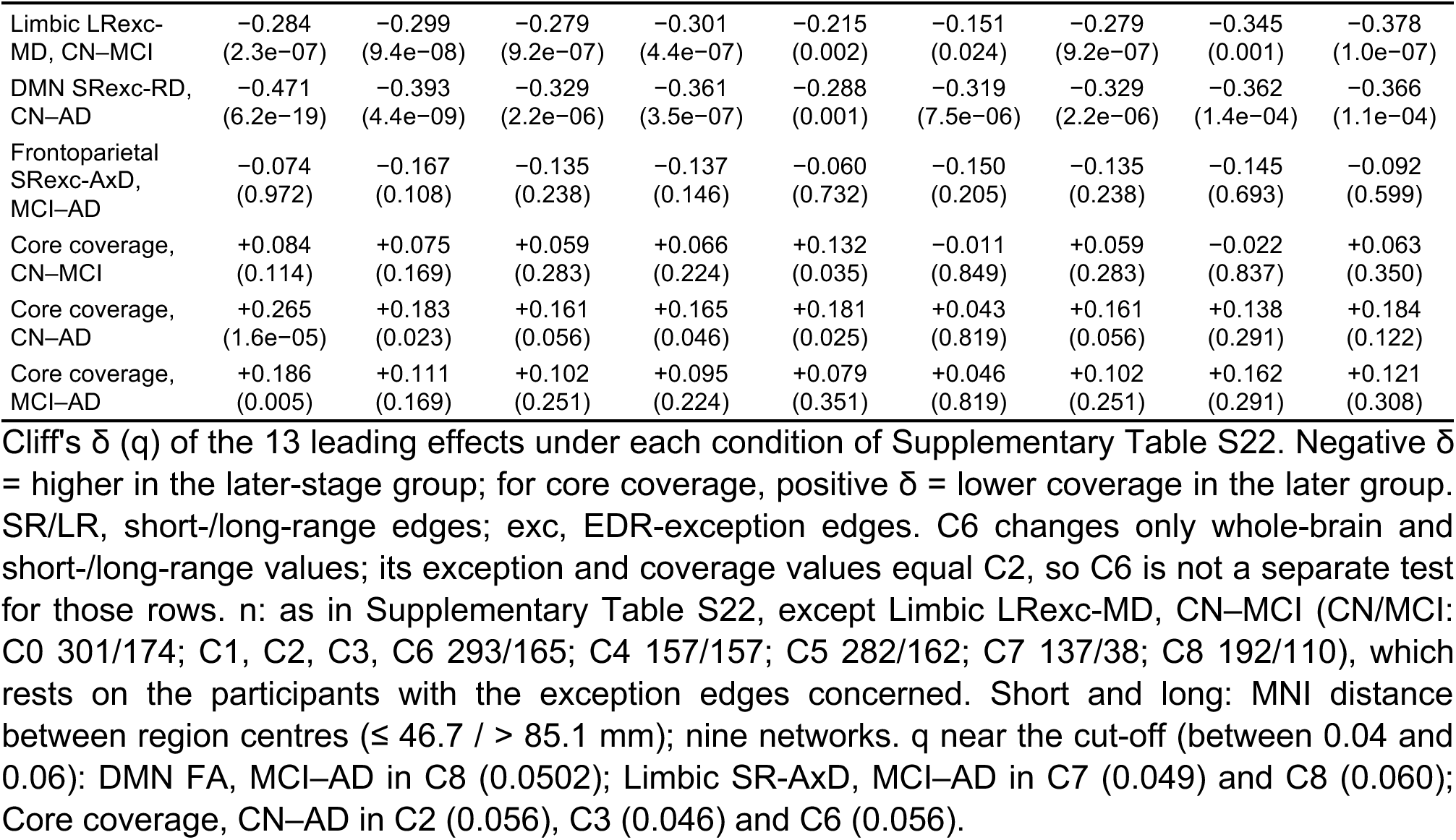
Leading effects under each condition.

| **Effect: δ (q)** | **C0** | **C1** | **C2** | **C3** | **C4** | **C5** | **C6** | **C7** | **C8** |
|---|---|---|---|---|---|---|---|---|---|
| Limbic AxD, CN–MCI | −0.402 (5.5e−16) | −0.400 (3.5e−15) | −0.373 (2.3e−13) | −0.394 (1.5e−14) | −0.302 (6.7e−07) | −0.239 (1.3e−05) | −0.377 (1.2e−13) | −0.381 (1.2e−04) | −0.459 (1.4e−13) |
| Salience AxD, CN–MCI | −0.395 (1.6e−15) | −0.395 (5.9e−15) | −0.365 (7.3e−13) | −0.371 (4.6e−13) | −0.299 (8.4e−07) | −0.229 (2.9e−05) | −0.368 (4.7e−13) | −0.378 (8.7e−05) | −0.432 (9.0e−12) |
| Limbic AxD, CN–AD | −0.607 (5.0e−33) | −0.573 (4.8e−19) | −0.530 (5.7e−16) | −0.550 (6.6e−17) | −0.437 (2.6e−08) | −0.324 (1.3e−05) | −0.535 (1.6e−15) | −0.574 (2.7e−12) | −0.549 (6.5e−10) |
| DMN FA, MCI–AD | +0.399 (5.2e−11) | +0.203 (0.007) | +0.171 (0.027) | +0.170 (0.031) | +0.121 (0.154) | +0.283 (1.3e−04) | +0.169 (0.029) | +0.201 (0.179) | +0.200 (0.0502) |
| Limbic LR-MD, CN–MCI | −0.324 (4.3e−10) | −0.327 (6.8e−10) | −0.289 (8.2e−08) | −0.334 (1.3e−09) | −0.245 (4.3e−04) | −0.182 (0.002) | −0.287 (1.2e−07) | −0.308 (0.004) | −0.404 (3.3e−10) |
| Limbic SR-AxD, CN–AD | −0.574 (1.3e−29) | −0.577 (4.1e−20) | −0.532 (2.2e−15) | −0.544 (2.2e−15) | −0.452 (8.2e−09) | −0.287 (9.3e−05) | −0.522 (1.6e−14) | −0.606 (6.9e−13) | −0.576 (3.5e−10) |
| Limbic SR-AxD, MCI–AD | −0.237 (3.1e−04) | −0.259 (9.8e−04) | −0.231 (0.005) | −0.239 (0.003) | −0.134 (0.173) | −0.073 (0.395) | −0.227 (0.006) | −0.325 (0.049) | −0.214 (0.060) |
| Limbic LRexc-MD, CN–MCI | −0.284 (2.3e−07) | −0.299 (9.4e−08) | −0.279 (9.2e−07) | −0.301 (4.4e−07) | −0.215 (0.002) | −0.151 (0.024) | −0.279 (9.2e−07) | −0.345 (0.001) | −0.378 (1.0e−07) |
| DMN SRexc-RD, CN–AD | −0.471 (6.2e−19) | −0.393 (4.4e−09) | −0.329 (2.2e−06) | −0.361 (3.5e−07) | −0.288 (0.001) | −0.319 (7.5e−06) | −0.329 (2.2e−06) | −0.362 (1.4e−04) | −0.366 (1.1e−04) |
| Frontoparietal SRexc-AxD, MCI–AD | −0.074 (0.972) | −0.167 (0.108) | −0.135 (0.238) | −0.137 (0.146) | −0.060 (0.732) | −0.150 (0.205) | −0.135 (0.238) | −0.145 (0.693) | −0.092 (0.599) |
| Core coverage, CN–MCI | +0.084 (0.114) | +0.075 (0.169) | +0.059 (0.283) | +0.066 (0.224) | +0.132 (0.035) | −0.011 (0.849) | +0.059 (0.283) | −0.022 (0.837) | +0.063 (0.350) |
| Core coverage, CN–AD | +0.265 (1.6e−05) | +0.183 (0.023) | +0.161 (0.056) | +0.165 (0.046) | +0.181 (0.025) | +0.043 (0.819) | +0.161 (0.056) | +0.138 (0.291) | +0.184 (0.122) |
| Core coverage, MCI–AD | +0.186 (0.005) | +0.111 (0.169) | +0.102 (0.251) | +0.095 (0.224) | +0.079 (0.351) | +0.046 (0.819) | +0.102 (0.251) | +0.162 (0.291) | +0.121 (0.308) |

Cliff's δ (q) of the 13 leading effects under each condition of Supplementary Table S22. Negative δ = higher in the later-stage group; for core coverage, positive δ = lower coverage in the later group. SR/LR, short-/long-range edges; exc, EDR-exception edges. C6 changes only whole-brain and short-/long-range values; its exception and coverage values equal C2, so C6 is not a separate test for those rows. n: as in Supplementary Table S22, except Limbic LRexc-MD, CN–MCI (CN/MCI: C0 301/174; C1, C2, C3, C6 293/165; C4 157/157; C5 282/162; C7 137/38; C8 192/110), which rests on the participants with the exception edges concerned. Short and long: MNI distance between region centres (≤ 46.7 / > 85.1 mm); nine networks. q near the cut-off (between 0.04 and 0.06): DMN FA, MCI–AD in C8 (0.0502); Limbic SR-AxD, MCI–AD in C7 (0.049) and C8 (0.060); Core coverage, CN–AD in C2 (0.056), C3 (0.046) and C6 (0.056).

**Supplementary Table S24.** Number of networks separating the groups, by condition.

| **Condition** | **AxD CN–MCI** | **AxD CN–AD** | **AxD MCI–AD** | **MD CN–MCI** | **MD CN–AD** | **MD MCI–AD** | **RD CN–MCI** | **RD CN–AD** | **RD MCI–AD** | **FA CN–MCI** | **FA CN–AD** | **FA MCI–AD** |
|---|---|---|---|---|---|---|---|---|---|---|---|---|
| C0 | 9 | 9 | 9 | 9 | 9 | 9 | 9 | 9 | 9 | 2 | 9 | 9 |
| C1 | 9 | 9 | 9 | 9 | 9 | 9 | 9 | 9 | 9 | 3 | 6 | 5 |
| C2 | 9 | 9 | 9 | 9 | 9 | 9 | 9 | 9 | 9 | 1 | 6 | 4 |
| C3 | 9 | 9 | 9 | 9 | 9 | 9 | 9 | 9 | 9 | 1 | 5 | 3 |
| C4 | 9 | 9 | 3 | 9 | 9 | 3 | 8 | 9 | 3 | 0 | 3 | 0 |
| C5 | 8 | 8 | 7 | 8 | 9 | 8 | 8 | 9 | 9 | 0 | 9 | 9 |
| C6 | 9 | 9 | 9 | 9 | 9 | 9 | 8 | 9 | 9 | 1 | 5 | 3 |
| C7 | 9 | 9 | 2 | 8 | 9 | 3 | 7 | 9 | 3 | 0 | 4 | 1 |
| C8 | 9 | 9 | 3 | 9 | 9 | 3 | 8 | 9 | 4 | 1 | 6 | 2 |

Networks with q < 0.05 for each measure and contrast, of 9 (the 12 brainstem nuclei are not estimable). n per condition as in Supplementary Table S22.

**Supplementary Table S25.** Short- versus long-range effects by condition.

| **Condition** | **Edges** | **Contrast** | **SR mean \|δ\|** | **LR mean \|δ\|** | **SR − LR [95% CI]** | **SR > LR cells** |
|---|---|---|---|---|---|---|
| C0 | All | CN–MCI | 0.252 | 0.250 | +0.002 [−0.020, +0.027] | 19/36 |
| C0 | All | CN–AD | 0.519 | 0.537 | −0.018 [−0.037, +0.002] | 17/36 |
| C0 | All | MCI–AD | 0.321 | 0.339 | −0.018 [−0.045, +0.009] | 14/36 |
| C0 | Exceptions | CN–MCI | 0.170 | 0.201 | −0.031 [−0.065, +0.008] | 15/36 |
| C0 | Exceptions | CN–AD | 0.333 | 0.445 | −0.111 [−0.145, −0.074] | 6/36 |
| C0 | Exceptions | MCI–AD | 0.194 | 0.277 | −0.083 [−0.122, −0.037] | 8/36 |
| C1 | All | CN–MCI | 0.254 | 0.252 | +0.003 [−0.019, +0.027] | 18/36 |
| C1 | All | CN–AD | 0.426 | 0.435 | −0.009 [−0.033, +0.018] | 21/36 |
| C1 | All | MCI–AD | 0.215 | 0.225 | −0.010 [−0.041, +0.022] | 18/36 |
| C1 | Exceptions | CN–MCI | 0.174 | 0.205 | −0.032 [−0.068, +0.006] | 15/36 |
| C1 | Exceptions | CN–AD | 0.288 | 0.374 | −0.087 [−0.129, −0.045] | 10/36 |
| C1 | Exceptions | MCI–AD | 0.135 | 0.200 | −0.065 [−0.115, −0.012] | 8/36 |
| C2 | All | CN–MCI | 0.221 | 0.218 | +0.002 [−0.022, +0.028] | 15/36 |
| C2 | All | CN–AD | 0.368 | 0.375 | −0.007 [−0.034, +0.023] | 21/36 |
| C2 | All | MCI–AD | 0.187 | 0.196 | −0.009 [−0.042, +0.026] | 17/36 |
| C2 | Exceptions | CN–MCI | 0.147 | 0.173 | −0.026 [−0.063, +0.014] | 15/36 |
| C2 | Exceptions | CN–AD | 0.241 | 0.312 | −0.071 [−0.118, −0.029] | 12/36 |
| C2 | Exceptions | MCI–AD | 0.113 | 0.169 | −0.057 [−0.104, −0.003] | 9/36 |
| C3 | All | CN–MCI | 0.226 | 0.238 | −0.012 [−0.040, +0.017] | 14/36 |
| C3 | All | CN–AD | 0.387 | 0.404 | −0.017 [−0.047, +0.015] | 17/36 |
| C3 | All | MCI–AD | 0.201 | 0.201 | +0.0002 [−0.035, +0.039] | 19/36 |
| C3 | Exceptions | CN–MCI | 0.143 | 0.175 | −0.032 [−0.072, +0.007] | 12/36 |
| C3 | Exceptions | CN–AD | 0.250 | 0.318 | −0.068 [−0.115, −0.025] | 16/36 |
| C3 | Exceptions | MCI–AD | 0.126 | 0.162 | −0.036 [−0.083, +0.014] | 14/36 |
| C4 | All | CN–MCI | 0.179 | 0.178 | +0.001 [−0.027, +0.027] | 18/36 |
| C4 | All | CN–AD | 0.306 | 0.311 | −0.005 [−0.035, +0.026] | 19/36 |
| C4 | All | MCI–AD | 0.133 | 0.130 | +0.002 [−0.029, +0.037] | 18/36 |
| C4 | Exceptions | CN–MCI | 0.120 | 0.140 | −0.019 [−0.057, +0.021] | 14/36 |
| C4 | Exceptions | CN–AD | 0.185 | 0.265 | −0.080 [−0.127, −0.028] | 7/36 |
| C4 | Exceptions | MCI–AD | 0.079 | 0.111 | −0.032 [−0.075, +0.031] | 11/36 |
| C5 | All | CN–MCI | 0.138 | 0.135 | +0.003 [−0.024, +0.028] | 19/36 |
| C5 | All | CN–AD | 0.303 | 0.334 | −0.031 [−0.060, +0.001] | 9/36 |
| C5 | All | MCI–AD | 0.186 | 0.222 | −0.036 [−0.070, +0.0003] | 2/36 |
| C5 | Exceptions | CN–MCI | 0.100 | 0.092 | +0.009 [−0.028, +0.047] | 23/36 |
| C5 | Exceptions | CN–AD | 0.239 | 0.255 | −0.016 [−0.059, +0.030] | 19/36 |
| C5 | Exceptions | MCI–AD | 0.155 | 0.185 | −0.029 [−0.083, +0.023] | 12/36 |
| C6 | All | CN–MCI | 0.219 | 0.217 | +0.001 [−0.024, +0.026] | 18/36 |
| C6 | All | CN–AD | 0.368 | 0.373 | −0.005 [−0.034, +0.027] | 17/36 |
| C6 | All | MCI–AD | 0.189 | 0.196 | −0.007 [−0.041, +0.031] | 17/36 |
| C6 | Exceptions | CN–MCI | 0.147 | 0.173 | −0.026 [−0.063, +0.014] | 15/36 |
| C6 | Exceptions | CN–AD | 0.241 | 0.312 | −0.071 [−0.118, −0.029] | 12/36 |
| C6 | Exceptions | MCI–AD | 0.113 | 0.169 | −0.057 [−0.104, −0.003] | 9/36 |
| C7 | All | CN–MCI | 0.202 | 0.238 | −0.036 [−0.082, +0.024] | 8/36 |
| C7 | All | CN–AD | 0.371 | 0.382 | −0.012 [−0.053, +0.040] | 21/36 |
| C7 | All | MCI–AD | 0.205 | 0.178 | +0.028 [−0.037, +0.090] | 25/36 |
| C7 | Exceptions | CN–MCI | 0.150 | 0.249 | −0.099 [−0.160, −0.004] | 7/36 |
| C7 | Exceptions | CN–AD | 0.256 | 0.331 | −0.076 [−0.136, −0.010] | 15/36 |
| C7 | Exceptions | MCI–AD | 0.119 | 0.126 | −0.007 [−0.082, +0.084] | 17/36 |
| C8 | All | CN–MCI | 0.282 | 0.287 | −0.005 [−0.038, +0.031] | 16/36 |
| C8 | All | CN–AD | 0.419 | 0.415 | +0.004 [−0.032, +0.040] | 22/36 |
| C8 | All | MCI–AD | 0.185 | 0.163 | +0.023 [−0.022, +0.070] | 19/36 |
| C8 | Exceptions | CN–MCI | 0.195 | 0.220 | −0.025 [−0.070, +0.025] | 18/36 |
| C8 | Exceptions | CN–AD | 0.272 | 0.319 | −0.047 [−0.100, +0.008] | 16/36 |
| C8 | Exceptions | MCI–AD | 0.103 | 0.127 | −0.024 [−0.079, +0.035] | 16/36 |

Mean |δ| over network-by-measure cells, the short-minus-long difference with its 95% subject-level bootstrap interval, and the number of cells in which short-range effects are larger. Short and long are the control quartiles of the MNI distance between region centres (≤ 46.7 / > 85.1 mm), nine networks × four measures (36 cells). C6 changes only the all-edge rows; its exception rows equal C2. The all-edge rows of C0 and C2 are the quartile rows of the length analysis (Supplementary Table S27: P0 and P2). n per condition as in Supplementary Table S22. Near the cut-off (an interval bound within 0.005 of zero): all edges at CN–AD in C0 (upper bound +0.002) and C5 (upper bound +0.001); exception edges at MCI–AD in C2 (upper bound −0.003) and C6 (upper bound −0.003); all edges at MCI–AD in C5 (upper bound +0.0003); exception edges at CN–MCI in C7 (upper bound −0.004). The exception-edge interval at MCI–AD in C2 (and in C6, which equals it) is also seed-fragile (Supplementary Table S34(d)).

**Supplementary Table S26.** Continuous length analysis, primary sample.

| **Region** | **Contrast** | **Measure** | **Cliff's δ, shortest bin** | **Cliff's δ, longest bin** | **Rank-based slope [95% CI]** | **p (permutation)** | **Mixed model: interaction (p)** | **Two-stage interaction [95% CI], p** |
|---|---|---|---|---|---|---|---|---|
| Whole brain | CN–MCI | MD | −0.269 | −0.268 | +0.002 [−0.025, +0.030] | 0.892 | −0.005 (0.851) | −0.005 [−0.056, +0.049], 0.845 |
| Whole brain | CN–MCI | AxD | −0.309 | −0.340 | +0.015 [−0.011, +0.041] | 0.282 | +0.019 (0.463) | +0.019 [−0.034, +0.072], 0.472 |
| Whole brain | CN–MCI | RD | −0.233 | −0.216 | −0.005 [−0.034, +0.023] | 0.699 | −0.015 (0.563) | −0.015 [−0.068, +0.038], 0.562 |
| Whole brain | CN–MCI | FA | +0.001 | +0.049 | +0.021 [−0.009, +0.052] | 0.138 | +0.023 (0.307) | +0.023 [−0.022, +0.067], 0.304 |
| Whole brain | CN–AD | MD | −0.485 | −0.431 | −0.018 [−0.045, +0.008] | 0.232 | −0.053 (0.105) | −0.053 [−0.127, +0.018], 0.110 |
| Whole brain | CN–AD | AxD | −0.519 | −0.481 | −0.010 [−0.035, +0.017] | 0.531 | −0.032 (0.345) | −0.032 [−0.102, +0.048], 0.347 |
| Whole brain | CN–AD | RD | −0.451 | −0.388 | −0.024 [−0.050, +0.002] | 0.122 | −0.060 (0.065) | −0.060 [−0.132, +0.016], 0.064 |
| Whole brain | CN–AD | FA | +0.118 | +0.216 | +0.038 [+0.003, +0.075] | 0.030 | +0.055 (0.040) | +0.055 [+0.001, +0.111], 0.039 |
| Whole brain | MCI–AD | MD | −0.265 | −0.205 | −0.022 [−0.056, +0.012] | 0.247 | −0.048 (0.229) | −0.048 [−0.129, +0.032], 0.246 |
| Whole brain | MCI–AD | AxD | −0.263 | −0.208 | −0.017 [−0.052, +0.017] | 0.400 | −0.051 (0.203) | −0.051 [−0.136, +0.032], 0.191 |
| Whole brain | MCI–AD | RD | −0.248 | −0.198 | −0.020 [−0.055, +0.013] | 0.310 | −0.044 (0.268) | −0.044 [−0.126, +0.037], 0.268 |
| Whole brain | MCI–AD | FA | +0.122 | +0.173 | +0.018 [−0.025, +0.059] | 0.398 | +0.032 (0.322) | +0.032 [−0.029, +0.091], 0.323 |
| Limbic | CN–MCI | MD | −0.356 | −0.274 | −0.037 [−0.065, −0.011] | 0.004 | −0.096 (< 0.001) | −0.096 [−0.154, −0.039], < 0.001 |
| Limbic | CN–MCI | AxD | −0.402 | −0.315 | −0.031 [−0.062, −0.001] | 0.048 | −0.085 (0.005) | −0.085 [−0.144, −0.020], 0.004 |
| Limbic | CN–MCI | RD | −0.311 | −0.239 | −0.036 [−0.063, −0.009] | 0.008 | −0.094 (< 0.001) | −0.094 [−0.152, −0.039], < 0.001 |
| Limbic | CN–MCI | FA | +0.098 | +0.100 | −0.008 [−0.036, +0.021] | 0.592 | −0.022 (0.373) | −0.022 [−0.073, +0.027], 0.379 |
| Limbic | CN–AD | MD | −0.531 | −0.436 | −0.041 [−0.070, −0.011] | 0.005 | −0.182 (< 0.001) | −0.182 [−0.271, −0.102], < 0.001 |
| Limbic | CN–AD | AxD | −0.543 | −0.457 | −0.028 [−0.063, +0.006] | 0.128 | −0.131 (< 0.001) | −0.131 [−0.226, −0.034], 0.001 |
| Limbic | CN–AD | RD | −0.509 | −0.414 | −0.045 [−0.076, −0.017] | 0.002 | −0.191 (< 0.001) | −0.191 [−0.281, −0.112], < 0.001 |
| Limbic | CN–AD | FA | +0.300 | +0.295 | −0.018 [−0.055, +0.019] | 0.282 | −0.067 (0.028) | −0.067 [−0.141, +0.002], 0.026 |
| Limbic | MCI–AD | MD | −0.252 | −0.211 | −0.017 [−0.056, +0.021] | 0.363 | −0.086 (0.058) | −0.086 [−0.180, +0.001], 0.068 |
| Limbic | MCI–AD | AxD | −0.241 | −0.203 | −0.011 [−0.056, +0.031] | 0.632 | −0.046 (0.346) | −0.046 [−0.148, +0.057], 0.336 |
| Limbic | MCI–AD | RD | −0.252 | −0.210 | −0.020 [−0.056, +0.014] | 0.279 | −0.098 (0.030) | −0.098 [−0.192, −0.006], 0.033 |
| Limbic | MCI–AD | FA | +0.206 | +0.209 | −0.007 [−0.050, +0.038] | 0.749 | −0.045 (0.255) | −0.045 [−0.122, +0.035], 0.278 |

Primary sample (ADNI-3; CN 316, MCI 176, AD 97; adjusted for age, sex and education), ten length bins (control deciles of the MNI distance). Bin columns: Cliff's δ (negative = higher in the later-stage group). Slope and interaction columns are signed so that negative = shorter edges more affected and positive = longer edges more affected; the rank-based slope is in δ per doubling of length, the interactions in control-SD units per doubling. The p values of the rank-based slope and the two-stage interaction are from 2,000 permutations of the group labels; the mixed model's p is its model-based (Wald) p. Intervals are from 2,000 subject-level bootstrap resamples. Every participant contributes all ten bins, so the mixed model returns the two-stage estimate and only its p differs. Significance is judged by the permutation p; in one cell the 95% interval and p lead to different conclusions (two-stage interaction: limbic CN–AD FA). Near the cut-off (permutation p between 0.04 and 0.06, or an interval bound within 0.005 of zero): rank-based slope: whole-brain CN–AD FA (lower bound +0.003), whole-brain CN–AD RD (upper bound +0.002) and limbic CN–MCI AxD (p 0.048; upper bound −0.001); two-stage interaction: whole-brain CN–AD FA (lower bound +0.001), limbic CN–AD FA (upper bound +0.002) and limbic MCI–AD MD (upper bound +0.001).

**Supplementary Table S27.**
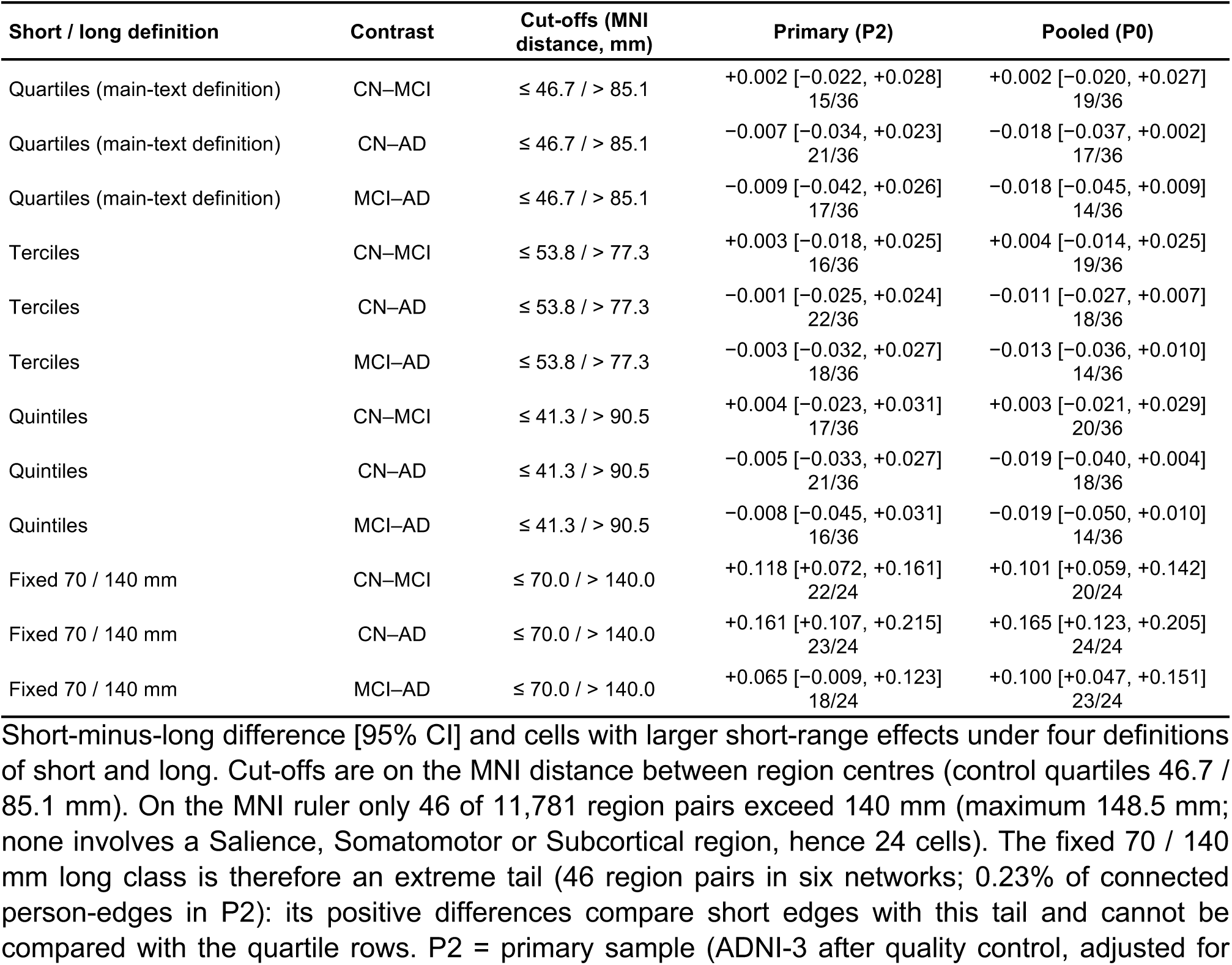
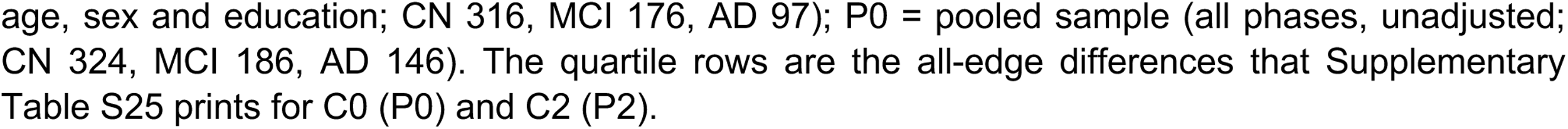
Alternative short/long boundaries.

| **Short / long definition** | **Contrast** | **Cut-offs (MNI distance, mm)** | **Primary (P2)** | **Pooled (P0)** |
|---|---|---|---|---|
| Quartiles (main-text definition) | CN–MCI | ≤ 46.7 / > 85.1 | +0.002 [−0.022, +0.028]<br>15/36 | +0.002 [−0.020, +0.027]<br>19/36 |
| Quartiles (main-text definition) | CN–AD | ≤ 46.7 / > 85.1 | −0.007 [−0.034, +0.023]<br>21/36 | −0.018 [−0.037, +0.002]<br>17/36 |
| Quartiles (main-text definition) | MCI–AD | ≤ 46.7 / > 85.1 | −0.009 [−0.042, +0.026]<br>17/36 | −0.018 [−0.045, +0.009]<br>14/36 |
| Terciles | CN–MCI | ≤ 53.8 / > 77.3 | +0.003 [−0.018, +0.025]<br>16/36 | +0.004 [−0.014, +0.025]<br>19/36 |
| Terciles | CN–AD | ≤ 53.8 / > 77.3 | −0.001 [−0.025, +0.024]<br>22/36 | −0.011 [−0.027, +0.007]<br>18/36 |
| Terciles | MCI–AD | ≤ 53.8 / > 77.3 | −0.003 [−0.032, +0.027]<br>18/36 | −0.013 [−0.036, +0.010]<br>14/36 |
| Quintiles | CN–MCI | ≤ 41.3 / > 90.5 | +0.004 [−0.023, +0.031]<br>17/36 | +0.003 [−0.021, +0.029]<br>20/36 |
| Quintiles | CN–AD | ≤ 41.3 / > 90.5 | −0.005 [−0.033, +0.027]<br>21/36 | −0.019 [−0.040, +0.004]<br>18/36 |
| Quintiles | MCI–AD | ≤ 41.3 / > 90.5 | −0.008 [−0.045, +0.031]<br>16/36 | −0.019 [−0.050, +0.010]<br>14/36 |
| Fixed 70 / 140 mm | CN–MCI | ≤ 70.0 / > 140.0 | +0.118 [+0.072, +0.161]<br>22/24 | +0.101 [+0.059, +0.142]<br>20/24 |
| Fixed 70 / 140 mm | CN–AD | ≤ 70.0 / > 140.0 | +0.161 [+0.107, +0.215]<br>23/24 | +0.165 [+0.123, +0.205]<br>24/24 |
| Fixed 70 / 140 mm | MCI–AD | ≤ 70.0 / > 140.0 | +0.065 [−0.009, +0.123]<br>18/24 | +0.100 [+0.047, +0.151]<br>23/24 |

Short-minus-long difference [95% CI] and cells with larger short-range effects under four definitions of short and long. Cut-offs are on the MNI distance between region centres (control quartiles 46.7 / 85.1 mm). On the MNI ruler only 46 of 11,781 region pairs exceed 140 mm (maximum 148.5 mm; none involves a Salience, Somatomotor or Subcortical region, hence 24 cells). The fixed 70 / 140 mm long class is therefore an extreme tail (46 region pairs in six networks; 0.23% of connected person-edges in P2): its positive differences compare short edges with this tail and cannot be compared with the quartile rows. P2 = primary sample (ADNI-3 after quality control, adjusted for age, sex and education; CN 316, MCI 176, AD 97); P0 = pooled sample (all phases, unadjusted; CN 324, MCI 186, AD 146). The quartile rows are the all-edge differences that Supplementary Table S25 prints for C0 (P0) and C2 (P2).

**Supplementary Table S28.** Exception-core null models: coverage under alternative definitions.

| **Condition** | **Core / adjustment** | **CN–MCI** | **CN–AD** | **MCI–AD** |
|---|---|---|---|---|
| P2 | Core recomputed in this sample (all participants, 3 SD), 193 edges | +0.079 (0.145) | +0.205 (0.003) | +0.133 (0.070) |
| P2 | Pooled-sample core (main-text definition, all participants), 193 edges | +0.059 (0.283) | +0.161 (0.019) | +0.102 (0.167) |
| P2 | Controls-only core, held-out CN (median of 500 splits; core ≈ 199 edges) | +0.099 [+0.038, +0.164]; p < 0.05 in 22% | +0.250 [+0.182, +0.319]; p < 0.05 in 99.8% | +0.158 [+0.131, +0.182]; p < 0.05 in 82% |
| P2 | Exceptions at 2.5 SD, core of all participants (254 edges) | +0.147 (0.006) | +0.299 (< 0.001) | +0.160 (0.028) |
| P2 | Exceptions at 3.5 SD, core of all participants (153 edges) | +0.142 (0.009) | +0.227 (< 0.001) | +0.096 (0.198) |
| P2 | Core recomputed in this sample (193 edges) + edge density + total weight | −0.036 (0.518) | −0.057 (0.397) | −0.020 (0.787) |
| P0 | Core recomputed in this sample (all participants, 3 SD), 193 edges | +0.084 (0.114) | +0.265 (< 0.001) | +0.186 (0.003) |
| P0 | Controls-only core, held-out CN (median of 500 splits; core ≈ 198 edges) | +0.150 [+0.093, +0.212]; p < 0.05 in 85% | +0.388 [+0.331, +0.448]; p < 0.05 in 100% | +0.256 [+0.227, +0.283]; p < 0.05 in 100% |
| P0 | Exceptions at 2.5 SD, core of all participants (253 edges) | +0.187 (< 0.001) | +0.422 (< 0.001) | +0.251 (< 0.001) |
| P0 | Exceptions at 3.5 SD, core of all participants (153 edges) | +0.150 (0.004) | +0.306 (< 0.001) | +0.179 (0.005) |
| P0 | Core recomputed in this sample (193 edges; the pooled-sample core) + edge density + total weight | −0.043 (0.424) | −0.075 (0.199) | −0.032 (0.612) |

Cliff's δ (p) for coverage; positive = lower coverage in the later group. P2 = primary sample (ADNI-3 after quality control, adjusted for age, sex and education; CN 316, MCI 176, AD 97); P0 = pooled sample (all phases, unadjusted; CN 324, MCI 186, AD 146). Controls-only rows: the core is defined in a random half of the CN (158 of 316 in P2, 162 of 324 in P0) and coverage compared between the other CN, MCI and AD; median and 2.5–97.5% range over 500 splits, and the share of splits with p < 0.05. Threshold rows use cores defined in all participants, as the first row of each sample does; a core defined in the CN alone and then tested on the same CN gives larger CN–MCI and CN–AD δ at every threshold (P2 at 3 SD: CN–MCI +0.132 against +0.079, CN–AD +0.289 against +0.205), because it is circular for those contrasts; the held-out controls-only rows avoid this. Rows ending '+ edge density + total weight': the coverage of the core recomputed in that sample (for P0, the pooled-sample core), adjusted for edge density and log total SIFT2 weight (in P2 in addition to age, sex and education).

**Supplementary Table S29.** Core stability and threshold dependence.

| **(a) Split-half stability of the core** |  |  |  |  |  |
| **Condition** | **Split** | **Dice of the two half-cores, median [95% range]** | **Correlation of edge exception frequencies** |  |  |
|---|---|---|---|---|---|
| P2 | whole sample | 0.97 [0.96, 0.98] | 0.998 |  |  |
| P2 | CN only | 0.96 [0.95, 0.97] | 0.995 |  |  |
| P0 | whole sample | 0.98 [0.97, 0.98] | 0.998 |  |  |
| P0 | CN only | 0.96 [0.95, 0.97] | 0.995 |  |  |
| **(b) Threshold dependence** |  |  |  |  |  |
| **Condition** | **Threshold (SD)** | **Core defined in** | **Exceptions per participant, all participants (median)** | **Core edges** | **Overlap with the 3-SD core of the same definition (Jaccard)** |
| P2 | 2.5 | all participants | 294 | 254 | 0.76 |
| P2 | 2.5 | CN only | 294 | 260 | 0.77 |
| P2 | 3.0 | all participants | 230 | 193 | 1.00 |
| P2 | 3.0 | CN only | 230 | 200 | 1.00 |
| P2 | 3.5 | all participants | 182 | 153 | 0.79 |
| P2 | 3.5 | CN only | 182 | 156 | 0.78 |
| P0 | 2.5 | all participants | 294 | 253 | 0.76 |
| P0 | 2.5 | CN only | 294 | 261 | 0.77 |
| P0 | 3.0 | all participants | 230 | 193 | 1.00 |
| P0 | 3.0 | CN only | 230 | 200 | 1.00 |
| P0 | 3.5 | all participants | 182 | 153 | 0.79 |
| P0 | 3.5 | CN only | 182 | 157 | 0.79 |

(a) Split-half Dice of the two half-cores and correlation of the edge exception frequencies, median and 2.5–97.5% range over 500 random splits of the whole sample (stratified by group) and of the CN alone. (b) Core size at 2.5, 3.0 and 3.5 SD, for cores defined in all participants or in the CN alone, and its overlap (Jaccard) with the 3-SD core defined in the same participants (all participants, or the CN alone); the median number of exceptions per participant is taken over all participants of the sample and does not depend on where the core is defined. P2 = primary sample (ADNI-3 after quality control, adjusted for age, sex and education; CN 316, MCI 176, AD 97); P0 = pooled sample (all phases, unadjusted; CN 324, MCI 186, AD 146).

**Supplementary Table S30.** Specificity of the core: matched non-core edges.

| **Condition** | **Contrast** | **Core edges: mean \|δ\| of strength** | **Matched ordinary edges: mean \|δ\| (null mean)** | **p (core more affected)** | **Core: mean signed δ** | **Null: mean signed δ [95% range]** |
|---|---|---|---|---|---|---|
| P2 | CN–MCI | 0.061 | 0.070 | 0.996 | +0.011 | +0.032 [+0.021, +0.043] |
| P2 | CN–AD | 0.115 | 0.144 | 1.000 | +0.006 | +0.052 [+0.028, +0.075] |
| P2 | MCI–AD | 0.084 | 0.096 | 0.996 | −0.004 | +0.022 [+0.007, +0.038] |
| P0 | CN–MCI | 0.068 | 0.086 | 1.000 | +0.016 | +0.044 [+0.030, +0.057] |
| P0 | CN–AD | 0.173 | 0.198 | 0.999 | +0.004 | +0.059 [+0.030, +0.092] |
| P0 | MCI–AD | 0.135 | 0.139 | 0.731 | −0.012 | +0.017 [−0.005, +0.040] |

Mean |δ| of edge strength (SIFT2 weight) over the core (P2: the 193-edge core recomputed in the primary sample; P0: the pooled-sample core (193 edges)) against 1,000 sets in which each core edge is replaced by one of its 20 nearest non-core edges in median log strength and median length (edges present in at least half of the participants); the matched edges remain weaker (core edges about 1.6 times stronger) and about 3 mm shorter. p (core more affected): share of matched sets whose mean |δ| is at least the core's. Signed δ: positive = lower strength in the later group. In every row the core's mean signed δ (−0.012 to +0.016) lies below the 95% range of the matched sets (null means +0.017 to +0.059; two-sided p ≤ 0.007): core edges barely differ in strength between groups, while matched ordinary edges are on average weaker in the later group. P2 = primary sample (ADNI-3 after quality control, adjusted for age, sex and education; CN 316, MCI 176, AD 97); P0 = pooled sample (all phases, unadjusted; CN 324, MCI 186, AD 146); in P2 strength is adjusted for age, sex and education.

**Supplementary Table S31.** Prediction of cognitive scores: all models.

| **Model** | **CDR-SB** | **ADAS-Cog 13** | **Memory (PHC)** | **Executive (PHC)** | **MMSE** | **FAQ** | **CDR ≥ 0.5 (AUC)** |
|---|---|---|---|---|---|---|---|
| Covariates (age, sex, education) | 0.042 [0.035, 0.047] | 0.101 [0.094, 0.109] | 0.170 [0.164, 0.175] | 0.056 [0.047, 0.061] | 0.069 [0.063, 0.074] | 0.036 [0.022, 0.044] | 0.650 [0.642, 0.656] |
| + whole brain (F1) | 0.205 [0.185, 0.225] | 0.254 [0.236, 0.266] | 0.260 [0.247, 0.271] | 0.132 [0.118, 0.142] | 0.171 [0.142, 0.185] | 0.179 [0.145, 0.198] | 0.751 [0.742, 0.757] |
| + short/long range (F2) | 0.241 [0.222, 0.264] | 0.303 [0.278, 0.323] | 0.301 [0.288, 0.319] | 0.145 [0.132, 0.158] | 0.201 [0.181, 0.224] | 0.214 [0.194, 0.239] | 0.758 [0.746, 0.764] |
| + exceptions (F3) | 0.253 [0.218, 0.275] | 0.325 [0.298, 0.349] | 0.320 [0.298, 0.340] | 0.166 [0.149, 0.184] | 0.241 [0.220, 0.261] | 0.238 [0.216, 0.268] | 0.758 [0.746, 0.768] |
| + architecture (F4) = covariates + connectome | 0.245 [0.205, 0.269] | 0.323 [0.291, 0.345] | 0.338 [0.320, 0.363] | 0.155 [0.141, 0.170] | 0.248 [0.222, 0.268] | 0.229 [0.204, 0.248] | 0.744 [0.735, 0.754] |
| Covariates + diagnosis | 0.647 [0.639, 0.653] | 0.659 [0.652, 0.662] | 0.627 [0.621, 0.630] | 0.352 [0.337, 0.361] | 0.540 [0.522, 0.549] | 0.682 [0.671, 0.689] | 0.952 [0.947, 0.957] |
| + whole brain (F1) | 0.654 [0.645, 0.662] | 0.663 [0.654, 0.670] | 0.623 [0.616, 0.628] | 0.355 [0.338, 0.366] | 0.539 [0.517, 0.555] | 0.687 [0.677, 0.694] | 0.955 [0.950, 0.960] |
| + short/long range (F2) | 0.655 [0.644, 0.666] | 0.666 [0.656, 0.674] | 0.626 [0.616, 0.633] | 0.358 [0.337, 0.371] | 0.539 [0.519, 0.556] | 0.681 [0.674, 0.691] | 0.952 [0.945, 0.958] |
| + exceptions (F3) | 0.653 [0.636, 0.665] | 0.661 [0.650, 0.670] | 0.622 [0.612, 0.632] | 0.358 [0.337, 0.375] | 0.536 [0.519, 0.553] | 0.674 [0.661, 0.685] | 0.953 [0.947, 0.959] |
| + architecture (F4) = diagnosis + connectome | 0.642 [0.626, 0.655] | 0.652 [0.641, 0.665] | 0.620 [0.610, 0.636] | 0.342 [0.322, 0.358] | 0.528 [0.511, 0.550] | 0.664 [0.649, 0.675] | 0.947 [0.942, 0.952] |
| Diagnosis + short/long range only | 0.657 [0.647, 0.667] | 0.667 [0.658, 0.675] | 0.627 [0.618, 0.634] | 0.360 [0.337, 0.374] | 0.542 [0.522, 0.558] | 0.680 [0.673, 0.690] | 0.952 [0.945, 0.958] |
| Diagnosis + exceptions only | 0.645 [0.631, 0.659] | 0.657 [0.648, 0.667] | 0.624 [0.616, 0.632] | 0.351 [0.325, 0.368] | 0.541 [0.525, 0.552] | 0.675 [0.665, 0.684] | 0.953 [0.949, 0.958] |
| Diagnosis + architecture only | 0.647 [0.641, 0.653] | 0.663 [0.656, 0.671] | 0.628 [0.615, 0.635] | 0.332 [0.318, 0.347] | 0.537 [0.520, 0.552] | 0.670 [0.659, 0.678] | 0.949 [0.943, 0.956] |

Mean out-of-sample R² (AUC for CDR ≥ 0.5) over 20 repeats of five-fold cross-validation with the 2.5–97.5% range over repeats, primary sample (ADNI-3; n 493–584 by score: CN 272–314, MCI 136–173, AD 83–97, as in Supplementary Table S32). Within each block the rows are cumulative (F1, F1–F2, F1–F3, F1–F4; Supplementary Table S1); the last three rows add one family to covariates + diagnosis. PHC scores are taken from the PHC row nearest the scan (198 of the 583 executive values of the primary sample fail the composite's precision flag); Supplementary Table S32 also gives the key comparison with the precision-flagged, non-screening PHC row.

**Supplementary Table S32.** Prediction of cognitive scores: comparisons.

| **Comparison** | **CDR-SB** | **ADAS-Cog 13** | **Memory (PHC)** | **Executive (PHC)** | **MMSE** | **FAQ** | **CDR ≥ 0.5 (AUC)** |
|---|---|---|---|---|---|---|---|
| Connectome over covariates | +0.203 [+0.125, +0.301]; p < 0.002 | +0.222 [+0.139, +0.322]; p < 0.002 | +0.168 [+0.117, +0.240]; p < 0.002 | +0.098 [+0.051, +0.159]; p < 0.002 | +0.179 [+0.114, +0.258]; p < 0.002 | +0.193 [+0.119, +0.289]; p < 0.002 | +0.094 [+0.056, +0.140]; p < 0.002 |
| Diagnosis over covariates | +0.605 [+0.547, +0.661] | +0.557 [+0.486, +0.617] | +0.457 [+0.394, +0.518] | +0.296 [+0.228, +0.356] | +0.471 [+0.391, +0.540] | +0.646 [+0.551, +0.720] | +0.302 [+0.260, +0.345] |
| Connectome over diagnosis (key) | −0.005 [−0.028, +0.030]; p < 0.002 | −0.006 [−0.032, +0.035]; p 0.008 | −0.007 [−0.025, +0.021]; p < 0.002 | −0.010 [−0.035, +0.031]; p 0.004 | −0.012 [−0.036, +0.028]; p 0.004 | −0.017 [−0.036, +0.016]; p 0.010 | −0.004 [−0.015, +0.005]; p 0.770 |
| Whole brain over diagnosis | +0.007 [−0.008, +0.025] | +0.005 [−0.010, +0.024] | −0.004 [−0.012, +0.007] | +0.003 [−0.013, +0.024] | −0.001 [−0.015, +0.017] | +0.005 [−0.007, +0.020] | +0.003 [−0.007, +0.013] |
| Short/long range over diagnosis | +0.010 [−0.011, +0.035] | +0.008 [−0.013, +0.035] | −0.0002 [−0.013, +0.017] | +0.008 [−0.014, +0.034] | +0.001 [−0.017, +0.026] | −0.001 [−0.017, +0.021] | +0.0002 [−0.009, +0.009] |
| Exceptions over diagnosis | −0.002 [−0.020, +0.024] | −0.002 [−0.024, +0.029] | −0.003 [−0.015, +0.018] | −0.001 [−0.021, +0.029] | +0.001 [−0.019, +0.031] | −0.007 [−0.022, +0.018] | +0.001 [−0.010, +0.012] |
| Architecture over diagnosis | −0.0005 [−0.016, +0.019] | +0.005 [−0.008, +0.023] | +0.001 [−0.010, +0.016] | −0.020 [−0.035, +0.003] | −0.003 [−0.015, +0.016] | −0.011 [−0.023, +0.005] | −0.003 [−0.013, +0.005] |
| Ladder without diagnosis: + short/long range after whole brain | +0.036 [+0.001, +0.068] | +0.049 [+0.015, +0.087] | +0.041 [+0.016, +0.068] | +0.013 [−0.004, +0.032] | +0.030 [−0.004, +0.063] | +0.035 [+0.00003, +0.069] | +0.007 [−0.002, +0.016] |
| Ladder without diagnosis: + exceptions after F1–F2 | +0.013 [−0.028, +0.058] | +0.022 [−0.018, +0.067] | +0.019 [−0.009, +0.051] | +0.021 [−0.002, +0.050] | +0.040 [+0.002, +0.075] | +0.023 [−0.015, +0.067] | −0.0001 [−0.015, +0.015] |
| Ladder without diagnosis: + architecture after F1–F3 | −0.009 [−0.022, +0.011] | −0.002 [−0.017, +0.017] | +0.018 [−0.002, +0.042] | −0.012 [−0.027, +0.006] | +0.007 [−0.011, +0.030] | −0.009 [−0.023, +0.011] | −0.014 [−0.022, −0.004] |
| Ladder with diagnosis: + short/long range after diagnosis + whole brain | +0.001 [−0.010, +0.015] | +0.002 [−0.009, +0.016] | +0.003 [−0.006, +0.013] | +0.003 [−0.009, +0.016] | +0.0002 [−0.011, +0.013] | −0.006 [−0.013, +0.005] | −0.003 [−0.008, +0.001] |
| Ladder with diagnosis: + exceptions after diagnosis + F1–F2 | −0.003 [−0.015, +0.015] | −0.005 [−0.022, +0.015] | −0.003 [−0.015, +0.012] | −0.0005 [−0.016, +0.020] | −0.003 [−0.019, +0.014] | −0.007 [−0.017, +0.010] | +0.001 [−0.009, +0.012] |
| Ladder with diagnosis: + architecture after diagnosis + F1–F3 | −0.010 [−0.016, −0.002] | −0.008 [−0.015, +0.002] | −0.002 [−0.011, +0.010] | −0.016 [−0.024, −0.003] | −0.007 [−0.016, +0.005] | −0.010 [−0.016, −0.002] | −0.006 [−0.011, −0.002] |

Gain in out-of-sample R² (AUC for CDR ≥ 0.5) [95% bootstrap CI], primary sample (ADNI-3; n per group, depending on the score: CN 272–314, MCI 136–173, AD 83–97); positive = the larger model predicts better. Value: mean paired gain over the 20 repeats; interval: participant bootstrap (2,000 resamples) of the gain of the repeat-averaged out-of-fold predictions, so it need not be centred on the value (in this table the two gains differ by at most 0.014). For the rows with a p value (Connectome over covariates; Connectome over diagnosis (key): all four connectome families added), p is a permutation p of the residualised connectome features (500 permutations, on the gain re-estimated with the first 5 repeats; p < 0.002 is the smallest value 500 permutations can give). The added features are regressed on the smaller model's predictors; their residuals are permuted (within diagnostic groups when diagnosis is in the model) and added back to the fitted values, and the score is not permuted (the Smith procedure in Winkler et al., 2014). This test is lenient: uninformative features lower out-of-sample R², so its null gain is negative (mean −0.049 to −0.003 over the 14 permuted comparisons in this table), and a small p shows only that the connectome carries information about the score. The bootstrap interval of the gain is the criterion for better prediction: the larger model predicts better when the interval lies above zero. In the row Connectome over diagnosis (key) every interval includes zero, although p < 0.05 for six of the seven scores (e.g. ADAS-Cog 13: −0.006, p 0.008): the connectome carries information about the scores, but adds little beyond the diagnosis made at the same visit, which draws on that visit's cognitive testing (a partly circular comparison); over covariates alone the connectome's gain lies above zero for every score. PHC scores are taken from the PHC row nearest the scan. With the precision-flagged, non-screening PHC row nearest the scan within 180 days instead, the gains of Connectome over diagnosis (key) are −0.007 [−0.026, +0.024] for Memory (PHC) (CN 287, MCI 145, AD 88) and −0.010 [−0.038, +0.037] for Executive (PHC) (CN 268, MCI 143, AD 81); each interval relates to zero as in this table. Ladder rows add one family at a time, without diagnosis in either model or with diagnosis in both.

**Supplementary Table S33.** Prediction of cognitive scores within each diagnosis.

| **Sample** | **Group** | **CDR-SB** | **ADAS-Cog 13** | **Memory (PHC)** | **Executive (PHC)** | **MMSE** | **FAQ** | **CDR ≥ 0.5 (AUC)** |
|---|---|---|---|---|---|---|---|---|
| ADNI-3 | CN | +0.010 [−0.032, +0.039]; p 0.046 | −0.081 [−0.122, −0.015]; p 0.439 | −0.044 [−0.090, +0.021]; p 0.188 | +0.029 [−0.013, +0.078]; p 0.008 | −0.046 [−0.079, +0.003]; p 0.561 | −0.012 [−0.044, +0.039]; p 0.325 | +0.052 [−0.066, +0.252]; p 0.168 |
| ADNI-3 | MCI | −0.008 [−0.040, +0.024]; p 0.535 | −0.130 [−0.245, −0.013]; p 0.559 | −0.023 [−0.114, +0.095]; p 0.136 | −0.059 [−0.106, −0.002]; p 0.609 | −0.063 [−0.165, +0.038]; p 0.970 | −0.006 [−0.017, +0.010]; p 0.635 | −0.105 [−0.354, −0.033]; p 0.780 |
| ADNI-3 | AD | +0.110 [−0.001, +0.237]; p < 0.002 | +0.085 [−0.014, +0.207]; p 0.004 | +0.040 [−0.002, +0.198]; p < 0.002 | −0.018 [−0.054, +0.028]; p 0.385 | +0.049 [−0.025, +0.171]; p 0.046 | +0.083 [−0.007, +0.180]; p < 0.002 |  |
| Pooled | CN | +0.011 [−0.029, +0.039]; p 0.026 | −0.072 [−0.112, −0.012]; p 0.319 | −0.035 [−0.080, +0.030]; p 0.120 | +0.034 [−0.007, +0.078]; p < 0.002 | −0.048 [−0.080, −0.001]; p 0.441 | −0.012 [−0.043, +0.031]; p 0.415 | +0.025 [−0.106, +0.224]; p 0.204 |
| Pooled | MCI | −0.022 [−0.067, +0.024]; p 0.717 | −0.105 [−0.185, −0.011]; p 0.872 | −0.017 [−0.100, +0.084]; p 0.028 | −0.066 [−0.120, −0.007]; p 0.531 | −0.077 [−0.181, +0.032]; p 0.936 | −0.008 [−0.021, +0.011]; p 0.713 | −0.024 [−0.269, +0.039]; p 0.621 |
| Pooled | AD | +0.112 [+0.018, +0.220]; p < 0.002 | +0.001 [−0.027, +0.162]; p < 0.002 | +0.061 [−0.009, +0.151]; p 0.004 | −0.037 [−0.064, +0.021]; p 0.962 | +0.073 [−0.001, +0.168]; p 0.006 | +0.015 [−0.050, +0.103]; p 0.042 |  |

Gain in out-of-sample R² (AUC for CDR ≥ 0.5) [95% bootstrap CI] from adding the connectome (feature families F1–F4) to age, sex and education within one diagnostic group, in the primary sample (ADNI-3) and in the pooled sample; positive = the connectome model predicts better. n per group, depending on the score: ADNI-3 CN 272–314, MCI 136–173, AD 83–97; Pooled CN 279–322, MCI 146–183, AD 129–145. Value, interval and p are estimated as in Supplementary Table S32 and can differ in small groups: for ADNI-3 AD, Memory (PHC) the mean gain is +0.040, the gain of the averaged predictions +0.092 and the 5-repeat gain +0.093 (p < 0.002). p: permutation p of the residualised connectome features, computed as in Supplementary Table S32 and lenient as there (its null gain is below zero in all 40 permuted comparisons here); the bootstrap interval of the gain is the criterion for better prediction. PHC scores as in Supplementary Table S31 (the PHC row nearest the scan). Empty cells: not estimable, because only one AD participant with a CDR score has CDR < 0.5.

**Supplementary Table S34.**
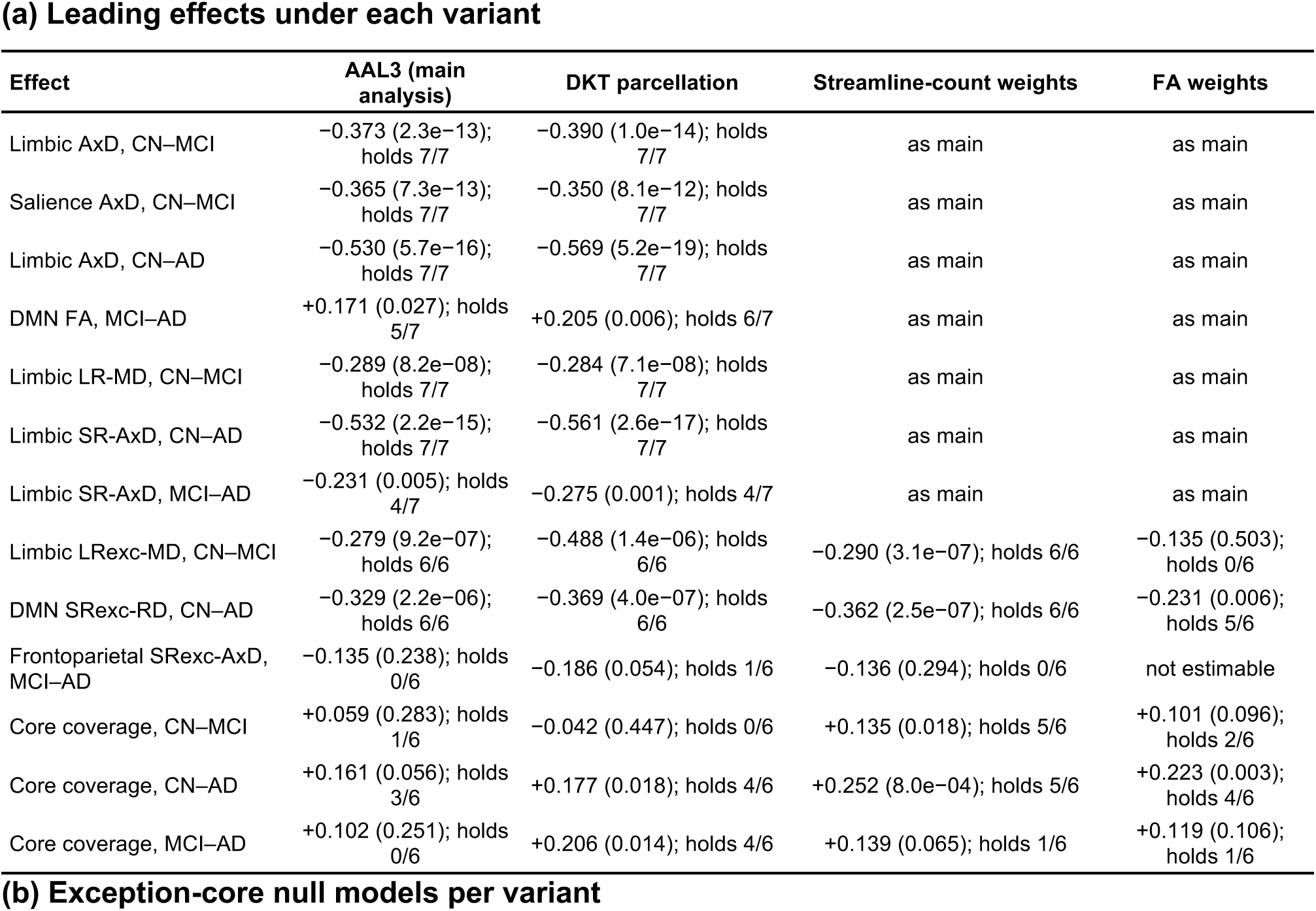
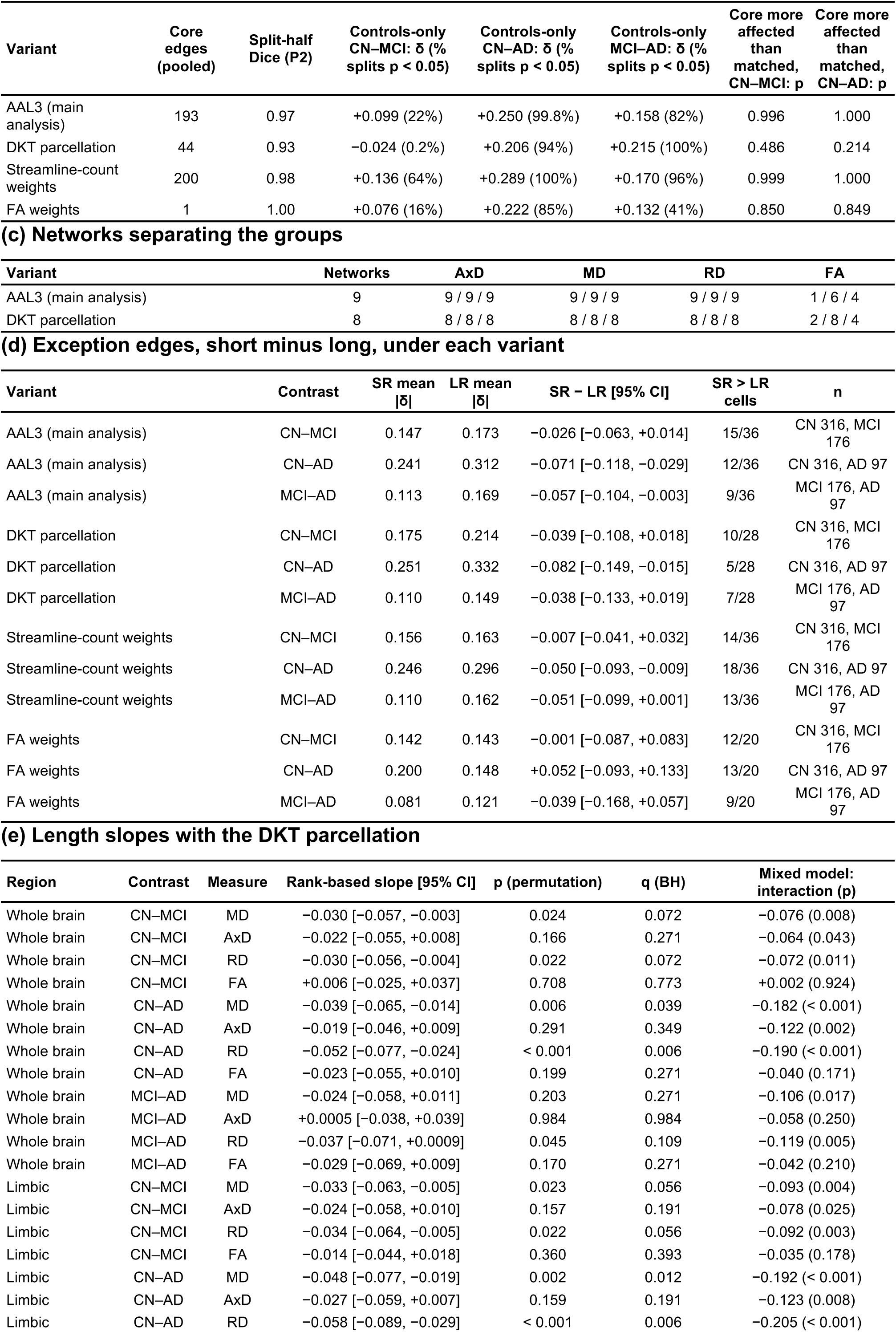
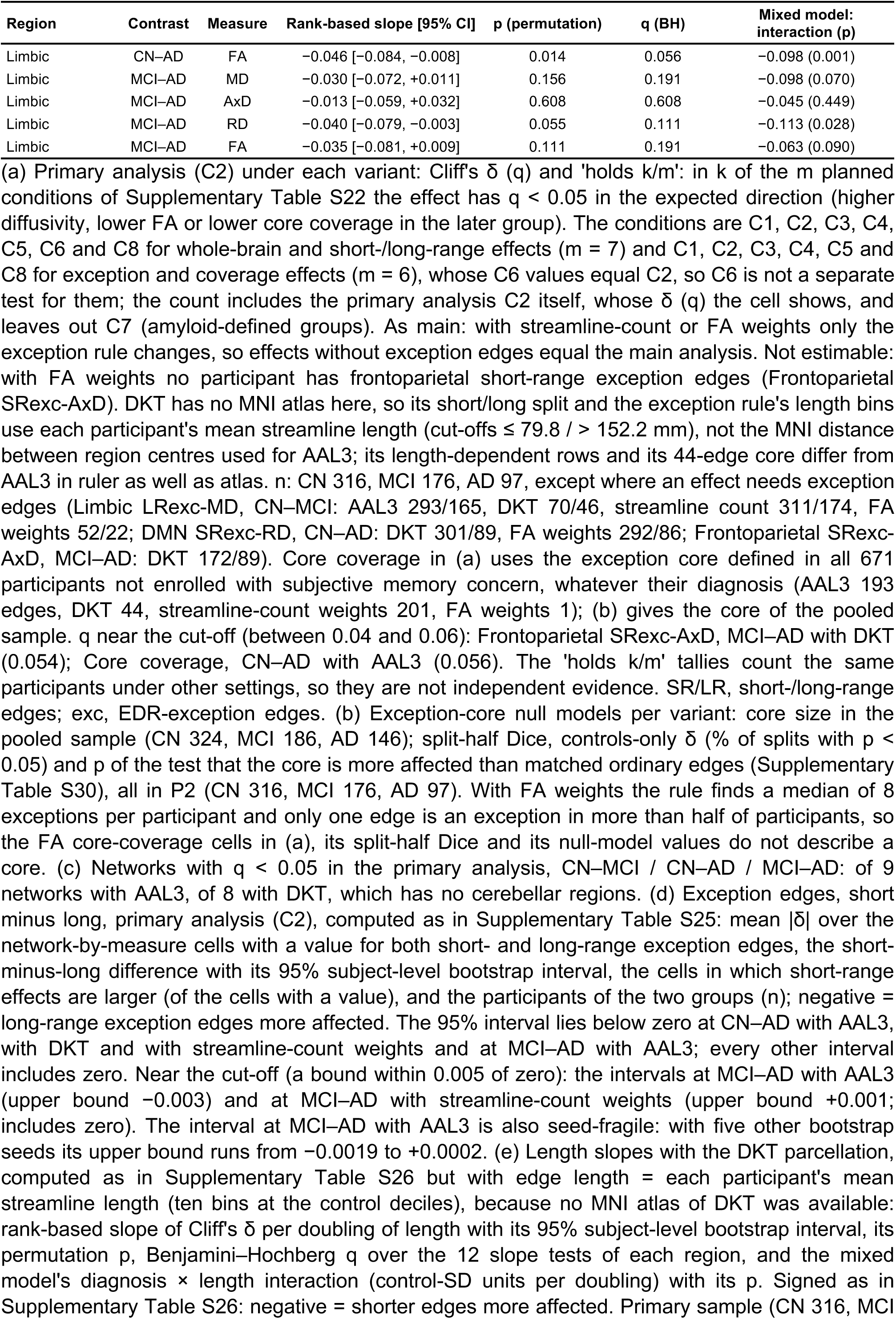
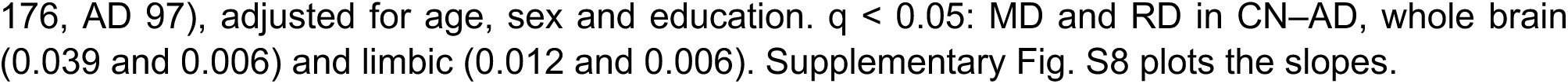
Robustness to parcellation and edge weight.

| **(a) Leading effects under each variant** |  |  |  |  |  |  |  |
| **Effect** | **AAL3 (main analysis)** | **DKT parcellation** | **Streamline-count weights** | **FA weights** |  |  |  |
|---|---|---|---|---|---|---|---|
| Limbic AxD, CN–MCI | −0.373 (2.3e−13); holds 7/7 | −0.390 (1.0e−14); holds 7/7 | as main | as main |  |  |  |
| Salience AxD, CN–MCI | −0.365 (7.3e−13); holds 7/7 | −0.350 (8.1e−12); holds 7/7 | as main | as main |  |  |  |
| Limbic AxD, CN–AD | −0.530 (5.7e−16); holds 7/7 | −0.569 (5.2e−19); holds 7/7 | as main | as main |  |  |  |
| DMN FA, MCI–AD | +0.171 (0.027); holds 5/7 | +0.205 (0.006); holds 6/7 | as main | as main |  |  |  |
| Limbic LR-MD, CN–MCI | −0.289 (8.2e−08); holds 7/7 | −0.284 (7.1e−08); holds 7/7 | as main | as main |  |  |  |
| Limbic SR-AxD, CN–AD | −0.532 (2.2e−15); holds 7/7 | −0.561 (2.6e−17); holds 7/7 | as main | as main |  |  |  |
| Limbic SR-AxD, MCI–AD | −0.231 (0.005); holds 4/7 | −0.275 (0.001); holds 4/7 | as main | as main |  |  |  |
| Limbic LRexc-MD, CN–MCI | −0.279 (9.2e−07); holds 6/6 | −0.488 (1.4e−06); holds 6/6 | −0.290 (3.1e−07); holds 6/6 | −0.135 (0.503); holds 0/6 |  |  |  |
| DMN SRexc-RD, CN–AD | −0.329 (2.2e−06); holds 6/6 | −0.369 (4.0e−07); holds 6/6 | −0.362 (2.5e−07); holds 6/6 | −0.231 (0.006); holds 5/6 |  |  |  |
| Frontoparietal SRexc-AxD, MCI–AD | −0.135 (0.238); holds 0/6 | −0.186 (0.054); holds 1/6 | −0.136 (0.294); holds 0/6 | not estimable |  |  |  |
| Core coverage, CN–MCI | +0.059 (0.283); holds 1/6 | −0.042 (0.447); holds 0/6 | +0.135 (0.018); holds 5/6 | +0.101 (0.096); holds 2/6 |  |  |  |
| Core coverage, CN–AD | +0.161 (0.056); holds 3/6 | +0.177 (0.018); holds 4/6 | +0.252 (8.0e−04); holds 5/6 | +0.223 (0.003); holds 4/6 |  |  |  |
| Core coverage, MCI–AD | +0.102 (0.251); holds 0/6 | +0.206 (0.014); holds 4/6 | +0.139 (0.065); holds 1/6 | +0.119 (0.106); holds 1/6 |  |  |  |
| **(b) Exception-core null models per variant** |  |  |  |  |  |  |  |
| **Variant** | **Core edges (pooled)** | **Split-half Dice (P2)** | **Controls-only CN–MCI: δ (% splits p < 0.05)** | **Controls-only CN–AD: δ (% splits p < 0.05)** | **Controls-only MCI–AD: δ (% splits p < 0.05)** | **Core more affected than matched, CN–MCI: p** | **Core more affected than matched, CN–AD: p** |
| AAL3 (main analysis) | 193 | 0.97 | +0.099 (22%) | +0.250 (99.8%) | +0.158 (82%) | 0.996 | 1.000 |
| DKT parcellation | 44 | 0.93 | −0.024 (0.2%) | +0.206 (94%) | +0.215 (100%) | 0.486 | 0.214 |
| Streamline-count weights | 200 | 0.98 | +0.136 (64%) | +0.289 (100%) | +0.170 (96%) | 0.999 | 1.000 |
| FA weights | 1 | 1.00 | +0.076 (16%) | +0.222 (85%) | +0.132 (41%) | 0.850 | 0.849 |
| **(c) Networks separating the groups** |  |  |  |  |  |  |  |
| **Variant** | **Networks** | **AxD** | **MD** | **RD** | **FA** |  |  |
| AAL3 (main analysis) | 9 | 9 / 9 / 9 | 9 / 9 / 9 | 9 / 9 / 9 | 1 / 6 / 4 |  |  |
| DKT parcellation | 8 | 8 / 8 / 8 | 8 / 8 / 8 | 8 / 8 / 8 | 2 / 8 / 4 |  |  |
| **(d) Exception edges, short minus long, under each variant** |  |  |  |  |  |  |  |
| **Variant** | **Contrast** | **SR mean \|δ\|** | **LR mean \|δ\|** | **SR − LR [95% CI]** | **SR > LR cells** | **n** |  |
| AAL3 (main analysis) | CN–MCI | 0.147 | 0.173 | −0.026 [−0.063, +0.014] | 15/36 | CN 316, MCI 176 |  |
| AAL3 (main analysis) | CN–AD | 0.241 | 0.312 | −0.071 [−0.118, −0.029] | 12/36 | CN 316, AD 97 |  |
| AAL3 (main analysis) | MCI–AD | 0.113 | 0.169 | −0.057 [−0.104, −0.003] | 9/36 | MCI 176, AD 97 |  |
| DKT parcellation | CN–MCI | 0.175 | 0.214 | −0.039 [−0.108, +0.018] | 10/28 | CN 316, MCI 176 |  |
| DKT parcellation | CN–AD | 0.251 | 0.332 | −0.082 [−0.149, −0.015] | 5/28 | CN 316, AD 97 |  |
| DKT parcellation | MCI–AD | 0.110 | 0.149 | −0.038 [−0.133, +0.019] | 7/28 | MCI 176, AD 97 |  |
| Streamline-count weights | CN–MCI | 0.156 | 0.163 | −0.007 [−0.041, +0.032] | 14/36 | CN 316, MCI 176 |  |
| Streamline-count weights | CN–AD | 0.246 | 0.296 | −0.050 [−0.093, −0.009] | 18/36 | CN 316, AD 97 |  |
| Streamline-count weights | MCI–AD | 0.110 | 0.162 | −0.051 [−0.099, +0.001] | 13/36 | MCI 176, AD 97 |  |
| FA weights | CN–MCI | 0.142 | 0.143 | −0.001 [−0.087, +0.083] | 12/20 | CN 316, MCI 176 |  |
| FA weights | CN–AD | 0.200 | 0.148 | +0.052 [−0.093, +0.133] | 13/20 | CN 316, AD 97 |  |
| FA weights | MCI–AD | 0.081 | 0.121 | −0.039 [−0.168, +0.057] | 9/20 | MCI 176, AD 97 |  |
| **(e) Length slopes with the DKT parcellation** |  |  |  |  |  |  |  |
| **Region** | **Contrast** | **Measure** | **Rank-based slope [95% CI]** | **p (permutation)** | **q (BH)** | **Mixed model: interaction (p)** |  |
| Whole brain | CN–MCI | MD | −0.030 [−0.057, −0.003] | 0.024 | 0.072 | −0.076 (0.008) |  |
| Whole brain | CN–MCI | AxD | −0.022 [−0.055, +0.008] | 0.166 | 0.271 | −0.064 (0.043) |  |
| Whole brain | CN–MCI | RD | −0.030 [−0.056, −0.004] | 0.022 | 0.072 | −0.072 (0.011) |  |
| Whole brain | CN–MCI | FA | +0.006 [−0.025, +0.037] | 0.708 | 0.773 | +0.002 (0.924) |  |
| Whole brain | CN–AD | MD | −0.039 [−0.065, −0.014] | 0.006 | 0.039 | −0.182 (< 0.001) |  |
| Whole brain | CN–AD | AxD | −0.019 [−0.046, +0.009] | 0.291 | 0.349 | −0.122 (0.002) |  |
| Whole brain | CN–AD | RD | −0.052 [−0.077, −0.024] | < 0.001 | 0.006 | −0.190 (< 0.001) |  |
| Whole brain | CN–AD | FA | −0.023 [−0.055, +0.010] | 0.199 | 0.271 | −0.040 (0.171) |  |
| Whole brain | MCI–AD | MD | −0.024 [−0.058, +0.011] | 0.203 | 0.271 | −0.106 (0.017) |  |
| Whole brain | MCI–AD | AxD | +0.0005 [−0.038, +0.039] | 0.984 | 0.984 | −0.058 (0.250) |  |
| Whole brain | MCI–AD | RD | −0.037 [−0.071, +0.0009] | 0.045 | 0.109 | −0.119 (0.005) |  |
| Whole brain | MCI–AD | FA | −0.029 [−0.069, +0.009] | 0.170 | 0.271 | −0.042 (0.210) |  |
| Limbic | CN–MCI | MD | −0.033 [−0.063, −0.005] | 0.023 | 0.056 | −0.093 (0.004) |  |
| Limbic | CN–MCI | AxD | −0.024 [−0.058, +0.010] | 0.157 | 0.191 | −0.078 (0.025) |  |
| Limbic | CN–MCI | RD | −0.034 [−0.064, −0.005] | 0.022 | 0.056 | −0.092 (0.003) |  |
| Limbic | CN–MCI | FA | −0.014 [−0.044, +0.018] | 0.360 | 0.393 | −0.035 (0.178) |  |
| Limbic | CN–AD | MD | −0.048 [−0.077, −0.019] | 0.002 | 0.012 | −0.192 (< 0.001) |  |
| Limbic | CN–AD | AxD | −0.027 [−0.059, +0.007] | 0.159 | 0.191 | −0.123 (0.008) |  |
| Limbic | CN–AD | RD | −0.058 [−0.089, −0.029] | < 0.001 | 0.006 | −0.205 (< 0.001) |  |
| **Region** | **Contrast** | **Measure** | **Rank-based slope [95% CI]** | **p (permutation)** | **q (BH)** | **Mixed model: interaction (p)** |  |
| Limbic | CN–AD | FA | −0.046 [−0.084, −0.008] | 0.014 | 0.056 | −0.098 (0.001) |  |
| Limbic | MCI–AD | MD | −0.030 [−0.072, +0.011] | 0.156 | 0.191 | −0.098 (0.070) |  |
| Limbic | MCI–AD | AxD | −0.013 [−0.059, +0.032] | 0.608 | 0.608 | −0.045 (0.449) |  |
| Limbic | MCI–AD | RD | −0.040 [−0.079, −0.003] | 0.055 | 0.111 | −0.113 (0.028) |  |
| Limbic | MCI–AD | FA | −0.035 [−0.081, +0.009] | 0.111 | 0.191 | −0.063 (0.090) |  |

(a) Primary analysis (C2) under each variant: Cliff's δ (q) and 'holds k/m': in k of the m planned conditions of Supplementary Table S22 the effect has q < 0.05 in the expected direction (higher diffusivity, lower FA or lower core coverage in the later group). The conditions are C1, C2, C3, C4, C5, C6 and C8 for whole-brain and short-/long-range effects (m = 7) and C1, C2, C3, C4, C5 and C8 for exception and coverage effects (m = 6), whose C6 values equal C2, so C6 is not a separate test for them; the count includes the primary analysis C2 itself, whose δ (q) the cell shows, and leaves out C7 (amyloid-defined groups). As main: with streamline-count or FA weights only the exception rule changes, so effects without exception edges equal the main analysis. Not estimable: with FA weights no participant has frontoparietal short-range exception edges (Frontoparietal SRexc-AxD). DKT has no MNI atlas here, so its short/long split and the exception rule's length bins use each participant's mean streamline length (cut-offs ≤ 79.8 / > 152.2 mm), not the MNI distance between region centres used for AAL3; its length-dependent rows and its 44-edge core differ from AAL3 in ruler as well as atlas. n: CN 316, MCI 176, AD 97, except where an effect needs exception edges (Limbic LRexc-MD, CN–MCI: AAL3 293/165, DKT 70/46, streamline count 311/174, FA weights 52/22; DMN SRexc-RD, CN–AD: DKT 301/89, FA weights 292/86; Frontoparietal SRexc-AxD, MCI–AD: DKT 172/89). Core coverage in (a) uses the exception core defined in all 671 participants not enrolled with subjective memory concern, whatever their diagnosis (AAL3 193 edges, DKT 44, streamline-count weights 201, FA weights 1); (b) gives the core of the pooled sample. q near the cut-off (between 0.04 and 0.06): Frontoparietal SRexc-AxD, MCI–AD with DKT (0.054); Core coverage, CN–AD with AAL3 (0.056). The 'holds k/m' tallies count the same participants under other settings, so they are not independent evidence. SR/LR, short-/long-range edges; exc, EDR-exception edges. (b) Exception-core null models per variant: core size in the pooled sample (CN 324, MCI 186, AD 146); split-half Dice, controls-only δ (% of splits with p < 0.05) and p of the test that the core is more affected than matched ordinary edges (Supplementary Table S30), all in P2 (CN 316, MCI 176, AD 97). With FA weights the rule finds a median of 8 exceptions per participant and only one edge is an exception in more than half of participants, so the FA core-coverage cells in (a), its split-half Dice and its null-model values do not describe a core. (c) Networks with q < 0.05 in the primary analysis, CN–MCI / CN–AD / MCI–AD: of 9 networks with AAL3, of 8 with DKT, which has no cerebellar regions. (d) Exception edges, short minus long, primary analysis (C2), computed as in Supplementary Table S25: mean |δ| over the network-by-measure cells with a value for both short- and long-range exception edges, the short-minus-long difference with its 95% subject-level bootstrap interval, the cells in which short-range effects are larger (of the cells with a value), and the participants of the two groups (n); negative = long-range exception edges more affected. The 95% interval lies below zero at CN–AD with AAL3, with DKT and with streamline-count weights and at MCI–AD with AAL3; every other interval includes zero. Near the cut-off (a bound within 0.005 of zero): the intervals at MCI–AD with AAL3 (upper bound −0.003) and at MCI–AD with streamline-count weights (upper bound +0.001; includes zero). The interval at MCI–AD with AAL3 is also seed-fragile: with five other bootstrap seeds its upper bound runs from −0.0019 to +0.0002. (e) Length slopes with the DKT parcellation, computed as in Supplementary Table S26 but with edge length = each participant's mean streamline length (ten bins at the control deciles), because no MNI atlas of DKT was available: rank-based slope of Cliff's δ per doubling of length with its 95% subject-level bootstrap interval, its permutation p, Benjamini–Hochberg q over the 12 slope tests of each region, and the mixed model's diagnosis × length interaction (control-SD units per doubling) with its p. Signed as in Supplementary Table S26: negative = shorter edges more affected. Primary sample (CN 316, MCI 176, AD 97), adjusted for age, sex and education. q < 0.05: MD and RD in CN–AD, whole brain (0.039 and 0.006) and limbic (0.012 and 0.006). Supplementary Fig. S8 plots the slopes.

**Supplementary Table S35.**
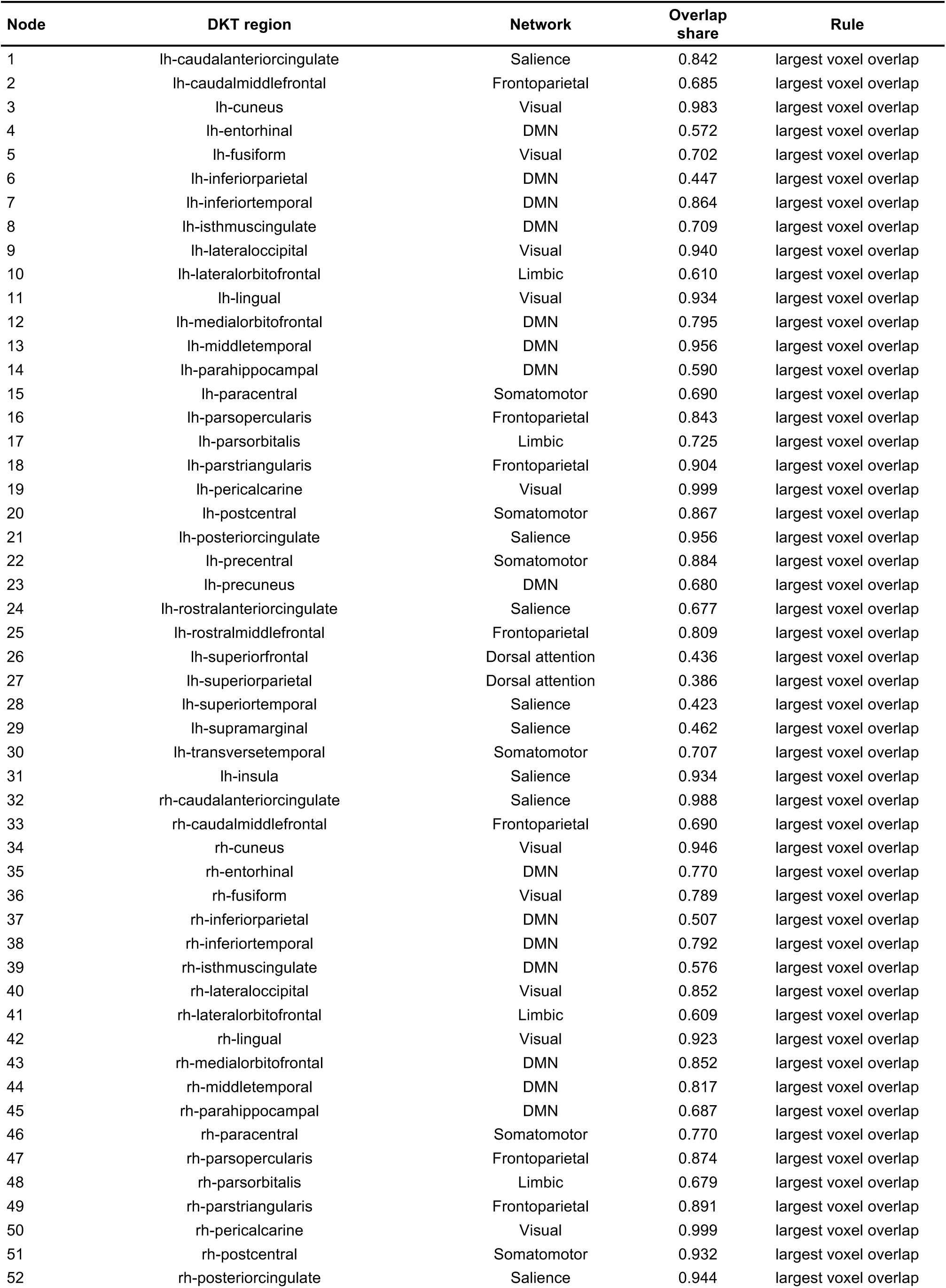
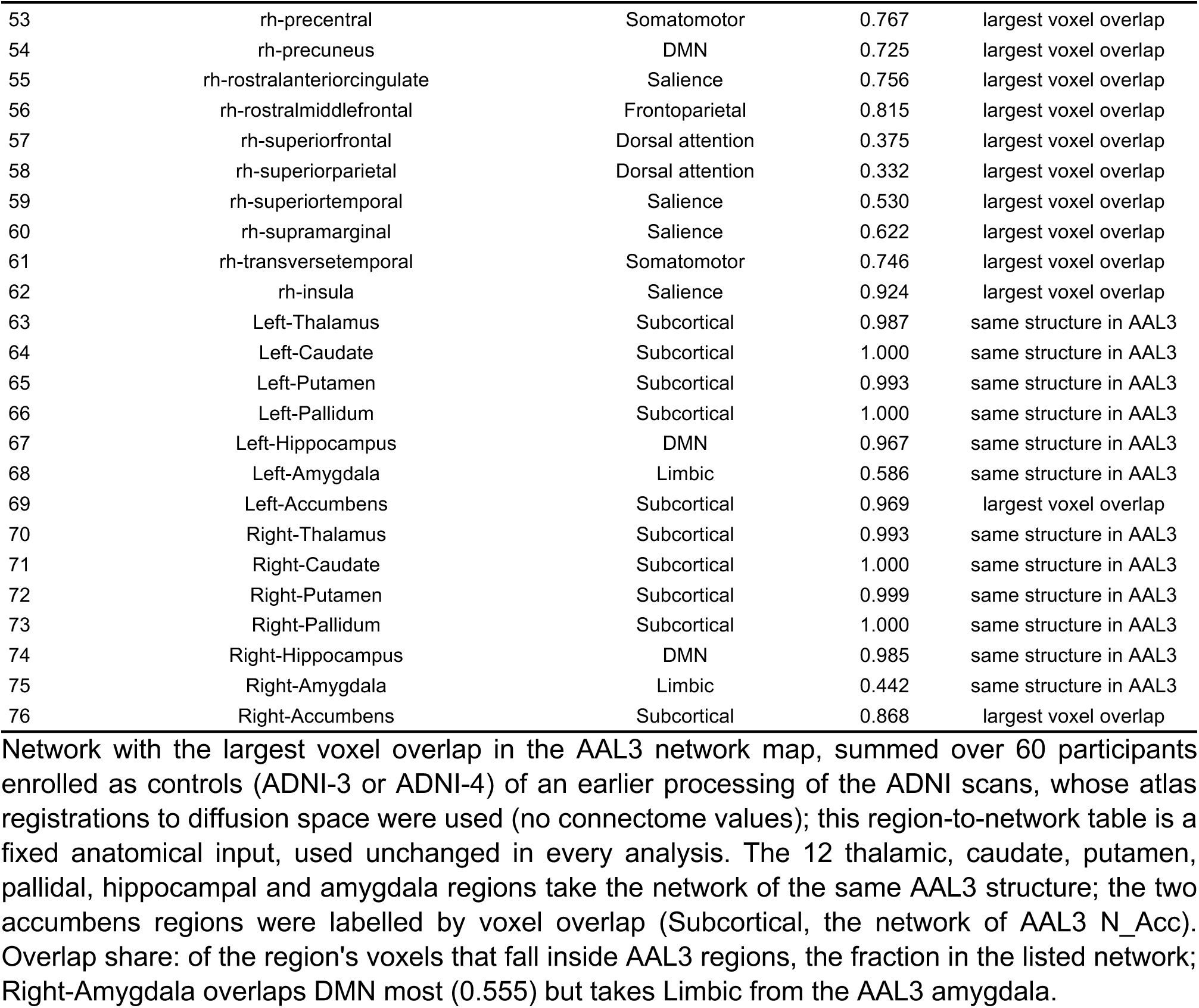
DKT regions and their functional networks.

| **Node** | **DKT region** | **Network** | **Overlap share** | **Rule** |
|---|---|---|---|---|
| 1 | lh-caudalanteriorcingulate | Salience | 0.842 | largest voxel overlap |
| 2 | lh-caudalmiddlefrontal | Frontoparietal | 0.685 | largest voxel overlap |
| 3 | lh-cuneus | Visual | 0.983 | largest voxel overlap |
| 4 | lh-entorhinal | DMN | 0.572 | largest voxel overlap |
| 5 | lh-fusiform | Visual | 0.702 | largest voxel overlap |
| 6 | lh-inferiorparietal | DMN | 0.447 | largest voxel overlap |
| 7 | lh-inferiortemporal | DMN | 0.864 | largest voxel overlap |
| 8 | lh-isthmuscingulate | DMN | 0.709 | largest voxel overlap |
| 9 | lh-lateraloccipital | Visual | 0.940 | largest voxel overlap |
| 10 | lh-lateralorbitofrontal | Limbic | 0.610 | largest voxel overlap |
| 11 | lh-lingual | Visual | 0.934 | largest voxel overlap |
| 12 | lh-medialorbitofrontal | DMN | 0.795 | largest voxel overlap |
| 13 | lh-middletemporal | DMN | 0.956 | largest voxel overlap |
| 14 | lh-parahippocampal | DMN | 0.590 | largest voxel overlap |
| 15 | lh-paracentral | Somatomotor | 0.690 | largest voxel overlap |
| 16 | lh-parsopercularis | Frontoparietal | 0.843 | largest voxel overlap |
| 17 | lh-parsorbitalis | Limbic | 0.725 | largest voxel overlap |
| 18 | lh-parstriangularis | Frontoparietal | 0.904 | largest voxel overlap |
| 19 | lh-pericalcarine | Visual | 0.999 | largest voxel overlap |
| 20 | lh-postcentral | Somatomotor | 0.867 | largest voxel overlap |
| 21 | lh-posteriorcingulate | Salience | 0.956 | largest voxel overlap |
| 22 | lh-precentral | Somatomotor | 0.884 | largest voxel overlap |
| 23 | lh-precuneus | DMN | 0.680 | largest voxel overlap |
| 24 | lh-rostralanteriorcingulate | Salience | 0.677 | largest voxel overlap |
| 25 | lh-rostralmiddlefrontal | Frontoparietal | 0.809 | largest voxel overlap |
| 26 | lh-superiorfrontal | Dorsal attention | 0.436 | largest voxel overlap |
| 27 | lh-superiorparietal | Dorsal attention | 0.386 | largest voxel overlap |
| 28 | lh-superiortemporal | Salience | 0.423 | largest voxel overlap |
| 29 | lh-supramarginal | Salience | 0.462 | largest voxel overlap |
| 30 | lh-transversetemporal | Somatomotor | 0.707 | largest voxel overlap |
| 31 | lh-insula | Salience | 0.934 | largest voxel overlap |
| 32 | rh-caudalanteriorcingulate | Salience | 0.988 | largest voxel overlap |
| 33 | rh-caudalmiddlefrontal | Frontoparietal | 0.690 | largest voxel overlap |
| 34 | rh-cuneus | Visual | 0.946 | largest voxel overlap |
| 35 | rh-entorhinal | DMN | 0.770 | largest voxel overlap |
| 36 | rh-fusiform | Visual | 0.789 | largest voxel overlap |
| 37 | rh-inferiorparietal | DMN | 0.507 | largest voxel overlap |
| 38 | rh-inferiortemporal | DMN | 0.792 | largest voxel overlap |
| 39 | rh-isthmuscingulate | DMN | 0.576 | largest voxel overlap |
| 40 | rh-lateraloccipital | Visual | 0.852 | largest voxel overlap |
| 41 | rh-lateralorbitofrontal | Limbic | 0.609 | largest voxel overlap |
| 42 | rh-lingual | Visual | 0.923 | largest voxel overlap |
| 43 | rh-medialorbitofrontal | DMN | 0.852 | largest voxel overlap |
| 44 | rh-middletemporal | DMN | 0.817 | largest voxel overlap |
| 45 | rh-parahippocampal | DMN | 0.687 | largest voxel overlap |
| 46 | rh-paracentral | Somatomotor | 0.770 | largest voxel overlap |
| 47 | rh-parsopercularis | Frontoparietal | 0.874 | largest voxel overlap |
| 48 | rh-parsorbitalis | Limbic | 0.679 | largest voxel overlap |
| 49 | rh-parstriangularis | Frontoparietal | 0.891 | largest voxel overlap |
| 50 | rh-pericalcarine | Visual | 0.999 | largest voxel overlap |
| 51 | rh-postcentral | Somatomotor | 0.932 | largest voxel overlap |
| 52 | rh-posteriorcingulate | Salience | 0.944 | largest voxel overlap |
| 53 | rh-precentral | Somatomotor | 0.767 | largest voxel overlap |
| 54 | rh-precuneus | DMN | 0.725 | largest voxel overlap |
| 55 | rh-rostralanteriorcingulate | Salience | 0.756 | largest voxel overlap |
| 56 | rh-rostralmiddlefrontal | Frontoparietal | 0.815 | largest voxel overlap |
| 57 | rh-superiorfrontal | Dorsal attention | 0.375 | largest voxel overlap |
| 58 | rh-superiorparietal | Dorsal attention | 0.332 | largest voxel overlap |
| 59 | rh-superiortemporal | Salience | 0.530 | largest voxel overlap |
| 60 | rh-supramarginal | Salience | 0.622 | largest voxel overlap |
| 61 | rh-transversetemporal | Somatomotor | 0.746 | largest voxel overlap |
| 62 | rh-insula | Salience | 0.924 | largest voxel overlap |
| 63 | Left-Thalamus | Subcortical | 0.987 | same structure in AAL3 |
| 64 | Left-Caudate | Subcortical | 1.000 | same structure in AAL3 |
| 65 | Left-Putamen | Subcortical | 0.993 | same structure in AAL3 |
| 66 | Left-Pallidum | Subcortical | 1.000 | same structure in AAL3 |
| 67 | Left-Hippocampus | DMN | 0.967 | same structure in AAL3 |
| 68 | Left-Amygdala | Limbic | 0.586 | same structure in AAL3 |
| 69 | Left-Accumbens | Subcortical | 0.969 | largest voxel overlap |
| 70 | Right-Thalamus | Subcortical | 0.993 | same structure in AAL3 |
| 71 | Right-Caudate | Subcortical | 1.000 | same structure in AAL3 |
| 72 | Right-Putamen | Subcortical | 0.999 | same structure in AAL3 |
| 73 | Right-Pallidum | Subcortical | 1.000 | same structure in AAL3 |
| 74 | Right-Hippocampus | DMN | 0.985 | same structure in AAL3 |
| 75 | Right-Amygdala | Limbic | 0.442 | same structure in AAL3 |
| 76 | Right-Accumbens | Subcortical | 0.868 | largest voxel overlap |

Network with the largest voxel overlap in the AAL3 network map, summed over 60 participants enrolled as controls (ADNI-3 or ADNI-4) of an earlier processing of the ADNI scans, whose atlas registrations to diffusion space were used (no connectome values); this region-to-network table is a fixed anatomical input, used unchanged in every analysis. The 12 thalamic, caudate, putamen, pallidal, hippocampal and amygdala regions take the network of the same AAL3 structure; the two accumbens regions were labelled by voxel overlap (Subcortical, the network of AAL3 N\_Acc). Overlap share: of the region's voxels that fall inside AAL3 regions, the fraction in the listed network; Right-Amygdala overlaps DMN most (0.555) but takes Limbic from the AAL3 amygdala.

**Supplementary Table S36.** Leading effects without the flagged sessions and with three million streamlines.

| **(a) Leading effects** |  |  |  |  |  |  |
| **Effect** | **Contrast** | **Main analysis (10 million)** | **Without flagged sessions** | **Three million streamlines** |  |  |
|---|---|---|---|---|---|---|
| Limbic AxD | CN–MCI * | −0.373 (2.3e−13) | −0.385 (1.6e−13) | −0.375 (1.7e−13) |  |  |
| Limbic AxD | CN–AD * | −0.530 (5.7e−16) | −0.503 (2.1e−13) | −0.537 (2.9e−16) |  |  |
| Limbic AxD | MCI–AD | −0.242 (0.001) | −0.198 (0.012) | −0.248 (9.2e−04) |  |  |
| Subcortical AxD | CN–MCI | −0.338 (7.2e−11) | −0.356 (1.3e−11) | −0.339 (6.0e−11) |  |  |
| Subcortical AxD | CN–AD | −0.552 (2.4e−20) | −0.533 (2.2e−17) | −0.551 (2.5e−20) |  |  |
| Subcortical AxD | MCI–AD | −0.266 (2.5e−04) | −0.217 (0.004) | −0.264 (2.8e−04) |  |  |
| Salience AxD | CN–MCI * | −0.365 (7.3e−13) | −0.373 (1.1e−12) | −0.366 (7.3e−13) |  |  |
| Salience AxD | CN–AD | −0.525 (5.5e−15) | −0.491 (1.9e−12) | −0.527 (4.9e−15) |  |  |
| Salience AxD | MCI–AD | −0.252 (1.0e−03) | −0.192 (0.017) | −0.252 (0.001) |  |  |
| Limbic MD | CN–MCI | −0.317 (7.9e−10) | −0.334 (1.7e−10) | −0.320 (5.9e−10) |  |  |
| Limbic MD | CN–AD | −0.498 (1.3e−14) | −0.471 (5.2e−12) | −0.504 (8.1e−15) |  |  |
| Limbic MD | MCI–AD | −0.240 (0.001) | −0.186 (0.017) | −0.245 (9.9e−04) |  |  |
| Limbic FA | CN–MCI | +0.115 (0.032) | +0.124 (0.032) | +0.115 (0.032) |  |  |
| Limbic FA | CN–AD | +0.325 (1.4e−06) | +0.283 (6.9e−05) | +0.319 (2.3e−06) |  |  |
| Limbic FA | MCI–AD | +0.215 (0.004) | +0.160 (0.032) | +0.212 (0.005) |  |  |
| DMN FA | CN–MCI | +0.078 (0.149) | +0.081 (0.139) | +0.079 (0.142) |  |  |
| DMN FA | CN–AD | +0.248 (3.6e−04) | +0.194 (0.010) | +0.241 (5.3e−04) |  |  |
| **Effect** | **Contrast** | **Main analysis (10 million)** | **Without flagged sessions** | **Three million streamlines** |  |  |
| DMN FA | MCI–AD * | +0.171 (0.027) | +0.113 (0.139) | +0.167 (0.031) |  |  |
| Limbic LR-MD | CN–MCI * | −0.289 (8.2e−08) | −0.301 (2.4e−08) | −0.284 (1.0e−07) |  |  |
| Limbic LR-MD | CN–AD | −0.455 (4.8e−12) | −0.429 (1.0e−09) | −0.466 (1.8e−12) |  |  |
| Limbic LR-MD | MCI–AD | −0.213 (0.007) | −0.160 (0.070) | −0.235 (0.008) |  |  |
| Limbic SR-AxD | CN–MCI | −0.396 (3.6e−14) | −0.407 (1.8e−14) | −0.397 (5.0e−14) |  |  |
| Limbic SR-AxD | CN–AD * | −0.532 (2.2e−15) | −0.516 (4.3e−13) | −0.528 (5.9e−15) |  |  |
| Limbic SR-AxD | MCI–AD * | −0.231 (0.005) | −0.196 (0.041) | −0.226 (0.007) |  |  |
| Limbic LRexc-MD | CN–MCI * | −0.279 (9.2e−07) | −0.286 (7.1e−07) | −0.205 (8.5e−04) |  |  |
| Limbic LRexc-MD | CN–AD | −0.523 (3.8e−14) | −0.502 (1.0e−11) | −0.527 (9.6e−13) |  |  |
| Limbic LRexc-MD | MCI–AD | −0.296 (6.2e−04) | −0.266 (0.005) | −0.359 (2.9e−05) |  |  |
| DMN SRexc-RD | CN–MCI | −0.202 (3.7e−04) | −0.214 (2.7e−04) | −0.233 (3.5e−05) |  |  |
| DMN SRexc-RD | CN–AD * | −0.329 (2.2e−06) | −0.293 (7.8e−05) | −0.336 (1.3e−06) |  |  |
| DMN SRexc-RD | MCI–AD | −0.150 (0.104) | −0.092 (0.425) | −0.142 (0.135) |  |  |
| Salience LRexc-AxD | CN–MCI | −0.271 (1.3e−06) | −0.283 (6.1e−07) | −0.261 (3.8e−06) |  |  |
| Salience LRexc-AxD | CN–AD | −0.518 (1.6e−14) | −0.513 (5.2e−13) | −0.484 (6.9e−12) |  |  |
| Salience LRexc-AxD | MCI–AD | −0.306 (2.8e−04) | −0.289 (0.002) | −0.278 (8.0e−04) |  |  |
| Frontoparietal SRexc-AxD | CN–MCI | −0.225 (6.9e−05) | −0.224 (1.0e−04) | −0.227 (5.2e−05) |  |  |
| Frontoparietal SRexc-AxD | CN–AD | −0.332 (4.6e−06) | −0.300 (8.4e−05) | −0.322 (8.3e−06) |  |  |
| Frontoparietal SRexc-AxD | MCI–AD * | −0.135 (0.238) | −0.094 (0.512) | −0.128 (0.217) |  |  |
| Core coverage | CN–MCI * | +0.059 (0.283) | +0.084 (0.185) | +0.150 (0.009) |  |  |
| Core coverage | CN–AD * | +0.161 (0.056) | +0.186 (0.026) | +0.203 (0.007) |  |  |
| Core coverage | MCI–AD * | +0.102 (0.251) | +0.101 (0.185) | +0.056 (0.449) |  |  |
| **(b) Exception edges, short minus long** |  |  |  |  |  |  |
| **Analysis** | **Contrast** | **SR mean \|δ\|** | **LR mean \|δ\|** | **SR − LR [95% CI]** | **SR > LR cells** | **n** |
| Main analysis (10 million) | CN–MCI | 0.147 | 0.173 | −0.026 [−0.063, +0.014] | 15/36 | CN 316, MCI 176 |
| Main analysis (10 million) | CN–AD | 0.241 | 0.312 | −0.071 [−0.118, −0.029] | 12/36 | CN 316, AD 97 |
| Main analysis (10 million) | MCI–AD | 0.113 | 0.169 | −0.057 [−0.104, −0.003] | 9/36 | MCI 176, AD 97 |
| Without flagged sessions | CN–MCI | 0.152 | 0.179 | −0.026 [−0.066, +0.014] | 16/36 | CN 305, MCI 171 |
| Without flagged sessions | CN–AD | 0.204 | 0.288 | −0.084 [−0.127, −0.038] | 10/36 | CN 305, AD 87 |
| Without flagged sessions | MCI–AD | 0.070 | 0.136 | −0.066 [−0.107, +0.006] | 7/36 | MCI 171, AD 87 |
| Three million streamlines | CN–MCI | 0.149 | 0.174 | −0.025 [−0.062, +0.013] | 18/36 | CN 316, MCI 176 |
| Three million streamlines | CN–AD | 0.231 | 0.307 | −0.077 [−0.124, −0.032] | 14/36 | CN 316, AD 97 |
| Three million streamlines | MCI–AD | 0.105 | 0.160 | −0.055 [−0.106, −0.001] | 12/36 | MCI 176, AD 97 |
| **(c) Exception-core null models with and without the flagged sessions** |  |  |  |  |  |  |
| **Quantity** | **Contrast** | **Main analysis (10 million)** | **Without flagged sessions** |  |  |  |
| Controls-only core: median δ (splits with p < 0.05) | CN–MCI | +0.099 (22%) | +0.127 (53%) |  |  |  |
| Controls-only core: median δ (splits with p < 0.05) | CN–AD | +0.250 (99.8%) | +0.267 (100%) |  |  |  |
| Controls-only core: median δ (splits with p < 0.05) | MCI–AD | +0.158 (82%) | +0.144 (34%) |  |  |  |
| Core recomputed in the primary sample against matched edges: mean \|δ\|; p (core more affected) | CN–MCI | 0.061 vs 0.070; 0.996 | 0.060 vs 0.070; 0.997 |  |  |  |
| Core recomputed in the primary sample against matched edges: mean \|δ\|; p (core more affected) | CN–AD | 0.115 vs 0.144; 1.000 | 0.110 vs 0.138; 1.000 |  |  |  |
| Core recomputed in the primary sample against matched edges: mean \|δ\|; p (core more affected) | MCI–AD | 0.084 vs 0.096; 0.996 | 0.080 vs 0.090; 0.988 |  |  |  |

(a) Cliff's δ (q), primary sample adjusted for age, sex and education; \* one of the 13 leading effects of Supplementary Table S23. Flagged sessions: whole-brain white-matter Dice below 0.65 or fewer than 30 diffusion directions (Supplementary Table S38). Across the 13 leading effects, δ changed by at most 0.058 without the flagged sessions (all 13 kept their sign). Three million: the first three million streamlines of each tractogram, refitted with SIFT2, in the same participants (the one session that quality control removes with ten million streamlines passes it with three million, but it has no diagnosis at its scan); across the 13 leading effects, δ changed by at most 0.091 (all 13 kept their sign; whole-brain and short-/long-range network values by at most 0.007). Exception core with three million streamlines, defined like the main core in all 671 participants not enrolled with subjective memory concern, whatever their diagnosis: 177 edges, 171 of them among the 193 edges of the main core (Dice 0.92). n (CN/MCI/AD): main 316/176/97; without flagged sessions 305/171/87; three million 316/176/97. Effects that need exception edges use the participants who have them (Limbic LRexc-MD: 293/165/94, 283/161/85 and 249/141/87). q near the cut-off (between 0.04 and 0.06): Core coverage, CN–AD in the main analysis (0.056; with three million streamlines 0.007, so its change of significance starts from a q near the cut-off) and Limbic SR-AxD, MCI–AD without the flagged sessions (0.041). SR/LR, short-/long-range edges; exc, EDR-exception edges. (b) Exception edges, short minus long, primary sample (C2) of each analysis, computed as in Supplementary Table S25: mean |δ| over the network-by-measure cells with a value for both short- and long-range exception edges, the short-minus-long difference with its 95% subject-level bootstrap interval, the cells in which short-range effects are larger (of the cells with a value), and the participants of the two groups (n); negative = long-range exception edges more affected. The 95% interval lies below zero at CN–AD in all three analyses and at MCI–AD in the main analysis; with three million streamlines the MCI–AD interval (−0.055 [−0.106, −0.001]) includes zero with most bootstrap seeds (with 19 of 20 other seeds; its upper bound runs from −0.0009 to +0.0047); every other interval includes zero. Near the cut-off (a bound within 0.005 of zero): the intervals at MCI–AD in the main analysis (upper bound −0.003) and at MCI–AD with three million streamlines (upper bound −0.001). The interval at MCI–AD in the main analysis is also seed-fragile: with five other bootstrap seeds its upper bound runs from −0.0019 to +0.0002. (c) Exception-core null models of the primary sample with and without the 32 flagged sessions, as in Supplementary Tables S28 and S30: the controls-only core (defined in a random half of the CN; median δ over 500 splits and the share of splits with p < 0.05; positive = lower coverage in the later group) and the core recomputed in the primary sample against strength- and length-matched ordinary edges (mean |δ| of edge strength over the core against the mean over 1,000 matched sets; p (core more affected) = the share of matched sets at least as affected as the core, so a value near 1 means less affected). Without the flagged sessions the cores and the matched sets are recomputed (core recomputed in the primary sample: 195 edges, against 193 with all sessions); n CN 305, MCI 171, AD 87 against CN 316, MCI 176, AD 97.

**Supplementary Table S37.** Networks separating the groups without the flagged sessions and with three million streamlines.

| **Measure** | **Main analysis** | **Without flagged sessions** | **Three million streamlines** |
|---|---|---|---|
| AxD | 9 / 9 / 9 | 9 / 9 / 9 | 9 / 9 / 9 |
| MD | 9 / 9 / 9 | 9 / 9 / 7 | 9 / 9 / 9 |
| RD | 9 / 9 / 9 | 9 / 9 / 6 | 9 / 9 / 9 |
| FA | 1 / 6 / 4 | 1 / 3 / 1 | 1 / 6 / 3 |

Networks (of 9) with q < 0.05, CN–MCI / CN–AD / MCI–AD, primary sample. n (CN/MCI/AD): main 316/176/97; without flagged sessions 305/171/87; three million 316/176/97 (Supplementary Table S36).

**Supplementary Table S38.** Sessions flagged at quality control.

| **Reason** | **CN** | **MCI** | **AD** | **not grouped (SMC)** |
|---|---|---|---|---|
| < 30 directions only | 4 | 1 | 3 | 1 |
| WM Dice < 0.65 only | 5 | 4 | 12 | 0 |
| Both | 2 | 0 | 0 | 0 |
| Total | 11 | 5 | 15 | 1 |

Counts by reason and group (diagnosis at the scan; no identifiers); the rows do not overlap. 32 sessions: 23 with WM Dice < 0.65 and 11 with < 30 directions (2 with both); 31 of them in a diagnostic group. Every analysis was repeated without these sessions.

**Supplementary Table S39.** Exception burden and strength by network, pooled sample.

| **Measure** | **Network** | **CN–MCI** | **CN–AD** | **MCI–AD** | **n (CN/MCI/AD)** |
|---|---|---|---|---|---|
| Long-range exception burden | Cerebellar | −0.077 (0.326) | −0.234 (2.7e−04) | −0.155 (0.045) | 324/186/146 |
| Long-range exception burden | DMN | +0.109 (0.168) | +0.152 (0.009) | +0.040 (0.596) | 324/186/146 |
| Long-range exception burden | Dorsal attention | +0.032 (0.607) | +0.262 (5.4e−05) | +0.229 (0.002) | 324/186/146 |
| Long-range exception burden | Frontoparietal | +0.092 (0.258) | +0.164 (0.009) | +0.073 (0.378) | 324/186/146 |
| Long-range exception burden | Limbic | −0.061 (0.344) | −0.157 (0.009) | −0.094 (0.314) | 324/186/146 |
| Long-range exception burden | Salience | +0.060 (0.344) | −0.218 (4.2e−04) | −0.260 (2.5e−04) | 324/186/146 |
| Long-range exception burden | Somatomotor | +0.019 (0.730) | −0.042 (0.541) | −0.061 (0.441) | 324/186/146 |
| Long-range exception burden | Subcortical | −0.198 (0.002) | −0.193 (0.002) | +0.008 (0.905) | 324/186/146 |
| Long-range exception burden | Visual | −0.071 (0.326) | +0.025 (0.682) | +0.088 (0.319) | 324/186/146 |
| Long-range exception strength | Cerebellar | −0.054 (0.379) | −0.197 (0.001) | −0.137 (0.063) | 299/171/138 |
| Long-range exception strength | DMN | +0.210 (3.7e−04) | +0.231 (8.9e−05) | +0.035 (0.588) | 324/186/146 |
| Long-range exception strength | Dorsal attention | +0.089 (0.164) | +0.347 (5.1e−09) | +0.257 (1.7e−04) | 324/186/146 |
| Long-range exception strength | Frontoparietal | +0.149 (0.024) | +0.326 (1.8e−08) | +0.170 (0.016) | 323/186/146 |
| Long-range exception strength | Limbic | −0.087 (0.164) | −0.210 (3.7e−04) | −0.134 (0.063) | 301/174/138 |
| Long-range exception strength | Salience | +0.115 (0.068) | +0.058 (0.329) | −0.045 (0.545) | 324/186/146 |
| Long-range exception strength | Somatomotor | +0.140 (0.025) | +0.223 (8.9e−05) | +0.064 (0.402) | 321/184/143 |
| Long-range exception strength | Subcortical | −0.007 (0.889) | +0.328 (1.8e−08) | +0.350 (1.2e−07) | 324/186/146 |
| Long-range exception strength | Visual | +0.058 (0.359) | +0.229 (1.8e−04) | +0.181 (0.015) | 324/186/146 |
| Short-range exception burden | Cerebellar | −0.060 (0.409) | −0.244 (1.5e−04) | −0.187 (0.008) | 324/186/146 |
| Short-range exception burden | DMN | +0.013 (0.896) | +0.134 (0.024) | +0.123 (0.096) | 324/186/146 |
| Short-range exception burden | Dorsal attention | −0.016 (0.896) | −0.031 (0.656) | −0.017 (0.891) | 324/186/146 |
| Short-range exception burden | Frontoparietal | +0.068 (0.363) | +0.158 (0.007) | +0.082 (0.250) | 324/186/146 |
| Short-range exception burden | Limbic | −0.083 (0.266) | −0.165 (0.007) | −0.083 (0.250) | 324/186/146 |
| Short-range exception burden | Salience | +0.188 (0.002) | +0.374 (2.2e−11) | +0.197 (0.008) | 324/186/146 |
| Short-range exception burden | Somatomotor | −0.007 (0.896) | −0.014 (0.807) | −0.005 (0.932) | 324/186/146 |
| Short-range exception burden | Subcortical | +0.202 (0.001) | +0.401 (1.0e−13) | +0.187 (0.008) | 324/186/146 |
| Short-range exception burden | Visual | −0.105 (0.141) | −0.284 (1.9e−06) | −0.189 (0.008) | 324/186/146 |
| Short-range exception strength | Cerebellar | −0.070 (0.392) | −0.319 (7.1e−07) | −0.241 (8.7e−04) | 277/148/117 |
| Short-range exception strength | DMN | −0.012 (0.821) | −0.370 (2.3e−10) | −0.362 (3.7e−08) | 324/186/146 |
| Short-range exception strength | Dorsal attention | −0.091 (0.249) | −0.365 (1.6e−10) | −0.297 (5.1e−06) | 324/186/146 |
| Short-range exception strength | Frontoparietal | +0.027 (0.689) | +0.051 (0.412) | +0.020 (0.825) | 324/186/146 |
| Short-range exception strength | Limbic | +0.134 (0.122) | +0.117 (0.056) | −0.030 (0.821) | 316/181/140 |
| Short-range exception strength | Salience | +0.035 (0.660) | +0.017 (0.767) | −0.014 (0.825) | 324/186/146 |
| Short-range exception strength | Somatomotor | −0.114 (0.146) | −0.431 (1.5e−13) | −0.331 (4.0e−07) | 324/186/146 |
| Short-range exception strength | Subcortical | +0.067 (0.392) | +0.347 (1.3e−07) | +0.267 (3.7e−04) | 286/146/111 |
| Short-range exception strength | Visual | −0.072 (0.392) | −0.308 (9.5e−08) | −0.229 (4.4e−04) | 324/186/146 |

Per-network EDR-exception burden (of the network's short- or long-range connected edges, counted at each of its nodes, the share that are exceptions) and strength (each node's summed SIFT2 weight of its short- or long-range exception edges, averaged over the network's nodes weighted by their number of such exceptions), pooled sample (all phases, unadjusted; CN 324, MCI 186, AD 146; strength only in participants with such exceptions, n per row). Cliff's δ (q; Brunner–Munzel test, Benjamini–Hochberg across networks within each measure and contrast); negative δ = higher in the later-stage group. q < 0.05 in 51 of 108 cells (6 at CN–MCI).

**Supplementary Table S40.** The edges of the exception core.

| **Nodes** | **Region i** | **Region j** | **Network i** | **Network j** | **Exception frequency** | **MNI distance (mm)** | **Class** |
|---|---|---|---|---|---|---|---|
| 1–2 | Precentral_L | Precentral_R | Somatomotor | Somatomotor | 0.736 | 80.1 | mid |
| 1–3 | Precentral_L | Frontal_Sup_2_L | Somatomotor | Dorsal attention | 0.996 | 49.0 | mid |
| 1–5 | Precentral_L | Frontal_Mid_2_L | Somatomotor | Frontoparietal | 1.000 | 44.6 | short |
| 1–6 | Precentral_L | Frontal_Mid_2_R | Somatomotor | Frontoparietal | 0.677 | 89.7 | long |
| 1–7 | Precentral_L | Frontal_Inf_Oper_L | Somatomotor | Frontoparietal | 0.832 | 38.1 | short |
| 1–9 | Precentral_L | Frontal_Inf_Tri_L | Somatomotor | Frontoparietal | 0.553 | 51.9 | mid |
| 1–15 | Precentral_L | Supp_Motor_Area_L | Somatomotor | Somatomotor | 0.684 | 36.4 | short |
| 1–59 | Precentral_L | Postcentral_L | Somatomotor | Somatomotor | 1.000 | 17.4 | short |
| 1–71 | Precentral_L | Paracentral_Lobule_L | Somatomotor | Somatomotor | 0.671 | 41.3 | short |
| 1–75 | Precentral_L | Putamen_L | Somatomotor | Subcortical | 0.943 | 51.5 | mid |
| 2–4 | Precentral_R | Frontal_Sup_2_R | Somatomotor | Dorsal attention | 1.000 | 48.5 | mid |
| 2–6 | Precentral_R | Frontal_Mid_2_R | Somatomotor | Frontoparietal | 1.000 | 47.6 | mid |
| 2–8 | Precentral_R | Frontal_Inf_Oper_R | Somatomotor | Frontoparietal | 0.970 | 39.4 | short |
| 2–14 | Precentral_R | Rolandic_Oper_R | Somatomotor | Somatomotor | 0.590 | 39.2 | short |
| 2–16 | Precentral_R | Supp_Motor_Area_R | Somatomotor | Somatomotor | 0.751 | 35.3 | short |
| 2–60 | Precentral_R | Postcentral_R | Somatomotor | Somatomotor | 1.000 | 17.2 | short |
| 2–76 | Precentral_R | Putamen_R | Somatomotor | Subcortical | 0.931 | 53.1 | mid |
| 3–5 | Frontal_Sup_2_L | Frontal_Mid_2_L | Dorsal attention | Frontoparietal | 0.999 | 16.5 | short |
| 3–9 | Frontal_Sup_2_L | Frontal_Inf_Tri_L | Dorsal attention | Frontoparietal | 0.694 | 35.0 | short |
| 3–15 | Frontal_Sup_2_L | Supp_Motor_Area_L | Dorsal attention | Somatomotor | 0.996 | 43.3 | short |
| 3–19 | Frontal_Sup_2_L | Frontal_Sup_Medial_L | Dorsal attention | DMN | 0.942 | 20.0 | short |
| 3–59 | Frontal_Sup_2_L | Postcentral_L | Dorsal attention | Somatomotor | 0.714 | 65.1 | mid |
| 3–61 | Frontal_Sup_2_L | Parietal_Sup_L | Dorsal attention | Dorsal attention | 0.899 | 99.4 | long |
| 3–69 | Frontal_Sup_2_L | Precuneus_L | Dorsal attention | DMN | 0.927 | 94.8 | long |
| 3–71 | Frontal_Sup_2_L | Paracentral_Lobule_L | Dorsal attention | Somatomotor | 0.911 | 72.0 | mid |
| 4–5 | Frontal_Sup_2_R | Frontal_Mid_2_L | Dorsal attention | Frontoparietal | 0.504 | 58.5 | mid |
| 4–6 | Frontal_Sup_2_R | Frontal_Mid_2_R | Dorsal attention | Frontoparietal | 1.000 | 18.1 | short |
| 4–16 | Frontal_Sup_2_R | Supp_Motor_Area_R | Dorsal attention | Somatomotor | 1.000 | 43.8 | short |
| 4–20 | Frontal_Sup_2_R | Frontal_Sup_Medial_R | Dorsal attention | DMN | 0.824 | 23.0 | short |
| 4–60 | Frontal_Sup_2_R | Postcentral_R | Dorsal attention | Somatomotor | 0.954 | 64.3 | mid |
| 4–62 | Frontal_Sup_2_R | Parietal_Sup_R | Dorsal attention | Dorsal attention | 0.942 | 96.6 | long |
| 4–70 | Frontal_Sup_2_R | Precuneus_R | Dorsal attention | DMN | 0.878 | 91.6 | long |
| 4–72 | Frontal_Sup_2_R | Paracentral_Lobule_R | Dorsal attention | Somatomotor | 0.604 | 74.0 | mid |
| 4–76 | Frontal_Sup_2_R | Putamen_R | Dorsal attention | Subcortical | 0.513 | 46.9 | mid |
| 5–6 | Frontal_Mid_2_L | Frontal_Mid_2_R | Frontoparietal | Frontoparietal | 0.882 | 74.3 | mid |
| 5–9 | Frontal_Mid_2_L | Frontal_Inf_Tri_L | Frontoparietal | Frontoparietal | 0.885 | 20.6 | short |
| 5–10 | Frontal_Mid_2_L | Frontal_Inf_Tri_R | Frontoparietal | Frontoparietal | 0.630 | 87.4 | long |
| 5–19 | Frontal_Mid_2_L | Frontal_Sup_Medial_L | Frontoparietal | DMN | 0.835 | 33.9 | short |
| 5–53 | Frontal_Mid_2_L | Occipital_Mid_L | Frontoparietal | Visual | 0.638 | 115.9 | long |
| 5–59 | Frontal_Mid_2_L | Postcentral_L | Frontoparietal | Somatomotor | 0.641 | 59.8 | mid |
| 5–61 | Frontal_Mid_2_L | Parietal_Sup_L | Frontoparietal | Dorsal attention | 0.800 | 98.4 | long |
| 5–63 | Frontal_Mid_2_L | Parietal_Inf_L | Frontoparietal | Frontoparietal | 0.748 | 81.7 | mid |
| 5–69 | Frontal_Mid_2_L | Precuneus_L | Frontoparietal | DMN | 0.636 | 95.9 | long |
| 6–9 | Frontal_Mid_2_R | Frontal_Inf_Tri_L | Frontoparietal | Frontoparietal | 0.800 | 86.4 | long |
| 6–10 | Frontal_Mid_2_R | Frontal_Inf_Tri_R | Frontoparietal | Frontoparietal | 0.541 | 20.4 | short |
| 6–16 | Frontal_Mid_2_R | Supp_Motor_Area_R | Frontoparietal | Somatomotor | 0.583 | 55.3 | mid |
| 6–20 | Frontal_Mid_2_R | Frontal_Sup_Medial_R | Frontoparietal | DMN | 0.815 | 34.3 | short |
| 6–54 | Frontal_Mid_2_R | Occipital_Mid_R | Frontoparietal | Visual | 0.613 | 114.4 | long |
| 6–60 | Frontal_Mid_2_R | Postcentral_R | Frontoparietal | Somatomotor | 0.973 | 63.6 | mid |
| 6–62 | Frontal_Mid_2_R | Parietal_Sup_R | Frontoparietal | Dorsal attention | 0.939 | 99.3 | long |
| 6–64 | Frontal_Mid_2_R | Parietal_Inf_R | Frontoparietal | Frontoparietal | 0.551 | 83.0 | mid |
| 6–68 | Frontal_Mid_2_R | Angular_R | Frontoparietal | DMN | 0.839 | 94.7 | long |
| 6–70 | Frontal_Mid_2_R | Precuneus_R | Frontoparietal | DMN | 0.638 | 95.7 | long |
| 6–76 | Frontal_Mid_2_R | Putamen_R | Frontoparietal | Subcortical | 0.575 | 42.1 | short |
| 8–16 | Frontal_Inf_Oper_R | Supp_Motor_Area_R | Frontoparietal | Somatomotor | 0.507 | 59.8 | mid |
| 9–10 | Frontal_Inf_Tri_L | Frontal_Inf_Tri_R | Frontoparietal | Frontoparietal | 0.589 | 96.0 | long |
| 9–15 | Frontal_Inf_Tri_L | Supp_Motor_Area_L | Frontoparietal | Somatomotor | 0.532 | 67.1 | mid |
| 10–16 | Frontal_Inf_Tri_R | Supp_Motor_Area_R | Frontoparietal | Somatomotor | 0.693 | 70.2 | mid |
| 13–59 | Rolandic_Oper_L | Postcentral_L | Somatomotor | Somatomotor | 0.987 | 37.8 | short |
| 14–60 | Rolandic_Oper_R | Postcentral_R | Somatomotor | Somatomotor | 0.945 | 44.0 | short |
| 14–66 | Rolandic_Oper_R | SupraMarginal_R | Somatomotor | Salience | 0.969 | 32.5 | short |
| 15–19 | Supp_Motor_Area_L | Frontal_Sup_Medial_L | Somatomotor | DMN | 0.896 | 53.8 | mid |
| 15–33 | Supp_Motor_Area_L | Insula_L | Somatomotor | Salience | 0.702 | 65.1 | mid |
| 15–35 | Supp_Motor_Area_L | Cingulate_Mid_L | Somatomotor | Salience | 0.897 | 27.9 | short |
| 15–71 | Supp_Motor_Area_L | Paracentral_Lobule_L | Somatomotor | Somatomotor | 0.978 | 31.5 | short |
| 15–75 | Supp_Motor_Area_L | Putamen_L | Somatomotor | Subcortical | 0.991 | 61.8 | mid |
| 16–20 | Supp_Motor_Area_R | Frontal_Sup_Medial_R | Somatomotor | DMN | 0.999 | 59.7 | mid |
| 16–36 | Supp_Motor_Area_R | Cingulate_Mid_R | Somatomotor | Salience | 0.598 | 23.9 | short |
| 16–72 | Supp_Motor_Area_R | Paracentral_Lobule_R | Somatomotor | Somatomotor | 0.979 | 32.5 | short |
| 16–76 | Supp_Motor_Area_R | Putamen_R | Somatomotor | Subcortical | 0.991 | 62.5 | mid |
| 16–78 | Supp_Motor_Area_R | Pallidum_R | Somatomotor | Subcortical | 0.648 | 62.9 | mid |
| 16–104 | Supp_Motor_Area_R | Cerebellum_8_R | Somatomotor | Cerebellar | 0.613 | 126.1 | long |
| 19–35 | Frontal_Sup_Medial_L | Cingulate_Mid_L | DMN | Salience | 0.982 | 64.9 | mid |
| 19–69 | Frontal_Sup_Medial_L | Precuneus_L | DMN | DMN | 0.869 | 106.6 | long |
| 19–75 | Frontal_Sup_Medial_L | Putamen_L | DMN | Subcortical | 0.785 | 56.9 | mid |
| 20–22 | Frontal_Sup_Medial_R | Frontal_Med_Orb_R | DMN | DMN | 0.507 | 37.5 | short |
| 20–36 | Frontal_Sup_Medial_R | Cingulate_Mid_R | DMN | Salience | 0.996 | 60.5 | mid |
| 20–70 | Frontal_Sup_Medial_R | Precuneus_R | DMN | DMN | 0.775 | 107.7 | long |
| 20–76 | Frontal_Sup_Medial_R | Putamen_R | DMN | Subcortical | 0.702 | 56.8 | mid |
| 33–53 | Insula_L | Occipital_Mid_L | Salience | Visual | 0.501 | 88.4 | long |
| 33–59 | Insula_L | Postcentral_L | Salience | Somatomotor | 0.610 | 54.4 | mid |
| 33–61 | Insula_L | Parietal_Sup_L | Salience | Dorsal attention | 0.917 | 87.2 | long |
| 33–69 | Insula_L | Precuneus_L | Salience | DMN | 0.887 | 81.8 | mid |
| 33–71 | Insula_L | Paracentral_Lobule_L | Salience | Somatomotor | 0.583 | 78.8 | mid |
| 34–60 | Insula_R | Postcentral_R | Salience | Somatomotor | 0.662 | 59.7 | mid |
| 34–62 | Insula_R | Parietal_Sup_R | Salience | Dorsal attention | 0.884 | 89.7 | long |
| 34–70 | Insula_R | Precuneus_R | Salience | DMN | 0.671 | 80.3 | mid |
| 35–69 | Cingulate_Mid_L | Precuneus_L | Salience | DMN | 0.996 | 41.8 | short |
| 36–70 | Cingulate_Mid_R | Precuneus_R | Salience | DMN | 0.999 | 47.3 | mid |
| 36–152 | Cingulate_Mid_R | ACC_sup_R | Salience | Salience | 0.699 | 41.5 | short |
| 37–69 | Cingulate_Post_L | Precuneus_L | DMN | DMN | 0.772 | 26.9 | short |
| 38–70 | Cingulate_Post_R | Precuneus_R | DMN | DMN | 0.559 | 26.2 | short |
| 39–69 | Hippocampus_L | Precuneus_L | DMN | DMN | 0.817 | 70.2 | mid |
| 40–70 | Hippocampus_R | Precuneus_R | DMN | DMN | 0.665 | 67.8 | mid |
| 41–69 | ParaHippocampal_L | Precuneus_L | DMN | DMN | 1.000 | 80.6 | mid |
| 42–46 | ParaHippocampal_R | Calcarine_R | DMN | Visual | 0.748 | 66.0 | mid |
| 42–50 | ParaHippocampal_R | Lingual_R | DMN | Visual | 0.632 | 55.2 | mid |
| 42–70 | ParaHippocampal_R | Precuneus_R | DMN | DMN | 0.999 | 77.7 | mid |
| 45–47 | Calcarine_L | Cuneus_L | Visual | Visual | 0.900 | 20.9 | short |
| 45–49 | Calcarine_L | Lingual_L | Visual | Visual | 0.936 | 17.3 | short |
| 45–53 | Calcarine_L | Occipital_Mid_L | Visual | Visual | 0.793 | 27.1 | short |
| 45–89 | Calcarine_L | Temporal_Inf_L | Visual | DMN | 0.696 | 72.4 | mid |
| 46–48 | Calcarine_R | Cuneus_R | Visual | Visual | 0.990 | 20.0 | short |
| 46–50 | Calcarine_R | Lingual_R | Visual | Visual | 0.987 | 14.7 | short |
| 46–70 | Calcarine_R | Precuneus_R | Visual | DMN | 0.851 | 38.8 | short |
| 47–69 | Cuneus_L | Precuneus_L | Visual | DMN | 0.873 | 31.8 | short |
| 48–50 | Cuneus_R | Lingual_R | Visual | Visual | 0.525 | 34.5 | short |
| 48–90 | Cuneus_R | Temporal_Inf_R | Visual | DMN | 0.872 | 80.8 | mid |
| 49–53 | Lingual_L | Occipital_Mid_L | Visual | Visual | 0.647 | 30.4 | short |
| 49–57 | Lingual_L | Fusiform_L | Visual | Visual | 0.990 | 35.7 | short |
| 50–56 | Lingual_R | Occipital_Inf_R | Visual | Visual | 0.545 | 26.8 | short |
| 50–58 | Lingual_R | Fusiform_R | Visual | Visual | 0.993 | 36.8 | short |
| 51–53 | Occipital_Sup_L | Occipital_Mid_L | Visual | Visual | 0.915 | 20.3 | short |
| 51–75 | Occipital_Sup_L | Putamen_L | Visual | Subcortical | 0.806 | 92.1 | long |
| 51–85 | Occipital_Sup_L | Temporal_Mid_L | Visual | DMN | 0.933 | 70.8 | mid |
| 51–89 | Occipital_Sup_L | Temporal_Inf_L | Visual | DMN | 0.827 | 83.2 | mid |
| 52–58 | Occipital_Sup_R | Fusiform_R | Visual | Visual | 0.526 | 66.6 | mid |
| 52–76 | Occipital_Sup_R | Putamen_R | Visual | Subcortical | 0.817 | 90.4 | long |
| 52–86 | Occipital_Sup_R | Temporal_Mid_R | Visual | DMN | 0.969 | 63.5 | mid |
| 52–90 | Occipital_Sup_R | Temporal_Inf_R | Visual | DMN | 0.975 | 78.6 | mid |
| 53–55 | Occipital_Mid_L | Occipital_Inf_L | Visual | Visual | 0.654 | 24.4 | short |
| 53–57 | Occipital_Mid_L | Fusiform_L | Visual | Visual | 0.955 | 54.6 | mid |
| 53–61 | Occipital_Mid_L | Parietal_Sup_L | Visual | Dorsal attention | 0.863 | 48.6 | mid |
| 53–75 | Occipital_Mid_L | Putamen_L | Visual | Subcortical | 0.987 | 86.0 | long |
| 53–82 | Occipital_Mid_L | Temporal_Sup_R | Visual | Salience | 0.537 | 108.4 | long |
| 53–83 | Occipital_Mid_L | Temporal_Pole_Sup_L | Visual | Limbic | 0.654 | 102.8 | long |
| 53–85 | Occipital_Mid_L | Temporal_Mid_L | Visual | DMN | 1.000 | 55.6 | mid |
| 53–86 | Occipital_Mid_L | Temporal_Mid_R | Visual | DMN | 0.738 | 101.3 | long |
| 53–87 | Occipital_Mid_L | Temporal_Pole_Mid_L | Visual | Limbic | 0.557 | 107.8 | long |
| 53–89 | Occipital_Mid_L | Temporal_Inf_L | Visual | DMN | 1.000 | 68.0 | mid |
| 53–90 | Occipital_Mid_L | Temporal_Inf_R | Visual | DMN | 0.583 | 106.6 | long |
| 54–56 | Occipital_Mid_R | Occipital_Inf_R | Visual | Visual | 0.882 | 27.2 | short |
| 54–58 | Occipital_Mid_R | Fusiform_R | Visual | Visual | 0.933 | 57.0 | mid |
| 54–76 | Occipital_Mid_R | Putamen_R | Visual | Subcortical | 0.849 | 86.9 | long |
| 54–86 | Occipital_Mid_R | Temporal_Mid_R | Visual | DMN | 1.000 | 51.3 | mid |
| 54–90 | Occipital_Mid_R | Temporal_Inf_R | Visual | DMN | 0.997 | 66.3 | mid |
| 55–57 | Occipital_Inf_L | Fusiform_L | Visual | Visual | 0.994 | 40.5 | short |
| 56–58 | Occipital_Inf_R | Fusiform_R | Visual | Visual | 0.969 | 45.0 | short |
| 56–90 | Occipital_Inf_R | Temporal_Inf_R | Visual | DMN | 0.760 | 55.4 | mid |
| 59–61 | Postcentral_L | Parietal_Sup_L | Somatomotor | Dorsal attention | 0.763 | 42.9 | short |
| 59–63 | Postcentral_L | Parietal_Inf_L | Somatomotor | Frontoparietal | 0.599 | 23.3 | short |
| 59–71 | Postcentral_L | Paracentral_Lobule_L | Somatomotor | Somatomotor | 0.820 | 41.0 | short |
| 59–75 | Postcentral_L | Putamen_L | Somatomotor | Subcortical | 0.906 | 56.3 | mid |
| 60–62 | Postcentral_R | Parietal_Sup_R | Somatomotor | Dorsal attention | 0.996 | 38.2 | short |
| 60–72 | Postcentral_R | Paracentral_Lobule_R | Somatomotor | Somatomotor | 0.826 | 37.9 | short |
| 60–76 | Postcentral_R | Putamen_R | Somatomotor | Subcortical | 0.994 | 60.1 | mid |
| 61–63 | Parietal_Sup_L | Parietal_Inf_L | Dorsal attention | Frontoparietal | 0.994 | 26.8 | short |
| 61–75 | Parietal_Sup_L | Putamen_L | Dorsal attention | Subcortical | 0.991 | 84.8 | mid |
| 61–81 | Parietal_Sup_L | Temporal_Sup_L | Dorsal attention | Salience | 0.861 | 71.2 | mid |
| 61–82 | Parietal_Sup_L | Temporal_Sup_R | Dorsal attention | Salience | 0.714 | 104.0 | long |
| 61–85 | Parietal_Sup_L | Temporal_Mid_L | Dorsal attention | DMN | 0.963 | 73.8 | mid |
| 61–86 | Parietal_Sup_L | Temporal_Mid_R | Dorsal attention | DMN | 0.513 | 103.4 | long |
| 61–89 | Parietal_Sup_L | Temporal_Inf_L | Dorsal attention | DMN | 0.773 | 91.9 | long |
| 62–68 | Parietal_Sup_R | Angular_R | Dorsal attention | DMN | 0.779 | 30.4 | short |
| 62–76 | Parietal_Sup_R | Putamen_R | Dorsal attention | Subcortical | 0.993 | 87.5 | long |
| 62–82 | Parietal_Sup_R | Temporal_Sup_R | Dorsal attention | Salience | 0.854 | 74.0 | mid |
| 62–85 | Parietal_Sup_R | Temporal_Mid_L | Dorsal attention | DMN | 0.735 | 107.0 | long |
| 62–86 | Parietal_Sup_R | Temporal_Mid_R | Dorsal attention | DMN | 0.885 | 74.1 | mid |
| 62–90 | Parietal_Sup_R | Temporal_Inf_R | Dorsal attention | DMN | 0.648 | 93.2 | long |
| 63–75 | Parietal_Inf_L | Putamen_L | Frontoparietal | Subcortical | 0.528 | 69.0 | mid |
| 63–85 | Parietal_Inf_L | Temporal_Mid_L | Frontoparietal | DMN | 0.641 | 52.1 | mid |
| 65–81 | SupraMarginal_L | Temporal_Sup_L | Salience | Salience | 0.605 | 26.8 | short |
| 66–82 | SupraMarginal_R | Temporal_Sup_R | Salience | Salience | 0.902 | 29.4 | short |
| 67–85 | Angular_L | Temporal_Mid_L | DMN | DMN | 0.994 | 47.9 | mid |
| 68–76 | Angular_R | Putamen_R | DMN | Subcortical | 0.656 | 76.4 | mid |
| 68–82 | Angular_R | Temporal_Sup_R | DMN | Salience | 0.586 | 51.4 | mid |
| 68–86 | Angular_R | Temporal_Mid_R | DMN | DMN | 0.996 | 47.6 | mid |
| 69–71 | Precuneus_L | Paracentral_Lobule_L | DMN | Somatomotor | 0.808 | 37.8 | short |
| 69–75 | Precuneus_L | Putamen_L | DMN | Subcortical | 0.994 | 77.0 | mid |
| 69–81 | Precuneus_L | Temporal_Sup_L | DMN | Salience | 0.961 | 70.8 | mid |
| 69–85 | Precuneus_L | Temporal_Mid_L | DMN | DMN | 0.964 | 73.2 | mid |
| 69–89 | Precuneus_L | Temporal_Inf_L | DMN | DMN | 0.768 | 87.5 | long |
| 70–76 | Precuneus_R | Putamen_R | DMN | Subcortical | 0.990 | 75.7 | mid |
| 70–82 | Precuneus_R | Temporal_Sup_R | DMN | Salience | 0.943 | 69.7 | mid |
| 70–85 | Precuneus_R | Temporal_Mid_L | DMN | DMN | 0.519 | 83.1 | mid |
| 70–86 | Precuneus_R | Temporal_Mid_R | DMN | DMN | 0.829 | 68.1 | mid |
| 70–90 | Precuneus_R | Temporal_Inf_R | DMN | DMN | 0.844 | 83.1 | mid |
| 71–75 | Paracentral_Lobule_L | Putamen_L | Somatomotor | Subcortical | 0.996 | 75.3 | mid |
| 71–77 | Paracentral_Lobule_L | Pallidum_L | Somatomotor | Subcortical | 0.703 | 74.9 | mid |
| 71–125 | Paracentral_Lobule_L | Thal_VPL_L | Somatomotor | Subcortical | 0.686 | 63.9 | mid |
| 72–76 | Paracentral_Lobule_R | Putamen_R | Somatomotor | Subcortical | 0.846 | 77.8 | mid |
| 77–92 | Pallidum_L | Cerebellum_Crus1_R | Subcortical | Cerebellar | 0.653 | 92.4 | long |
| 81–82 | Temporal_Sup_L | Temporal_Sup_R | Salience | Salience | 0.519 | 111.3 | long |
| 81–85 | Temporal_Sup_L | Temporal_Mid_L | Salience | DMN | 0.809 | 16.2 | short |
| 82–84 | Temporal_Sup_R | Temporal_Pole_Sup_R | Salience | Limbic | 0.945 | 44.6 | short |
| 82–85 | Temporal_Sup_R | Temporal_Mid_L | Salience | DMN | 0.872 | 114.7 | long |
| 83–85 | Temporal_Pole_Sup_L | Temporal_Mid_L | Limbic | DMN | 0.791 | 54.3 | mid |
| 85–86 | Temporal_Mid_L | Temporal_Mid_R | DMN | DMN | 0.748 | 113.1 | long |
| 85–87 | Temporal_Mid_L | Temporal_Pole_Mid_L | DMN | Limbic | 0.908 | 60.9 | mid |
| 85–89 | Temporal_Mid_L | Temporal_Inf_L | DMN | DMN | 0.988 | 22.5 | short |
| 86–88 | Temporal_Mid_R | Temporal_Pole_Mid_R | DMN | Limbic | 0.966 | 61.7 | mid |
| 86–90 | Temporal_Mid_R | Temporal_Inf_R | DMN | DMN | 0.975 | 22.2 | short |
| 91–97 | Cerebellum_Crus1_L | Cerebellum_4_5_L | Cerebellar | Cerebellar | 0.768 | 33.6 | short |

The 193 edges that are exceptions in more than half of the 671 participants not enrolled with subjective memory concern (one session each, all ADNI phases), by node number. The core is defined without the diagnosis, so it includes the 15 participants without a CN, MCI or AD diagnosis at the scan; defined in the 656 participants with a diagnosis at the scan (the pooled sample), it has the same 193 edges. Exception frequency: the share of the 671 in whom the edge is an exception (11 edges are exceptions in every participant). MNI distance: the distance between the centres of the two regions in MNI space; class: short ≤ 46.7 mm, long > 85.1 mm (control quartiles; Supplementary Fig. S1), mid-range between. Nodes: the AAL3 region numbers of the analysis; networks as in the main analysis.

**Supplementary Table S41.** Strongest-edges comparator for the exception core.

| **Core** | **Edges** | **Shared with the exception core** | **Jaccard** | **Dice** | **Short / mid / long** | **Within-network** | **Median MNI distance (mm)** |
|---|---|---|---|---|---|---|---|
| Exception core | 193 | — | — | — | 65 / 87 / 41 | 65 | 60.1 |
| (a) top N_i by SIFT2 weight | 220 | 97 | 0.307 | 0.470 | 178 / 42 / 0 | 91 | 29.2 |
| (b) top N by SIFT2 weight | 220 | 97 | 0.307 | 0.470 | 178 / 42 / 0 | 91 | 29.2 |
| (c) top N_i by residual log weight | 203 | 141 | 0.553 | 0.712 | 104 / 88 / 11 | 69 | 44.9 |
| **(b) Coverage and its group differences** |  |  |  |  |  |  |  |
| **Core** | **Adjusted for** | **Mean coverage CN / MCI / AD** | **CN–MCI** | **CN–AD** | **MCI–AD** |  |  |
| Exception core | age, sex, education | 0.8181 / 0.8103 / 0.7994 | +0.059 [−0.044, +0.169]; p 0.283; q 0.283 | +0.161 [+0.030, +0.300]; p 0.019; q 0.056 | +0.102 [−0.041, +0.256]; p 0.167; q 0.251 |  |  |
| Exception core | + density, total SIFT2 | (as above) | −0.053 [−0.154, +0.060]; p 0.336; q 0.505 | −0.103 [−0.240, +0.057]; p 0.119; q 0.358 | −0.042 [−0.182, +0.117]; p 0.562; q 0.562 |  |  |
| (a) top N_i by SIFT2 weight | age, sex, education | 0.8971 / 0.8844 / 0.8692 | +0.135 [+0.027, +0.239]; p 0.012; q 0.018 | +0.262 [+0.122, +0.397]; p 1.1e−04; q 3.2e−04 | +0.142 [−0.014, +0.291]; p 0.058; q 0.058 |  |  |
| (a) top N_i by SIFT2 weight | + density, total SIFT2 | (as above) | +0.021 [−0.092, +0.130]; p 0.702; q 0.916 | +0.023 [−0.123, +0.186]; p 0.742; q 0.916 | +0.008 [−0.138, +0.168]; p 0.916; q 0.916 |  |  |
| (b) top N by SIFT2 weight | age, sex, education | 0.8941 / 0.8915 / 0.8843 | +0.042 [−0.067, +0.156]; p 0.442; q 0.442 | +0.170 [+0.026, +0.314]; p 0.015; q 0.044 | +0.133 [−0.019, +0.276]; p 0.073; q 0.110 |  |  |
| (b) top N by SIFT2 weight | + density, total SIFT2 | (as above) | −0.016 [−0.128, +0.102]; p 0.778; q 0.999 | −0.0001 [−0.154, +0.163]; p 0.999; q 0.999 | +0.014 [−0.134, +0.170]; p 0.856; q 0.999 |  |  |
| (c) top N_i by residual log weight | age, sex, education | 0.8561 / 0.8471 / 0.8375 | +0.122 [+0.011, +0.239]; p 0.022; q 0.034 | +0.203 [+0.069, +0.335]; p 0.002; q 0.007 | +0.089 [−0.056, +0.237]; p 0.234; q 0.234 |  |  |
| (c) top N_i by residual log weight | + density, total SIFT2 | (as above) | +0.003 [−0.104, +0.122]; p 0.959; q 0.959 | −0.050 [−0.191, +0.113]; p 0.462; q 0.706 | −0.053 [−0.197, +0.108]; p 0.471; q 0.706 |  |  |
| **(c) Difference in δ, exception core minus comparator: δ(exception) vs δ(comparator): Δδ [95% interval]** |  |  |  |  |  |  |  |
| **Comparator** | **Adjusted for** | **Role** | **CN–MCI** | **CN–AD** | **MCI–AD** |  |  |
| (a) top N_i by SIFT2 weight | age, sex, education | decision | +0.059 vs +0.135: −0.076 [−0.161, +0.009] | +0.161 vs +0.262: −0.101 [−0.199, −0.005] | +0.102 vs +0.142: −0.040 [−0.146, +0.070] |  |  |
| (a) top N_i by SIFT2 weight | + density, total SIFT2 | secondary | −0.053 vs +0.021: −0.074 [−0.168, +0.023] | −0.103 vs +0.023: −0.126 [−0.243, +0.003] | −0.042 vs +0.008: −0.050 [−0.178, +0.079] |  |  |
| (b) top N by SIFT2 weight | age, sex, education | secondary | +0.059 vs +0.042: +0.016 [−0.103, +0.144] | +0.161 vs +0.170: −0.009 [−0.144, +0.127] | +0.102 vs +0.133: −0.030 [−0.173, +0.122] |  |  |
| (b) top N by SIFT2 weight | + density, total SIFT2 | secondary | −0.053 vs −0.016: −0.037 [−0.165, +0.089] | −0.103 vs −0.0001: −0.103 [−0.249, +0.051] | −0.042 vs +0.014: −0.056 [−0.200, +0.109] |  |  |
| (c) top N_i by residual log weight | age, sex, education | secondary | +0.059 vs +0.122: −0.064 [−0.146, +0.022] | +0.161 vs +0.203: −0.042 [−0.140, +0.053] | +0.102 vs +0.089: +0.014 [−0.084, +0.118] |  |  |
| (c) top N_i by residual log weight | + density, total SIFT2 | secondary | −0.053 vs +0.003: −0.056 [−0.144, +0.032] | −0.103 vs −0.050: −0.053 [−0.165, +0.061] | −0.042 vs −0.053: +0.011 [−0.106, +0.130] |  |  |
| **(d) Controls-only cores (median δ [2.5–97.5%] over splits)** |  |  |  |  |  |  |  |
| **Core** | **Adjusted for** | **Core size; Jaccard with full-sample core (medians)** | **CN–MCI** | **CN–AD** | **MCI–AD** |  |  |
| Exception core | age, sex, education | 199; 0.917 | +0.095 [+0.032, +0.163]; p < 0.05 in 25.2% | +0.248 [+0.182, +0.323]; p < 0.05 in 99.6% | +0.157 [+0.132, +0.184]; p < 0.05 in 83.4% |  |  |
| **Core** | **Adjusted for** | **Core size; Jaccard with full-sample core (medians)** | **CN–MCI** | **CN–AD** | **MCI–AD** |  |  |
| Exception core | + density, total SIFT2 | 199; 0.917 | −0.006 [−0.077, +0.060]; p < 0.05 in 0.0% | −0.002 [−0.088, +0.083]; p < 0.05 in 0.0% | +0.004 [−0.028, +0.037]; p < 0.05 in 0.0% |  |  |
| (a) top N_i by SIFT2 weight | age, sex, education | 228; 0.940 | +0.166 [+0.096, +0.241]; p < 0.05 in 88.8% | +0.305 [+0.241, +0.373]; p < 0.05 in 100.0% | +0.158 [+0.137, +0.177]; p < 0.05 in 85.0% |  |  |
| (a) top N_i by SIFT2 weight | + density, total SIFT2 | 228; 0.940 | +0.062 [−0.001, +0.128]; p < 0.05 in 3.2% | +0.091 [+0.019, +0.167]; p < 0.05 in 5.6% | +0.035 [+0.013, +0.055]; p < 0.05 in 0.0% |  |  |
| (b) top N by SIFT2 weight | age, sex, education | 224; 0.943 | +0.112 [+0.033, +0.183]; p < 0.05 in 36.0% | +0.295 [+0.210, +0.367]; p < 0.05 in 99.8% | +0.187 [+0.153, +0.212]; p < 0.05 in 99.6% |  |  |
| (b) top N by SIFT2 weight | + density, total SIFT2 | 224; 0.943 | +0.049 [−0.020, +0.112]; p < 0.05 in 1.6% | +0.115 [+0.024, +0.184]; p < 0.05 in 15.6% | +0.064 [+0.030, +0.091]; p < 0.05 in 0.0% |  |  |
| (c) top N_i by residual log weight | age, sex, education | 209.5; 0.916 | +0.155 [+0.091, +0.238]; p < 0.05 in 82.0% | +0.318 [+0.247, +0.395]; p < 0.05 in 100.0% | +0.176 [+0.147, +0.203]; p < 0.05 in 97.8% |  |  |
| (c) top N_i by residual log weight | + density, total SIFT2 | 209.5; 0.916 | +0.038 [−0.025, +0.115]; p < 0.05 in 1.4% | +0.100 [+0.017, +0.187]; p < 0.05 in 13.6% | +0.058 [+0.023, +0.086]; p < 0.05 in 0.0% |  |  |
| Exception core minus (a) top N_i by SIFT2 weight | age, sex, education | — | −0.069 [−0.128, −0.010]; Δδ > 0 in 1.2% | −0.056 [−0.123, +0.006]; Δδ > 0 in 4.0% | +0.001 [−0.035, +0.031]; Δδ > 0 in 52.2% |  |  |
| Exception core minus (a) top N_i by SIFT2 weight | + density, total SIFT2 | — | −0.070 [−0.137, −0.004]; Δδ > 0 in 1.6% | −0.095 [−0.171, −0.019]; Δδ > 0 in 1.0% | −0.030 [−0.067, +0.007]; Δδ > 0 in 4.6% |  |  |
| Exception core minus (b) top N by SIFT2 weight | age, sex, education | — | −0.016 [−0.086, +0.070]; Δδ > 0 in 32.8% | −0.048 [−0.117, +0.047]; Δδ > 0 in 14.2% | −0.030 [−0.065, +0.009]; Δδ > 0 in 6.0% |  |  |
| Exception core minus (b) top N by SIFT2 weight | + density, total SIFT2 | — | −0.059 [−0.133, +0.029]; Δδ > 0 in 9.2% | −0.119 [−0.201, −0.012]; Δδ > 0 in 1.0% | −0.060 [−0.097, −0.016]; Δδ > 0 in 0.0% |  |  |
| Exception core minus (c) top N_i by residual log weight | age, sex, education | — | −0.060 [−0.115, −0.007]; Δδ > 0 in 1.4% | −0.069 [−0.130, −0.011]; Δδ > 0 in 0.8% | −0.019 [−0.052, +0.012]; Δδ > 0 in 14.4% |  |  |
| Exception core minus (c) top N_i by residual log weight | + density, total SIFT2 | — | −0.047 [−0.106, +0.009]; Δδ > 0 in 5.2% | −0.101 [−0.173, −0.032]; Δδ > 0 in 0.0% | −0.052 [−0.091, −0.015]; Δδ > 0 in 0.4% |  |  |
| **(e) Within site** |  |  |  |  |  |  |  |
| **Quantity** | **Adjusted for** | **CN–MCI** | **CN–AD** | **MCI–AD** |  |  |  |
| Coverage, exception core (percentage points) | age, sex, education | −0.38 [−1.36, +0.60] | −0.92 [−2.16, +0.31] | −0.54 [−1.99, +0.91] |  |  |  |
| Coverage, exception core (percentage points) | + density, total SIFT2 | +0.43 [−0.32, +1.18] | +0.47 [−0.54, +1.49] | +0.04 [−0.96, +1.04] |  |  |  |
| Coverage, (a) top N_i by SIFT2 weight (percentage points) | age, sex, education | −0.65 [−1.43, +0.13] | −1.68 [−2.71, −0.64] | −1.02 [−2.26, +0.21] |  |  |  |
| Coverage, (a) top N_i by SIFT2 weight (percentage points) | + density, total SIFT2 | +0.05 [−0.53, +0.63] | −0.47 [−1.29, +0.35] | −0.52 [−1.36, +0.32] |  |  |  |
| Coverage, (b) top N by SIFT2 weight (percentage points) | age, sex, education | −0.01 [−0.54, +0.52] | −0.66 [−1.35, +0.03] | −0.65 [−1.43, +0.13] |  |  |  |
| Coverage, (b) top N by SIFT2 weight (percentage points) | + density, total SIFT2 | +0.22 [−0.25, +0.69] | −0.29 [−0.97, +0.40] | −0.50 [−1.19, +0.19] |  |  |  |
| Coverage, (c) top N_i by residual log weight (percentage points) | age, sex, education | −0.69 [−1.52, +0.14] | −1.00 [−2.04, +0.03] | −0.31 [−1.54, +0.91] |  |  |  |
| Coverage, (c) top N_i by residual log weight (percentage points) | + density, total SIFT2 | −0.08 [−0.74, +0.59] | +0.03 [−0.87, +0.92] | +0.10 [−0.80, +1.00] |  |  |  |
| SMD, exception core minus (a) top N_i by SIFT2 weight (SD of controls) | age, sex, education | +0.08 [−0.05, +0.20] | +0.21 [+0.06, +0.37] | +0.14 [−0.03, +0.30] |  |  |  |
| SMD, exception core minus (a) top N_i by SIFT2 weight (SD of controls) | + density, total SIFT2 | +0.08 [−0.05, +0.20] | +0.21 [+0.05, +0.37] | +0.13 [−0.03, +0.30] |  |  |  |
| SMD, exception core minus (b) top N by SIFT2 weight (SD of controls) | age, sex, education | −0.07 [−0.25, +0.11] | +0.04 [−0.18, +0.26] | +0.12 [−0.12, +0.35] |  |  |  |
| **Quantity** | **Adjusted for** | **CN–MCI** | **CN–AD** | **MCI–AD** |  |  |  |
| SMD, exception core minus (b) top N by SIFT2 weight (SD of controls) | + density, total SIFT2 | +0.01 [−0.16, +0.19] | +0.20 [−0.02, +0.41] | +0.18 [−0.04, +0.41] |  |  |  |
| SMD, exception core minus (c) top N_i by residual log weight (SD of controls) | age, sex, education | +0.07 [−0.04, +0.19] | +0.03 [−0.12, +0.18] | −0.04 [−0.20, +0.12] |  |  |  |
| SMD, exception core minus (c) top N_i by residual log weight (SD of controls) | + density, total SIFT2 | +0.10 [−0.01, +0.22] | +0.09 [−0.06, +0.24] | −0.01 [−0.17, +0.14] |  |  |  |
| **(f) Per-participant Jaccard** |  |  |  |  |  |  |  |
| **Comparator** | **CN: median [IQR]** | **MCI: median [IQR]** | **AD: median [IQR]** | **All: median [IQR]** | **δ CN–MCI** | **δ CN–AD** | **δ MCI–AD** |
| (a) top N_i by SIFT2 weight | 0.285 [0.274, 0.297] | 0.288 [0.278, 0.302] | 0.291 [0.279, 0.307] | 0.287 [0.275, 0.300] | −0.129 (q 0.025) | −0.182 (q 0.024) | −0.065 (q 0.388) |
| (b) top N by SIFT2 weight | 0.287 [0.275, 0.298] | 0.289 [0.276, 0.301] | 0.291 [0.277, 0.301] | 0.288 [0.276, 0.299] | −0.091 (q 0.138) | −0.140 (q 0.128) | −0.054 (q 0.476) |
| (c) top N_i by residual log weight | 0.530 [0.502, 0.556] | 0.531 [0.498, 0.560] | 0.532 [0.503, 0.558] | 0.529 [0.500, 0.556] | +0.003 (q 0.964) | −0.034 (q 0.927) | −0.036 (q 0.927) |

Post hoc analysis. Exception core: the 193 edges that are EDR exceptions (SIFT2 weight above the mean + 3 SD of the participant's length bin) in more than half of the 671 participants not enrolled with subjective memory concern (Supplementary Table S40). Comparator cores are built the same way from each participant's strongest edges instead of the exceptions: (a) the participant's N\_i edges with the largest SIFT2 weight, N\_i = the participant's number of exceptions; (b) the N = 230 edges with the largest weight for everyone (the median exception count; range 153–264); (c) the N\_i edges with the largest residual of log weight on MNI distance from the participant's own distance fit ('strong for its length' without the bin rule). Variants (a) and (b) give the same 220-edge core; their coverage values differ because the per-participant sets differ. Short / mid / long: MNI distance ≤ 46.7 mm / between / > 85.1 mm (control quartiles). Coverage: the share of a core's edges that are in the participant's set of the same type. Group differences: primary sample (ADNI-3; CN 316, MCI 176, AD 97), adjusted for age, sex and education, or also for edge density and log total SIFT2 ('+ density, total SIFT2'), as the primary analysis (C2); Cliff's δ, positive = lower coverage in the later group; Brunner–Munzel p; q, Benjamini–Hochberg over the three contrasts; 95% intervals from 2,000 group-stratified participant resamples with the cores held fixed, so they cover sampling of the compared participants, not of the core definition (the controls-only splits cover the definition). (c) Δδ = δ(exception core) − δ(comparator core) from the same resamples (paired). Pre-specified reading of the decision row (comparator (a), adjusted for age, sex and education): an interval entirely below 0 means the strongest-edges core has the larger δ; an interval that includes 0 means the two cores' coverage differences cannot be told apart; no claim of disease specificity is made for either core. Reading: CN–MCI and MCI–AD cannot be told apart; at CN–AD the strongest-edges core has the larger δ (+0.262 against +0.161). In an independent re-analysis with separately written code this CN–AD call held in 98 of 100 repetitions of the bootstrap with other random seeds. Of the 15 secondary rows, 14 include 0; one (comparator (a), adjusted for density and total SIFT2, CN–AD; upper end +0.003) is at the boundary. (d) Controls-only cores: each core type defined in a random 158 of the 316 controls and coverage compared between the other 158 controls and all MCI and AD participants, 500 splits (the same splits for all cores); medians and 2.5–97.5% ranges over the splits; 'p < 0.05 in' = share of splits (supported when more than half). (e) Within site: least squares with site fixed effects and HC3 errors, later − earlier; coverage in percentage points (negative = lower coverage in the later group) and the difference in standardised mean differences, exception core minus comparator, in SD of the controls (positive = the comparator's coverage is lower in the later group by more); reported beside the across-site rows, not part of the reading. (f) Per-participant Jaccard of the exception set with each strongest-edges set; δ by the same group comparison (descriptive).

**Supplementary Table S42.**
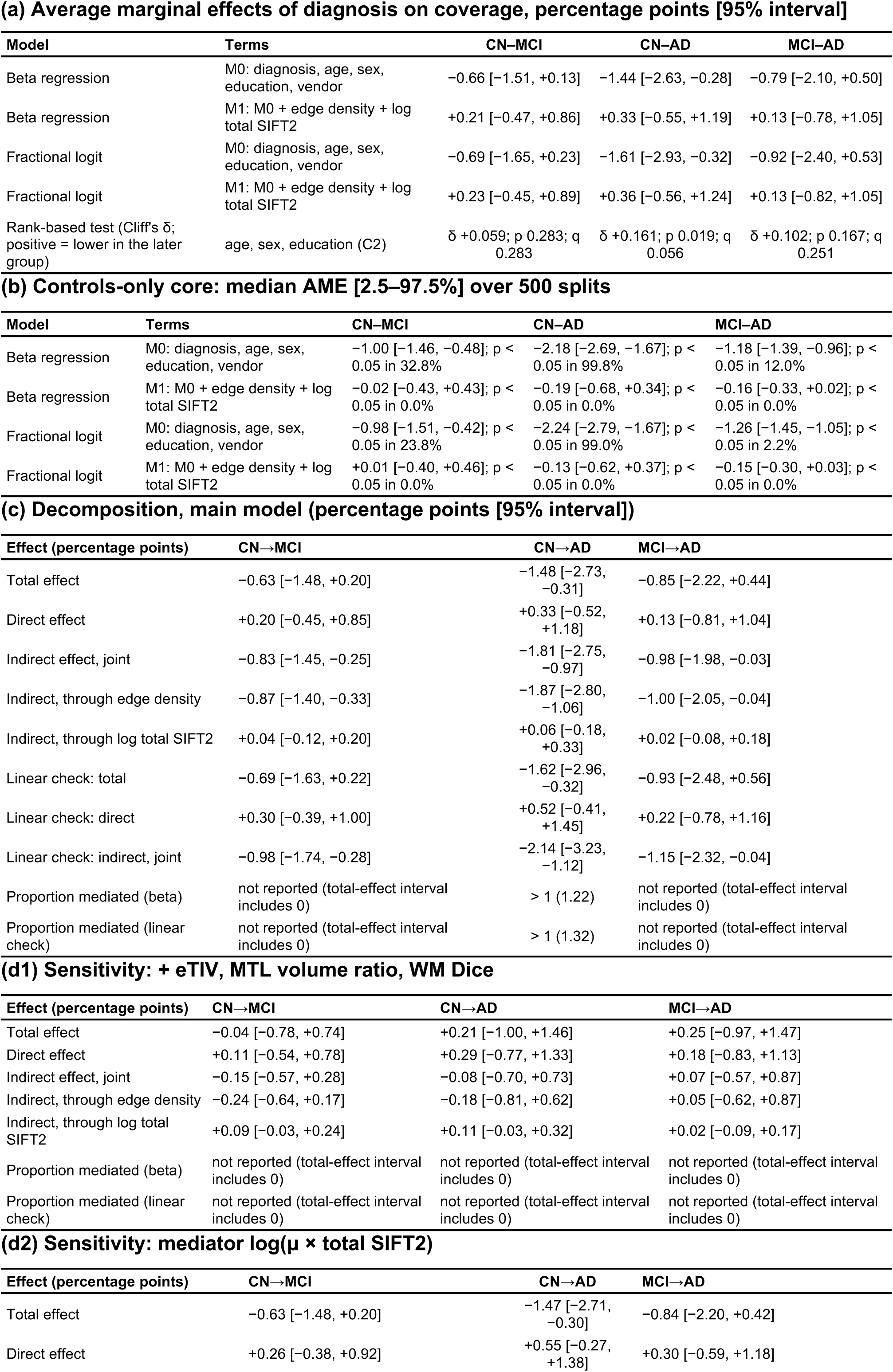
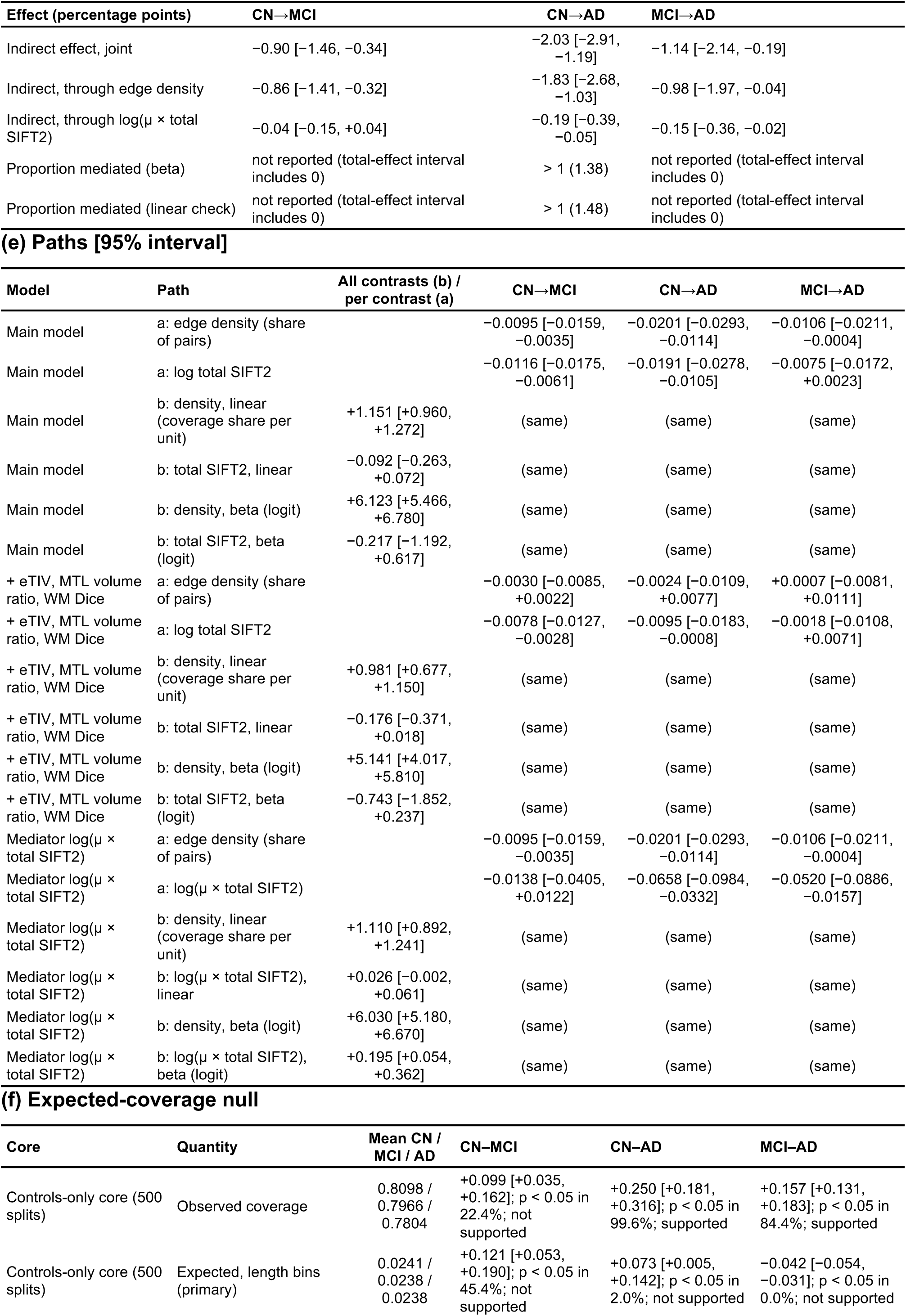
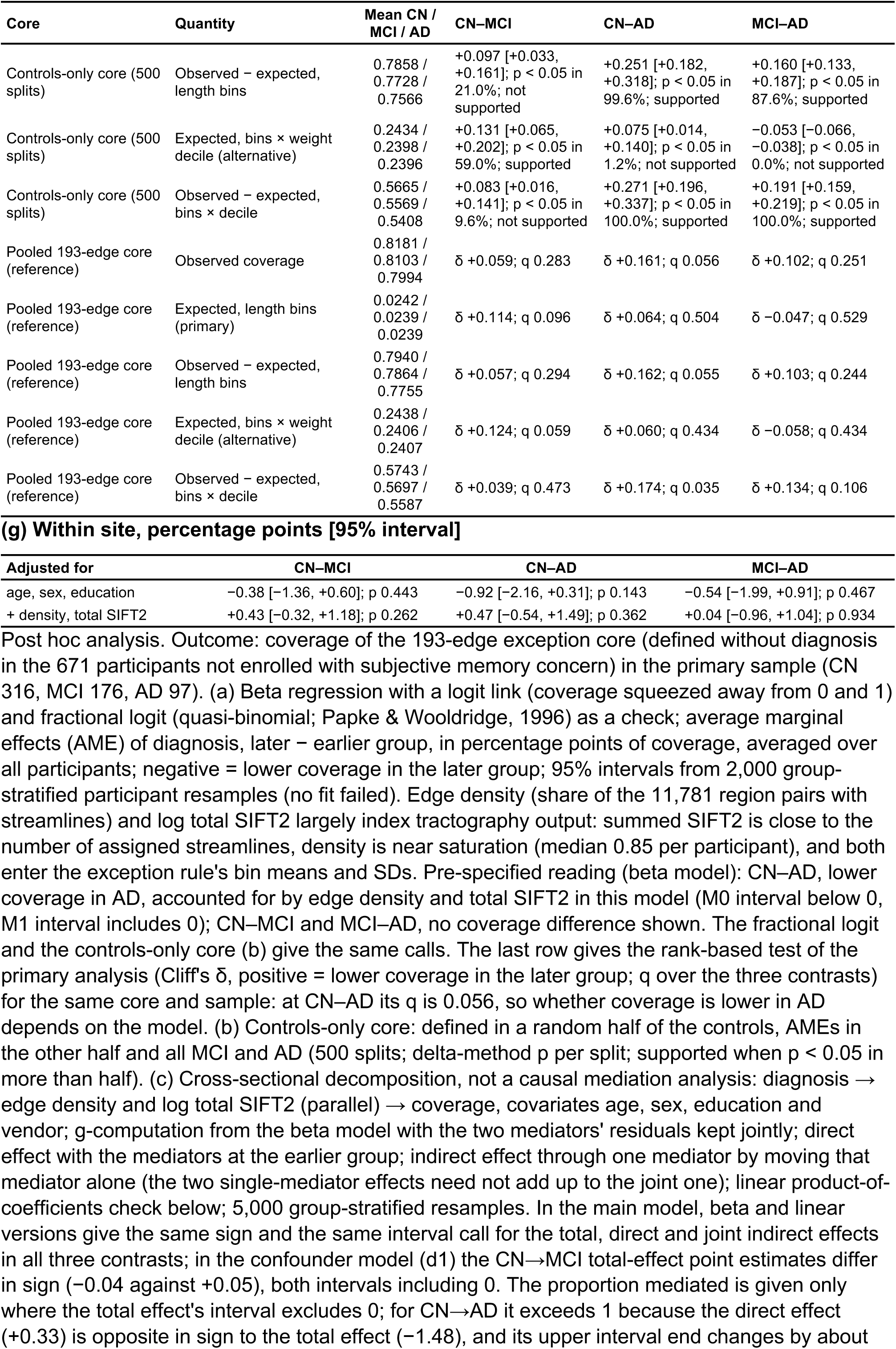
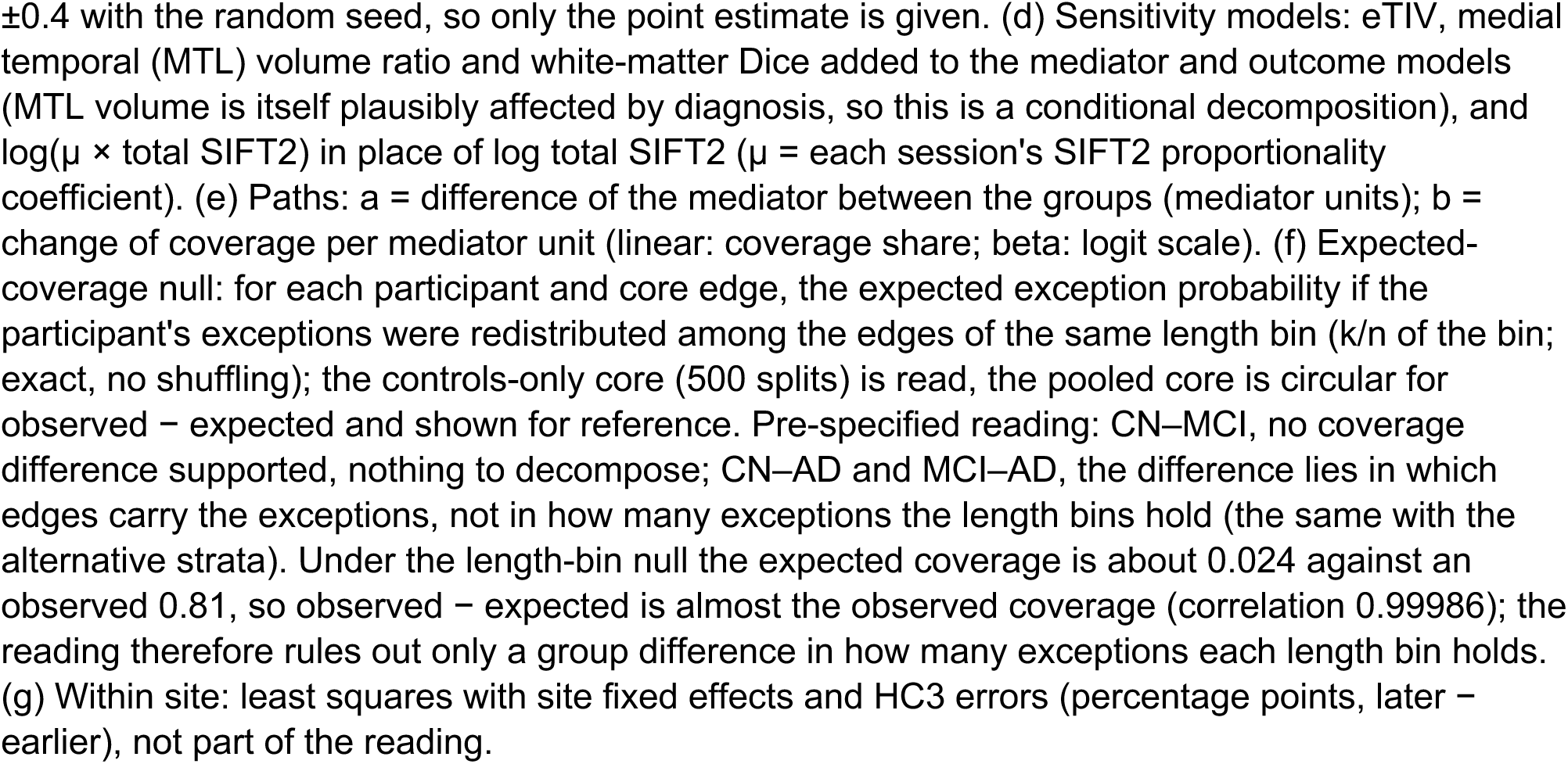
Core coverage: beta regression and decomposition by edge density and total SIFT2.

| **(a) Average marginal effects of diagnosis on coverage, percentage points [95% interval]** |  |  |  |  |  |
| **Model** | **Terms** | **CN–MCI** | **CN–AD** | **MCI–AD** |  |
|---|---|---|---|---|---|
| Beta regression | M0: diagnosis, age, sex, education, vendor | −0.66 [−1.51, +0.13] | −1.44 [−2.63, −0.28] | −0.79 [−2.10, +0.50] |  |
| Beta regression | M1: M0 + edge density + log total SIFT2 | +0.21 [−0.47, +0.86] | +0.33 [−0.55, +1.19] | +0.13 [−0.78, +1.05] |  |
| Fractional logit | M0: diagnosis, age, sex, education, vendor | −0.69 [−1.65, +0.23] | −1.61 [−2.93, −0.32] | −0.92 [−2.40, +0.53] |  |
| Fractional logit | M1: M0 + edge density + log total SIFT2 | +0.23 [−0.45, +0.89] | +0.36 [−0.56, +1.24] | +0.13 [−0.82, +1.05] |  |
| Rank-based test (Cliff's δ; positive = lower in the later group) | age, sex, education (C2) | δ +0.059; p 0.283; q 0.283 | δ +0.161; p 0.019; q 0.056 | δ +0.102; p 0.167; q 0.251 |  |
| **(b) Controls-only core: median AME [2.5–97.5%] over 500 splits** |  |  |  |  |  |
| **Model** | **Terms** | **CN–MCI** | **CN–AD** | **MCI–AD** |  |
| Beta regression | M0: diagnosis, age, sex, education, vendor | −1.00 [−1.46, −0.48]; p < 0.05 in 32.8% | −2.18 [−2.69, −1.67]; p < 0.05 in 99.8% | −1.18 [−1.39, −0.96]; p < 0.05 in 12.0% |  |
| Beta regression | M1: M0 + edge density + log total SIFT2 | −0.02 [−0.43, +0.43]; p < 0.05 in 0.0% | −0.19 [−0.68, +0.34]; p < 0.05 in 0.0% | −0.16 [−0.33, +0.02]; p < 0.05 in 0.0% |  |
| Fractional logit | M0: diagnosis, age, sex, education, vendor | −0.98 [−1.51, −0.42]; p < 0.05 in 23.8% | −2.24 [−2.79, −1.67]; p < 0.05 in 99.0% | −1.26 [−1.45, −1.05]; p < 0.05 in 2.2% |  |
| Fractional logit | M1: M0 + edge density + log total SIFT2 | +0.01 [−0.40, +0.46]; p < 0.05 in 0.0% | −0.13 [−0.62, +0.37]; p < 0.05 in 0.0% | −0.15 [−0.30, +0.03]; p < 0.05 in 0.0% |  |
| **(c) Decomposition, main model (percentage points [95% interval])** |  |  |  |  |  |
| **Effect (percentage points)** | **CN→MCI** | **CN→AD** | **MCI→AD** |  |  |
| Total effect | −0.63 [−1.48, +0.20] | −1.48 [−2.73, −0.31] | −0.85 [−2.22, +0.44] |  |  |
| Direct effect | +0.20 [−0.45, +0.85] | +0.33 [−0.52, +1.18] | +0.13 [−0.81, +1.04] |  |  |
| Indirect effect, joint | −0.83 [−1.45, −0.25] | −1.81 [−2.75, −0.97] | −0.98 [−1.98, −0.03] |  |  |
| Indirect, through edge density | −0.87 [−1.40, −0.33] | −1.87 [−2.80, −1.06] | −1.00 [−2.05, −0.04] |  |  |
| Indirect, through log total SIFT2 | +0.04 [−0.12, +0.20] | +0.06 [−0.18, +0.33] | +0.02 [−0.08, +0.18] |  |  |
| Linear check: total | −0.69 [−1.63, +0.22] | −1.62 [−2.96, −0.32] | −0.93 [−2.48, +0.56] |  |  |
| Linear check: direct | +0.30 [−0.39, +1.00] | +0.52 [−0.41, +1.45] | +0.22 [−0.78, +1.16] |  |  |
| Linear check: indirect, joint | −0.98 [−1.74, −0.28] | −2.14 [−3.23, −1.12] | −1.15 [−2.32, −0.04] |  |  |
| Proportion mediated (beta) | not reported (total-effect interval includes 0) | > 1 (1.22) | not reported (total-effect interval includes 0) |  |  |
| Proportion mediated (linear check) | not reported (total-effect interval includes 0) | > 1 (1.32) | not reported (total-effect interval includes 0) |  |  |
| **(d1) Sensitivity: + eTIV, MTL volume ratio, WM Dice** |  |  |  |  |  |
| **Effect (percentage points)** | **CN→MCI** | **CN→AD** | **MCI→AD** |  |  |
| Total effect | −0.04 [−0.78, +0.74] | +0.21 [−1.00, +1.46] | +0.25 [−0.97, +1.47] |  |  |
| Direct effect | +0.11 [−0.54, +0.78] | +0.29 [−0.77, +1.33] | +0.18 [−0.83, +1.13] |  |  |
| Indirect effect, joint | −0.15 [−0.57, +0.28] | −0.08 [−0.70, +0.73] | +0.07 [−0.57, +0.87] |  |  |
| Indirect, through edge density | −0.24 [−0.64, +0.17] | −0.18 [−0.81, +0.62] | +0.05 [−0.62, +0.87] |  |  |
| Indirect, through log total SIFT2 | +0.09 [−0.03, +0.24] | +0.11 [−0.03, +0.32] | +0.02 [−0.09, +0.17] |  |  |
| Proportion mediated (beta) | not reported (total-effect interval includes 0) | not reported (total-effect interval includes 0) | not reported (total-effect interval includes 0) |  |  |
| Proportion mediated (linear check) | not reported (total-effect interval includes 0) | not reported (total-effect interval includes 0) | not reported (total-effect interval includes 0) |  |  |
| **(d2) Sensitivity: mediator log(µ × total SIFT2)** |  |  |  |  |  |
| **Effect (percentage points)** | **CN→MCI** | **CN→AD** | **MCI→AD** |  |  |
| Total effect | −0.63 [−1.48, +0.20] | −1.47 [−2.71, −0.30] | −0.84 [−2.20, +0.42] |  |  |
| Direct effect | +0.26 [−0.38, +0.92] | +0.55 [−0.27, +1.38] | +0.30 [−0.59, +1.18] |  |  |
| **Effect (percentage points)** | **CN→MCI** | **CN→AD** | **MCI→AD** |  |  |
| Indirect effect, joint | −0.90 [−1.46, −0.34] | −2.03 [−2.91, −1.19] | −1.14 [−2.14, −0.19] |  |  |
| Indirect, through edge density | −0.86 [−1.41, −0.32] | −1.83 [−2.68, −1.03] | −0.98 [−1.97, −0.04] |  |  |
| Indirect, through log(µ × total SIFT2) | −0.04 [−0.15, +0.04] | −0.19 [−0.39, −0.05] | −0.15 [−0.36, −0.02] |  |  |
| Proportion mediated (beta) | not reported (total-effect interval includes 0) | > 1 (1.38) | not reported (total-effect interval includes 0) |  |  |
| Proportion mediated (linear check) | not reported (total-effect interval includes 0) | > 1 (1.48) | not reported (total-effect interval includes 0) |  |  |
| **(e) Paths [95% interval]** |  |  |  |  |  |
| **Model** | **Path** | **All contrasts (b) / per contrast (a)** | **CN→MCI** | **CN→AD** | **MCI→AD** |
| Main model | a: edge density (share of pairs) |  | −0.0095 [−0.0159, −0.0035] | −0.0201 [−0.0293, −0.0114] | −0.0106 [−0.0211, −0.0004] |
| Main model | a: log total SIFT2 |  | −0.0116 [−0.0175, −0.0061] | −0.0191 [−0.0278, −0.0105] | −0.0075 [−0.0172, +0.0023] |
| Main model | b: density, linear (coverage share per unit) | +1.151 [+0.960, +1.272] | (same) | (same) | (same) |
| Main model | b: total SIFT2, linear | −0.092 [−0.263, +0.072] | (same) | (same) | (same) |
| Main model | b: density, beta (logit) | +6.123 [+5.466, +6.780] | (same) | (same) | (same) |
| Main model | b: total SIFT2, beta (logit) | −0.217 [−1.192, +0.617] | (same) | (same) | (same) |
| + eTIV, MTL volume ratio, WM Dice | a: edge density (share of pairs) |  | −0.0030 [−0.0085, +0.0022] | −0.0024 [−0.0109, +0.0077] | +0.0007 [−0.0081, +0.0111] |
| + eTIV, MTL volume ratio, WM Dice | a: log total SIFT2 |  | −0.0078 [−0.0127, −0.0028] | −0.0095 [−0.0183, −0.0008] | −0.0018 [−0.0108, +0.0071] |
| + eTIV, MTL volume ratio, WM Dice | b: density, linear (coverage share per unit) | +0.981 [+0.677, +1.150] | (same) | (same) | (same) |
| + eTIV, MTL volume ratio, WM Dice | b: total SIFT2, linear | −0.176 [−0.371, +0.018] | (same) | (same) | (same) |
| + eTIV, MTL volume ratio, WM Dice | b: density, beta (logit) | +5.141 [+4.017, +5.810] | (same) | (same) | (same) |
| + eTIV, MTL volume ratio, WM Dice | b: total SIFT2, beta (logit) | −0.743 [−1.852, +0.237] | (same) | (same) | (same) |
| Mediator log(µ × total SIFT2) | a: edge density (share of pairs) |  | −0.0095 [−0.0159, −0.0035] | −0.0201 [−0.0293, −0.0114] | −0.0106 [−0.0211, −0.0004] |
| Mediator log(µ × total SIFT2) | a: log(µ × total SIFT2) |  | −0.0138 [−0.0405, +0.0122] | −0.0658 [−0.0984, −0.0332] | −0.0520 [−0.0886, −0.0157] |
| Mediator log(µ × total SIFT2) | b: density, linear (coverage share per unit) | +1.110 [+0.892, +1.241] | (same) | (same) | (same) |
| Mediator log(µ × total SIFT2) | b: log(µ × total SIFT2), linear | +0.026 [−0.002, +0.061] | (same) | (same) | (same) |
| Mediator log(µ × total SIFT2) | b: density, beta (logit) | +6.030 [+5.180, +6.670] | (same) | (same) | (same) |
| Mediator log(µ × total SIFT2) | b: log(µ × total SIFT2), beta (logit) | +0.195 [+0.054, +0.362] | (same) | (same) | (same) |
| **(f) Expected-coverage null** |  |  |  |  |  |
| **Core** | **Quantity** | **Mean CN / MCI / AD** | **CN–MCI** | **CN–AD** | **MCI–AD** |
| Controls-only core (500 splits) | Observed coverage | 0.8098 / 0.7966 / 0.7804 | +0.099 [+0.035, +0.162]; p < 0.05 in 22.4%; not supported | +0.250 [+0.181, +0.316]; p < 0.05 in 99.6%; supported | +0.157 [+0.131, +0.183]; p < 0.05 in 84.4%; supported |
| Controls-only core (500 splits) | Expected, length bins (primary) | 0.0241 / 0.0238 / 0.0238 | +0.121 [+0.053, +0.190]; p < 0.05 in 45.4%; not supported | +0.073 [+0.005, +0.142]; p < 0.05 in 2.0%; not supported | −0.042 [−0.054, −0.031]; p < 0.05 in 0.0%; not supported |
| **Core** | **Quantity** | **Mean CN / MCI / AD** | **CN–MCI** | **CN–AD** | **MCI–AD** |
| Controls-only core (500 splits) | Observed − expected, length bins | 0.7858 / 0.7728 / 0.7566 | +0.097 [+0.033, +0.161]; p < 0.05 in 21.0%; not supported | +0.251 [+0.182, +0.318]; p < 0.05 in 99.6%; supported | +0.160 [+0.133, +0.187]; p < 0.05 in 87.6%; supported |
| Controls-only core (500 splits) | Expected, bins × weight decile (alternative) | 0.2434 / 0.2398 / 0.2396 | +0.131 [+0.065, +0.202]; p < 0.05 in 59.0%; supported | +0.075 [+0.014, +0.140]; p < 0.05 in 1.2%; not supported | −0.053 [−0.066, −0.038]; p < 0.05 in 0.0%; not supported |
| Controls-only core (500 splits) | Observed − expected, bins × decile | 0.5665 / 0.5569 / 0.5408 | +0.083 [+0.016, +0.141]; p < 0.05 in 9.6%; not supported | +0.271 [+0.196, +0.337]; p < 0.05 in 100.0%; supported | +0.191 [+0.159, +0.219]; p < 0.05 in 100.0%; supported |
| Pooled 193-edge core (reference) | Observed coverage | 0.8181 / 0.8103 / 0.7994 | δ +0.059; q 0.283 | δ +0.161; q 0.056 | δ +0.102; q 0.251 |
| Pooled 193-edge core (reference) | Expected, length bins (primary) | 0.0242 / 0.0239 / 0.0239 | δ +0.114; q 0.096 | δ +0.064; q 0.504 | δ −0.047; q 0.529 |
| Pooled 193-edge core (reference) | Observed − expected, length bins | 0.7940 / 0.7864 / 0.7755 | δ +0.057; q 0.294 | δ +0.162; q 0.055 | δ +0.103; q 0.244 |
| Pooled 193-edge core (reference) | Expected, bins × weight decile (alternative) | 0.2438 / 0.2406 / 0.2407 | δ +0.124; q 0.059 | δ +0.060; q 0.434 | δ −0.058; q 0.434 |
| Pooled 193-edge core (reference) | Observed − expected, bins × decile | 0.5743 / 0.5697 / 0.5587 | δ +0.039; q 0.473 | δ +0.174; q 0.035 | δ +0.134; q 0.106 |
| **(g) Within site, percentage points [95% interval]** |  |  |  |  |  |
| **Adjusted for** | **CN–MCI** | **CN–AD** | **MCI–AD** |  |  |
| age, sex, education | −0.38 [−1.36, +0.60]; p 0.443 | −0.92 [−2.16, +0.31]; p 0.143 | −0.54 [−1.99, +0.91]; p 0.467 |  |  |
| + density, total SIFT2 | +0.43 [−0.32, +1.18]; p 0.262 | +0.47 [−0.54, +1.49]; p 0.362 | +0.04 [−0.96, +1.04]; p 0.934 |  |  |

Post hoc analysis. Outcome: coverage of the 193-edge exception core (defined without diagnosis in the 671 participants not enrolled with subjective memory concern) in the primary sample (CN 316, MCI 176, AD 97). (a) Beta regression with a logit link (coverage squeezed away from 0 and 1) and fractional logit (quasi-binomial; Papke & Wooldridge, 1996) as a check; average marginal effects (AME) of diagnosis, later − earlier group, in percentage points of coverage, averaged over all participants; negative = lower coverage in the later group; 95% intervals from 2,000 group-stratified participant resamples (no fit failed). Edge density (share of the 11,781 region pairs with streamlines) and log total SIFT2 largely index tractography output: summed SIFT2 is close to the number of assigned streamlines, density is near saturation (median 0.85 per participant), and both enter the exception rule's bin means and SDs. Pre-specified reading (beta model): CN–AD, lower coverage in AD, accounted for by edge density and total SIFT2 in this model (M0 interval below 0, M1 interval includes 0); CN–MCI and MCI–AD, no coverage difference shown. The fractional logit and the controls-only core (b) give the same calls. The last row gives the rank-based test of the primary analysis (Cliff's δ, positive = lower coverage in the later group; q over the three contrasts) for the same core and sample: at CN–AD its q is 0.056, so whether coverage is lower in AD depends on the model. (b) Controls-only core: defined in a random half of the controls, AMEs in the other half and all MCI and AD (500 splits; delta-method p per split; supported when p < 0.05 in more than half). (c) Cross-sectional decomposition, not a causal mediation analysis: diagnosis → edge density and log total SIFT2 (parallel) → coverage, covariates age, sex, education and vendor; g-computation from the beta model with the two mediators' residuals kept jointly; direct effect with the mediators at the earlier group; indirect effect through one mediator by moving that mediator alone (the two single-mediator effects need not add up to the joint one); linear product-of-coefficients check below; 5,000 group-stratified resamples. In the main model, beta and linear versions give the same sign and the same interval call for the total, direct and joint indirect effects in all three contrasts; in the confounder model (d1) the CN→MCI total-effect point estimates differ in sign (−0.04 against +0.05), both intervals including 0. The proportion mediated is given only where the total effect's interval excludes 0; for CN→AD it exceeds 1 because the direct effect (+0.33) is opposite in sign to the total effect (−1.48), and its upper interval end changes by about ±0.4 with the random seed, so only the point estimate is given. (d) Sensitivity models: eTIV, medial temporal (MTL) volume ratio and white-matter Dice added to the mediator and outcome models (MTL volume is itself plausibly affected by diagnosis, so this is a conditional decomposition), and log(µ × total SIFT2) in place of log total SIFT2 (µ = each session's SIFT2 proportionality coefficient). (e) Paths: a = difference of the mediator between the groups (mediator units); b = change of coverage per mediator unit (linear: coverage share; beta: logit scale). (f) Expected-coverage null: for each participant and core edge, the expected exception probability if the participant's exceptions were redistributed among the edges of the same length bin (k/n of the bin; exact, no shuffling); the controls-only core (500 splits) is read, the pooled core is circular for observed − expected and shown for reference. Pre-specified reading: CN–MCI, no coverage difference supported, nothing to decompose; CN–AD and MCI–AD, the difference lies in which edges carry the exceptions, not in how many exceptions the length bins hold (the same with the alternative strata). Under the length-bin null the expected coverage is about 0.024 against an observed 0.81, so observed − expected is almost the observed coverage (correlation 0.99986); the reading therefore rules out only a group difference in how many exceptions each length bin holds. (g) Within site: least squares with site fixed effects and HC3 errors (percentage points, later − earlier), not part of the reading.

**Supplementary Table S43.**
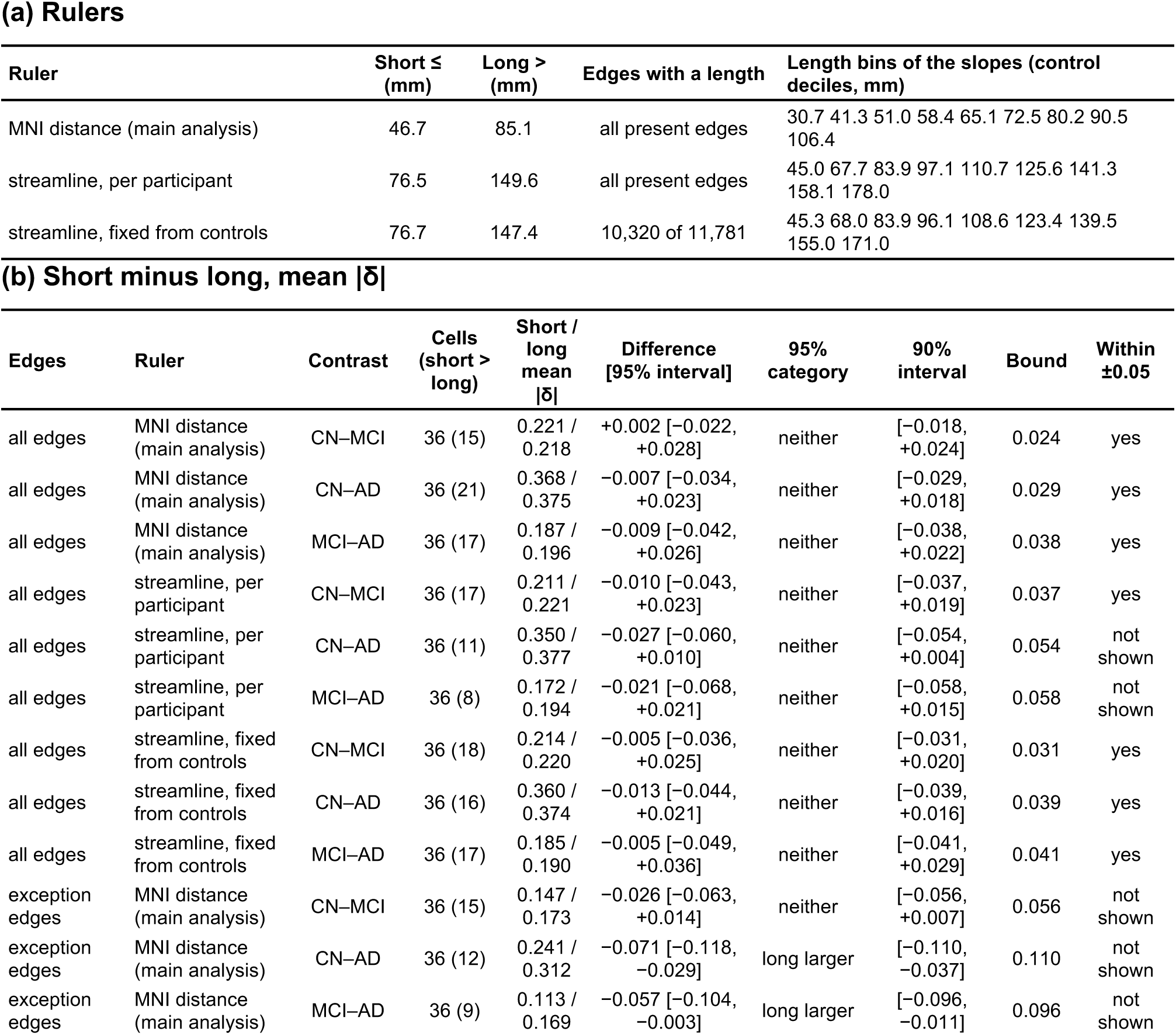
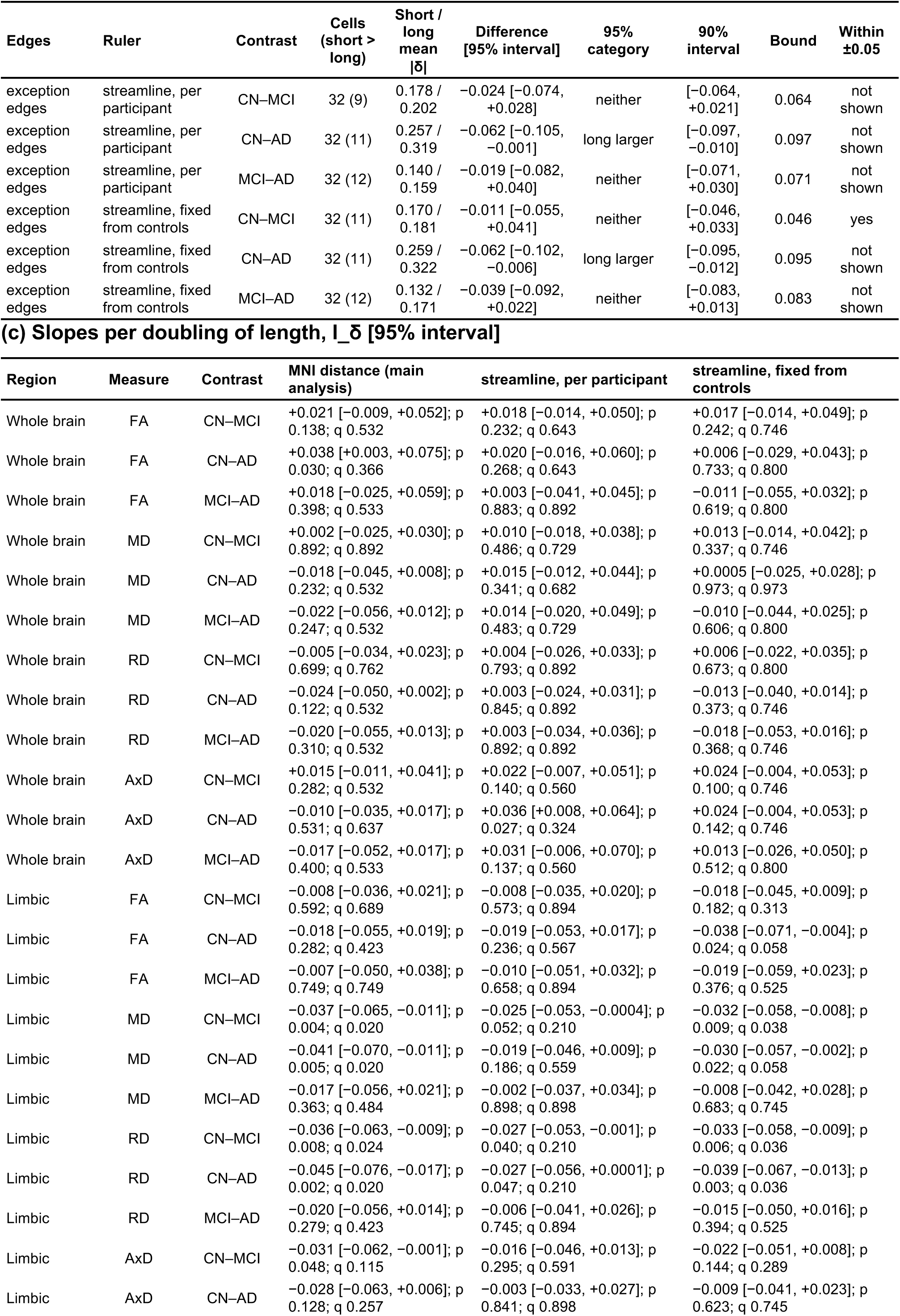
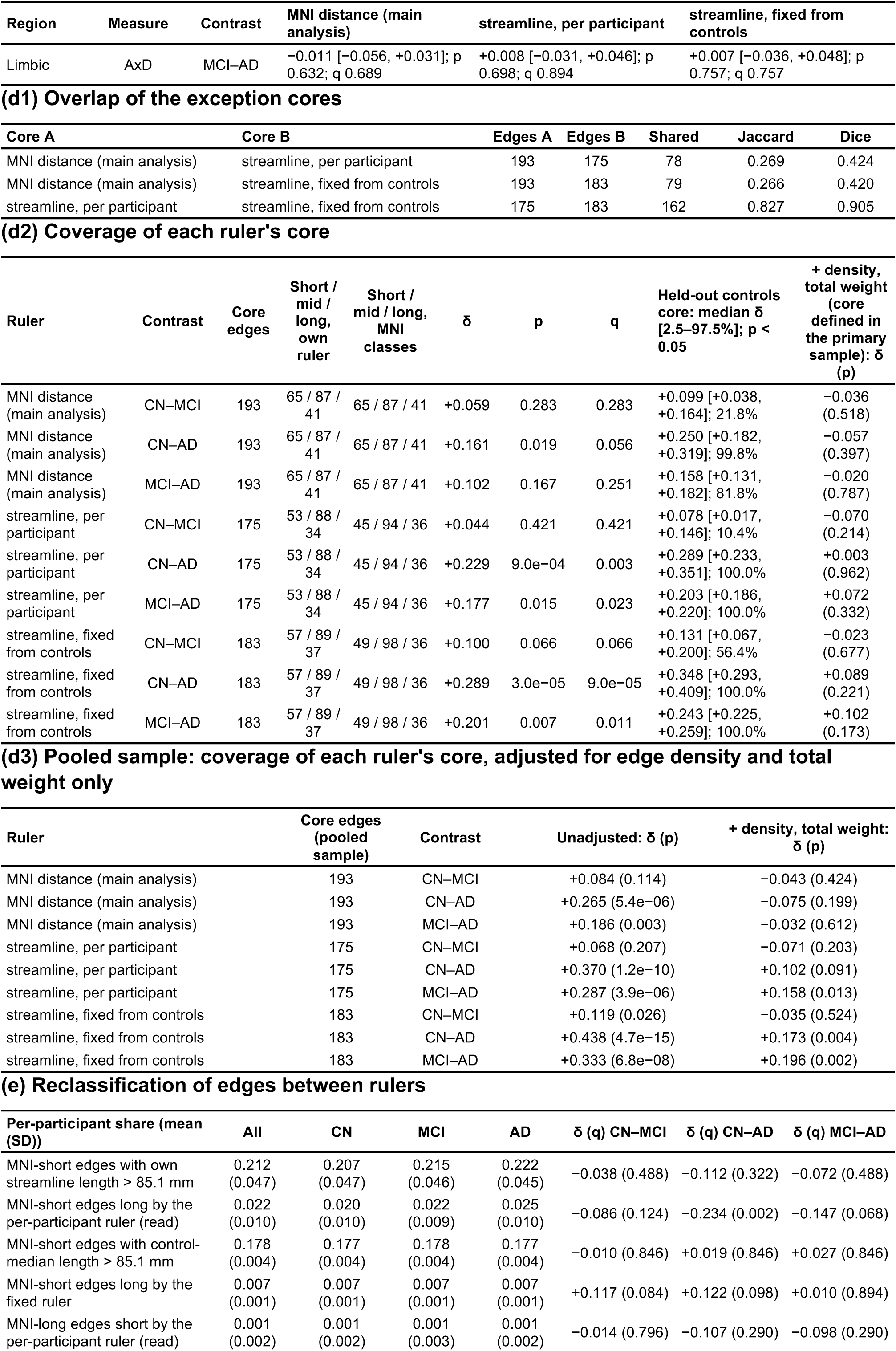
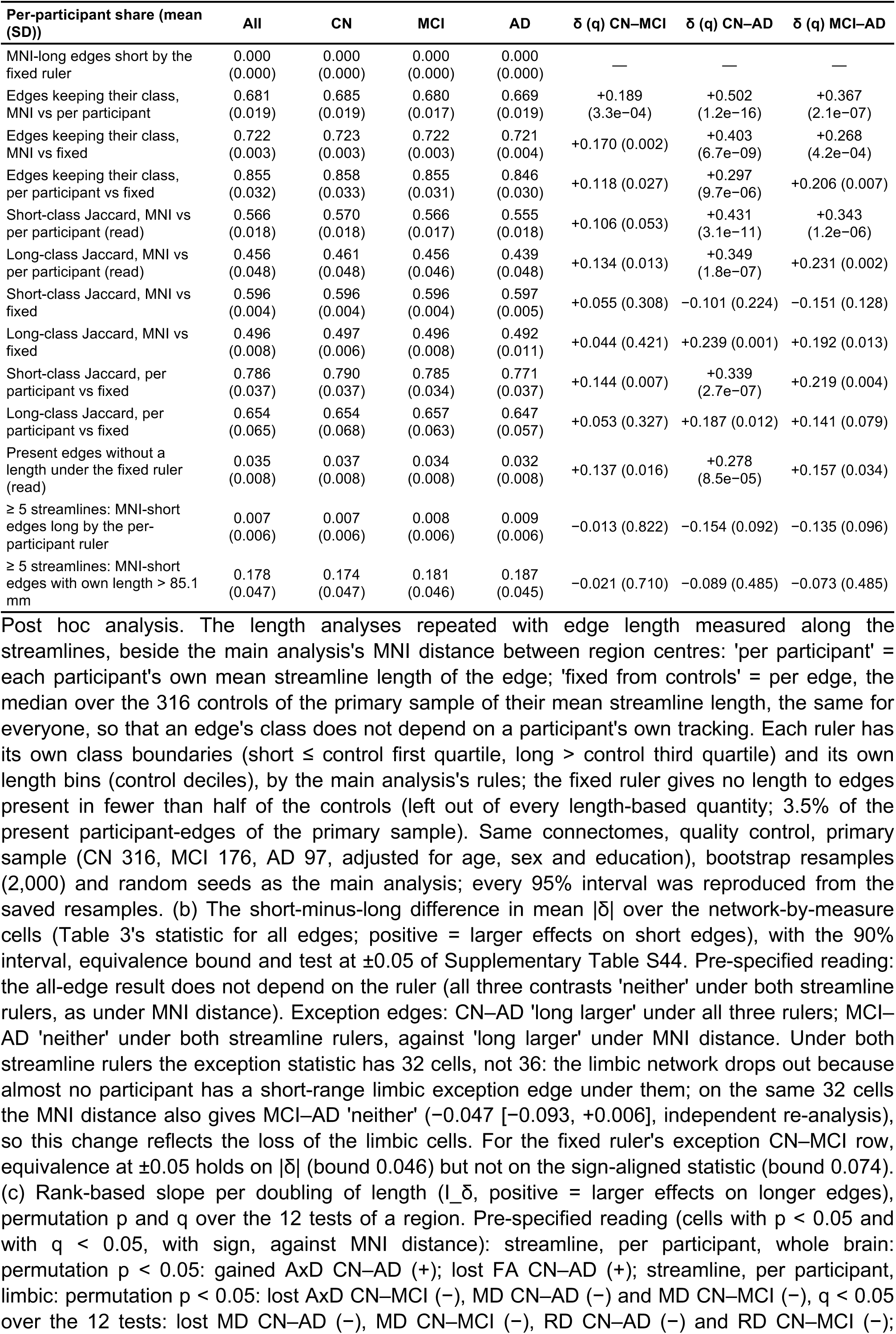
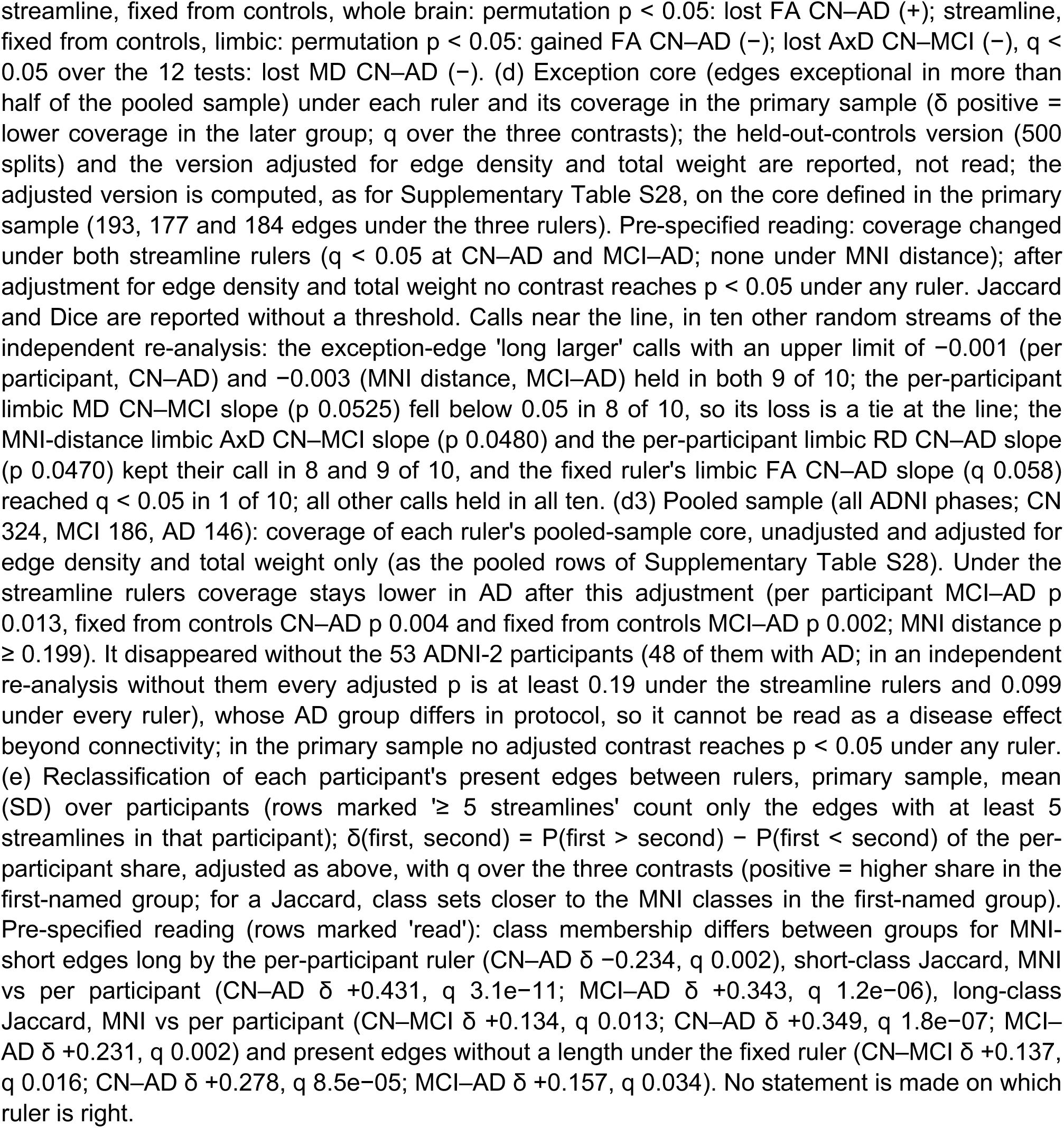
The length analyses with edge length measured along the streamlines.

**Supplementary Table S44.** Equivalence tests of the short-minus-long difference and equivalence bounds of the length slopes.

| **(a) All edges** |  |  |  |  |  |  |  |  |
| **Condition** | **Contrast** | **n** | **Resamples** | **Difference [95% interval]** | **90% interval** | **Bound** | **Within ±0.05** |  |
|---|---|---|---|---|---|---|---|---|
| C0 pooled | CN–MCI | 324/186 | length analysis | +0.002 [−0.020, +0.027] | [−0.016, +0.024] | 0.024 | yes |  |
| C0 pooled | CN–AD | 324/146 | length analysis | −0.018 [−0.037, +0.002] | [−0.034, −0.001] | 0.034 | yes |  |
| C0 pooled | MCI–AD | 186/146 | length analysis | −0.018 [−0.045, +0.009] | [−0.041, +0.004] | 0.041 | yes |  |
| C1 ADNI-3, unadjusted | CN–MCI | 316/176 | group comparison | +0.003 [−0.019, +0.027] | [−0.016, +0.024] | 0.024 | yes |  |
| C1 ADNI-3, unadjusted | CN–AD | 316/97 | group comparison | −0.009 [−0.033, +0.018] | [−0.030, +0.014] | 0.030 | yes |  |
| **Condition** | **Contrast** | **n** | **Resamples** | **Difference [95% interval]** | **90% interval** | **Bound** | **Within ±0.05** |  |
| C1 ADNI-3, unadjusted | MCI–AD | 176/97 | group comparison | −0.010 [−0.041, +0.022] | [−0.036, +0.017] | 0.036 | yes |  |
| C2 primary | CN–MCI | 316/176 | length analysis | +0.002 [−0.022, +0.028] | [−0.018, +0.024] | 0.024 | yes |  |
| C2 primary | CN–AD | 316/97 | length analysis | −0.007 [−0.034, +0.023] | [−0.029, +0.018] | 0.029 | yes |  |
| C2 primary | MCI–AD | 176/97 | length analysis | −0.009 [−0.042, +0.026] | [−0.038, +0.022] | 0.038 | yes |  |
| C3 + vendor ComBat | CN–MCI | 316/176 | group comparison | −0.012 [−0.040, +0.017] | [−0.035, +0.014] | 0.035 | yes |  |
| C3 + vendor ComBat | CN–AD | 316/97 | group comparison | −0.017 [−0.047, +0.015] | [−0.041, +0.010] | 0.041 | yes |  |
| C3 + vendor ComBat | MCI–AD | 176/97 | group comparison | +0.0002 [−0.035, +0.039] | [−0.029, +0.033] | 0.033 | yes |  |
| C4 propensity-matched | CN–MCI | 168/168 | group comparison | +0.001 [−0.027, +0.027] | [−0.022, +0.023] | 0.023 | yes |  |
| C4 propensity-matched | CN–AD | 154/77 | group comparison | −0.005 [−0.035, +0.026] | [−0.031, +0.021] | 0.031 | yes |  |
| C4 propensity-matched | MCI–AD | 142/71 | group comparison | +0.002 [−0.029, +0.037] | [−0.025, +0.031] | 0.031 | yes |  |
| C5 + MTL volume + WMH | CN–MCI | 305/173 | group comparison | +0.003 [−0.024, +0.028] | [−0.020, +0.025] | 0.025 | yes |  |
| C5 + MTL volume + WMH | CN–AD | 305/94 | group comparison | −0.031 [−0.060, +0.001] | [−0.055, −0.005] | 0.055 | not shown |  |
| C5 + MTL volume + WMH | MCI–AD | 173/94 | group comparison | −0.036 [−0.070, +0.0003] | [−0.064, −0.005] | 0.064 | not shown |  |
| C6 consistent edges | CN–MCI | 316/176 | group comparison | +0.001 [−0.024, +0.026] | [−0.019, +0.023] | 0.023 | yes |  |
| C6 consistent edges | CN–AD | 316/97 | group comparison | −0.005 [−0.034, +0.027] | [−0.029, +0.021] | 0.029 | yes |  |
| C6 consistent edges | MCI–AD | 176/97 | group comparison | −0.007 [−0.041, +0.031] | [−0.037, +0.024] | 0.037 | yes |  |
| C7 amyloid-defined groups | CN–MCI | 146/39 | group comparison | −0.036 [−0.082, +0.024] | [−0.073, +0.017] | 0.073 | not shown |  |
| C7 amyloid-defined groups | CN–AD | 146/48 | group comparison | −0.012 [−0.053, +0.040] | [−0.045, +0.034] | 0.045 | yes |  |
| C7 amyloid-defined groups | MCI–AD | 39/48 | group comparison | +0.028 [−0.037, +0.090] | [−0.024, +0.080] | 0.080 | not shown |  |
| C8 Siemens only | CN–MCI | 205/117 | group comparison | −0.005 [−0.038, +0.031] | [−0.033, +0.025] | 0.033 | yes |  |
| C8 Siemens only | CN–AD | 205/56 | group comparison | +0.004 [−0.032, +0.040] | [−0.026, +0.034] | 0.034 | yes |  |
| C8 Siemens only | MCI–AD | 117/56 | group comparison | +0.023 [−0.022, +0.070] | [−0.014, +0.062] | 0.062 | not shown |  |
| C2 + site fixed effects (within site) | CN–MCI | 316/176 | length analysis | −0.009 [−0.039, +0.023] | [−0.034, +0.019] | 0.034 | yes |  |
| C2 + site fixed effects (within site) | CN–AD | 316/97 | length analysis | +0.008 [−0.022, +0.041] | [−0.018, +0.035] | 0.035 | yes |  |
| C2 + site fixed effects (within site) | MCI–AD | 176/97 | length analysis | +0.029 [−0.013, +0.065] | [−0.006, +0.059] | 0.059 | not shown |  |
| **(b) Exception edges** |  |  |  |  |  |  |  |  |
| **Condition** | **Contrast** | **n** | **Resamples** | **Difference [95% interval]** | **90% interval** | **Bound** | **Within ±0.05** |  |
| C0 pooled | CN–MCI | 324/186 | group comparison | −0.031 [−0.065, +0.008] | [−0.060, +0.001] | 0.060 | not shown |  |
| C0 pooled | CN–AD | 324/146 | group comparison | −0.111 [−0.145, −0.074] | [−0.140, −0.080] | 0.140 | not shown |  |
| C0 pooled | MCI–AD | 186/146 | group comparison | −0.083 [−0.122, −0.037] | [−0.114, −0.043] | 0.114 | not shown |  |
| C1 ADNI-3, unadjusted | CN–MCI | 316/176 | group comparison | −0.032 [−0.068, +0.006] | [−0.061, +0.0005] | 0.061 | not shown |  |
| C1 ADNI-3, unadjusted | CN–AD | 316/97 | group comparison | −0.087 [−0.129, −0.045] | [−0.122, −0.053] | 0.122 | not shown |  |
| **Condition** | **Contrast** | **n** | **Resamples** | **Difference [95% interval]** | **90% interval** | **Bound** | **Within ±0.05** |  |
| C1 ADNI-3, unadjusted | MCI–AD | 176/97 | group comparison | −0.065 [−0.115, −0.012] | [−0.107, −0.020] | 0.107 | not shown |  |
| C2 primary | CN–MCI | 316/176 | group comparison | −0.026 [−0.063, +0.014] | [−0.056, +0.007] | 0.056 | not shown |  |
| C2 primary | CN–AD | 316/97 | group comparison | −0.071 [−0.118, −0.029] | [−0.110, −0.037] | 0.110 | not shown |  |
| C2 primary | MCI–AD | 176/97 | group comparison | −0.057 [−0.104, −0.003] | [−0.096, −0.011] | 0.096 | not shown |  |
| C3 + vendor ComBat | CN–MCI | 316/176 | group comparison | −0.032 [−0.072, +0.007] | [−0.065, +0.001] | 0.065 | not shown |  |
| C3 + vendor ComBat | CN–AD | 316/97 | group comparison | −0.068 [−0.115, −0.025] | [−0.107, −0.030] | 0.107 | not shown |  |
| C3 + vendor ComBat | MCI–AD | 176/97 | group comparison | −0.036 [−0.083, +0.014] | [−0.075, +0.008] | 0.075 | not shown |  |
| C4 propensity-matched | CN–MCI | 168/168 | group comparison | −0.019 [−0.057, +0.021] | [−0.049, +0.015] | 0.049 | yes |  |
| C4 propensity-matched | CN–AD | 154/77 | group comparison | −0.080 [−0.127, −0.028] | [−0.120, −0.035] | 0.120 | not shown |  |
| C4 propensity-matched | MCI–AD | 142/71 | group comparison | −0.032 [−0.075, +0.031] | [−0.066, +0.022] | 0.066 | not shown |  |
| C5 + MTL volume + WMH | CN–MCI | 305/173 | group comparison | +0.009 [−0.028, +0.047] | [−0.022, +0.041] | 0.041 | yes |  |
| C5 + MTL volume + WMH | CN–AD | 305/94 | group comparison | −0.016 [−0.059, +0.030] | [−0.053, +0.024] | 0.053 | not shown |  |
| C5 + MTL volume + WMH | MCI–AD | 173/94 | group comparison | −0.029 [−0.083, +0.023] | [−0.074, +0.014] | 0.074 | not shown |  |
| C6 consistent edges | CN–MCI | 316/176 | group comparison | −0.026 [−0.063, +0.014] | [−0.056, +0.007] | 0.056 | not shown |  |
| C6 consistent edges | CN–AD | 316/97 | group comparison | −0.071 [−0.118, −0.029] | [−0.110, −0.037] | 0.110 | not shown |  |
| C6 consistent edges | MCI–AD | 176/97 | group comparison | −0.057 [−0.104, −0.003] | [−0.096, −0.011] | 0.096 | not shown |  |
| C7 amyloid-defined groups | CN–MCI | 146/39 | group comparison | −0.099 [−0.160, −0.004] | [−0.148, −0.017] | 0.148 | not shown |  |
| C7 amyloid-defined groups | CN–AD | 146/48 | group comparison | −0.076 [−0.136, −0.010] | [−0.126, −0.021] | 0.126 | not shown |  |
| C7 amyloid-defined groups | MCI–AD | 39/48 | group comparison | −0.007 [−0.082, +0.084] | [−0.074, +0.069] | 0.074 | not shown |  |
| C8 Siemens only | CN–MCI | 205/117 | group comparison | −0.025 [−0.070, +0.025] | [−0.062, +0.016] | 0.062 | not shown |  |
| C8 Siemens only | CN–AD | 205/56 | group comparison | −0.047 [−0.100, +0.008] | [−0.091, −0.003] | 0.091 | not shown |  |
| C8 Siemens only | MCI–AD | 117/56 | group comparison | −0.024 [−0.079, +0.035] | [−0.068, +0.027] | 0.068 | not shown |  |
| C2 + site fixed effects (within site) | CN–MCI | 316/176 | group comparison | −0.050 [−0.089, −0.009] | [−0.082, −0.016] | 0.082 | not shown |  |
| C2 + site fixed effects (within site) | CN–AD | 316/97 | group comparison | −0.060 [−0.105, −0.016] | [−0.097, −0.023] | 0.097 | not shown |  |
| C2 + site fixed effects (within site) | MCI–AD | 176/97 | group comparison | −0.012 [−0.058, +0.036] | [−0.051, +0.029] | 0.051 | not shown |  |
| **(c) All three contrasts** |  |  |  |  |  |  |  |  |
| **Edges** | **Condition** | **All three within ±0.05** | **Joint bound (largest, contrast)** | **Sign-aligned: all three** | **Sign-aligned joint bound** |  |  |  |
| all edges | C0 pooled | yes | 0.041 (MCI–AD) | yes | 0.041 |  |  |  |
| all edges | C1 ADNI-3, unadjusted | yes | 0.036 (MCI–AD) | yes | 0.036 |  |  |  |
| all edges | C2 primary | yes | 0.038 (MCI–AD) | yes | 0.038 |  |  |  |
| all edges | C3 + vendor ComBat | yes | 0.041 (CN–AD) | yes | 0.043 |  |  |  |
| all edges | C4 propensity-matched | yes | 0.031 (MCI–AD) | yes | 0.033 |  |  |  |
| all edges | C5 + MTL volume + WMH | no | 0.064 (MCI–AD) | no | 0.066 |  |  |  |
| all edges | C6 consistent edges | yes | 0.037 (MCI–AD) | yes | 0.038 |  |  |  |
| all edges | C7 amyloid-defined groups | no | 0.080 (MCI–AD) | no | 0.089 |  |  |  |
| all edges | C8 Siemens only | no | 0.062 (MCI–AD) | no | 0.063 |  |  |  |
| **Edges** | **Condition** | **All three within ±0.05** | **Joint bound (largest, contrast)** | **Sign-aligned: all three** | **Sign-aligned joint bound** |  |  |  |
| all edges | C2 + site fixed effects (within site) | no | 0.059 (MCI–AD) | no | 0.057 |  |  |  |
| exception edges | C0 pooled | no | 0.140 (CN–AD) | no | 0.140 |  |  |  |
| exception edges | C1 ADNI-3, unadjusted | no | 0.122 (CN–AD) | no | 0.126 |  |  |  |
| exception edges | C2 primary | no | 0.110 (CN–AD) | no | 0.115 |  |  |  |
| exception edges | C3 + vendor ComBat | no | 0.107 (CN–AD) | no | 0.111 |  |  |  |
| exception edges | C4 propensity-matched | no | 0.120 (CN–AD) | no | 0.134 |  |  |  |
| exception edges | C5 + MTL volume + WMH | no | 0.074 (MCI–AD) | no | 0.079 |  |  |  |
| exception edges | C6 consistent edges | no | 0.110 (CN–AD) | no | 0.115 |  |  |  |
| exception edges | C7 amyloid-defined groups | no | 0.148 (CN–MCI) | no | 0.188 |  |  |  |
| exception edges | C8 Siemens only | no | 0.091 (CN–AD) | no | 0.095 |  |  |  |
| exception edges | C2 + site fixed effects (within site) | no | 0.097 (CN–AD) | no | 0.105 |  |  |  |
| **(d) Other class boundaries, primary sample (all edges)** |  |  |  |  |  |  |  |  |
| **Boundaries** | **Contrast** | **Difference [95% interval]** | **90% interval** | **Bound** | **Within ±0.05** |  |  |  |
| Terciles | CN–MCI | +0.003 [−0.018, +0.025] | [−0.014, +0.022] | 0.022 | yes |  |  |  |
| Terciles | CN–AD | −0.001 [−0.025, +0.024] | [−0.020, +0.020] | 0.020 | yes |  |  |  |
| Terciles | MCI–AD | −0.003 [−0.032, +0.027] | [−0.028, +0.023] | 0.028 | yes |  |  |  |
| Quintiles | CN–MCI | +0.004 [−0.023, +0.031] | [−0.018, +0.028] | 0.028 | yes |  |  |  |
| Quintiles | CN–AD | −0.005 [−0.033, +0.027] | [−0.030, +0.022] | 0.030 | yes |  |  |  |
| Quintiles | MCI–AD | −0.008 [−0.045, +0.031] | [−0.039, +0.025] | 0.039 | yes |  |  |  |
| Fixed 70 / 140 mm | CN–MCI | +0.118 [+0.072, +0.161] | [+0.077, +0.156] | 0.156 | not shown |  |  |  |
| Fixed 70 / 140 mm | CN–AD | +0.161 [+0.107, +0.215] | [+0.116, +0.205] | 0.205 | not shown |  |  |  |
| Fixed 70 / 140 mm | MCI–AD | +0.065 [−0.009, +0.123] | [+0.002, +0.114] | 0.114 | not shown |  |  |  |
| **(e) Slopes per doubling of length, primary sample** |  |  |  |  |  |  |  |  |
| **Region** | **Measure** | **Contrast** | **I_δ [95% interval]** | **Permutation p** | **90% interval** | **Bound** | **Mean-based I [95% interval]; bound** | **Bound, pooled sample / within site** |
| Whole brain | FA | CN–MCI | +0.021 [−0.009, +0.052] | 0.138 | [−0.004, +0.046] | 0.046 | +0.023 [−0.022, +0.067]; 0.061 | 0.053 / 0.047 |
| Whole brain | FA | CN–AD | +0.038 [+0.003, +0.075] | 0.030 | [+0.009, +0.069] | 0.069 | +0.055 [+0.001, +0.111]; 0.102 | 0.072 / 0.065 |
| Whole brain | FA | MCI–AD | +0.018 [−0.025, +0.059] | 0.398 | [−0.017, +0.053] | 0.053 | +0.032 [−0.029, +0.091]; 0.083 | 0.056 / 0.047 |
| Whole brain | MD | CN–MCI | +0.002 [−0.025, +0.030] | 0.892 | [−0.022, +0.024] | 0.024 | −0.005 [−0.056, +0.049]; 0.049 | 0.020 / 0.028 |
| Whole brain | MD | CN–AD | −0.018 [−0.045, +0.008] | 0.232 | [−0.040, +0.005] | 0.040 | −0.053 [−0.127, +0.018]; 0.112 | 0.029 / 0.080 |
| Whole brain | MD | MCI–AD | −0.022 [−0.056, +0.012] | 0.247 | [−0.0504, +0.007] | 0.0504 | −0.048 [−0.129, +0.032]; 0.119 | 0.039 / 0.106 |
| Whole brain | RD | CN–MCI | −0.005 [−0.034, +0.023] | 0.699 | [−0.029, +0.018] | 0.029 | −0.015 [−0.068, +0.038]; 0.061 | 0.032 / 0.045 |
| Whole brain | RD | CN–AD | −0.024 [−0.050, +0.002] | 0.122 | [−0.045, −0.003] | 0.045 | −0.060 [−0.132, +0.016]; 0.120 | 0.031 / 0.092 |
| Whole brain | RD | MCI–AD | −0.020 [−0.055, +0.013] | 0.310 | [−0.049, +0.009] | 0.049 | −0.044 [−0.126, +0.037]; 0.109 | 0.036 / 0.110 |
| Whole brain | AxD | CN–MCI | +0.015 [−0.011, +0.041] | 0.282 | [−0.007, +0.037] | 0.037 | +0.019 [−0.034, +0.072]; 0.064 | 0.030 / 0.044 |
| Whole brain | AxD | CN–AD | −0.010 [−0.035, +0.017] | 0.531 | [−0.031, +0.012] | 0.031 | −0.032 [−0.102, +0.048]; 0.096 | 0.036 / 0.063 |
| Whole brain | AxD | MCI–AD | −0.017 [−0.052, +0.017] | 0.400 | [−0.047, +0.012] | 0.047 | −0.051 [−0.136, +0.032]; 0.121 | 0.059 / 0.099 |
| Limbic | FA | CN–MCI | −0.008 [−0.036, +0.021] | 0.592 | [−0.033, +0.017] | 0.033 | −0.022 [−0.073, +0.027]; 0.065 | 0.031 / 0.036 |
| Limbic | FA | CN–AD | −0.018 [−0.055, +0.019] | 0.282 | [−0.0501, +0.013] | 0.0501 | −0.067 [−0.141, +0.002]; 0.126 | 0.033 / 0.072 |
| Limbic | FA | MCI–AD | −0.007 [−0.050, +0.038] | 0.749 | [−0.044, +0.030] | 0.044 | −0.045 [−0.122, +0.035]; 0.112 | 0.051 / 0.091 |
| Limbic | MD | CN–MCI | −0.037 [−0.065, −0.011] | 0.004 | [−0.060, −0.015] | 0.060 | −0.096 [−0.154, −0.039]; 0.144 | 0.051 / 0.057 |
| **Region** | **Measure** | **Contrast** | **I_δ [95% interval]** | **Permutation p** | **90% interval** | **Bound** | **Mean-based I [95% interval]; bound** | **Bound, pooled sample / within site** |
| Limbic | MD | CN–AD | −0.041 [−0.070, −0.011] | 0.005 | [−0.065, −0.016] | 0.065 | −0.182 [−0.271, −0.102]; 0.254 | 0.034 / 0.084 |
| Limbic | MD | MCI–AD | −0.017 [−0.056, +0.021] | 0.363 | [−0.048, +0.013] | 0.048 | −0.086 [−0.180, +0.001]; 0.162 | 0.038 / 0.088 |
| Limbic | RD | CN–MCI | −0.036 [−0.063, −0.009] | 0.008 | [−0.059, −0.014] | 0.059 | −0.094 [−0.152, −0.039]; 0.142 | 0.056 / 0.059 |
| Limbic | RD | CN–AD | −0.045 [−0.076, −0.017] | 0.002 | [−0.072, −0.021] | 0.072 | −0.191 [−0.281, −0.112]; 0.264 | 0.039 / 0.096 |
| Limbic | RD | MCI–AD | −0.020 [−0.056, +0.014] | 0.279 | [−0.051, +0.008] | 0.051 | −0.098 [−0.192, −0.006]; 0.176 | 0.034 / 0.100 |
| Limbic | AxD | CN–MCI | −0.031 [−0.062, −0.001] | 0.048 | [−0.058, −0.005] | 0.058 | −0.085 [−0.144, −0.020]; 0.135 | 0.038 / 0.0500 |
| Limbic | AxD | CN–AD | −0.028 [−0.063, +0.006] | 0.128 | [−0.057, +0.0003] | 0.057 | −0.131 [−0.226, −0.034]; 0.208 | 0.027 / 0.066 |
| Limbic | AxD | MCI–AD | −0.011 [−0.056, +0.031] | 0.632 | [−0.048, +0.024] | 0.048 | −0.046 [−0.148, +0.057]; 0.135 | 0.046 / 0.069 |

Post hoc analysis: the margin ±0.05 was chosen after the 95% intervals were known; its justification does not depend on the data: about a third of 0.147, the conventional upper limit of a negligible |δ| (Romano et al., 2006). Short minus long = difference in mean |δ| between short- and long-range edges over the network-by-measure cells (positive = larger effects on short edges; Table 3 = C2 all edges; Supplementary Table S25 for the conditions). 90% interval = 5th–95th percentile of the same 2,000 bootstrap resamples as the published 95% interval (recomputed with the original random seeds; 240 of 240 stored 95% intervals reproduced from the saved resamples). Equivalence test (two one-sided tests at α = 0.05) passes when the 90% interval lies inside (−0.05, +0.05); 'not shown' never means 'not equivalent'. Bound = the larger absolute limit of the 90% interval: the row passes at any margin above it. 'All three' = an intersection–union claim over the three contrasts (each test at α = 0.05, no multiplicity correction); joint bound = the largest of the three bounds. Resamples: 'length analysis' = the bootstrap resamples of the length analysis (Supplementary Table S27), used for the C0 and C2 all-edge rows (as printed in Table 3 and Supplementary Table S25) and for the within-site all-edge rows; 'group comparison' = the resamples of the condition analyses (Supplementary Table S25), used for every other row. Pre-specified reading: Table 3 (primary sample, all edges) is equivalent within ±0.05 in all three contrasts (joint bound 0.038, MCI–AD). All edges: all three within ±0.05 in 6 of 9 conditions (not shown for C5 + MTL volume + WMH, C7 amyloid-defined groups and C8 Siemens only). Exception edges: in none of the 9. Within site (site fixed effects): all three not shown for all edges (joint bound 0.059) or exception edges (0.097). Sign-aligned check (cell = +δ for FA and −δ for MD, RD and AxD, so positive = abnormal in the later group): it differs from the |δ| version in 2 of 54 rows (C4 propensity-matched, exception edges, CN–MCI and C5 + MTL volume + WMH, exception edges, CN–MCI); the reading does not change. The bootstraps resample covariate-adjusted values with the adjustment fitted once on the full sample, so the intervals omit the adjustment's own uncertainty (small at these sample sizes). Which rows differ depends on the random stream: in ten other streams of the independent re-analysis the sign-aligned verdicts of C5 exception edges CN–MCI (bound 0.051) and C7 all edges CN–AD (0.0499) changed in 4 of 10, while the |δ| verdicts and Table 3's rows held in all ten. Mean |δ| is biased upward and not smooth near zero (hence the sign-aligned check); the masking of opposite-signed cells inside one mean is not addressed by either version. (e) Slopes: rank-based I\_δ (change in δ per doubling of length; positive = larger effects on longer edges) and the mean-based slope I (control SD per doubling); bounds only, no margin and no pass or fail; pooled sample (unadjusted) and within site as secondary columns.

**Supplementary Table S45.** Prediction with within-fold vendor harmonisation, a corrected permutation test, a vendor-indicator baseline and Extra Trees.

| **(a) Gain over diagnosis, R<sup>2</sup> (AUC for CDR ≥ 0.5)** |  |  |  |  |  |  |
| **Score** | **n (CN / MCI / AD)** | **C+Dx** | **C+Dx+connectome, Table ~~7~~8 pipeline / ComBat** | **Gain over diagnosis, Table ~~7~~8 pipeline** | **Gain over diagnosis, ComBat** | **Permutation p, Table ~~7~~8's test / corrected** |
|---|---|---|---|---|---|---|
| CDR sum of boxes | 572 (304 / 171 / 97) | 0.647 | 0.642 / 0.639 | −0.005 [−0.028, +0.030] | −0.008 [−0.031, +0.028] | 0.002 / 0.002 |
| ADAS-Cog 13 | 511 (282 / 146 / 83) | 0.659 | 0.652 / 0.650 | −0.006 [−0.032, +0.035] | −0.009 [−0.034, +0.034] | 0.008 / 0.006 |
| Memory composite | 584 (314 / 173 / 97) | 0.627 | 0.620 / 0.612 | −0.007 [−0.025, +0.021] | −0.015 [−0.033, +0.013] | 0.002 / 0.008 |
| Executive composite | 583 (314 / 173 / 96) | 0.352 | 0.342 / 0.345 | −0.010 [−0.035, +0.031] | −0.007 [−0.031, +0.036] | 0.004 / 0.004 |
| MMSE | 582 (313 / 173 / 96) | 0.540 | 0.528 / 0.528 | −0.012 [−0.036, +0.028] | −0.012 [−0.036, +0.030] | 0.004 / 0.006 |
| FAQ | 493 (272 / 136 / 85) | 0.682 | 0.664 / 0.659 | −0.017 [−0.036, +0.016] | −0.023 [−0.041, +0.013] | 0.010 / 0.014 |
| CDR ≥ 0.5 (AUC) | 572 (304 / 171 / 97) | 0.952 | 0.947 / 0.945 | −0.004 [−0.015, +0.005] | −0.006 [−0.017, +0.002] | 0.770 / 0.838 |
| **(b) Gain over covariates alone** |  |  |  |  |  |  |
| **Score** | **Gain over covariates, Table ~~7~~8 pipeline** | **Gain over covariates, ComBat** | **Permutation p, Table ~~7~~8's test / corrected** |  |  |  |
| CDR sum of boxes | +0.203 [+0.125, +0.301] | +0.199 [+0.122, +0.297] | 0.002 / 0.002 |  |  |  |
| ADAS-Cog 13 | +0.222 [+0.139, +0.322] | +0.217 [+0.131, +0.321] | 0.002 / 0.002 |  |  |  |
| Memory composite | +0.168 [+0.117, +0.240] | +0.164 [+0.113, +0.236] | 0.002 / 0.002 |  |  |  |
| Executive composite | +0.098 [+0.051, +0.159] | +0.103 [+0.053, +0.167] | 0.002 / 0.002 |  |  |  |
| MMSE | +0.179 [+0.114, +0.258] | +0.183 [+0.116, +0.263] | 0.002 / 0.002 |  |  |  |
| FAQ | +0.193 [+0.119, +0.289] | +0.201 [+0.124, +0.298] | 0.002 / 0.002 |  |  |  |
| CDR ≥ 0.5 (AUC) | +0.094 [+0.056, +0.140] | +0.090 [+0.052, +0.135] | 0.002 / 0.002 |  |  |  |
| **(c) Within diagnostic groups (C+connectome vs C)** |  |  |  |  |  |  |
| **Score** | **Group** | **n** | **Table ~~7~~8 pipeline** | **ComBat** | **Permutation p, Table ~~7~~8's test / corrected** |  |
| CDR sum of boxes | CN | 304 | +0.010 [−0.032, +0.039] | −0.003 [−0.031, +0.017] | 0.046 / 0.561 |  |
| CDR sum of boxes | MCI | 171 | −0.008 [−0.040, +0.024] | −0.0005 [−0.034, +0.032] | 0.535 / 0.447 |  |
| CDR sum of boxes | AD | 97 | +0.110 [−0.001, +0.237] | +0.114 [+0.001, +0.245] | 0.002 / 0.002 |  |
| ADAS-Cog 13 | CN | 282 | −0.081 [−0.122, −0.015] | −0.096 [−0.140, −0.026] | 0.439 / 0.601 |  |
| ADAS-Cog 13 | MCI | 146 | −0.130 [−0.245, −0.013] | −0.142 [−0.299, −0.003] | 0.559 / 0.752 |  |
| ADAS-Cog 13 | AD | 83 | +0.085 [−0.014, +0.207] | +0.084 [−0.022, +0.199] | 0.004 / 0.004 |  |
| Memory composite | CN | 314 | −0.044 [−0.090, +0.021] | −0.067 [−0.113, −0.0002] | 0.188 / 0.543 |  |
| Memory composite | MCI | 173 | −0.023 [−0.114, +0.095] | −0.048 [−0.125, +0.060] | 0.136 / 0.309 |  |
| Memory composite | AD | 97 | +0.040 [−0.002, +0.198] | +0.081 [−0.003, +0.190] | 0.002 / 0.004 |  |
| Executive composite | CN | 314 | +0.029 [−0.013, +0.078] | +0.034 [−0.014, +0.091] | 0.008 / 0.002 |  |
| Executive composite | MCI | 173 | −0.059 [−0.106, −0.002] | −0.037 [−0.094, +0.022] | 0.609 / 0.158 |  |
| Executive composite | AD | 96 | −0.018 [−0.054, +0.028] | −0.112 [−0.082, +0.022] | 0.385 / 0.932 |  |
| MMSE | CN | 313 | −0.046 [−0.079, +0.003] | −0.037 [−0.075, +0.012] | 0.561 / 0.271 |  |
| MMSE | MCI | 173 | −0.063 [−0.165, +0.038] | −0.104 [−0.260, +0.028] | 0.970 / 1.000 |  |
| MMSE | AD | 96 | +0.049 [−0.025, +0.171] | +0.066 [−0.018, +0.170] | 0.046 / 0.006 |  |
| FAQ | CN | 272 | −0.012 [−0.044, +0.039] | −0.012 [−0.051, +0.040] | 0.325 / 0.275 |  |
| FAQ | MCI | 136 | −0.006 [−0.017, +0.010] | −0.004 [−0.012, +0.006] | 0.635 / 0.671 |  |
| FAQ | AD | 85 | +0.083 [−0.007, +0.180] | +0.067 [−0.021, +0.167] | 0.002 / 0.002 |  |
| CDR ≥ 0.5 (AUC) | CN | 304 | +0.052 [−0.066, +0.252] | −0.011 [−0.088, +0.198] | 0.168 / 0.443 |  |
| CDR ≥ 0.5 (AUC) | MCI | 171 | −0.105 [−0.354, −0.033] | −0.036 [−0.223, +0.051] | 0.780 / 0.445 |  |
| **(d) Vendor-indicator baseline (raw features)** |  |  |  |  |  |  |
| **Score** | **C+Dx** | **C+Dx+V** | **Gain of V over C+Dx** | **C+Dx+V+connectome** | **Gain over C+Dx+V** | **Permutation p (corrected)** |
| CDR sum of boxes | 0.647 | 0.644 | −0.003 [−0.003, −0.002] | 0.641 | −0.004 [−0.025, +0.033] | 0.002 |
| ADAS-Cog 13 | 0.659 | 0.659 | +0.0002 [−0.005, +0.006] | 0.651 | −0.008 [−0.035, +0.032] | 0.006 |
| Memory composite | 0.627 | 0.634 | +0.007 [−0.002, +0.016] | 0.623 | −0.011 [−0.027, +0.017] | 0.004 |
| **Score** | **C+Dx** | **C+Dx+V** | **Gain of V over C+Dx** | **C+Dx+V+connectome** | **Gain over C+Dx+V** | **Permutation p (corrected)** |
| Executive composite | 0.352 | 0.351 | −0.002 [−0.008, +0.006] | 0.342 | −0.009 [−0.034, +0.030] | 0.004 |
| MMSE | 0.540 | 0.542 | +0.002 [−0.004, +0.009] | 0.532 | −0.010 [−0.034, +0.027] | 0.004 |
| FAQ | 0.682 | 0.681 | −0.001 [−0.004, +0.003] | 0.662 | −0.018 [−0.037, +0.017] | 0.018 |
| CDR ≥ 0.5 (AUC) | 0.952 | 0.956 | +0.004 [−0.004, +0.011] | 0.948 | −0.008 [−0.019, +0.002] | 0.884 |
| **(e) Extra Trees on the same folds** |  |  |  |  |  |  |
| **Score** | **Ridge C+Dx** | **Extra Trees C+Dx** | **Extra Trees C+Dx+connectome [repeats 2.5–97.5%]** | **Best baseline** | **Gain over the best baseline** | **Gain over Extra Trees C+Dx** |
| CDR sum of boxes | 0.647 | 0.582 | 0.664 [0.647, 0.673] | ridge C+Dx | +0.016 [−0.024, +0.063] | +0.081 [+0.035, +0.123] |
| ADAS-Cog 13 | 0.659 | 0.599 | 0.681 [0.673, 0.689] | ridge C+Dx | +0.023 [−0.006, +0.056] | +0.082 [+0.043, +0.117] |
| Memory composite | 0.627 | 0.581 | 0.623 [0.616, 0.631] | ridge C+Dx | −0.004 [−0.024, +0.022] | +0.042 [+0.020, +0.067] |
| Executive composite | 0.352 | 0.321 | 0.378 [0.359, 0.391] | ridge C+Dx | +0.026 [−0.003, +0.064] | +0.057 [+0.022, +0.096] |
| MMSE | 0.540 | 0.495 | 0.572 [0.551, 0.588] | ridge C+Dx | +0.032 [−0.010, +0.080] | +0.077 [+0.023, +0.126] |
| FAQ | 0.682 | 0.616 | 0.696 [0.683, 0.708] | ridge C+Dx | +0.014 [−0.020, +0.060] | +0.080 [+0.047, +0.113] |
| CDR ≥ 0.5 (AUC) | 0.952 | 0.954 | 0.960 [0.956, 0.963] | Extra Trees C+Dx | +0.006 [−0.005, +0.017] | +0.006 [−0.005, +0.017] |

Post hoc analysis of Table ~~7~~8 (primary sample, the participants with each score; 5-fold cross-validation repeated 20 times with the folds of Table ~~7~~8). Gain = mean over the repeats of the paired difference in out-of-sample R<sup>2</sup> (AUC for CDR ≥ 0.5); 95% intervals from 2,000 participant resamples of the repeat-averaged out-of-fold predictions, the same resamples as the Table ~~7~~8 interval of the same comparison; intervals are not adjusted for the four primary scores (CDR sum of boxes, ADAS-Cog 13, memory and executive composites). C = age, sex, education; Dx = MCI and AD indicators; V = GE and Philips indicators; connectome = the 108 features of the four families. 'Table ~~7~~8 pipeline' = the models of Table ~~7~~8, with unharmonised features (the same numbers); 'ComBat' = vendor ComBat fitted inside every training fold (diagnosis, sex, age and education protected in every model) and applied to the held-out fold; on one fold the held-out transform matched the library's own fit to 2e−14 of a feature's SD, and no feature was left unharmonised in any training fold. Permutation p: Table ~~7~~8's test (no vendor term) and the corrected Freedman–Lane test (vendor in the reduced model; shuffles within vendor × diagnosis, or within vendor inside a group; the whole impute → ComBat → scale → ridge pipeline repeated in every permutation; 500 permutations, smallest possible p 0.002); p < 0.05 is read only as 'the connectome carried information beyond the smaller model', not as better prediction. Pre-specified readings. (a) Every interval of the four primary scores includes zero, so Table ~~7~~8's conclusion holds under within-fold harmonisation. Not every continuous score has a corrected p ≤ 0.010 (FAQ 0.014 with 500 permutations; with 2,000 permutations in an independent re-analysis with separately written code, 0.020, exact 95% interval 0.014–0.027, and the other continuous scores ≤ 0.0045). (b) All four primary lower limits lie above zero: the gain over covariates alone holds. (c) Within groups, intervals that exclude zero with ComBat: CDR sum of boxes in AD (above zero), ADAS-Cog 13 in CN (below zero), ADAS-Cog 13 in MCI (below zero) and the memory composite in CN (below zero); verdicts that differ from the Table ~~7~~8 pipeline: CDR sum of boxes in AD (includes zero → above zero), the memory composite in CN (includes zero → below zero), the executive composite in MCI (below zero → includes zero) and CDR ≥ 0.5 in MCI (below zero → includes zero). When the re-analysis recomputed each interval under 200 other bootstrap seeds, two changes held: the executive composite in MCI (Table ~~7~~8 pipeline 'below zero' in 88% of seeds, ComBat 'includes zero' in 100%) and CDR ≥ 0.5 in MCI (100% and 100%). For CDR sum of boxes in AD, the memory composite in CN and ADAS-Cog 13 in MCI an interval end touches zero, so the verdict depends on the seed (the run's verdict held in 28% of seeds for the Table ~~7~~8 pipeline interval of CDR sum of boxes in AD, 12% for the ComBat interval of the memory composite in CN and 52% for the ComBat interval of ADAS-Cog 13 in MCI); the gains themselves barely move between the pipelines. (d) Vendor indicators as a baseline: no primary interval of the connectome over C+Dx+V lies above zero; the vendor indicators changed prediction (interval excluding zero) only for CDR sum of boxes (−0.003 of R<sup>2</sup>), from two penalised indicators. (e) Extra Trees on the same folds (500 trees, minimum leaf 5, a third of the features per split; not tuned; ComBat features); best baseline = the higher mean of ridge C+Dx and Extra Trees C+Dx; no interval of the gain over the best baseline lies above zero, so a non-linear learner on the same folds did not improve prediction beyond it. The interval resamples the out-of-fold predictions without refitting, as in Table ~~7~~8, so it omits training-set variability and is likely too narrow; the mean gain can lie outside it where per-repeat predictions are unstable (executive composite in AD, ComBat).

**Supplementary Table S46.**
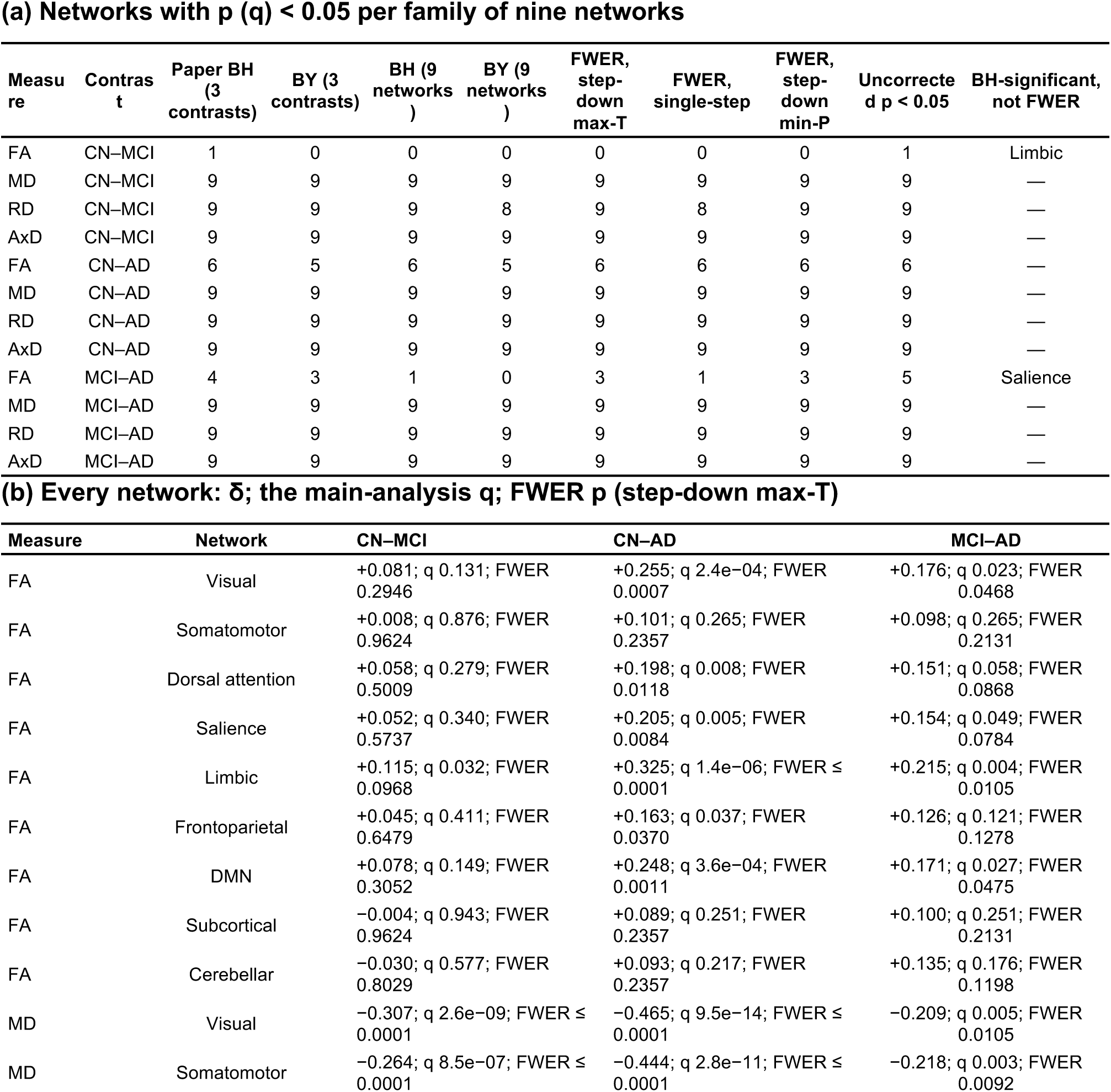
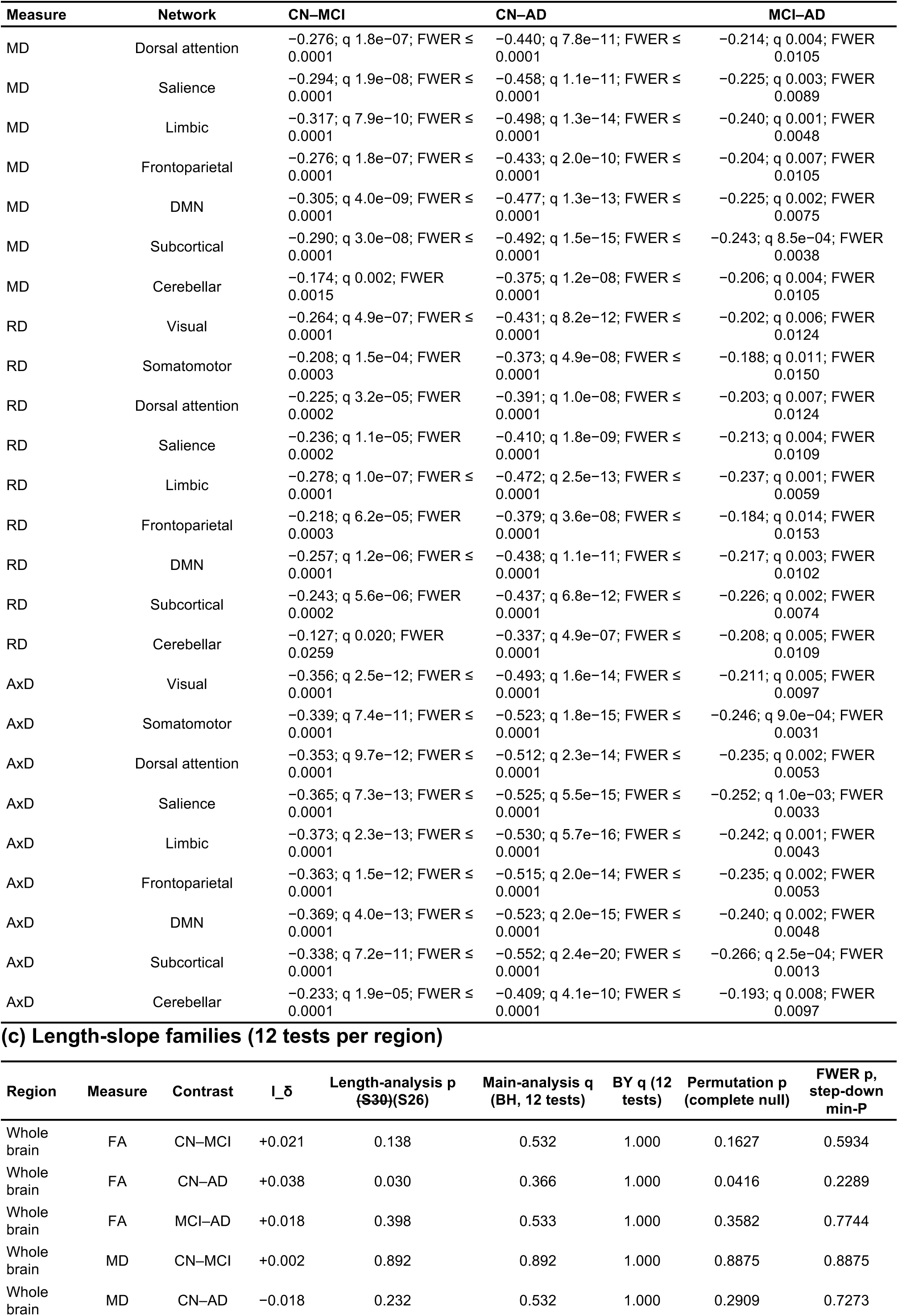
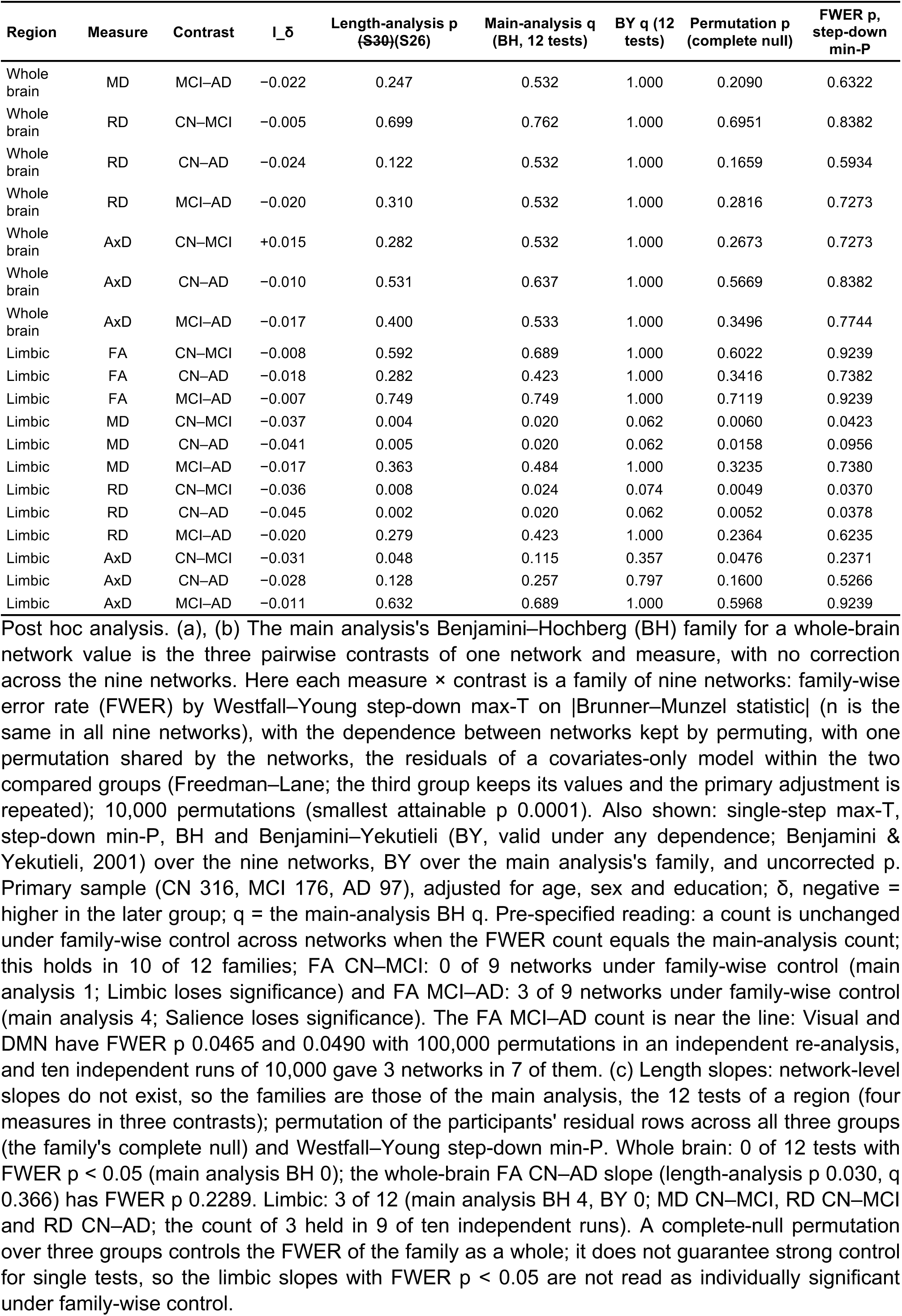
Family-wise error control across networks and across the length-slope tests.

| **(a) Networks with p (q) < 0.05 per family of nine networks** |  |  |  |  |  |  |  |  |  |  |
| **Measure** | **Contrast** | **Paper BH (3 contrasts)** | **BY (3 contrasts)** | **BH (9 networks)** | **BY (9 networks)** | **FWER, step-down max-T** | **FWER, single-step** | **FWER, step-down min-P** | **Uncorrected p < 0.05** | **BH-significant, not FWER** |
|---|---|---|---|---|---|---|---|---|---|---|
| FA | CN–MCI | 1 | 0 | 0 | 0 | 0 | 0 | 0 | 1 | Limbic |
| MD | CN–MCI | 9 | 9 | 9 | 9 | 9 | 9 | 9 | 9 | — |
| RD | CN–MCI | 9 | 9 | 9 | 8 | 9 | 8 | 9 | 9 | — |
| AxD | CN–MCI | 9 | 9 | 9 | 9 | 9 | 9 | 9 | 9 | — |
| FA | CN–AD | 6 | 5 | 6 | 5 | 6 | 6 | 6 | 6 | — |
| MD | CN–AD | 9 | 9 | 9 | 9 | 9 | 9 | 9 | 9 | — |
| RD | CN–AD | 9 | 9 | 9 | 9 | 9 | 9 | 9 | 9 | — |
| AxD | CN–AD | 9 | 9 | 9 | 9 | 9 | 9 | 9 | 9 | — |
| FA | MCI–AD | 4 | 3 | 1 | 0 | 3 | 1 | 3 | 5 | Salience |
| MD | MCI–AD | 9 | 9 | 9 | 9 | 9 | 9 | 9 | 9 | — |
| RD | MCI–AD | 9 | 9 | 9 | 9 | 9 | 9 | 9 | 9 | — |
| AxD | MCI–AD | 9 | 9 | 9 | 9 | 9 | 9 | 9 | 9 | — |
| **(b) Every network: δ; the main-analysis q; FWER p (step-down max-T)** |  |  |  |  |  |  |  |  |  |  |
| **Measure** | **Network** | **CN–MCI** | **CN–AD** | **MCI–AD** |  |  |  |  |  |  |
| FA | Visual | +0.081; q 0.131; FWER 0.2946 | +0.255; q 2.4e−04; FWER 0.0007 | +0.176; q 0.023; FWER 0.0468 |  |  |  |  |  |  |
| FA | Somatomotor | +0.008; q 0.876; FWER 0.9624 | +0.101; q 0.265; FWER 0.2357 | +0.098; q 0.265; FWER 0.2131 |  |  |  |  |  |  |
| FA | Dorsal attention | +0.058; q 0.279; FWER 0.5009 | +0.198; q 0.008; FWER 0.0118 | +0.151; q 0.058; FWER 0.0868 |  |  |  |  |  |  |
| FA | Salience | +0.052; q 0.340; FWER 0.5737 | +0.205; q 0.005; FWER 0.0084 | +0.154; q 0.049; FWER 0.0784 |  |  |  |  |  |  |
| FA | Limbic | +0.115; q 0.032; FWER 0.0968 | +0.325; q 1.4e−06; FWER ≤ 0.0001 | +0.215; q 0.004; FWER 0.0105 |  |  |  |  |  |  |
| FA | Frontoparietal | +0.045; q 0.411; FWER 0.6479 | +0.163; q 0.037; FWER 0.0370 | +0.126; q 0.121; FWER 0.1278 |  |  |  |  |  |  |
| FA | DMN | +0.078; q 0.149; FWER 0.3052 | +0.248; q 3.6e−04; FWER 0.0011 | +0.171; q 0.027; FWER 0.0475 |  |  |  |  |  |  |
| FA | Subcortical | −0.004; q 0.943; FWER 0.9624 | +0.089; q 0.251; FWER 0.2357 | +0.100; q 0.251; FWER 0.2131 |  |  |  |  |  |  |
| FA | Cerebellar | −0.030; q 0.577; FWER 0.8029 | +0.093; q 0.217; FWER 0.2357 | +0.135; q 0.176; FWER 0.1198 |  |  |  |  |  |  |
| MD | Visual | −0.307; q 2.6e−09; FWER ≤ 0.0001 | −0.465; q 9.5e−14; FWER ≤ 0.0001 | −0.209; q 0.005; FWER 0.0105 |  |  |  |  |  |  |
| MD | Somatomotor | −0.264; q 8.5e−07; FWER ≤ 0.0001 | −0.444; q 2.8e−11; FWER ≤ 0.0001 | −0.218; q 0.003; FWER 0.0092 |  |  |  |  |  |  |
| **Measure** | **Network** | **CN–MCI** | **CN–AD** | **MCI–AD** |  |  |  |  |  |  |
| MD | Dorsal attention | −0.276; q 1.8e−07; FWER ≤ 0.0001 | −0.440; q 7.8e−11; FWER ≤ 0.0001 | −0.214; q 0.004; FWER 0.0105 |  |  |  |  |  |  |
| MD | Salience | −0.294; q 1.9e−08; FWER ≤ 0.0001 | −0.458; q 1.1e−11; FWER ≤ 0.0001 | −0.225; q 0.003; FWER 0.0089 |  |  |  |  |  |  |
| MD | Limbic | −0.317; q 7.9e−10; FWER ≤ 0.0001 | −0.498; q 1.3e−14; FWER ≤ 0.0001 | −0.240; q 0.001; FWER 0.0048 |  |  |  |  |  |  |
| MD | Frontoparietal | −0.276; q 1.8e−07; FWER ≤ 0.0001 | −0.433; q 2.0e−10; FWER ≤ 0.0001 | −0.204; q 0.007; FWER 0.0105 |  |  |  |  |  |  |
| MD | DMN | −0.305; q 4.0e−09; FWER ≤ 0.0001 | −0.477; q 1.3e−13; FWER ≤ 0.0001 | −0.225; q 0.002; FWER 0.0075 |  |  |  |  |  |  |
| MD | Subcortical | −0.290; q 3.0e−08; FWER ≤ 0.0001 | −0.492; q 1.5e−15; FWER ≤ 0.0001 | −0.243; q 8.5e−04; FWER 0.0038 |  |  |  |  |  |  |
| MD | Cerebellar | −0.174; q 0.002; FWER 0.0015 | −0.375; q 1.2e−08; FWER ≤ 0.0001 | −0.206; q 0.004; FWER 0.0105 |  |  |  |  |  |  |
| RD | Visual | −0.264; q 4.9e−07; FWER ≤ 0.0001 | −0.431; q 8.2e−12; FWER ≤ 0.0001 | −0.202; q 0.006; FWER 0.0124 |  |  |  |  |  |  |
| RD | Somatomotor | −0.208; q 1.5e−04; FWER 0.0003 | −0.373; q 4.9e−08; FWER ≤ 0.0001 | −0.188; q 0.011; FWER 0.0150 |  |  |  |  |  |  |
| RD | Dorsal attention | −0.225; q 3.2e−05; FWER 0.0002 | −0.391; q 1.0e−08; FWER ≤ 0.0001 | −0.203; q 0.007; FWER 0.0124 |  |  |  |  |  |  |
| RD | Salience | −0.236; q 1.1e−05; FWER 0.0002 | −0.410; q 1.8e−09; FWER ≤ 0.0001 | −0.213; q 0.004; FWER 0.0109 |  |  |  |  |  |  |
| RD | Limbic | −0.278; q 1.0e−07; FWER ≤ 0.0001 | −0.472; q 2.5e−13; FWER ≤ 0.0001 | −0.237; q 0.001; FWER 0.0059 |  |  |  |  |  |  |
| RD | Frontoparietal | −0.218; q 6.2e−05; FWER 0.0003 | −0.379; q 3.6e−08; FWER ≤ 0.0001 | −0.184; q 0.014; FWER 0.0153 |  |  |  |  |  |  |
| RD | DMN | −0.257; q 1.2e−06; FWER ≤ 0.0001 | −0.438; q 1.1e−11; FWER ≤ 0.0001 | −0.217; q 0.003; FWER 0.0102 |  |  |  |  |  |  |
| RD | Subcortical | −0.243; q 5.6e−06; FWER 0.0002 | −0.437; q 6.8e−12; FWER ≤ 0.0001 | −0.226; q 0.002; FWER 0.0074 |  |  |  |  |  |  |
| RD | Cerebellar | −0.127; q 0.020; FWER 0.0259 | −0.337; q 4.9e−07; FWER ≤ 0.0001 | −0.208; q 0.005; FWER 0.0109 |  |  |  |  |  |  |
| AxD | Visual | −0.356; q 2.5e−12; FWER ≤ 0.0001 | −0.493; q 1.6e−14; FWER ≤ 0.0001 | −0.211; q 0.005; FWER 0.0097 |  |  |  |  |  |  |
| AxD | Somatomotor | −0.339; q 7.4e−11; FWER ≤ 0.0001 | −0.523; q 1.8e−15; FWER ≤ 0.0001 | −0.246; q 9.0e−04; FWER 0.0031 |  |  |  |  |  |  |
| AxD | Dorsal attention | −0.353; q 9.7e−12; FWER ≤ 0.0001 | −0.512; q 2.3e−14; FWER ≤ 0.0001 | −0.235; q 0.002; FWER 0.0053 |  |  |  |  |  |  |
| AxD | Salience | −0.365; q 7.3e−13; FWER ≤ 0.0001 | −0.525; q 5.5e−15; FWER ≤ 0.0001 | −0.252; q 1.0e−03; FWER 0.0033 |  |  |  |  |  |  |
| AxD | Limbic | −0.373; q 2.3e−13; FWER ≤ 0.0001 | −0.530; q 5.7e−16; FWER ≤ 0.0001 | −0.242; q 0.001; FWER 0.0043 |  |  |  |  |  |  |
| AxD | Frontoparietal | −0.363; q 1.5e−12; FWER ≤ 0.0001 | −0.515; q 2.0e−14; FWER ≤ 0.0001 | −0.235; q 0.002; FWER 0.0053 |  |  |  |  |  |  |
| AxD | DMN | −0.369; q 4.0e−13; FWER ≤ 0.0001 | −0.523; q 2.0e−15; FWER ≤ 0.0001 | −0.240; q 0.002; FWER 0.0048 |  |  |  |  |  |  |
| AxD | Subcortical | −0.338; q 7.2e−11; FWER ≤ 0.0001 | −0.552; q 2.4e−20; FWER ≤ 0.0001 | −0.266; q 2.5e−04; FWER 0.0013 |  |  |  |  |  |  |
| AxD | Cerebellar | −0.233; q 1.9e−05; FWER ≤ 0.0001 | −0.409; q 4.1e−10; FWER ≤ 0.0001 | −0.193; q 0.008; FWER 0.0097 |  |  |  |  |  |  |
| **(c) Length-slope families (12 tests per region)** |  |  |  |  |  |  |  |  |  |  |
| **Region** | **Measure** | **Contrast** | **I_δ** | **Length-analysis p ~~(S30)~~(S26)** | **Main-analysis q (BH, 12 tests)** | **BY q (12 tests)** | **Permutation p (complete null)** | **FWER p, step-down min-P** |  |  |
| Whole brain | FA | CN–MCI | +0.021 | 0.138 | 0.532 | 1.000 | 0.1627 | 0.5934 |  |  |
| Whole brain | FA | CN–AD | +0.038 | 0.030 | 0.366 | 1.000 | 0.0416 | 0.2289 |  |  |
| Whole brain | FA | MCI–AD | +0.018 | 0.398 | 0.533 | 1.000 | 0.3582 | 0.7744 |  |  |
| Whole brain | MD | CN–MCI | +0.002 | 0.892 | 0.892 | 1.000 | 0.8875 | 0.8875 |  |  |
| Whole brain | MD | CN–AD | −0.018 | 0.232 | 0.532 | 1.000 | 0.2909 | 0.7273 |  |  |
| **Region** | **Measure** | **Contrast** | **I_δ** | **Length-analysis p ~~(S30)~~(S26)** | **Main-analysis q (BH, 12 tests)** | **BY q (12 tests)** | **Permutation p (complete null)** | **FWER p, step-down min-P** |  |  |
| Whole brain | MD | MCI–AD | −0.022 | 0.247 | 0.532 | 1.000 | 0.2090 | 0.6322 |  |  |
| Whole brain | RD | CN–MCI | −0.005 | 0.699 | 0.762 | 1.000 | 0.6951 | 0.8382 |  |  |
| Whole brain | RD | CN–AD | −0.024 | 0.122 | 0.532 | 1.000 | 0.1659 | 0.5934 |  |  |
| Whole brain | RD | MCI–AD | −0.020 | 0.310 | 0.532 | 1.000 | 0.2816 | 0.7273 |  |  |
| Whole brain | AxD | CN–MCI | +0.015 | 0.282 | 0.532 | 1.000 | 0.2673 | 0.7273 |  |  |
| Whole brain | AxD | CN–AD | −0.010 | 0.531 | 0.637 | 1.000 | 0.5669 | 0.8382 |  |  |
| Whole brain | AxD | MCI–AD | −0.017 | 0.400 | 0.533 | 1.000 | 0.3496 | 0.7744 |  |  |
| Limbic | FA | CN–MCI | −0.008 | 0.592 | 0.689 | 1.000 | 0.6022 | 0.9239 |  |  |
| Limbic | FA | CN–AD | −0.018 | 0.282 | 0.423 | 1.000 | 0.3416 | 0.7382 |  |  |
| Limbic | FA | MCI–AD | −0.007 | 0.749 | 0.749 | 1.000 | 0.7119 | 0.9239 |  |  |
| Limbic | MD | CN–MCI | −0.037 | 0.004 | 0.020 | 0.062 | 0.0060 | 0.0423 |  |  |
| Limbic | MD | CN–AD | −0.041 | 0.005 | 0.020 | 0.062 | 0.0158 | 0.0956 |  |  |
| Limbic | MD | MCI–AD | −0.017 | 0.363 | 0.484 | 1.000 | 0.3235 | 0.7380 |  |  |
| Limbic | RD | CN–MCI | −0.036 | 0.008 | 0.024 | 0.074 | 0.0049 | 0.0370 |  |  |
| Limbic | RD | CN–AD | −0.045 | 0.002 | 0.020 | 0.062 | 0.0052 | 0.0378 |  |  |
| Limbic | RD | MCI–AD | −0.020 | 0.279 | 0.423 | 1.000 | 0.2364 | 0.6235 |  |  |
| Limbic | AxD | CN–MCI | −0.031 | 0.048 | 0.115 | 0.357 | 0.0476 | 0.2371 |  |  |
| Limbic | AxD | CN–AD | −0.028 | 0.128 | 0.257 | 0.797 | 0.1600 | 0.5266 |  |  |
| Limbic | AxD | MCI–AD | −0.011 | 0.632 | 0.689 | 1.000 | 0.5968 | 0.9239 |  |  |

Post hoc analysis. (a), (b) The main analysis's Benjamini–Hochberg (BH) family for a whole-brain network value is the three pairwise contrasts of one network and measure, with no correction across the nine networks. Here each measure × contrast is a family of nine networks: family-wise error rate (FWER) by Westfall–Young step-down max-T on |Brunner–Munzel statistic| (n is the same in all nine networks), with the dependence between networks kept by permuting, with one permutation shared by the networks, the residuals of a covariates-only model within the two compared groups (Freedman–Lane; the third group keeps its values and the primary adjustment is repeated); 10,000 permutations (smallest attainable p 0.0001). Also shown: single-step max-T, step-down min-P, BH and Benjamini–Yekutieli (BY, valid under any dependence; Benjamini & Yekutieli, 2001) over the nine networks, BY over the main analysis's family, and uncorrected p. Primary sample (CN 316, MCI 176, AD 97), adjusted for age, sex and education; δ, negative = higher in the later group; q = the main-analysis BH q. Pre-specified reading: a count is unchanged under family-wise control across networks when the FWER count equals the main-analysis count; this holds in 10 of 12 families; FA CN–MCI: 0 of 9 networks under family-wise control (main analysis 1; Limbic loses significance) and FA MCI–AD: 3 of 9 networks under family-wise control (main analysis 4; Salience loses significance). The FA MCI–AD count is near the line: Visual and DMN have FWER p 0.0465 and 0.0490 with 100,000 permutations in an independent re-analysis, and ten independent runs of 10,000 gave 3 networks in 7 of them. (c) Length slopes: network-level slopes do not exist, so the families are those of the main analysis, the 12 tests of a region (four measures in three contrasts); permutation of the participants' residual rows across all three groups (the family's complete null) and Westfall–Young step-down min-P. Whole brain: 0 of 12 tests with FWER p < 0.05 (main analysis BH 0); the whole-brain FA CN–AD slope (length-analysis p 0.030, q 0.366) has FWER p 0.2289. Limbic: 3 of 12 (main analysis BH 4, BY 0; MD CN–MCI, RD CN–MCI and RD CN–AD; the count of 3 held in 9 of ten independent runs). A complete-null permutation over three groups controls the FWER of the family as a whole; it does not guarantee strong control for single tests, so the limbic slopes with FWER p < 0.05 are not read as individually significant under family-wise control.

**Supplementary Table S47.** Tract-segment control for partial volume with cerebrospinal fluid and grey matter.

| **(a) Reproduction: networks with q < 0.05 out of nine, usual sampling / paper** |  |  |  |  |  |
| **Measure** | **CN–MCI** | **CN–AD** | **MCI–AD** |  |  |
|---|---|---|---|---|---|
| FA | 1 / 1 | 6 / 6 | 3 / 4 |  |  |
| MD | 9 / 9 | 9 / 9 | 9 / 9 |  |  |
| RD | 9 / 9 | 9 / 9 | 9 / 9 |  |  |
| AxD | 9 / 9 | 9 / 9 | 9 / 9 |  |  |
| **(b) Retained share under restricted sampling** |  |  |  |  |  |
| **Measure** | **Contrast** | **Networks q < 0.05, usual / restricted** | **Retained share ρ [95% interval]** | **Reading (pre-specified rule)** | **ρ against usual sampling without interpolation [95% interval]** |
| FA | CN–MCI | 1 / 0 | 0.84 [0.32, 1.09] | not settled | 0.90 [0.42, 1.21] |
| FA | CN–AD | 6 / 6 | 0.88 [0.63, 1.07] | not settled | 0.92 [0.68, 1.13] |
| FA | MCI–AD | 3 / 6 | 1.10 [0.83, 1.70] | holds under white-matter-restricted sampling | 1.12 [0.85, 1.75] |
| MD | CN–MCI | 9 / 8 | 0.75 [0.56, 0.89] | not settled | 0.78 [0.60, 0.92] |
| MD | CN–AD | 9 / 9 | 0.84 [0.72, 0.94] | not settled | 0.87 [0.75, 0.96] |
| MD | MCI–AD | 9 / 9 | 0.96 [0.67, 1.33] | not settled | 0.99 [0.72, 1.38] |
| RD | CN–MCI | 9 / 8 | 0.62 [0.33, 0.80] | not settled (upper bound at the 0.80 threshold) | 0.67 [0.40, 0.85] |
| RD | CN–AD | 9 / 9 | 0.79 [0.64, 0.92] | not settled | 0.83 [0.68, 0.95] |
| RD | MCI–AD | 9 / 9 | 1.00 [0.69, 1.47] | not settled | 1.03 [0.74, 1.54] |
| AxD | CN–MCI | 9 / 8 | 0.85 [0.72, 0.96] | not settled | 0.86 [0.74, 0.97] |
| AxD | CN–AD | 9 / 9 | 0.84 [0.73, 0.93] | not settled | 0.86 [0.75, 0.94] |
| AxD | MCI–AD | 9 / 9 | 0.84 [0.51, 1.07] | not settled | 0.86 [0.55, 1.10] |
| **(c) δ under usual / restricted sampling per network** |  |  |  |  |  |
| **Measure** | **Network** | **CN–MCI** | **CN–AD** | **MCI–AD** |  |
| FA | Visual | +0.080 / +0.008 | +0.245* / +0.194* | +0.170* / +0.195* |  |
| FA | Somatomotor | +0.011 / −0.058 | +0.095 / +0.058 | +0.086 / +0.118 |  |
| FA | Dorsal attention | +0.069 / +0.009 | +0.204* / +0.193* | +0.145 / +0.199* |  |
| FA | Salience | +0.058 / +0.004 | +0.190* / +0.156* | +0.134 / +0.155* |  |
| FA | Limbic | +0.124* / +0.105 | +0.328* / +0.304* | +0.215* / +0.213* |  |
| FA | Frontoparietal | +0.061 / −0.006 | +0.179* / +0.151* | +0.123 / +0.164* |  |
| FA | DMN | +0.085 / +0.036 | +0.240* / +0.217* | +0.160* / +0.192* |  |
| FA | Subcortical | −0.011 / −0.056 | +0.075 / +0.076 | +0.092 / +0.137 |  |
| FA | Cerebellar | −0.019 / −0.016 | +0.111 / +0.125 | +0.140 / +0.143 |  |
| MD | Visual | −0.308* / −0.201* | −0.461* / −0.381* | −0.206* / −0.221* |  |
| MD | Somatomotor | −0.266* / −0.197* | −0.437* / −0.365* | −0.208* / −0.206* |  |
| MD | Dorsal attention | −0.284* / −0.232* | −0.443* / −0.404* | −0.216* / −0.219* |  |
| MD | Salience | −0.299* / −0.244* | −0.463* / −0.400* | −0.225* / −0.208* |  |
| MD | Limbic | −0.322* / −0.272* | −0.511* / −0.419* | −0.248* / −0.193* |  |
| MD | Frontoparietal | −0.282* / −0.230* | −0.432* / −0.397* | −0.198* / −0.213* |  |
| MD | DMN | −0.312* / −0.247* | −0.487* / −0.411* | −0.229* / −0.215* |  |
| MD | Subcortical | −0.291* / −0.184* | −0.490* / −0.391* | −0.244* / −0.231* |  |
| MD | Cerebellar | −0.153* / −0.070 | −0.356* / −0.264* | −0.206* / −0.193* |  |
| RD | Visual | −0.262* / −0.131* | −0.426* / −0.324* | −0.195* / −0.223* |  |
| RD | Somatomotor | −0.209* / −0.107* | −0.362* / −0.272* | −0.177* / −0.185* |  |
| RD | Dorsal attention | −0.231* / −0.161* | −0.394* / −0.344* | −0.197* / −0.213* |  |
| RD | Salience | −0.243* / −0.165* | −0.409* / −0.333* | −0.206* / −0.201* |  |
| RD | Limbic | −0.282* / −0.225* | −0.482* / −0.386* | −0.245* / −0.199* |  |
| RD | Frontoparietal | −0.226* / −0.154* | −0.377* / −0.326* | −0.176* / −0.203* |  |
| RD | DMN | −0.263* / −0.181* | −0.442* / −0.357* | −0.218* / −0.211* |  |
| RD | Subcortical | −0.239* / −0.109* | −0.434* / −0.309* | −0.226* / −0.216* |  |
| RD | Cerebellar | −0.113* / −0.044 | −0.322* / −0.243* | −0.212* / −0.197* |  |
| AxD | Visual | −0.356* / −0.270* | −0.496* / −0.396* | −0.210* / −0.192* |  |
| **Measure** | **Network** | **CN–MCI** | **CN–AD** | **MCI–AD** |  |
| AxD | Somatomotor | −0.343* / −0.306* | −0.529* / −0.453* | −0.249* / −0.208* |  |
| AxD | Dorsal attention | −0.358* / −0.339* | −0.519* / −0.463* | −0.235* / −0.201* |  |
| AxD | Salience | −0.367* / −0.339* | −0.538* / −0.474* | −0.264* / −0.215* |  |
| AxD | Limbic | −0.370* / −0.331* | −0.540* / −0.428* | −0.255* / −0.161* |  |
| AxD | Frontoparietal | −0.368* / −0.348* | −0.517* / −0.481* | −0.229* / −0.211* |  |
| AxD | DMN | −0.377* / −0.323* | −0.536* / −0.454* | −0.255* / −0.220* |  |
| AxD | Subcortical | −0.342* / −0.263* | −0.554* / −0.467* | −0.269* / −0.232* |  |
| AxD | Cerebellar | −0.200* / −0.094 | −0.368* / −0.257* | −0.181* / −0.162* |  |
| **(d) Paired difference, restricted − usual: networks with q < 0.05** |  |  |  |  |  |
| **Measure** | **CN–MCI** | **CN–AD** | **MCI–AD** |  |  |
| FA | 6 | 0 | 0 |  |  |
| MD | 9 | 9 | 3 |  |  |
| RD | 9 | 8 | 1 |  |  |
| AxD | 9 | 9 | 8 |  |  |
| **(e) Processing checks** |  |  |  |  |  |
| **Check (per session)** | **Median** | **5th percentile** | **Minimum** |  |  |
| FA: r with the recipe's map | 1.000 | 1.000 | 0.983 |  |  |
| MD: r with the recipe's map | 1.000 | 1.000 | 0.920 |  |  |
| Brain mask Dice with the recipe's mask | 1.000 | 1.000 | 0.998 |  |  |
| Dice of FAST white matter > 0.5 with FA > 0.25 | 0.803 | 0.729 | 0.595 |  |  |
| Share of streamline points kept (mean) | 0.549 | 0.505 | 0.436 |  |  |
| Share of streamlines without a kept point | 0.064 | 0.044 | 0.030 |  |  |
| Mean CSF fraction along streamlines | 0.014 | 0.011 | 0.008 |  |  |
| Share of edges with a restricted value | 0.998 | 0.993 | 0.964 |  |  |
| Edge density, 154 regions, one million streamlines | 0.622 | 0.554 | 0.348 |  |  |

Post hoc analysis. Each session of the primary sample (589; CN 316, MCI 176, AD 97) was tracked again with the recipe's settings at 1,000,000 streamlines (median edge density 0.62), and every streamline was summarised twice from the same tractogram: 'usual' sampling over all its points, as the recipe does (trilinear interpolation), and 'restricted' sampling over its points in voxels whose FAST white-matter fraction exceeds 0.90 (no interpolation); the usual sampling without interpolation is a secondary reference matched to the restricted sampling (last column of (b)). Edge and network values as the recipe's. Sessions listed 589; failed after one retry 0; unfinished at the fixed cutoff 0. Group effects as the primary analysis (adjusted for age, sex and education; Cliff's δ, negative = higher in the later group; q over the three contrasts of a network and measure). (a) Networks with q < 0.05 out of nine, usual sampling and the main analysis; pre-specified reproduction rule: every cell significant in the main analysis keeps its sign under the usual sampling, and no count differs by more than 2 of 9; largest count difference 1, median |δ(usual) − δ(main)| 0.006, Pearson r of δ over the 108 cells 0.999: the usual sampling reproduces the main-analysis network effects. (b) Retained share ρ = Σ sign(δ usual)·δ restricted / Σ sign(δ usual)·δ usual over the networks significant under the usual sampling; 95% interval from 2,000 paired resamples within each group. Pre-specified reading: lower end ≥ 0.80 and every such network significant under the restricted sampling with the same sign, 'holds under white-matter-restricted sampling'; lower end ≥ 0.80 but k of these networks not at q < 0.05 or with a changed sign, 'holds in size; k of the networks fall below q < 0.05' (no cell); upper end < 0.80, 'smaller under white-matter-restricted sampling: part of the effect goes with the excluded points'; otherwise 'not settled'. Reading: 'holds' for FA MCI–AD (in 98.5% of 200 other bootstrap seeds in an independent re-analysis); 'not settled' in the other 11 cells; 'smaller' in none. For RD CN–MCI (ρ 0.62 [0.33, 0.80]) the upper bound is at the threshold: 29% of 200 other seeds give 'smaller', so neither label is firm. Under the restricted sampling the diffusivity differences remain in 8 or 9 of the nine networks in every contrast, with ρ from 0.62 to 1.00. Against the usual sampling without interpolation (last column), ρ is higher in all 12 cells, so part of the shrinkage reflects the different sampling, not the excluded points. (c) δ under usual / restricted sampling per network (\* q < 0.05). (d) Networks with q < 0.05 for the paired difference, restricted − usual (71 of 108 cells): the restriction lowers MD, RD and AxD more in the later-stage group in every such cell, and raises FA more in MCI than in CN; this is read as a group difference in how much the restriction changes the value, so a partial contribution of partial volume with cerebrospinal fluid and grey matter to the usual means is not excluded. The share of points kept is lower in MCI and AD (network keep share, mean 0.67 in CN, 0.66 in MCI, 0.65 in AD; q < 0.05 in 4 networks at CN–MCI and 2 at CN–AD), so the restricted sampling averages slightly different tract portions by group; edges whose streamlines keep no point count with share 0. The bootstrap resamples values adjusted once for the covariates, so the intervals do not carry the adjustment's own uncertainty and are slightly narrow. (e) Processing checks per session (re-derived tensor maps against the recipe's; eddy has no fixed seed in the recipe, so they match closely but not exactly).

